# Machine Learning Regression of Reaction and Mapped Atoms Between Metabolites Across Metabolic Networks

**DOI:** 10.64898/2026.12.17.774951

**Authors:** Eric L. Su, Grace Sun, Erik D. Huckvale, Hunter N. B. Moseley

**Affiliations:** Department of Molecular & Cellular Biochemistry, University of Kentucky, Lexington, KY 40536, USA; Department of Electrical Engineering, Stanford University, Stanford, CA 94305, USA; Markey Cancer Center, University of Kentucky, Lexington, KY 40536, USA; Superfund Research Center, University of Kentucky, Lexington, KY 40536, USA; Institute for Biomedical Informatics, University of Kentucky, Lexington, KY 40536, USA; Department of Toxicology and Cancer Biology, University of Kentucky, Lexington, KY 40536, USA

**Keywords:** metabolite, metabolism, reaction atom, RDM pattern, metabolic pathway, machine learning, deep learning, multilayer perceptron, regression, Kyoto Encyclopedia of Genes and Genomes (KEGG)

## Abstract

**Background/Objectives:** A large portion of metabolites in metabolomics datasets are poorly annotated. While machine learning methods have been developed for metabolite-pathway annotations, methods for predictive placement of metabolites within pathways are lacking. Estimating metabolic span between metabolites using reaction atom and mapped atom counts provides atom-resolution metrics for intra-network placement, which can improve the biological interoperability of metabolite data lacking metabolic network annotations, especially in metabolomics studies.

**Methods:** We developed a computational framework for predicting metabolic span, including a deterministic reaction atom identification algorithm, a stereochemistry resolution algorithm, an optimized metabolic reaction path search algorithm, and multilayer perceptron (MLP) regression models for predicting reaction atom and mapped atom counts from the chemical structures of metabolite compound pairs. Using data from KEGG, we generated a series of machine-learning datasets for these regression modeling tasks.

**Results:** Our reaction center classification algorithm reproduced KEGG RCLASS’s manually curated annotations with 98.71% accuracy, significantly outperforming KEGG’s own E-zyme tools. Our optimized path search algorithm allows for the generation of much larger machine-learning training datasets containing metabolite compound pairs separated by up to 12 reactions across networks. The best MLP models trained on our largest datasets achieved very high predictive accuracy (R^2^ > 0.99) with very low error (MAE ≤ 0.16) for both reaction atom count and mapped atom count regression. Generally, models trained on larger, stereochemistry-resolved and stereochemistry-enumerated datasets performed better than models trained on smaller datasets with some ambiguous stereochemistry.

**Conclusions:** Our results show that metabolic span metrics can be accurately regressed from the chemical structures of metabolite compound pairs. Our work provides a potential method for relating orphan metabolites to known metabolites, allowing for precise placement of orphan metabolites within metabolic networks, which may improve the biological interpretation of incompletely annotated metabolomics datasets.

## 1. Introduction

Metabolism is the set of chemical reactions that occur within living cells in order to sustain life, controlling the transfer of energy and bioorganic matter within cells and organisms. Naturally, metabolism plays a role in almost all biological processes and many disease processes, especially for cancer and diabetes [1]. Metabolites are small biomolecules that are consumed, interconverted, and produced by the network of mostly enzyme-catalyzed chemical reactions that comprise metabolism. This network of chemical reactions and metabolites is often represented as an interconnected group of metabolic pathways.

Metabolomics is the large-scale characterization of metabolites, which generates rich molecular phenotypes often used to study and understand metabolic processes and metabolism as a whole. However, the majority of metabolites in metabolomic datasets are unannotated (i.e., orphan) in major metabolic knowledgebases: their pathway involvement and relation to chemical reactions and other metabolites are poorly characterized or completely unknown [2,3]. Additionally, annotating metabolites often requires complex and time-consuming experimentation followed by knowledgebase curation [4]. It can therefore be difficult to derive useful biological interpretation from these detected but poorly annotated metabolites that comprise the majority of the data present in these datasets.

Machine learning has often been used to make strong inferences from incomplete data. For metabolomics, recent extreme classification multilayer perceptron (MLP) models have predicted high-quality metabolite-pathway annotations from metabolite chemical structure that are useful for pathway enrichment analysis [5]. However, predictions for more detailed metabolic annotations are limited. Specifically, a metabolite’s position within a metabolic network or pathway can be highly interpretable, e.g. facilitating identification of differential regulation of genes, transcripts, and proteins [6] or identifying perturbed pathways in a metabolomics experiment [7], etc. However, the use of machine learning for placing metabolites within a metabolic network has not been previously explored, mainly due to the lack of appropriate machine-learning-ready datasets for model training and testing [8].

For this purpose, the Kyoto Encyclopedia of Genes and Genomes (KEGG) provides high-quality curated metabolic network data, including a large dataset of annotated metabolites and metabolic reactions [9–12]. KEGG defines each metabolic reaction using “reaction center”/”difference region”/”matched region” (RDM) patterns (see Figure 1) organized into RCLASS entries that describe the chemical transformations occurring across the reaction between two metabolites, i.e., a reactant-product pair (see Table A1 for term definitions) [13–15]. KEGG defines a “reaction center” as an atom that undergoes significant chemical change across the reaction, which characterizes the underlying chemical transformation at an atom-specific resolution. For the rest of this paper, we will refer to KEGG’s definition of “reaction center” as a “reaction atom”, since the term “reaction center” often refers to the set of atoms and bonds undergoing chemical transformations. KEGG also defines “difference region” as atoms gained or lost between two metabolites across the reaction, which we will refer to as “difference atoms”. Finally, KEGG defines “matched region” as atoms unchanged across the reaction, which we will refer to as “matched atoms”. Atom mappings, i.e., integer identifiers used to track atoms across a reaction, are needed to generate RDM patterns. Likewise, KEGG’s RDM patterns can be used to derive atom mappings between reactant-product pairs [16,17]. Also, KEGG provides its E-zyme 1 and 2 tools for generating uncurated atom mappings and RDM patterns [18,19]. In this context, we define “mapped atoms” between two metabolites in a reactant-product pair as the analogous pairs of atoms in the two metabolites that have atom mappings; these mapped atoms comprise the union of matched atoms and reaction atoms.

**Figure 1.**
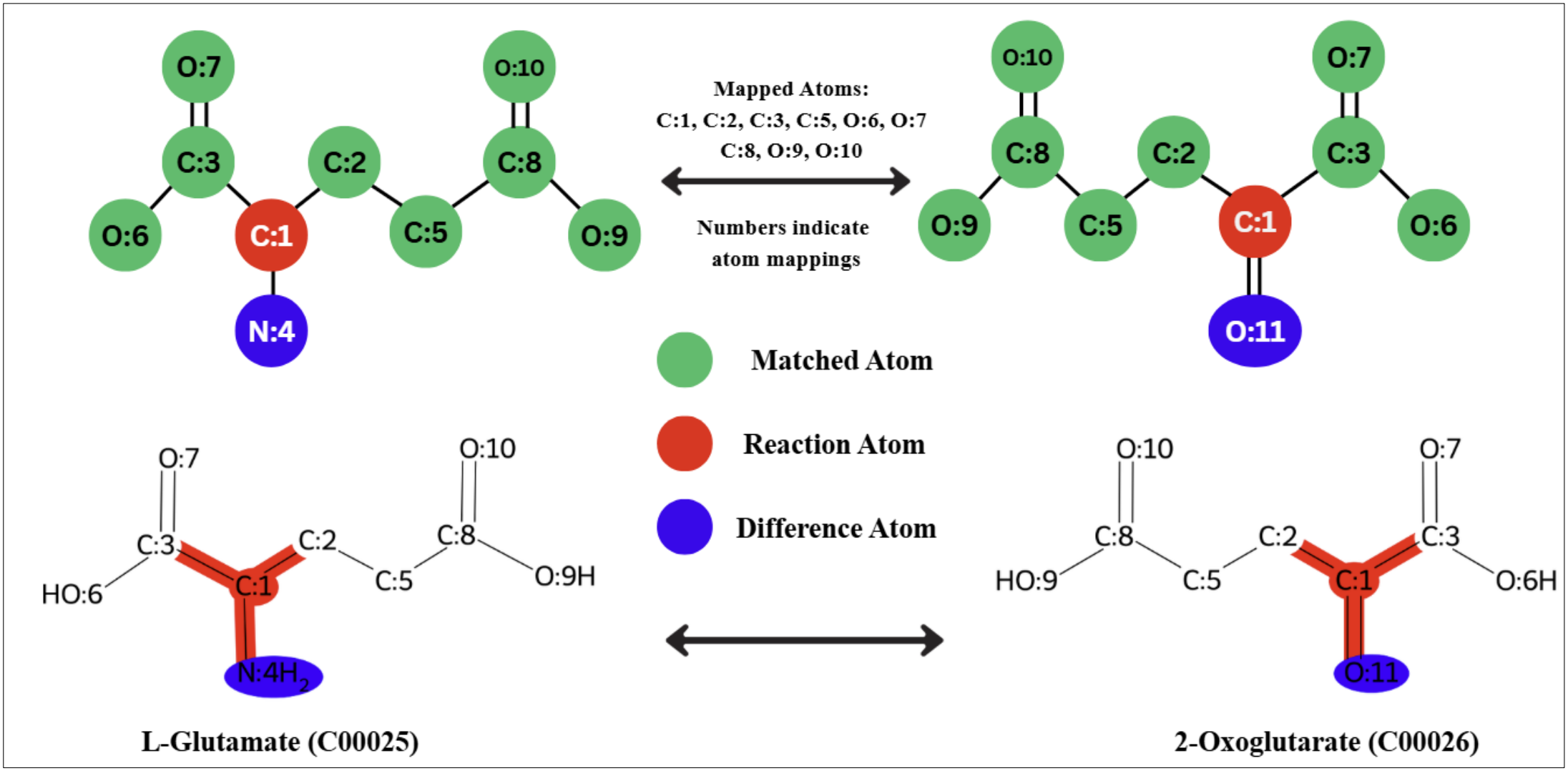
Example of an RDM pattern for the L-Glutamate ⇔ 2-Oxoglutarate reactant-product pair defined by KEGG RCLASS RC00006. The 2D chemical structure representations use color coding to show matched atoms (green), reaction atoms (red), and difference atoms (blue). Mapped atoms are indicated; for example, red C:1 maps to red C:1, and green O:6 maps to green O:6. Notice that the L-glutamate and 2-oxoglutarate 2D chemical structure representations have flipped (mirror image) orientations, which can make it momentarily harder to recognize mapped atoms.

To estimate where an orphan metabolite should be placed within a metabolic network or pathway, we can calculate its distance, or span, relative to annotated metabolites of the network or pathway, which can provide an interpretable approximation. We measure this “metabolic span” over a “reaction path,” which is a chain of reactions in a metabolic network from the perspective of two metabolites. A reaction path begins with a “source metabolite” and ends with a “target metabolite”, consisting of a linear sequence of reactant-product pairs where the product of the previous reactant-product pair is the reactant of the next reactant-product pair. The source metabolite is the reactant of the first reactant-product pair and the target metabolite is the product of the final reactant-product pair. However, the directionality of the path does not matter, and the metabolite at either end of the path could be called the source metabolite and the other called the target metabolite. Therefore, we will refer to these two endpoint metabolites of a reaction path simply as a “source-target pair.”

The number of reaction atoms representing chemical transformation distance and the number of mapped atoms representing a quantitative flow of matter through reactions provide useful metabolic network spanning metrics for this task. Determining the number of reaction atoms along a chain of reactions separating a source-target pair provides a detailed proxy for the amount of chemical transformation activity required to convert one metabolite into another, which is more chemically precise than simply counting the number of (enzymatic) reactions separating two metabolites. Additionally, determining the number of mapped atoms between source-target pairs reveals how much matter flows throughout the metabolic chemical transformations, providing another proxy for measuring enzymatic-activity-aware chemical similarity. Combined, these concepts can be used to define the metabolic span between two metabolites. Metabolites that are closely related within a network path or pathway would typically have a shorter but thicker span (i.e., fewer reaction atoms, but more mapped atoms) compared to metabolites that are separated by a long chain of reactions. More specifically, we refer to these two metrics as “reaction atom path count” and “mapped atom path count”. The reaction atom path count is the sum of the reaction atom counts across the reactant-product pairs in a reaction path. The mapped atom path count is the number of atoms that map between the source-target pair.

Building on these concepts, machine-learning-based regression of metabolic span metrics should provide a way to more precisely place metabolites within a pathway, providing deeper insights into their metabolic role and biological significance. Therefore, in this study, we developed a parameterized algorithm for identifying reaction, matched, and difference atoms using the atom mappings and chemical structures of reactant-product pairs. Next, we developed a network search algorithm that enumerates reaction paths between source-target pairs while maximizing mapped atom path counts and then minimizing reaction atom path counts. Finally, we developed MLP models that regress the reaction atom path count and mapped atom path count between a source-target pair using chemical structure representations of the source compound and target compound as features. These new tools will aid the interpretation of incompletely annotated metabolomic datasets by providing methods for relating known and orphan metabolites using regressed metabolic span metrics, allowing for more precise metabolite placement within a metabolic network or pathway.

## 2. Materials and Methods

### 2.1. Data

The data for this study ultimately come from the KEGG COMPOUND and KEGG RCLASS databases. We derived 10,187 reactant-product pairs with atom mappings and atom classifications as reaction atoms, difference atoms, and matched atoms from the RCLASS database using our md_harmonize package [17]. The molfiles of the 8,073 compounds, along with the KCF files specifying KEGG atom types, came from the KEGG COMPOUND database.

### 2.2. RDM Classification Algorithm

In order to better understand and modify reaction atom identification conditions as defined by KEGG, we developed an algorithm to empirically classify reaction, difference, and matched atoms based on the chemical structure of the reactant and product compounds, as well as the atom mappings between them, i.e., using molfiles, KCF files, and an atom mapping dictionary. While this information is available in the manually curated RCLASS entries in KEGG, creating our own algorithm for identifying RDM patterns enables validation of these manually curated entries, comparison to other RDM pattern predicting tools, and the ability to work with knowledgebases that do not have RDM patterns defined. As overviewed in Figure 2, this custom RDM classification algorithm uses a multi-step determination process to analyze chemically significant changes at the atom level. First, unmapped atoms that only appear in one compound but not the other are marked as difference atoms. Second, mapped atoms whose local environments are relatively conserved in terms of aromaticity, cyclic structure, and neighboring atom identities are classified as type 1; all other mapped atoms are classified as type 2. Third, mapped atoms whose bonding environments change significantly across the reaction are marked as reaction atoms. Significant changes include the gain or loss of a neighbor atom, a change in the atom’s bonding set for type 1 atoms, or any bonding change, including bond flips, for type 2 atoms. Fourth, if no reaction atoms are identified using the previous conditions, mapped atoms with defined chirality and a change in chirality, as determined using solved 3D coordinate-based superpositioning, are marked as reaction atoms. Fifth, double-bonded carbons with identified stereogenic bonds are classified as reaction atoms if their alkene stereochemistry changes significantly, as determined from the solved 2D coordinate geometry. Lastly, remaining mapped atoms are classified as matched. Atoms can only be classified in one of the three RDM categories, and additional details regarding the conditions described above are available in Supplementary Text S1.

**Figure 2.**
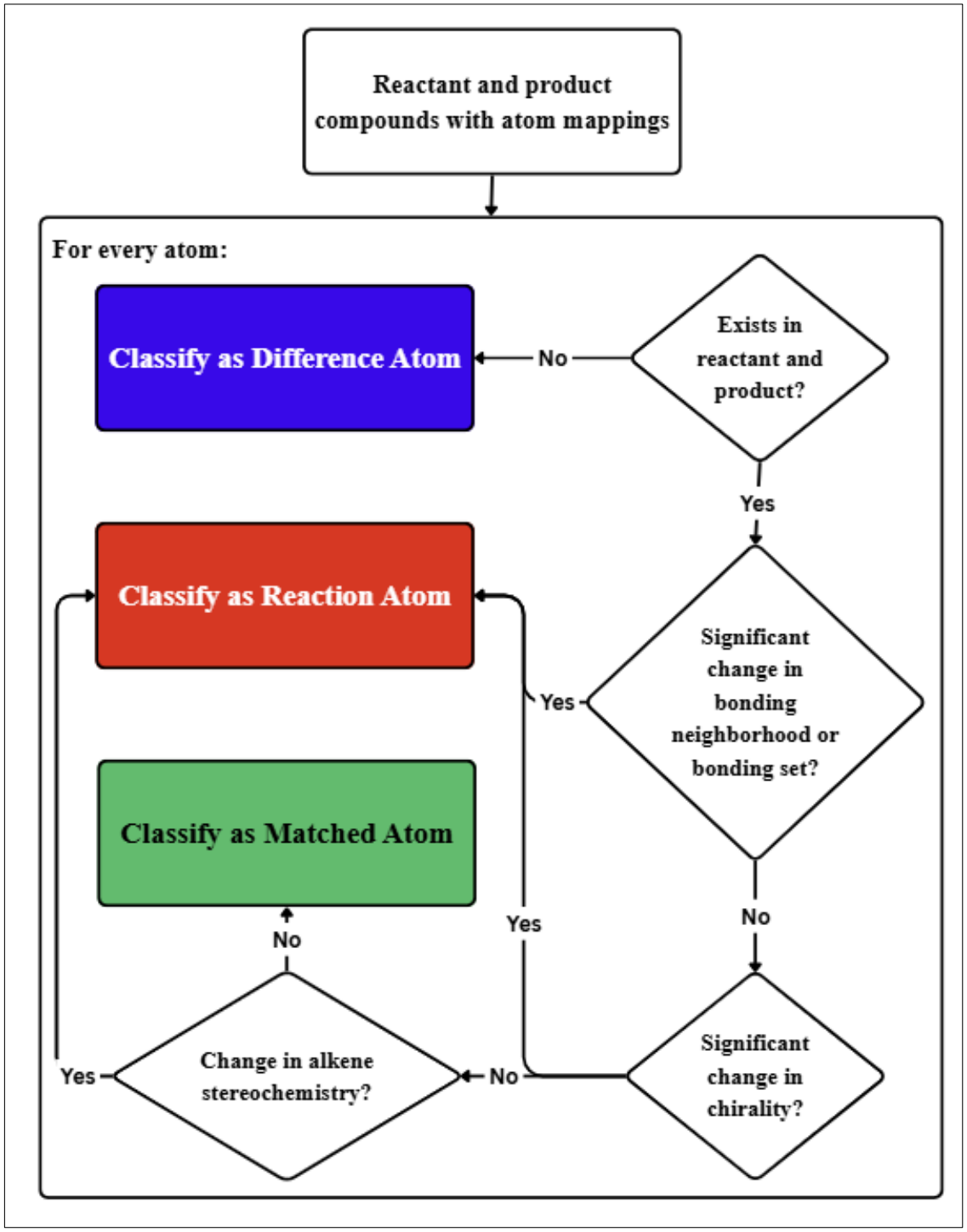
Flowchart overview of the reaction, difference, and matched atom classification algorithm developed, highlighting the primary conditions and ideas used for classification. Specific details, significance thresholds, and exceptions are not displayed.

We evaluated and refined our RDM classification algorithm by comparing it to the manually curated KEGG RCLASS entries. Next, we compared KEGG’s E-zyme 1 and E-zyme 2 algorithms to these KEGG RCLASS entries as a baseline to interpret the impact of KEGG’s curation of RDM patterns and our algorithm’s ability to replicate KEGG’s manual curation process.

After the algorithm’s classification procedure was validated against KEGG’s curated classification dataset, the algorithm was reviewed for chemical soundness, specifically relating to ignored chirality changes in the presence of additional reaction atoms. We then added the option not to ignore chirality changes when other reaction atoms are present.

### 2.3 Stereochemistry Resolution

We audited the compounds from the KEGG datasets using RDKit (version 2025.03.6 [20]) to determine the number of chiral centers with unspecified chirality. The KEGG compounds with ambiguous stereochemistry are the basis for the “orig” dataset described later. Compounds with unspecified chirality were expanded into stereoisomers with all possible combinations of carbon chiral arrangements and evaluated for a viable 3D configuration using RDKit’s 3D embedding algorithm ETKDGv3 [21] with 10,000 attempts and chirality enforced. Embedding of the stereoisomers that could not be embedded was retried using relaxed embedding rules to determine whether steric clashes were causing a non-viable conformation. Compounds that could not be embedded were discarded as low-quality data.

Using the generated stereoisomers, we created a secondary stereochemistry-resolved dataset of reactant-product pairs by matching candidate stereoisomer pairs at (previously unspecified) resolved chiral centers using local 3D alignment; the pairs with the fewest stereochemical inconsistencies were retained. Source reactant-product pairs with 5 or more mapped chiral centers that were chirally unspecified on both sides of the reaction were discarded as low-quality data. The resulting compounds are the basis for the “stereo_resolved” and “stereo_enum” (which use all available combinations instead of best matches) datasets described later.

### 2.4. Metabolite-Metabolite Reaction Path Enumeration

We developed an algorithm to find “optimal” reaction paths (i.e., chemical transformation paths) between two metabolites and enumerate such optimal paths for all source-target pairs (Figure 3). Optimal was defined as the reaction path with the maximal mapped atom path count (number of mapped atoms between the source-target pair), the minimum reaction atom path count (sum of the reaction atom counts between the source-target pair), and the minimum number of reactions (“reaction count”) with priority given in that order. This computational problem has similarities to the Hetyei-Green-Kleitman Theorem that describes optimal traversals across multipartite graphs, which moves into an NP-complete problem when the number of graph partite sets is 3 or greater [22]. In this problem, all of the metabolites represent the nodes in a partite with edges between partites representing steps in the optimal chemical transformation (reaction) paths between source-target pairs (the two endpoint metabolites of a reaction path). However, more than one edge may be needed between nodes to represent optimal reaction paths between all source-target pairs. Also, a metabolite is never visited twice in an optimal path, but conversions between stereoisomers are permitted.

**Figure 3.**
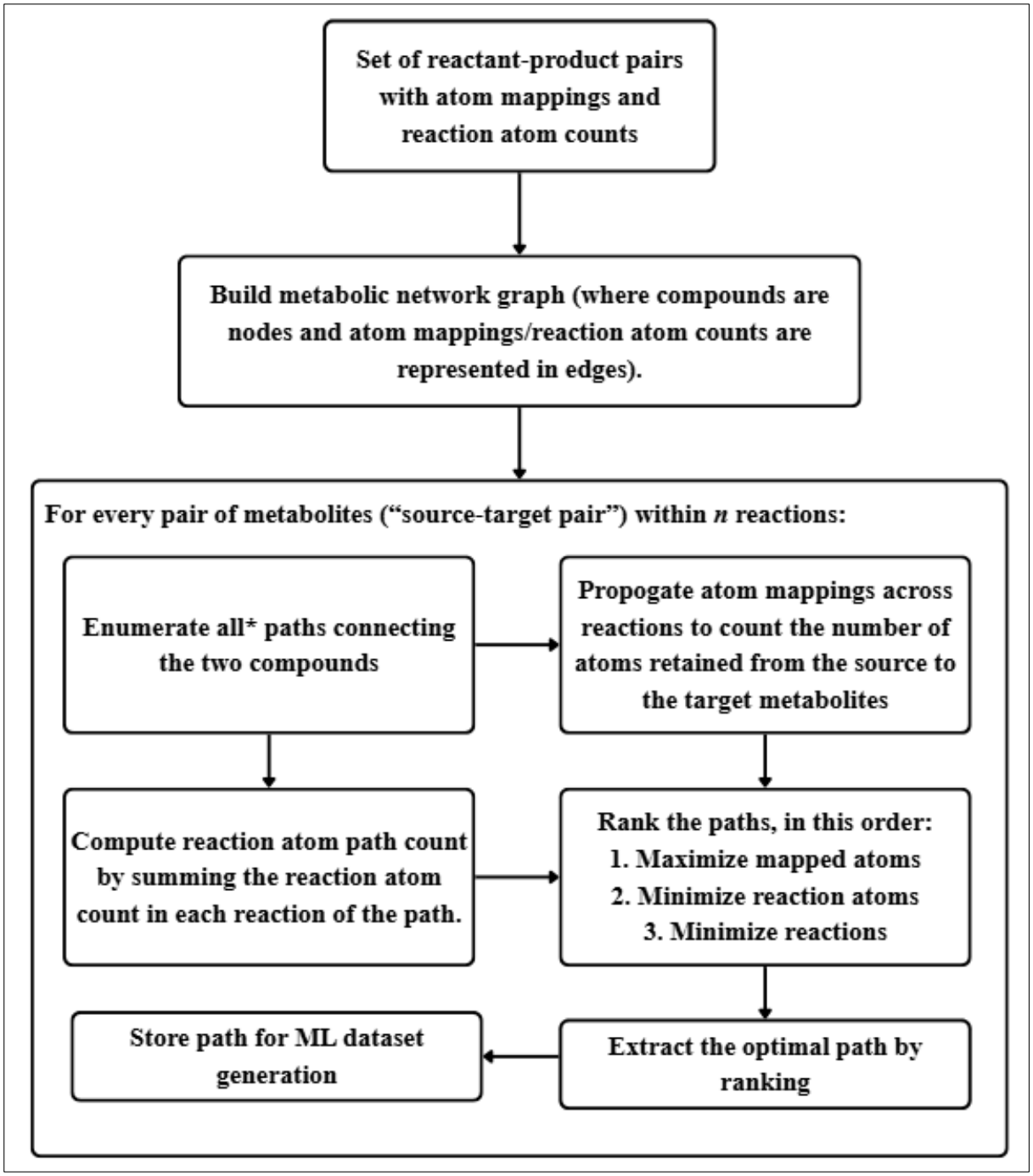
Flowchart overview of the reaction path enumeration of source-target pairs. *The path enumeration algorithm implements computational optimizations through pruning of the set of same-state reaction paths, retaining only the best overall superset path, which does not affect the final output.

In our algorithm, we first assemble a set of reactant-product pairs with atom mappings and reaction atom annotations into a metabolic network. The network is represented as a graph of nodes connected by edges, where metabolites are nodes, and the reversible reactions between reactant-product pairs are bidirectional edges. We developed a modified version of Dijkstra’s shortest path algorithm [23] to efficiently determine the optimal reaction path for any source-target pair in the network, first maximizing the number of mapped atoms between the source metabolite and target metabolite, then minimizing the number of cumulative reaction atoms (reaction atom path count) and reaction count between them (an example of this path solver is shown in Figure 4). The path solver algorithm is then used to find the optimal reaction path between all combinations of compounds within a certain number of reactions of each other within the network. The path solver algorithm keeps up with representative paths that have distinct sets of mapped atoms that are not subsets of the mapped atom sets of other representative paths. A candidate path is discarded if a representative path retains all of the candidate’s mapped atoms and has at most the same reaction atom path count and at most the same reaction count. This non-greedy algorithm is required to find the optimal reaction path between two metabolites, while enabling superset-driven short-circuiting that keeps the execution computationally feasible, since a brute-force algorithm (i.e., traversing all paths) is NP-complete. In this problem, a brute-force approach becomes computationally intractable with reaction count k > 5.

**Figure 4.**
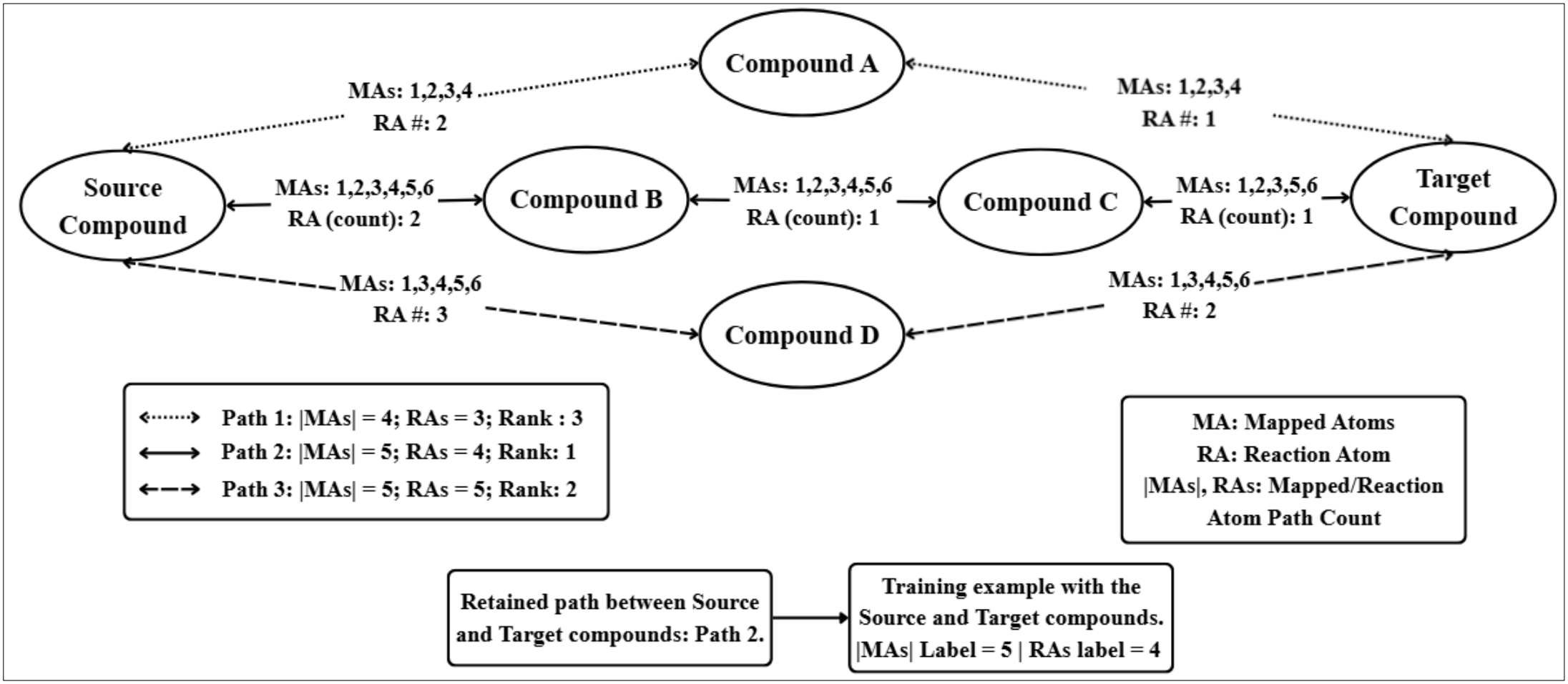
Example of the path search algorithm on a hypothetical small metabolic network finding the optimal path between a Source and a Target compound. The figure shows mapped atoms and reaction atom counts between each reactant-product pair, as well as the final ranking of paths based on mapped atom path count and reaction atom path count.

### 2.5. Machine Learning Dataset Generation

Next, we developed a machine-learning dataset creation pipeline for the generation of training examples composed of source-target pairs separated by any number of reactions, with the reaction atom path count and mapped atom path count between the source-target pairs serving as training labels (the process is outlined in Figure 5).

**Figure 5.**
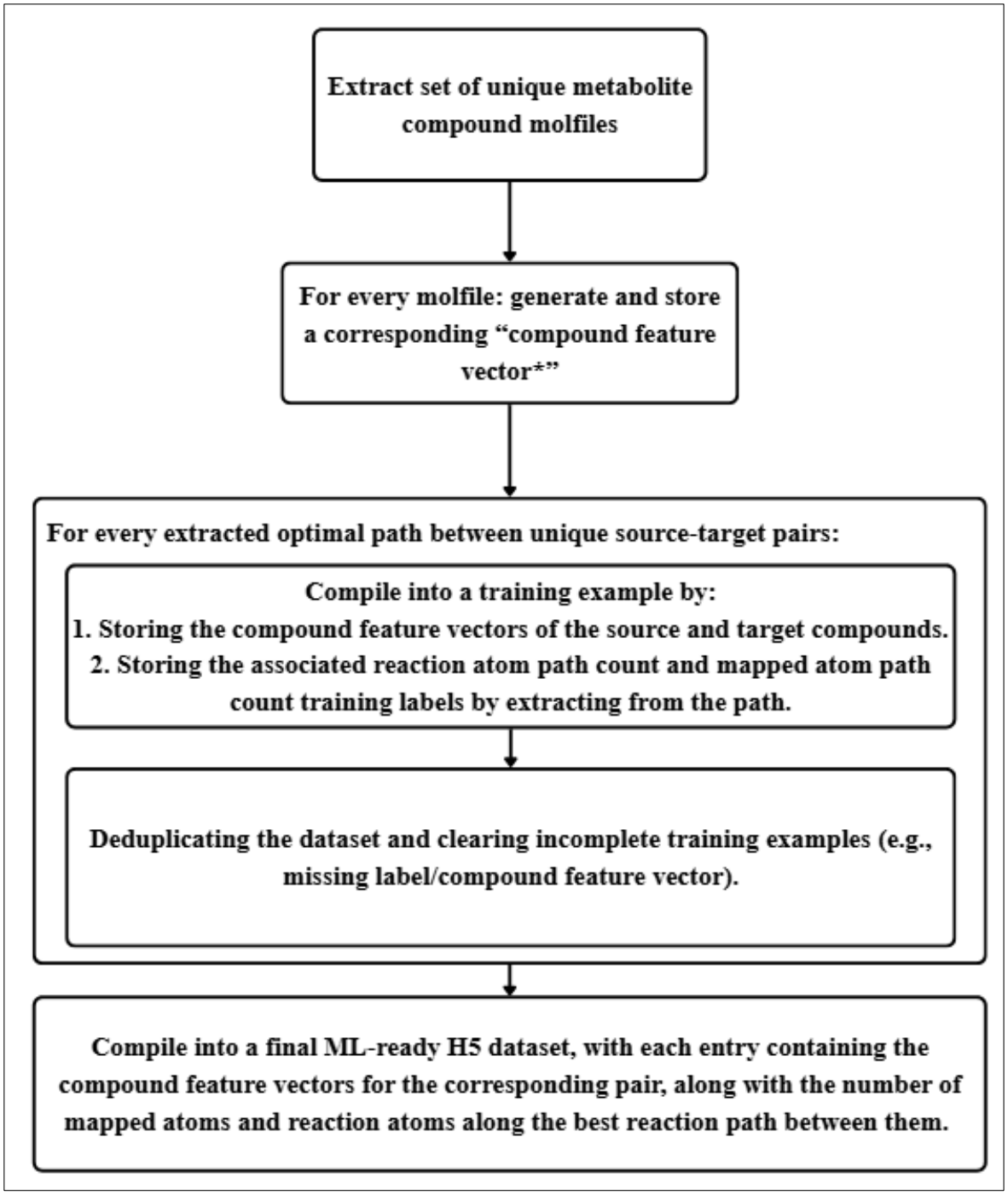
Overview of Machine Learning Dataset Creation Pipeline. Compound molfiles are used to generate corresponding feature vectors for machine learning use. * Compound feature vectors contain localized molecular substructures and characteristics (“atom colors”) aggregated over the molecule. The feature vectors of the source-target pairs for all optimal reaction paths are used as input, while the corresponding mapped atom path counts and reaction atom path counts are used as training labels. The training examples are aggregated into a machine-learning dataset.

The pipeline generates high-dimensional, fixed-length atom coloring feature vectors from molfile representations of the compounds using prior code we have developed for this purpose [8,17,24,25]. For a given metabolite, every atom is assigned a “color” describing its own chemical properties as well as its local chemical environment at successive depths, up to 3 bonds away. Every possible atom color is enumerated across all the compounds in the training set, and the feature vectors consist of the atom color counts, i.e., the number of times each enumerated atom color is present in the molecule. The resulting feature vector is the chemical representation of the compound for machine learning input. Across the dataset of feature vectors, duplicate features (i.e., features with the same values across feature vectors) are removed. Compounds with only one heavy atom and, subsequently, the source-target pairs they are involved with are removed from the dataset. Other reasons for filtering metabolite entries from the dataset included the molfile being empty, the molfile not defining bonds, the molfile containing irregular atom symbols not included in the periodic table, and the molfile otherwise being unreadable. Feature vectors were standardized entry-wise via softmaxing and feature-wise via min-max normalization.

Finally, each unique optimal reaction path between source-target pairs within the network becomes a training example. For each training example, the input is stored as a reference to the two high-dimensional feature vectors for the source compound and target compound. The associated training labels are the mapped atom path counts and the reaction atom path counts. The first duplicate feature vector was retained, with other duplicate feature vectors dropped. The training examples are consolidated into an HDF5-formatted [26] file.

We generated 9 separate machine learning training datasets using the pipeline described above. The pipeline enumerated reaction paths between source-target pairs separated by up to 12 reactions. The 9 datasets represent combinations of 3 different reaction atom classification guidelines during the optimal path search and 3 different sets of source compounds for the feature vector generation. The “orig” datasets used the original KEGG compounds with unchanged stereochemical ambiguity to create corresponding feature vectors. The “stereo_resolved” datasets used the compound set with specified chirality and 3D embeddings to create the feature vectors (see Section 2.3 for additional details). The “stereo_enum” datasets used an expanded version of the stereoisomer-resolved compound set by using all available combinations of stereoisomer pairs rather than only the best-matched pairs (see Section 2.3 for additional details). Epimerase reactions between stereoisomers were also added as additional edges for these datasets. Within each source compound set type, reaction atom classifications were obtained using 3 different guidelines: KEGG’s curated RCLASS, our RDM classification algorithm configured to best match KEGG RCLASS, and a less restrictive custom RDM classification that considers chirality changes even when other reaction atoms are present. The combination of these configurations yielded 9 datasets with the following identifiers in the format “[compound representation]_[reaction atom definition]”: orig_KEGG, orig_closest_KEGG, orig_custom, stereo_resolved_KEGG, stereo_resolved_closest_KEGG, stereo_resolved_custom, stereo_enum_KEGG, stereo_enum_closest_KEGG, and stereo_enum_custom, as shown in Table 1. We then analyzed specific dataset properties, including variable relationships and data distributions.

**Table 1.** Summary description of the 9 machine-learning datasets generated using the 3 compound representations and 3 reaction atom definitions.

| **Dataset** | **Reaction<br>Atom Definition** | **Compound Representation** |
|---|---|---|
| orig_KEGG | KEGG RCLASS | Original KEGG com-pounds |
| orig_closest_KEGG | Custom algorithm, closest-to-KEGG settings | Original KEGG com-pounds |
| orig_custom | Chirality-inclusive custom settings | Original KEGG com-pounds |
| stereo_resolved_KEGG | KEGG RCLASS | Selected stereoisomer network |
| stereo_resolved_clos-est_KEGG | Custom algorithm, closest-to-KEGG settings | Selected stereoisomer network |
| stereo_resolved_custom | Chirality-inclusive custom settings | Selected stereoisomer network |
| stereo_enum_KEGG | KEGG RCLASS | Fully enumerated stere-oisomer network |
| stereo_enum_closest_KEGG | Custom algorithm, closest-to-KEGG settings | Fully enumerated stere-oisomer network |
| stereo_enum_custom | Chirality-inclusive custom settings | Fully enumerated stere-oisomer network |

To determine the significance of the bond-depth for the atom colors used in feature vector generation, the orig_KEGG dataset was generated using feature vectors with atom colors of bond depths 0, 1, 2, and 3. The other 8 datasets were subsequently generated using the ideal bond-depth found to balance model performance with training efficiency. A bond-depth of 1 was found to be adequate (see Supplementary Table S1), and the remaining 8 datasets were generated using that bond depth.

### 2.6. Model Training and Evaluation

We trained two separate univariate MLP models to regress the reaction atom path counts and mapped atom path counts separating source-target pairs based on their atom-color feature vectors using each of the 9 datasets (simplified overview of the model architecture in Figure 6). Each model’s hyperparameters were optimized using the Optuna package [27] over 30 hyperparameter sampling and optimization iterations. Each sampled set of hyperparameters was evaluated using R^2^ (coefficient of determination) between the labels and the predictions generated by the model trained in that hyperparameter tuning iteration. A mean R^2^ score was calculated over a maximum of 24 cross-validation (CV) iterations (a minimum of 8 CV iterations, pruning iterations with an intermediary mean less than 90% of the best score so far), each using a 90%/10% train-test split over a maximum of 100 epochs with early stopping. Tuned hyperparameters include the number of layers and layer sizes of the MLP, oversampling factors, loss functions, and other standard hyperparameters. We evaluated the final models over 100 CV iterations, training them on a 90%/10% split in each iteration using the optimal hyperparameters selected for each of the 9 datasets. We likewise performed hyperparameter tuning and final evaluation for both the mapped atom path count and reaction atom path count metrics, resulting in a total of 18 evaluations. This model evaluation approach is a random jackknife analysis in which 10% of the dataset is randomly left out for testing model performance, and this process is repeated 100 times.

**Figure 6.**
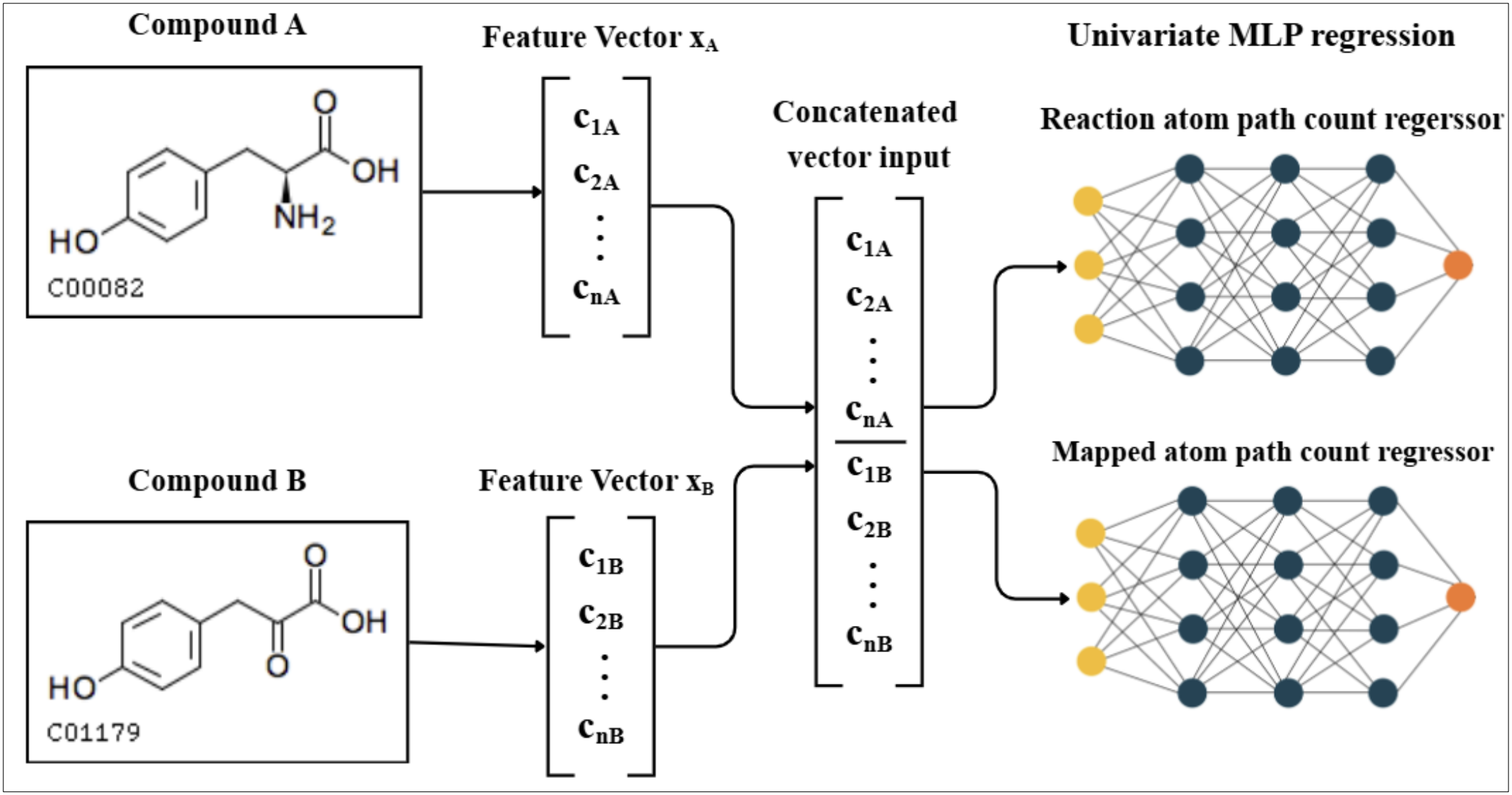
Overview of the machine learning architecture used. Compounds are represented using separate atom-color-based feature vectors. Source-target pairs are represented using the concatenation of the feature vectors of the source metabolite and target metabolite, which is then used as machine learning input. Separate univariate MLP models use the concatenated vector to independently predict the reaction atom path counts and mapped atom path counts separating the two metabolites across the optimal reaction path through a metabolic network.

## 3. Results

### 3.1. Comparison of RDM Pattern Generation

A comparison of the reaction atom identifications from the E-zyme 1 and E-zyme 2 tools with the manually curated KEGG RCLASS reference database using the same reactant-product pairs showed substantial discrepancies (<90% agreement). E-zyme 2 outperformed E-zyme 1 by ∼7%. However, our custom RDM classification algorithm was able to better emulate the curated atom classifications, with an agreement of 98.71% (Table 2), over 12% better than E-zyme 2. All remaining inconsistencies were annotated manually and determined to be likely due to discrepancies in KEGG’s manual curation process (see Supplementary Text S2 and Figure S1).

**Table 2.** Agreement between reaction atom identification algorithms and KEGG’s curated RCLASSes. Same Count Agreement indicates the percentage of reactant-product pairs for which the given algorithm identified the same number of reaction atoms as the reference RCLASS. Same Pattern Agreement indicates the percentage of reactant-product pairs for which the given algorithm identified the same KEGG atom types as reaction atoms as the reference RCLASS.

| **Reaction Atom Identifier** | **Same Pattern Agreement %** | **Same Count Agreement %** |
|---|---|---|
| E-zyme 1 | 79.60145 | 83.59674 |
| E-zyme 2 | 86.49259 | 88.1712 |
| Custom RDM | 98.71405 | 98.83184 |

In addition, all 3 identification algorithms were able to identify the correct number of reaction atoms more often than they were able to identify the correct reaction atom types (determined by KEGG atom types). This is most significant with E-zyme 1, which was able to identify the correct number of reaction atoms 83.6% of the time, while the correct reaction atom types were only identified 79.6% of the time (Table 2).

### 3.2. Stereochemistry Resolution Results

The chirality audit showed that 2,247 of the 8,073 compounds contained chiral centers with unspecified chirality, with 1,255 of those compounds containing unspecified carbon chiral centers. 3,968 of 32,555 (12.19%) chiral centers across all compounds were unspecified; 1,899 of 30,465 (6.23%) carbon chiral centers were unspecified. The 2,247 compounds with ambiguous chirality were expanded into 13,296 stereoisomers with defined chirality. 1,423 of these stereoisomers could not be embedded and were discarded for optimal path searches. The re-embedding success rate for the 1,423 stereoisomers that failed to embed was 91.08% using relaxed chirality enforcement, indicating that the majority of embedding failures were due to steric clashes and impossible stereoisomers. The remaining stereoisomers that failed to embed are indicative of low-quality data.

Stereoisomer matching and resolution found reactant-product pairs with matching carbon chirality for 97.67% of pairs that previously had ambiguous chiral centers. The resulting stereochemistry-resolved compound set had 12,693 unique compounds across 19,068 reactant-product pairs, including embedded stereoisomers with specified chirality and original pairs. Reaction path enumeration of the resulting compounds and reactant-product pairs generated the “stereo_resolved” datasets. Enumerating all stereoisomer pairs yielded 18,356 unique compounds across 246,072 reactant-product pairs. 63 source reactant-product pairs were discarded for having 5 or more unspecified chiral centers mapped across the reaction. Reaction path enumeration of the resulting compounds and reactant-product pairs generated the “stereo_enum” datasets.

### 3.3. Machine Learning Dataset Characteristics

The 3 datasets using the original KEGG compounds (“orig”) have approximately 23,000,000 training examples each. The 3 datasets using the stereochemistry-resolved compounds (“stereo_resolved”) have approximately 60,000,000 training examples each. The 3 datasets using the stereochemistry-enumerated compounds (“stereo_enum”) have approximately 95,000,000 training examples each (Table 3). We see that there are fewer training examples in the final ML datasets than paths that were found for all of the datasets due to deduplication. The deduplication is least substantial for the orig datasets (∼7%), moderately substantial for stereo_resolved datasets (∼10%), and most substantial for stereo_enum datasets (∼18%).

**Table 3.** Number of training examples in each of the 9 machine learning datasets.

| **Dataset** | **Number of Original Paths** | **Number of Training Examples in the ML Dataset** |
|---|---|---|
| orig_KEGG | 24,738,068 | 22,932,801 |
| orig_closest_KEGG | 24,689,849 | 22,886,421 |
| orig_custom | 24,689,850 | 22,886,409 |
| stereo_resolved_KEGG | 66,589,970 | 59,518,479 |
| stereo_resolved_closest_KEGG | 66,589,970 | 59,518,519 |
| stereo_resolved_custom | 66,589,970 | 59,518,521 |
| stereo_enum_KEGG | 115,597,270 | 94,797,682 |
| stereo_enum_closest_KEGG | 115,597,270 | 94,797,682 |
| stereo_enum_custom | 115,597,270 | 94,797,682 |

As expected, source-target pairs separated by a higher reaction count are, on average, separated by a higher reaction atom path count (Figure 7A) and a lower mapped atom fraction between the source-target pairs (Figure 7B). We use mapped atom fraction instead of mapped atom path count here because changes in the number of mapped atoms can be due to differences in the size of the source and target compounds. To reduce this metabolite size bias, we simply divide mapped atom path count by the number of atoms in the smaller metabolite in the source-target pair. In Figure 7A, we observe a strong, positive linear relationship between the reaction count and the reaction atom path count separating source-target pairs (mean Pearson r = 0.99). However, there is an anomalous break in the pattern between reaction counts of 1 and 2 for the stereo_enum_custom dataset caused by reactant-product pairs between compounds that originally had ambiguously defined chiral centers. We view this as a likely artifact of KEGG’s incomplete reaction stereospecificity, which supports our decision to regress against the number of reaction atoms rather than the number of reactions. This could also explain why KEGG’s curation ignores certain stereochemical changes when defining reaction atoms. In Figure 7B, we observe a strong non-linear negative relationship between the fraction of atoms mapped and the reaction count between source-target pairs (mean Spearman ρ = -1).

**Figure 7.**
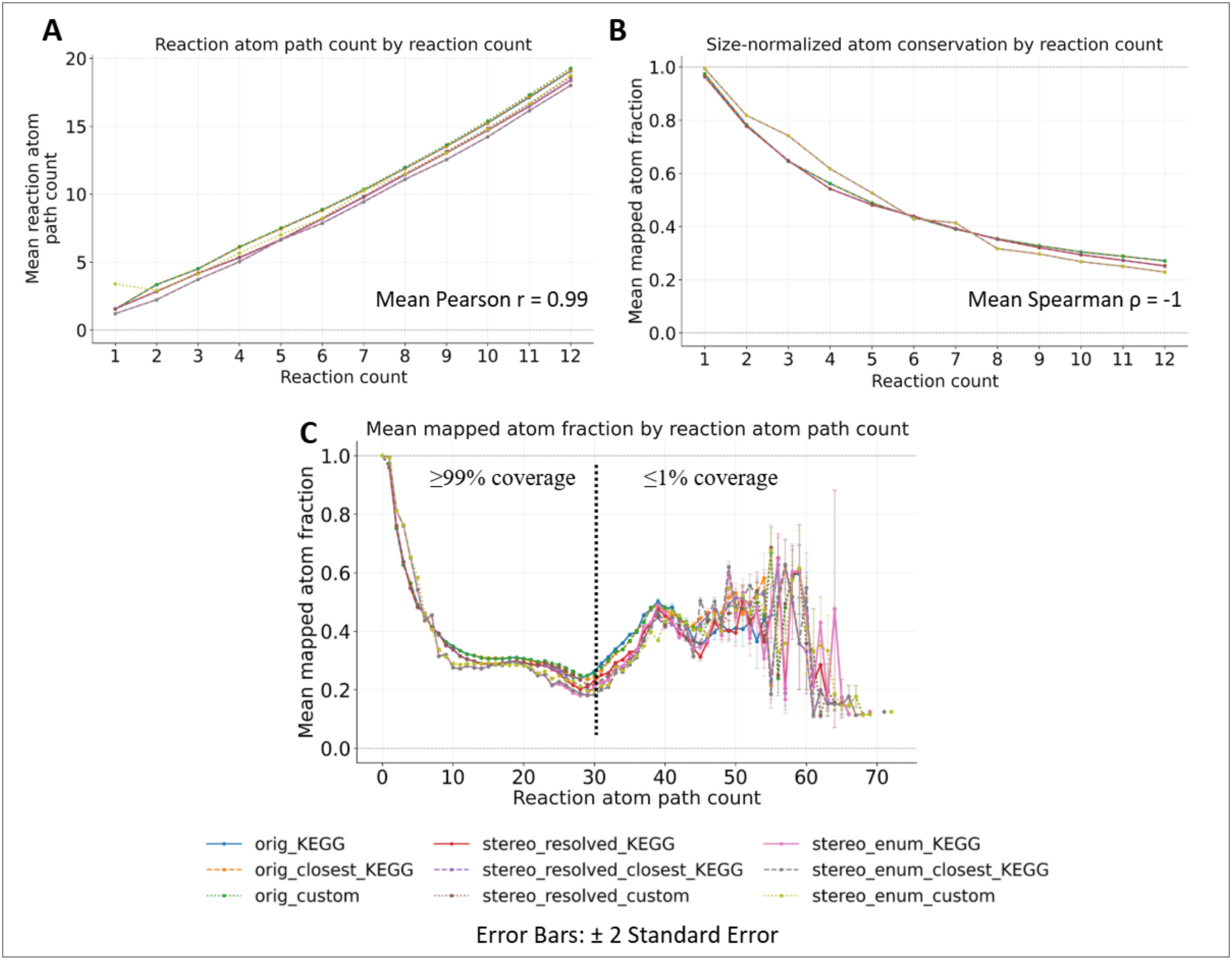
Relationships between reaction count and source-target pair characteristics across the 9 machine-learning datasets. (A) Mean reaction atom path count separating source-target pairs vs. the reaction count separating the source-target pairs; (B) Mean mapped atom fraction separating source-target pairs (i.e., the mapped atom path count divided by the number of atoms in the smaller compound in the pair) vs. the reaction count separating the source-target pairs; (C) Mean mapped atom fraction for source-target pairs as a function of reaction atom path count. The vertical dotted line at a reaction atom path count of 31 marks the threshold encompassing ≥99% of the source-target pairs, with ≤1% of observations exceeding this threshold. Error bars represent ±2 standard error units.

We also see that, on average, source-target pairs separated by a higher reaction atom path count have a lower mapped atom fraction with a strong non-linear negative association up to a reaction atom path count of approximately 30 (Figure 7C). However, this association is not true past a reaction atom path count of 30, with somewhat random variation in mapped fraction past a reaction atom path count of 40. This is partially explained by the extremely rare frequency of source-target pairs separated by high reaction atom path counts or mapped atom path counts, as shown by the label distributions in Figure 8. But these reaction paths may also represent preservation of certain chemical motifs across metabolism. For instance, we see that 50% of mapped atoms in source-target pairs separated by reaction atom path counts of more than 40 are in cyclic ring structures, compared to 38% across all source-target pairs and only 32% for pairs separated by reaction atom path counts of 10 or fewer, which indicates that ring structures are enriched across reaction paths with larger metabolic spans.

**Figure 8.**
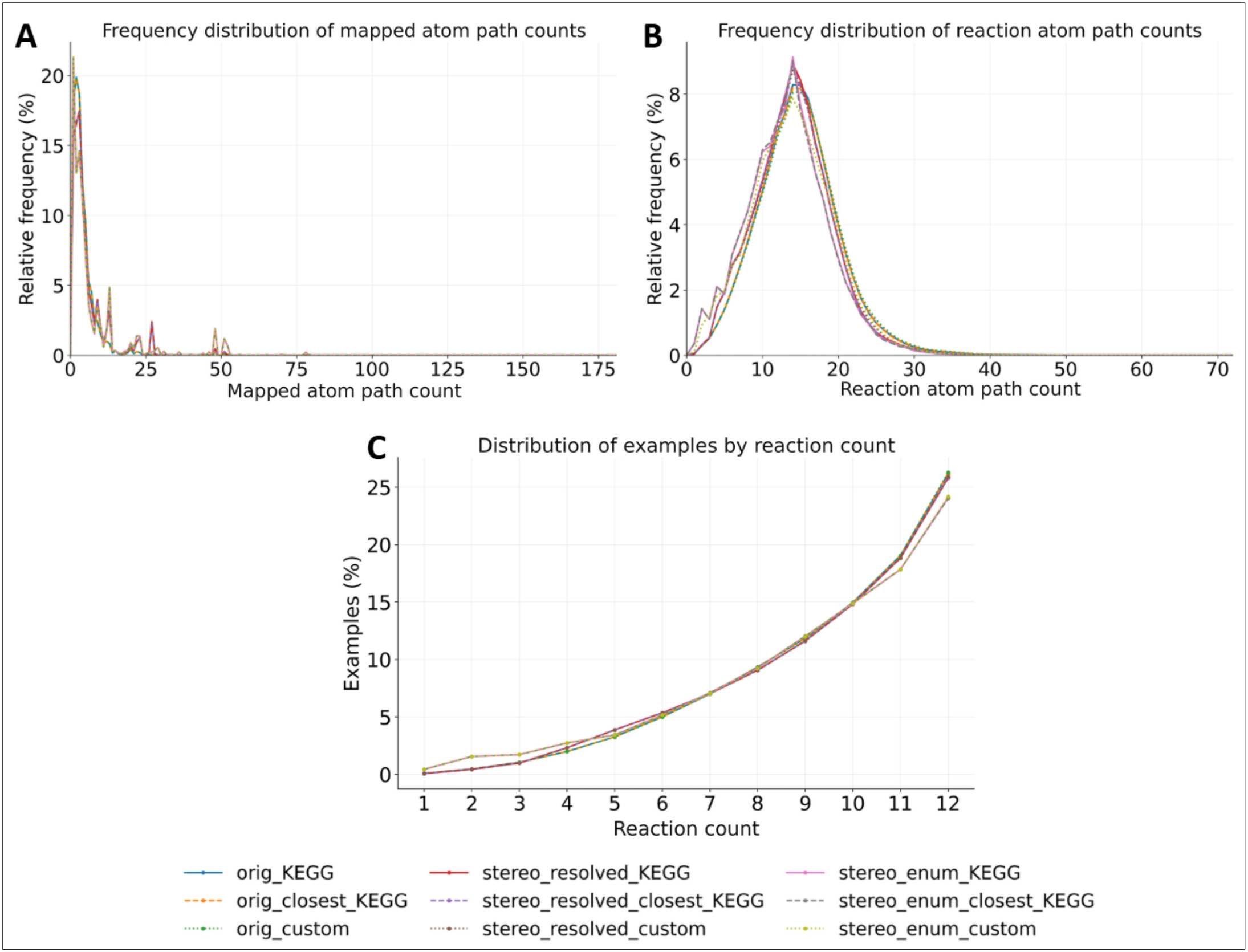
Dataset characteristics showing skews across training examples and labels. Frequency distributions of mapped atom path counts (A) and reaction atom path counts (B) separating source-target pairs across the 9 datasets. (C) Percentage of source-target pairs by reaction count in each dataset.

As shown by Figure 8C, all 9 datasets are skewed towards source-target pairs separated by a higher reaction count, as there are many more combinations of source-target pairs when reaction paths are longer, extending farther along the metabolic reaction network. Expectedly, the frequency distribution of mapped atom path count labels is also skewed towards small values (Figure 8A), as most source-target pairs separated by a high reaction count will have lower mapped atom path counts. However, there are small frequency spikes around 12, 25, and 50 mapped atom path counts that may represent certain well-preserved chemical motifs. Interestingly, even though longer reaction paths have higher average reaction atom path counts (Figure 7A), the frequency distribution of reaction atom path count labels is unimodal and relatively symmetric around a mode of 14, rather than being heavily skewed towards larger counts (Figure 8B). Extremely high reaction atom path count labels (40+) are rare outliers with low frequency, as shown by the long and very shallow right tail in Figure 8B. Moreover, the distribution of reaction atom path count labels is more uniform than the distribution of mapped atom path count labels.

As shown by both Figures 7 and 8, all 9 datasets exhibit very similar patterns and distributions. The changes in reaction atom identification algorithms and different compound sets therefore had relatively minor effects on the overall characteristics and label distributions of the datasets.

### 3.4. Model Regression Performance

As shown in Table 4, the R^2^ (coefficient of determination) for all of the reaction atom path count models is above 0.97, indicating that the models are very capable at regression. The performance of the mapped atom path count models is even better, with R^2^ at or above 0.99, with some models reaching > 0.999. The non-normalized mean absolute error (MAE) for all of the models is below 0.36, indicating that the average predictive error is less than 0.36 reaction atoms or mapped atoms. The average predictive error of mapped atom path count is also significantly lower than that of reaction atom path count. This is despite the mapped atom path count having a higher range of values than the reaction atom path count, and this is consistent with the R^2^ being higher for mapped atom path count models than reaction atom path count models. The models are generally very robust, with very low standard deviations across 100 CV iterations, indicating that sampling variability in the train/test splits minimally affects performance. Across the mapped atom path count models, the stereo_enum_KEGG model performed the best in predicting mapped atom path count. However, since the mapped atom path count labels are the same across KEGG, closest_KEGG, and custom versions of datasets in a group, the slight differences in performance between these sets of models primarily reflect slight differences in the optimized model hyperparameters selected during tuning. Conversely, reaction atom path count labels are slightly different between KEGG, closest_KEGG, and custom versions of the datasets, with the largest label differences seen in the stereo_enum datasets. We see that the models trained on stereo_enum_custom performed noticeably best in predicting reaction atom path count with ΔR^2^ = 0.004 to 0.008 versus stereo_enum_closest_KEGG and stereo_enum_KEGG, respectively. This is expected, since the custom algorithm reduces label confusion in comparison to KEGG-curated labels that ignore some stereochemical differences between metabolite pairs. But this label confusion was not as apparent in the smaller dataset groups where ΔR^2^ was at most 0.001 and primarily reflecting minor differences in hyperparameter tuning. Supplementary Table S2 shows the optimized model hyperparameters for each model and supplementary Figure S2 shows the distributions of the model performances as violin plots.

**Table 4.** Performance of the reaction atom path count and mapped atom path count regression models across the 9 machine-learning datasets after hyperparameter tuning, measured using the coefficient of determination (R^2^), mean absolute error (MAE), and root-mean-square error (RMSE). Values are reported as mean ± standard deviation across 100 cross-validation iterations. The model in red is the best model for its specific regression label. The R^2^ column of the mapped atom path count model displays 1 extra significant digit for both mean and standard deviation, since greater precision was needed to show differences.

|  | **Reaction Atom Path Count Model** |  |  | **Mapped Atom Path Count Model** |  |  |
| **Dataset** | **R<sup>2</sup>** | **MAE** | **RMSE** | **R<sup>2</sup>** | **MAE** | **RMSE** |
|---|---|---|---|---|---|---|
| orig_KEGG | 0.977±0.0005 | 0.340±0.0144 | 0.826±0.0087 | 0.9905±0.00040 | 0.081±0.0127 | 0.453±0.0096 |
| orig_closest_KEGG | 0.977±0.0005 | 0.344±0.0136 | 0.832±0.0087 | 0.9902±0.00044 | 0.082±0.0117 | 0.457±0.0103 |
| orig_custom | 0.976±0.0004 | 0.353±0.0140 | 0.862±0.0077 | 0.9902±0.00048 | 0.082±0.0134 | 0.456±0.0110 |
| stereo_resolved_KEGG | 0.984±0.0006 | 0.246±0.0206 | 0.648±0.0130 | 0.9947±0.00018 | 0.063±0.0153 | 0.498±0.0085 |
| stereo_resolved_closest_KEGG | 0.985±0.0005 | 0.247±0.0169 | 0.647±0.0097 | 0.9954±0.00011 | 0.141±0.0082 | 0.463±0.0058 |
| stereo_resolved_custom | 0.984±0.0007 | 0.261±0.0297 | 0.674±0.0135 | 0.9948±0.00028 | 0.066±0.0132 | 0.496±0.0128 |
| stereo_enum_KEGG | 0.984±0.0006 | 0.262±0.0303 | 0.677±0.0118 | 0.9995±0.00005 | 0.039±0.0081 | 0.266±0.0124 |
| stereo_enum_closest_KEGG | 0.988±0.0004 | 0.217±0.0275 | 0.589±0.0105 | 0.9993±0.00006 | 0.102±0.0092 | 0.316±0.0126 |
| stereo_enum_custom | 0.992±0.0002 | 0.160±0.0132 | 0.487±0.0056 | 0.9987±0.00006 | 0.064±0.0141 | 0.416±0.0105 |

Based on Table 4, there is a general difference in performance between each dataset group, with models trained and tested on stereo_enum datasets performing better than those trained and tested on the stereo_resolved and orig datasets. Models trained and tested on the “orig” datasets generally performed worse. These differences are expected given the over 2.6-fold increase in dataset size from “orig” to “stereo_resolved” and over 1.6-fold increase from “stereo_resolved” to “stereo_enum”.

Furthermore, as shown in Supplemental Figure S3, the models typically predict lower reaction and mapped atom path counts with less error than they do higher counts, though the magnitude of the change in error is not uniform across models and datasets. As the error in the number of atoms predicted goes up with increasing quartiles, the range and mean value of each quartile also go up. To compare model performance rather than deviation of raw atom counts, Figure 9 shows the normalized MAE (NMAE) for each quartile i.e. the MAE divided by the mean label value of that quartile. The NMAE of mapped atom path count actually goes down with increasing label quartile for three of the models trained on larger datasets (stereo_resolved_closest_KEGG, stereo_enum_closest_KEGG, and stereo_enum_custom) while remaining largely constant for the rest of the models. As for reaction atom path count, we generally see a slightly parabolic NMAE. Importantly, NMAE is less than 0.035 where it matters most, i.e. when mapped atom path counts are large and reaction atom path counts are small. In the best models, NMAE is less than 0.016 where it matters most.

**Figure 9.**
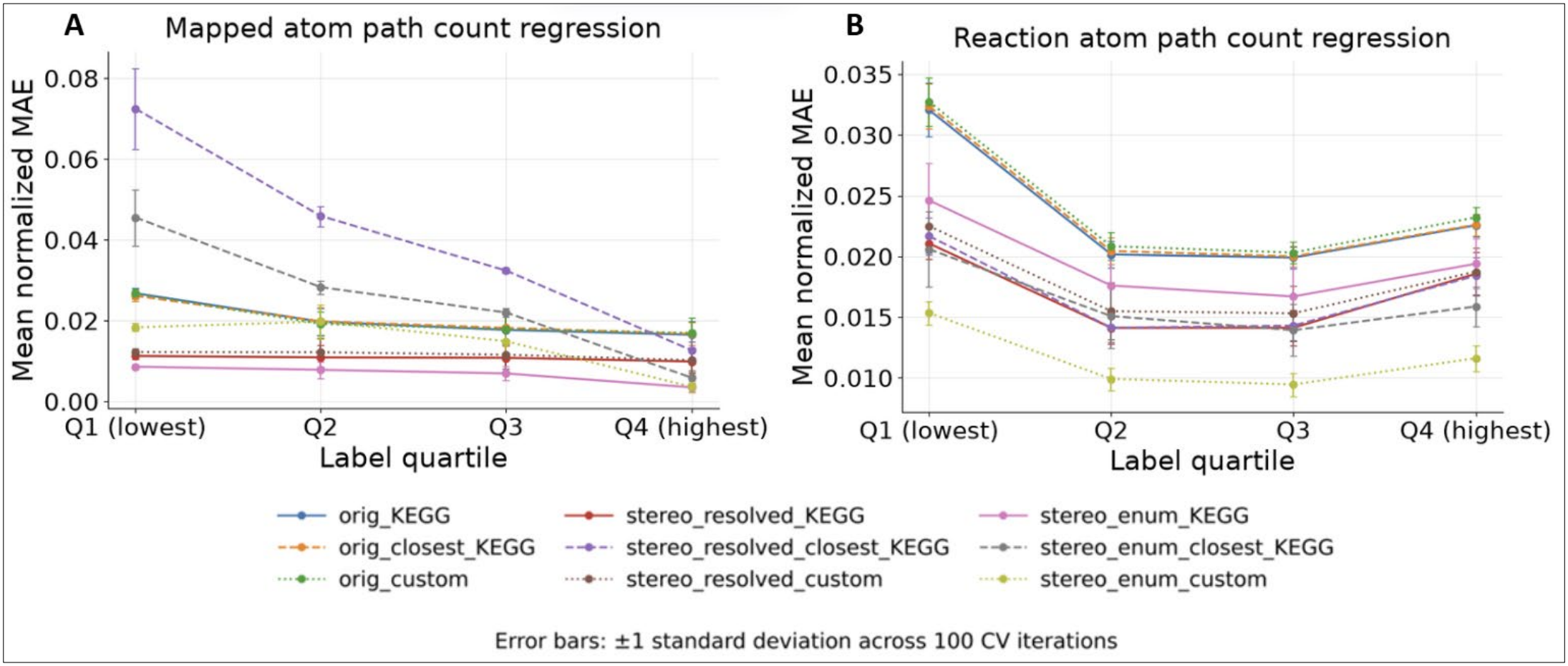
Test performance post-hyperparameter tuning of models trained using all 9 datasets stratified by label quartile, measured using normalized mean absolute error (NMAE) of the mapped atom path count (A) and reaction atom path count (B) regression models. Values are reported as mean NMAE ± standard deviation as error bars across 100 cross-validation iterations.

## 4. Discussion

In this study, we developed a computational framework for determining and predicting the number of reaction atoms and mapped atoms separating endpoint metabolite (source-target) pairs across metabolic reaction networks. This framework includes a deterministic RDM algorithm for identifying reaction atoms in reactant-product pairs, a chirality matching and resolution process, an optimized reaction path search algorithm, and a machine-learning pipeline for the regression of reaction atom path counts and mapped atom path counts across reaction paths. Reaction atoms provide a way of quantifying chemical reactions and transformations, while mapped atoms provide a way of measuring conservation of matter across reactions. Combining these metrics gives what we call metabolic span, providing a measure of chemical distance between metabolites along metabolic networks. Moreover, our best reaction atom path count regression model (stereo_enum_custom) had a mean R^2^ of 0.992 ± 0.0002 with a mean MAE of 0.160 ± 0.0132, and our best mapped atom path count regression model (stereo_enum_KEGG) had an R^2^ of 0.9995 ± 0.00005 with a mean MAE of 0.039 ± 0.0081. As shown by the high accuracy of our machine-learning models, these metrics can be successfully regressed based on the chemical structures of endpoint (source and target) compounds. This framework therefore provides a way of relating metabolites along metabolic networks, offering a new approach for placing orphan metabolites within metabolic pathways.

Our custom RDM classification algorithm was able to reproduce KEGG’s manually curated reaction atom identifications with high accuracy (98.7%), which is significantly higher than that of the E-zyme 1 and E-zyme 2 tools used to provide the original, uncurated annotations. The high accuracy of our algorithm shows that the manual curation process of RDM patterns can largely be reproduced and computationally streamlined, which is highly useful for expanding future datasets beyond KEGG compound pairs without requiring manual curation. The remaining discrepancies were largely due to seemingly differing manual curation processes by KEGG, which could not be fully reproduced and often ignored certain stereochemical differences unrelated to identified reaction atoms. Our deterministic algorithm removes confusion due to these stereochemical discrepancies in manual curation. Likely, the manual curation process is dealing with stereochemical ambiguity issues in the KEGG compound entries themselves. Nevertheless, it is possible that the chemical guidelines used for classifications differ between our algorithm and KEGG’s curation process, even though the final atom classifications are very similar. Unfortunately, KEGG provides very little information regarding its own classification guidelines beyond basic intuition of the RDM concepts. Our algorithm offers significantly more transparency of the underlying chemical guidelines while also providing substantial flexibility for varying classification guidelines for different future tasks.

Stereochemistry, specifically carbon chirality, became a concern with the data, as a non-negligible portion of KEGG’s compounds contained chirally unspecified centers. We estimated that this may create confusion during machine-learning regression, especially when chirality plays a role in reaction atom classification and many metabolic reactions are stereospecific [28]. By resolving chirality and matching stereoisomer reactant-product pairs, we were able to reduce the risk of downstream confusion and obfuscation of meaningful stereochemical transformations within the dataset. The resulting stereochemistry-resolved datasets offered more detailed chemical representations while also creating a larger dataset with more stereoisomer variants of source-target pairs. These improvements started to matter in model performance on the larger “stereo_enum” datasets.

Our optimal path enumeration algorithm allows for the determination of chemically optimized reaction paths between source-target pairs separated by multiple reactions, allowing for the calculation of the metabolic span metrics across metabolic networks. Unlike many prior shortest-path algorithms that minimize the number of reactions (reaction count) [29], our algorithm offers a more chemically detailed representation of reaction paths at the atom-level resolution by prioritizing conservation of matter and minimizing transformation activity to find the most biochemically representative optimal path between metabolites based on metabolic span. Such paths enable flexible optimization of metabolic fluxes [30]. Additionally, our algorithm avoids enumerating every possible path to find optimal paths by only maintaining sets of representative paths and discarding their subsets. This optimized algorithm allows for deep searching throughout a metabolic network at more than 12 reaction steps within hours, as opposed to a naive enumeration that becomes computationally infeasible at more than 5 reaction steps. Our algorithm also avoids garden-path issues caused by a fully greedy path search approach. Subsequently, the large number of source-target pair combinations found by the path algorithm can be turned into machine-learning training examples, with the metabolic span metrics as training labels. However, because there are far more combinations of source-target pairs along longer reaction chains as opposed to shorter ones, the generated datasets were skewed towards source-target pairs separated by a higher number of reactions (i.e., higher reaction atom path count and lower mapped fraction). The algorithm is also reusable and generalizable to all metabolic networks with atom mappings and reaction atom annotations.

Across all source-target pairs found using our path search, relationships between metabolic span metrics and reaction counts follow expectations. We see that the reaction atom path count increases linearly with reaction count, which reflects the accumulation of chemical transformations across metabolic reactions. We also see that the mapped fraction of atoms decreases non-linearly with reaction count, which reflects how fewer atoms are typically conserved between metabolites separated by longer reaction paths. Interestingly, the non-linear nature of this relationship supports the assessment that reaction count alone is not a sufficiently precise metric for measuring metabolic span. Similarly, a negative non-linear relationship was observed between mapped atom fraction and reaction atom path count, which reflects the loss of atoms as chemical transformations accumulate. Interestingly, this relationship generally does not appear to hold across source-target pairs separated by a reaction atom path count greater than approximately 30. However, this is likely due to the scarcity of examples in that range, as those are mostly outliers. We also see that ring structures are enriched across reaction paths with larger metabolic spans. Furthermore, these relationships, as well as the distribution of training labels, are generally consistent across all 9 datasets with slightly different compound representations and reaction atom definitions, indicating that the modifications between the datasets had minimal impacts on the aforementioned relationships. These relationships support the use of metabolic span as a higher-resolution metric for estimating the chemical distance separating metabolites across networks while also showing the complementary nature of information provided by mapped atoms and reaction atoms.

Across the 9 datasets, the accuracy of machine learning regression of reaction atom path count and mapped atom path count between source-target pairs was consistently high (R^2^ > 0.97) with very high model robustness across cross-validation iterations, indicating that random sampling during training did not significantly affect final model performance. Firstly, we observe that the regression accuracy of mapped atom path count is significantly higher (> 20 standard deviations for models trained on similar datasets) than that of reaction atom path count. This is consistent with expectations given the complex definition of reaction atoms as opposed to that of mapped atoms, for which the regression task may be partially simplified into a substructure comparison. Secondly, we see that models trained on stereo_enum datasets performed significantly better (up to 25 standard deviations of improvement) than those trained on stereo_resolved datasets, while models trained on orig datasets performed significantly worse. We estimate that this is due to the much larger number of training examples in the stereo_enum and stereo_resolved datasets as well as reduced confusion provided by stereoisomer resolution for the reaction atom path count labels. Thirdly, we observe that there is generally no significant difference in regression performance for models trained on datasets using the KEGG, closest_KEGG, and custom reaction atom definitions, which is expected since there are no differences between the three for mapped atom path count labels and minor differences for reaction atom path count labels. Although our custom deterministic RDM algorithm is able to remove reaction atom inconsistencies in manual curation, it does not have a noticeable impact on model performance, except for the largest group of datasets, i.e. stereo_enum. Moreover, this highlights the models’ regression robustness across different reaction atom definitions, opening the possibility for experimentation with varied definitions in the future. Lastly, we see relatively strong regression performance with compound vectors generated using an atom color bond-depth of 1, with only marginal gains for higher bond depths, indicating that a bond-depth of 1 provides sufficient information about molecular substructures for successful regression in our tasks.

Although predictive accuracy was high across all datasets, prediction error was not uniform across all dataset labels. However, for the best models, NMAE was very constant with increasing mapped atom path count quantiles and mostly constant (slight parabolic curve) with increasing reaction atom path count quantiles. For the best models, NMAE was around 0.01 (1%) for mapped atom path counts and around 0.02 (2%) for reaction atom path counts. For the placement of orphan metabolites within metabolic networks, this is desirable as it allows for higher-accuracy comparisons of an orphan metabolite to close neighbors when closing in on a position within the network. While previous machine-learning approaches have demonstrated successful prediction of metabolite-pathway associations from chemical structure [5], our framework extends these approaches by providing methods for regressing metrics useful for metabolite placement within pathways. Therefore, these results support the use of metabolic span as a higher-resolution metric for relating metabolites and potentially enabling the placement of orphan metabolites within metabolic networks.

Some limitations should be considered when interpreting the results of this study. Primarily, the data sourced from KEGG are somewhat limited, with only approximately 8,000 unique compounds and 10,000 reactant-product pairs. It can therefore be difficult to tell whether our metrics and regression performance will fully generalize to other parts of metabolism not represented in KEGG. However, the KEGG-based regression models should be well suited for facilitating orphan metabolite placement within KEGG-defined metabolic networks. Additionally, it can be difficult to tell whether the metabolic span metrics are the most chemically meaningful based on the selection criteria for reaction atom classification and optimal path determination. For instance, weighting all types of reaction atoms equally may be an oversimplification of all biochemical transformations. Future studies can explore the applications and generalization of our methods to different datasets with different reaction atom classification criteria.

## 5. Conclusions

In this study, we developed a computational framework for quantifying and predicting metabolic span between pairs of metabolites across metabolic reaction networks. By combining a deterministic RDM classification algorithm, stereochemistry resolution, an optimized reaction path search algorithm, and machine-learning regression models, we demonstrated that atom-level chemical transformations and atom conservation across metabolic networks can be quantified and accurately predicted from the chemical structures of source-target pairs. Our best reaction atom path count regression model had a mean R^2^ of 0.992 ± 0.0002 with a mean MAE of 0.160 ± 0.0132, and our best mapped atom path count regression model had an R^2^ of 0.9995 ± 0.00005 with a mean MAE of 0.039 ± 0.0081. The high regression accuracy across different compound representations and reaction atom classification guidelines demonstrates the potential of these methods for estimating metabolic relationships without requiring prior knowledge of the reactions connecting two metabolites. Together, these methods provide a foundation for more precisely relating known and orphan metabolites within metabolic networks, with the potential to improve the biological interpretation of incompletely annotated metabolomic datasets.

## Abbreviations

The following abbreviations are used in this manuscript:

KEGG: Kyoto Encyclopedia of Genes and Genomes
RDM: Reaction atom/Difference region/Matched region
RCLASS: Reaction Class
KCF: KEGG Chemical Function
MLP: Multilayer Perceptron
CV: Cross-Validation
MAE: Mean Absolute Error
NMAE: Normalized Mean Absolute Error
RMSE: Root Mean Square Error
ML: Machine Learning
ETKDGv3: Experimental-Torsion Knowledge Distance Geometry, version 3
NP: Nondeterministic Polynomial Time (as in NP-complete)

## Supplementary Materials

The following supporting information can be downloaded at [link]. Text S1: Detailed Algorithm Description and Conditions; Text S2: RDM Classification Discrepancies and Error Annotations; Figure S1: Example Page from the Annotated RDM Errors PDF; Figure S2: Violin Plot of Model Performance by Dataset; Figure S3: Average MAE per Quartile across 100 CV Iterations for Each Dataset; Table S1: Regression Performance Comparison between 0, 1, 2, and 3 Bond-Depth Feature Vectors for the orig_KEGG Dataset; Table S2: Hyperparameter Search Space and Optimal Hyperparameters by Regression Task and Dataset; Supplementary File: Annotated RDM Errors.

## Author Contributions

Conceptualization, H.N.B.M.; methodology, H.N.B.M., E.L.S‥; software, E.L.S., E.D.H.; validation, E.L.S., E.D.H., H.N.B.M.; formal analysis, E.L.S., E.D.H.; investigation, E.L.S., E.D.H‥; resources, H.N.B.M‥; data curation, E.L.S‥; writing—original draft preparation, E.L.S., H.N.B.M‥; writing—review and editing, H.N.B.M., E.D.H‥; visualization, E.L.S., E.D.H‥; supervision, H.N.B.M‥; project administration, H.N.B.M‥; funding acquisition, H.N.B.M. All authors have read and agreed to the published version of the manuscript.

## Data Availability Statement

The data, code, and results that support full computational scientific reproducibility of this work are available via Zenodo at https://doi.org/10.5281/zenodo.25343226.

## Acknowledgments

We thank the University of Kentucky Center for Computational Sciences and National Science Foundation grant number 2216140 for their support and associated computing resources.

## Appendix A

**Table A1.** Glossary of pertinent terminology used throughout this paper.

| **Term** | **Definition** |
|---|---|
| Reactant-Product Pair | A pairing of one of the reactants and one of the products of a reaction where the reactant and product have matched atoms. Since a reaction can contain multiple reactants and multiple products, it follows that a reaction can contain multiple reac-tant-product pairs. However, given that most reactions are bi-directional, which side represents the reactants versus the products is arbitrary. |
| RDM Pattern | The groups of reaction atoms, difference atoms, and matched atoms between a reactant-product pair across a reaction (reac-tion center, difference region, and matched region, respec-tively, using KEGG’s terminology). |
| Reaction Atom | An atom that undergoes a significant chemical change (typi-cally a direct bond change) across the reaction between a reac-tant-product pair. A reactant-product pair can contain multiple reaction atoms. |
| Difference Atom | An atom that is lost or gained across a reaction between a reac-tant-product pair. |
| Matched Atom | An atom that experiences no significant chemical change across a reaction between a reactant-product pair. |
| Mapped Atom | The analogous pair of atoms across a reactant-product pair that exist in both the reactant and the product. The set of mapped atoms is the union of the reaction atoms and the matched atoms. |
| Reaction Atom Count | The number of reaction atoms in a reactant-product pair. |
| Mapped Atom Count | The number of mapped atoms in a reactant-product pair. |
| Reaction Path | A chain of reactions within a metabolic network from the per-spective of two metabolites. The path begins with a source compound and ends with a target compound with a sequence of reactant-product pairs in between, where the product of the previous reactant-product pair serves as the reactant of the next one. |
| Source Metabolite | The initial reactant in a reaction path and the reactant of the first reactant-product pair in the path. |
| Target Metabolite | The final product of a reaction path and the product of the last reactant-product pair in the path. |
| Source-Target Pair | As a pair, the source metabolite and target metabolite of a reac-tion path. |
| Reaction Atom Path Count | The sum of reaction atom counts across all the reactant-prod-uct pairs of a reaction path. This count increases as the number of reactions separating the source metabolite and target metab-olite increases. |
| Mapped Atom Path Count | The number of atoms that map between the source-target pair. This count generally decreases as the number of reactions sep-arating a source metabolite and target metabolite increases. |
| Reaction Count | The number of reactions occurring in a reaction path, provid-ing a less precise metric for metabolic span. Equivalent to the number of reactant-product pairs. |
| Metabolic Span | How “close” a source metabolite is to a target metabolite with respect to a metabolic network. Metabolites that are closely re-lated within a network path or pathway would typically have a shorter but thicker span (i.e., fewer reaction atoms, but more mapped atoms) compared to metabolites that are separated by a long chain of reactions. Metabolic span is quantified in this work using the reaction atom path count and the mapped atom path count. |

## References

1. DeBerardinis, R.J.; Thompson, C.B. Cellular metabolism and disease: what do metabolic outliers teach us? Cell 2012, 148, 1132–1144, doi:10.1016/j.cell.2012.02.032.

2. de Jonge, N.F.; Mildau, K.; Meijer, D.; Louwen, J.J.R.; Bueschl, C.; Huber, F.; van der Hooft, J.J.J. Good practices and recommendations for using and benchmarking computational metabolomics metabolite annotation tools. Metabolomics 2022, 18, 103, doi:10.1007/s11306-022-01963-y.

3. Novoa-Del-Toro, E.M.; Witting, M. Navigating common pitfalls in metabolite identification and metabolomics bioinformatics. Metabolomics 2024, 20, 103, doi:10.1007/s11306-024-02167-2.

4. Chaleckis, R.; Meister, I.; Zhang, P.; Wheelock, C.E. Challenges, progress and promises of metabolite annotation for LC-MS-based metabolomics. Curr. Opin. Biotechnol. 2019, 55, 44–50, doi:10.1016/j.copbio.2018.07.010.

5. Huckvale, E.D.; Thompson, P.T.; Flight, R.M.; Moseley, H.N.B. High-Quality Predicted Metabolite-Pathway Annotations Expand Pathway Coverage and Increase Enriched Pathway Detection Across Metabolomics Datasets. Metabolites 2026, 16, doi:10.3390/metabo16080545.

6. Waller, T.C.; Berg, J.A.; Lex, A.; Chapman, B.E.; Rutter, J. Compartment and hub definitions tune metabolic networks for metabolomic interpretations. Gigascience 2020, 9, doi:10.1093/gigascience/giz137.

7. Xia, J.; Wishart, D.S. MetPA: a web-based metabolomics tool for pathway analysis and visualization. Bioinformatics 2010, 26, 2342–2344, doi:10.1093/bioinformatics/btq418.

8. Huckvale, E.D.; Powell, C.D.; Jin, H.; Moseley, H.N.B. Benchmark dataset for training machine learning models to predict the pathway involvement of metabolites. Metabolites 2023, 13, 1120, doi:10.3390/metabo13111120.

9. Kanehisa, M.; Goto, S. KEGG: Kyoto encyclopedia of genes and genomes. Nucleic Acids Res. 2000, 28, 27–30, doi:10.1093/nar/28.1.27.

10. Kanehisa, M. Toward understanding the origin and evolution of cellular organisms. Protein Sci. 2019, 28, 1947–1951, doi:10.1002/pro.3715.

11. Kanehisa, M.; Furumichi, M.; Sato, Y.; Matsuura, Y.; Ishiguro-Watanabe, M. KEGG: biological systems database as a model of the real world. Nucleic Acids Res. 2025, 53, D672–D677, doi:10.1093/nar/gkae909.

12. Kanehisa, M.; Furumichi, M.; Sato, Y.; Matsuura, Y.; Ishiguro-Watanabe, M. KEGG for characterizing genomes and pathways in the biosphere. Nucleic Acids Res. 2026, doi:10.1093/nar/gkag1042.

13. Kotera, M.; Okuno, Y.; Hattori, M.; Goto, S.; Kanehisa, M. Computational assignment of the EC numbers for genomic-scale analysis of enzymatic reactions. J. Am. Chem. Soc. 2004, 126, 16487–16498, doi:10.1021/ja0466457.

14. Muto, A.; Kotera, M.; Tokimatsu, T.; Nakagawa, Z.; Goto, S.; Kanehisa, M. Modular architecture of metabolic pathways re-vealed by conserved sequences of reactions. J. Chem. Inf. Model. 2013, 53, 613–622, doi:10.1021/ci3005379.

15. Kanehisa, M.; Goto, S.; Sato, Y.; Kawashima, M.; Furumichi, M.; Tanabe, M. Data, information, knowledge and principle: back to metabolism in KEGG. Nucleic Acids Res. 2014, 42, D199–205, doi:10.1093/nar/gkt1076.

16. Jin, H.; Moseley, H.N.B. Hierarchical Harmonization of Atom-Resolved Metabolic Reactions across Metabolic Databases. Metabolites 2021, 11, 431, doi:10.3390/metabo11070431.

17. Jin, H.; Moseley, H.N.B. md_harmonize: A Python Package for Atom-Level Harmonization of Public Metabolic Databases. Metabolites 2023, 13, 1199, doi:10.3390/metabo13121199.

18. Yamanishi, Y.; Hattori, M.; Kotera, M.; Goto, S.; Kanehisa, M. E-zyme: predicting potential EC numbers from the chemical transformation pattern of substrate-product pairs. Bioinformatics 2009, 25, i179–86, doi:10.1093/bioinformatics/btp223.

19. Moriya, Y.; Yamada, T.; Okuda, S.; Nakagawa, Z.; Kotera, M.; Tokimatsu, T.; Kanehisa, M.; Goto, S. Identification of Enzyme Genes Using Chemical Structure Alignments of Substrate-Product Pairs. J. Chem. Inf. Model. 2016, 56, 510–516, doi:10.1021/acs.jcim.5b00216.

20. rdkit/rdkit: 2025_03_6 (Q1 2025) Release. Zenodo 2025, doi:10.5281/zenodo.16996017.

21. Wang, S.; Witek, J.; Landrum, G.A.; Riniker, S. Improving Conformer Generation for Small Rings and Macrocycles Based on Distance Geometry and Experimental Torsional-Angle Preferences. J. Chem. Inf. Model. 2020, 60, 2044–2058, doi:10.1021/acs.jcim.0c00025.

22. Lovász, L.; Plummer, M. Matching Theory; American Mathematical Society: Providence, Rhode Island, 2009; ISBN 9780821847596.

23. Dijkstra, E.W. A note on two problems in connexion with graphs. Numer. Math. 1959, 1, 269–271, doi:10.1007/BF01386390.

24. Huckvale, E.D.; Moseley, H.N.B. Predicting the pathway involvement of metabolites based on combined metabolite and pathway features. Metabolites 2024, 14, 266, doi:10.3390/metabo14050266.

25. Huckvale, E.D.; Moseley, H.N.B. Chemical Structure Representation Standardization Is Needed to Generalize Metabolite-Pathway Involvement Prediction Across KEGG, Reactome, and MetaCyc Knowledgebases. Metabolites 2026, 16, doi:10.3390/metabo16060357.

26. Collette, A. Python and HDF5; O’Reilly, 2013;

27. Akiba, T.; Sano, S.; Yanase, T.; Ohta, T.; Koyama, M. Optuna: A Next-generation Hyperparameter Optimization Framework. In Proceedings of the 25th ACM SIGKDD International Conference on Knowledge Discovery & Data Mining -KDD ‘19; ACM Press: New York, New York, USA, 2019; pp. 2623–2631.

28. Bearne, S.L. Through the looking glass: chiral recognition of substrates and products at the active sites of racemases and epimerases. Chem. Eur. J 2020, 26, 10367–10390, doi:10.1002/chem.201905826.

29. Kim, S.M.; Peña, M.I.; Moll, M.; Bennett, G.N.; Kavraki, L.E. A review of parameters and heuristics for guiding metabolic pathfinding. J. Cheminform. 2017, 9, 51, doi:10.1186/s13321-017-0239-6.

30. Schuetz, R.; Zamboni, N.; Zampieri, M.; Heinemann, M.; Sauer, U. Multidimensional optimality of microbial metabolism. Science 2012, 336, 601–604, doi:10.1126/science.1216882.

