## Supplemental File 1 for "Machine Learning Regression of Reaction and Mapped Atoms Between Metabolites Across Metabolic Networks"


### 1. Supplementary RDM Classification Methods and Results

*Text S1. Detailed Algorithm Description and Conditions*

We provide the following expanded description of our custom RDM classification algorithm’s guidelines in order to explain the chemical intuition behind our programmed implementation. Our code, available in the Zenodo item, is also annotated with inline comments indicating the location of the implementation of each of the following classification criteria. Section 5 indicates important exceptions to consider.

Given one reactant molecule and one product molecule represented as individual graphs (atoms are nodes, bonds are edges) with 2D-positioned atoms mapped across the reaction using atom mapping numbers, heavy atoms (i.e., not hydrogens) are considered under the following guidelines, except in section 4.6.6 where all atoms are used for 3D alignment.

1. Any atom that meets the following condition is a **difference atom**:
   - 1.1. The atom mapping number appears on only one of the two molecules (i.e., only in the reactant molecule or only in the product molecule).

2. For the purposes of identifying reaction atoms, an atom that meets ANY of the following conditions is considered **type 1**:
   - 2.1. ALL of the following are true:
      - 2.1.1. The atom is not in an aromatic structure in either the reactant or the product; and
      - 2.1.2. For all bonds that change across the reaction, the atom’s neighbor is of the same element as the atom in both the reactant and product.

     *or*
   - 2.2. ALL of the following are true:
      - 2.2.1. The atom is in a cyclic (including aromatic) configuration in either the reactant or the product; and

      2.2.2. AT LEAST one of the following is true:

         2.2.2.1. The atom does not change KEGG Atom Type across the reaction;

         2.2.2.2. For all bonds that change across the reaction, the atom’s neighbor is in a cyclic configuration; or

         2.2.2.3. For all bonds that change across the reaction, the atom’s neighbor is of the same element as the atom.

3. For the purposes of identifying reaction atoms, any atom that does not meet the conditions for type 1 is considered **type 2**.

4. A non-difference atom is a **reaction atom** if ANY of the following conditions are met, EXCEPT in circumstances described in section 5:

   4.1. The atom is a metal, AND the charge of the atom changes across the reaction;

   4.2. There is a major change in the atom’s bonding neighborhood (i.e., it meets ANY of the following conditions):

      4.2.1. The number of the atom’s bonding domains changes; OR

      4.2.2. The set of unique neighbors (determined by the atom mapping number) changes across the reaction.

   4.3. The atom is type 1, AND the atom’s bonding set changes (i.e., it meets ALL of the following conditions):

      4.3.1. The atom is considered type 1 under Section 2; and

      4.3.2. The atom’s set of bonds, defined as the count of each type of bond (single/double/triple) the atom has, changes across the reaction (e.g., the atom has two double bonds and two single bonds in the reactant, but it has one double bond and three single bonds in the product).

   4.4. The atom is type 2, AND the atom’s bonding environment changes in any way. Single/double bond flips qualify even if the atom’s bonding set does not change as defined in 4.3.2.

   4.5. Alkene stereochemistry changes, in which case, both carbons are reaction atoms (i.e., it meets ALL of the following conditions):

      4.5.1. The double bond is maintained (no flips or changes), AND neither of the carbons is a reaction atom or difference atom;

      4.5.2. The original molfile identifies the double bond as stereogenic; and

      4.5.3. There is a cis/trans flip (parity difference), calculated using the 2D coordinates of the atom and its neighbors.

   4.6. The atom’s chirality changes under certain conditions (i.e., it meets ALL of the following conditions):

      4.6.1. No reaction atoms were identified so far (from sections 4.1 to 4.5);

      4.6.2. The atom is a carbon;

      4.6.3. The atom is identified as a chiral center (by RDKit or from annotations in the original molfile);

      4.6.4. Chirality is specified for the atom on both the reactant and product sides;

      4.6.5. None of the atom’s neighbors are of an unspecified element; and

      4.6.6. 3D superpositioning of the atom and its neighbors between the reactant and the product yields an RMSD (root mean square deviation) $> 0.7$ (i.e., incompatible chirality).

   4.7. The atom meets all conditions under 4.6 EXCEPT 4.6.4, AND no reaction atoms have been identified up to this point (4.1-4.6);

   4.8. The atom meets all conditions under 4.6 EXCEPT 4.6.4 and 4.6.5, AND no reaction atoms have been identified up to this point (4.1-4.7); or

   4.9. A double-bonded atom meets all conditions for a double bond stereo change (4.5.1-4.5.3) despite not being a carbon, AND no reaction atoms have been identified up to this point (4.1-4.8).

5. Exceptions to the algorithm described above in section 4 are as follows:

   5.1. Any atom whose KEGG Atom Type is either N4x OR N5x across the reaction can only be a reaction atom if:

      5.1.1. The atom is bonded to a reaction atom identified under sections 4.1-4.4 OR the number of difference atoms (identified in section 1) is 0; and

      5.1.2. The atom is itself a reaction atom under sections 4.1-4.4.

   5.2. Any atom whose element is S or O and meets ANY of the following conditions cannot be a reaction atom under 4.3 or 4.4:

      5.2.1. The atom is in an aromatic configuration in both the reactant and product; or

      5.2.2. The atom only has single and/or double bonds to its neighbors, AND its aromaticity does not change across the reaction.

6. An atom that does not meet the conditions for “difference atom” or “reaction atom” is considered a **matched atom**.

### *Text S2. RDM Classification Discrepancies and Error Annotations*

In addition to this algorithmic description, we have manually annotated the remaining discrepancies in reaction atom identification between our custom algorithm and KEGG’s curated RCLASS dataset. These annotations are provided in the “Annotated RDM Errors” supplementary PDF. Each page shows a single reactant-product pair with its KEGG ID formatted as [RCLASS_ID]_[Compound_ID]_[Compound_ID], label error, and 2D visualizations, as exemplified in Figure S1. The label error indicates the unordered KEGG atom types of the misidentified reaction atoms, whether the associated error is an overcount (i.e., our algorithm identified a reaction atom that was not identified by KEGG) or an undercount, and the number of those errors. The first 2D representation shows our custom algorithm’s reaction atom (red) and difference atom (blue) identifications with atom mappings. The second 2D representation shows E-zyme 2’s on-the-fly RDM identifications with KEGG atom types shown. The E-zyme 2 representation also shows chiral centers with defined stereochemistry, which our representation does not.

Comments are added with error categorization numbers (see annotation key below in Text S2) and additional explanations when necessary to indicate the cause of the misidentifications. “O” indicates an overcount of reaction atoms, while “U” indicates an undercount. The comments and error categorization numbers used may provide a plausible explanation for the inconsistency from a chemical or algorithmic point of view; however, we estimate that most, if not all, of these inconsistencies stem simply from inconsistencies in KEGG’s manual curation process.

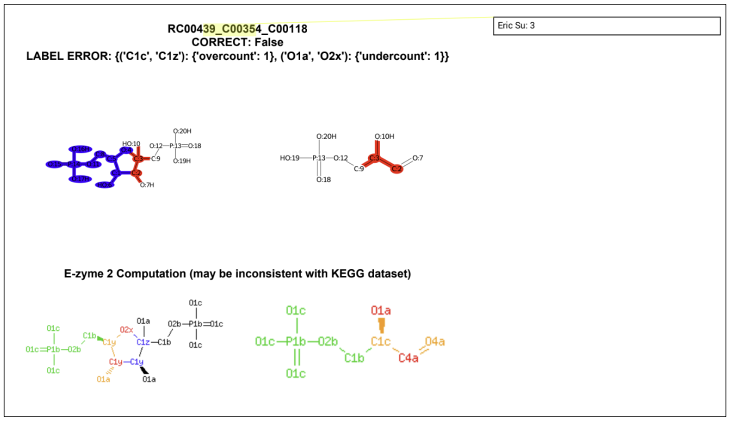


**Figure S1.** Example page from the Annotated RDM Errors PDF.

1. (U) No significant chiral change detected due to ambiguous or unspecified chirality on one side.

2. (U) Chiral change detected but ignored due to the presence of difference atoms or reaction atoms resulting from bonding changes.

3. (U/O) Incorrect atom mappings.

4. (U) Atom on the other side of a ring identified by KEGG as being the source of loss/gain of aromaticity not identified by our algorithm.

5. (O) C=C stereo changes ignored by KEGG for an unclear reason.

6. (U) C=C stereo check is never run because the original molfiles from KEGG did not indicate this double bond as stereogenic. Removing this clause reduces accuracy by causing substantial overcounts.

7. (U) Our algorithm currently only considers C=C bonds for stereo changes. Expanding this to C=N or others causes significant overcounts.

8. (O) KEGG seems to sometimes apply non-standard rules when analyzing the bonding set change for carbons bonded to nitrogens (e.g., C2c), ignoring some changes.

9. (U) Cyclic carbons bonded to oxygens are counted as reaction atoms by KEGG when bonds change, but the bonding set does not.

10. (O) Atom bonding set does not change (labile flip), so KEGG does not count a reaction atom. However, our algorithm applies the stricter bonding environment standard because conditions described in 2.2.2 are not met. Was not able to find a better algorithm.

11. (O) Atom bonding set changes, but KEGG does not count a reaction atom because it is considered as a secondary effect.

12. (O) Triple bond related random flip.

13. (U) No chiral change detected despite specified stereo.

### 2. Supplementary Machine-Learning Results

**Table S1**. Regression performance ($R^2$) comparison between 0, 1, 2, and 3 bond-depth feature vectors for the orig_KEGG dataset.

| Bond Depth | Reaction Atom Path Count Model | Mapped Atom Path Count Model |
| --- | --- | --- |
| 0 | 0.757±0.0033 | 0.900±0.0020 |
| 1 | 0.977±0.0005 | 0.990±0.0004 |
| 2 | 0.983±0.0008 | 0.994±0.0008 |
| 3 | 0.988±0.0008 | 0.998±0.0005 |

**Table S2.** Hyperparameter search space and optimal hyperparameters by regression task and dataset.

| Dataset | Task | Hidden Dim | Num Layers | Normalize Labels | Label Augment Factor | Act Func | Loss Func | Dropout | Learning Rate | Beta1 | Beta2 | Eps | Weight Decay | Act First | Norm Layer | Alpha Dropout |
|---|---|---|---|---|---|---|---|---|---|---|---|---|---|---|---|---|
| **orig_KEGG** | **Mapped Atom Path Count** | 1881 | 6 | FALSE | None | ReLU6 | L1Loss | 0.08394967903014590 | 0.0006003800916168290 | 0.3021813788137780 | 0.10253401593084900 | 0.0003082340648910560 | 6.16659632815496E-06 | FALSE | BatchNorm1d | FALSE |
| **orig_KEGG** | **Reaction Atom Path Count** | 2295 | 6 | FALSE | None | PReLU | L1Loss | 0.07979641583966220 | 0.000621612351154734 | 0.30639162464551600 | 0.4901754778479450 | 0.00033330502937109000 | 2.01544643521267E-05 | FALSE | BatchNorm1d | FALSE |
| **orig_closest_KEGG** | **Mapped Atom Path Count** | 1881 | 6 | FALSE | None | ReLU6 | L1Loss | 0.08394967903014590 | 0.0006003800916168290 | 0.3021813788137780 | 0.10253401593084900 | 0.0003082340648910560 | 6.16659632815496E-06 | FALSE | BatchNorm1d | FALSE |
| **orig_closest_KEGG** | **Reaction Atom Path Count** | 2295 | 6 | FALSE | None | PReLU | L1Loss | 0.07979641583966220 | 0.000621612351154734 | 0.30639162464551600 | 0.4901754778479450 | 0.00033330502937109000 | 2.01544643521267E-05 | FALSE | BatchNorm1d | FALSE |
| **orig_custom** | **Mapped Atom Path Count** | 1881 | 6 | FALSE | None | ReLU6 | L1Loss | 0.08394967903014590 | 0.0006003800916168290 | 0.3021813788137780 | 0.10253401593084900 | 0.0003082340648910560 | 6.16659632815496E-06 | FALSE | BatchNorm1d | FALSE |
| **orig_custom** | **Reaction Atom Path Count** | 2295 | 6 | FALSE | None | PReLU | L1Loss | 0.07979641583966220 | 0.000621612351154734 | 0.30639162464551600 | 0.4901754778479450 | 0.00033330502937109000 | 2.01544643521267E-05 | FALSE | BatchNorm1d | FALSE |
| **stereo_enum_KEGG** | **Mapped Atom Path Count** | 2156 | 6 | FALSE | None | ReLU6 | L1Loss | 0.05635447023470850 | 0.0005715976852460340 | 0.5941427643176510 | 0.5291754429519780 | 0.000549680961999032 | 6.16507367857657E-06 | FALSE | BatchNorm1d | FALSE |
| **stereo_enum_KEGG** | **Reaction Atom Path Count** | 1695 | 6 | FALSE | 0.18 | ReLU6 | L1Loss | 0.09468773739571740 | 0.0007332268711751010 | 0.3491935187375600 | 0.4600869248485990 | 0.0006017791854737770 | 6.16659632815496E-06 | FALSE | BatchNorm1d | FALSE |
| **stereo_enum_closest_KEGG** | **Mapped Atom Path Count** | 1691 | 5 | FALSE | None | ReLU6 | MSELoss | 0.08215101169130870 | 0.0005867627541968080 | 0.5676861898944280 | 0.5229175640016740 | 0.0003889385794022310 | 6.16546720475205E-06 | FALSE | BatchNorm1d | FALSE |
| **stereo_enum_closest_KEGG** | **Reaction Atom Path Count** | 2030 | 6 | FALSE | 0.18 | ReLU6 | L1Loss | 0.08061024895385230 | 0.0005836375645959110 | 0.3491935187375600 | 0.4600869248485990 | 0.0006017791854737770 | 6.16659632815496E-06 | FALSE | BatchNorm1d | FALSE |
| **stereo_enum_custom** | **Mapped Atom Path Count** | 1708 | 6 | FALSE | 0.12 | ReLU6 | L1Loss | 0.06702225704744300 | 0.0005720249714435360 | 0.5746765430052870 | 0.49793253848487700 | 0.0005146055018558200 | 6.68814295112297E-06 | FALSE | BatchNorm1d | FALSE |
| **stereo_enum_custom** | **Reaction Atom Path Count** | 2399 | 6 | FALSE | None | ReLU6 | L1Loss | 0.053048135562170600 | 0.0006003800916168290 | 0.5893457112926310 | 0.5473257913845630 | 0.0003082340648910560 | 6.16659632815496E-06 | FALSE | BatchNorm1d | FALSE |
| **stereo_resolved_KEGG** | **Mapped Atom Path Count** | 2232 | 6 | FALSE | None | ReLU6 | L1Loss | 0.07865799701112970 | 0.0006158545039487890 | 0.3018037097874790 | 0.10172755423140300 | 0.0003030235958261170 | 2.6003954762199E-06 | FALSE | BatchNorm1d | FALSE |

| | | | | | | | | | | | | | | | | |
|---|---|---|---|---|---|---|---|---|---|---|---|---|---|---|---|---|
| **stereo_resolved_KEGG** | **Reaction Atom Path Count** | 2288 | 6 | FALSE | None | ReLU6 | L1Loss | 0.08080284727552320 | 0.000621612351154734 | 0.30639162464551600 | 0.11596506081226200 | 0.00033330502937109000 | 2.01544643521267E-05 | FALSE | BatchNorm1d | FALSE |
| **stereo_resolved_closest_KEGG** | **Mapped Atom Path Count** | 1177 | 6 | FALSE | None | PReLU | MSELoss | 0.09071969755409930 | 0.0005918079126152110 | 0.38513250819553400 | 0.5094921082856900 | 0.0005406907088371870 | 6.16546720475205E-06 | FALSE | BatchNorm1d | FALSE |
| **stereo_resolved_closest_KEGG** | **Reaction Atom Path Count** | 2295 | 6 | FALSE | None | PReLU | L1Loss | 0.07979641583966220 | 0.000621612351154734 | 0.30639162464551600 | 0.4901754778479450 | 0.00033330502937109000 | 2.01544643521267E-05 | FALSE | BatchNorm1d | FALSE |
| **stereo_resolved_custom** | **Mapped Atom Path Count** | 2399 | 6 | FALSE | None | ReLU6 | L1Loss | 0.07958359032823920 | 0.0006130942710161750 | 0.3009681094101600 | 0.1021505874935950 | 0.00030713500535113600 | 6.16507367857657E-06 | FALSE | BatchNorm1d | FALSE |
| **stereo_resolved_custom** | **Reaction Atom Path Count** | 2082 | 6 | FALSE | 0.02 | ReLU6 | L1Loss | 0.07825065517070670 | 0.0005794751568701340 | 0.35794907818580300 | 0.42847998828328800 | 0.0006021303341175490 | 2.01544643521267E-05 | FALSE | BatchNorm1d | FALSE |

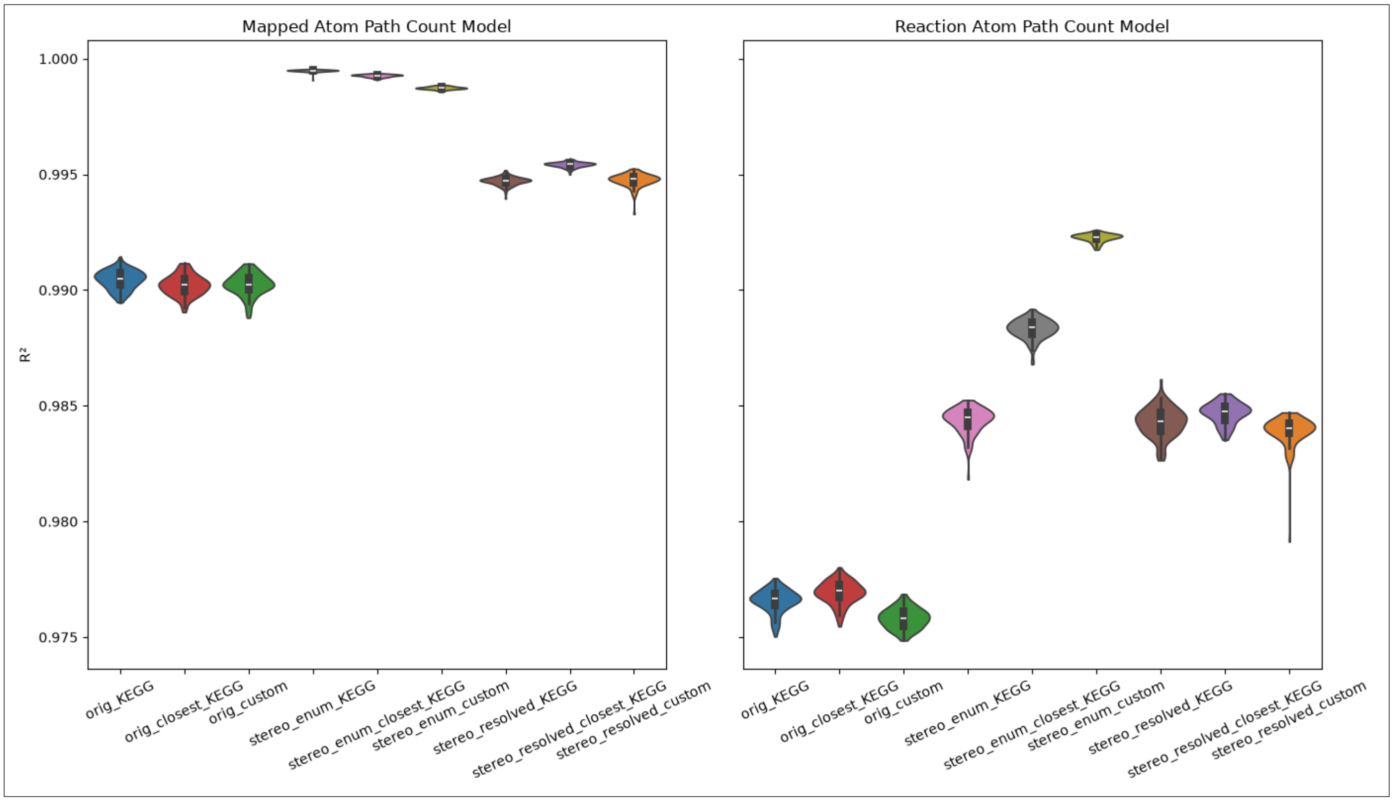


**Figure S2**. Violin plot of model performance by dataset.

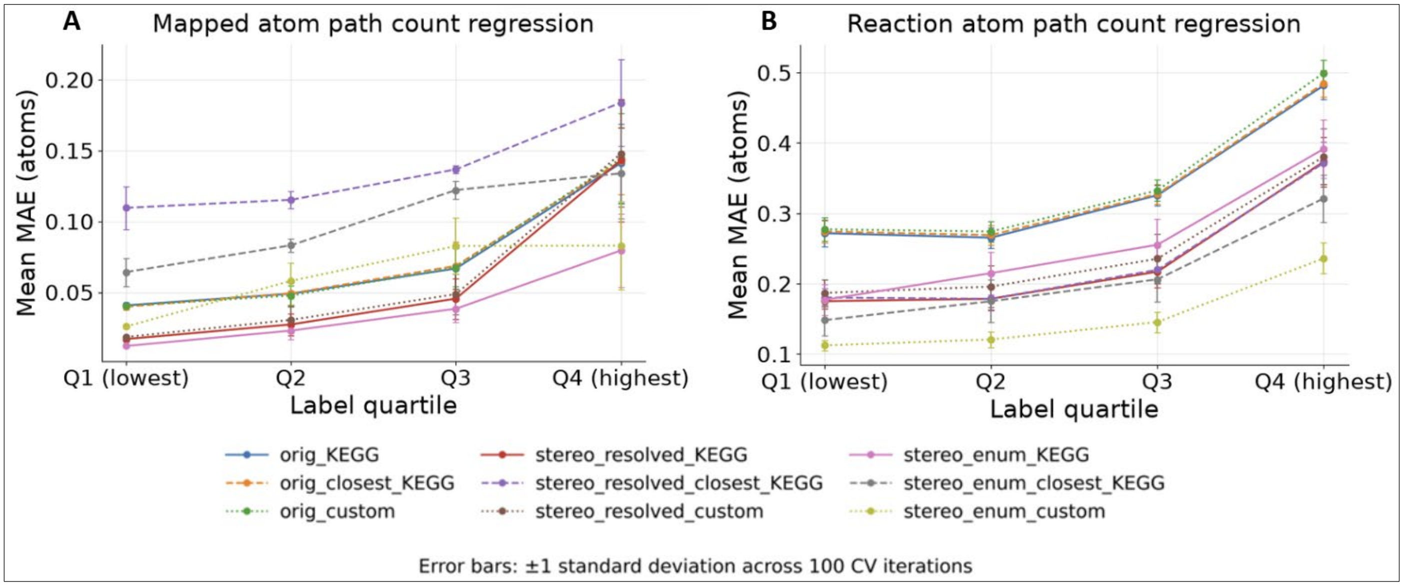


**Figure S3**. Average MAE per quartile across 100 CV iterations for each dataset. Results include MAE as compared to NMAE.
