## Supplemental File 2 for "Machine Learning Regression of Reaction and Mapped Atoms Between Metabolites Across Metabolic Networks"

# C1a-C1a

# RC00690_C01860_C00448
**CORRECT: False**
**LABEL ERROR: {('C1a', 'C1a'): {'undercount': 1}, ('C1x', 'C2b'): {'overcount': 1}}**

Eric Su: 1

because the rest of the examples on this document contain multiple c1a-c1a examples and E-zyme seems to struggle with the atom mappings (so it's hard to determine what's going on), it's not always super clear which atom is undercounted. however, it's highly likely that the undercount is type 1 as i don't see any other explanation that fits

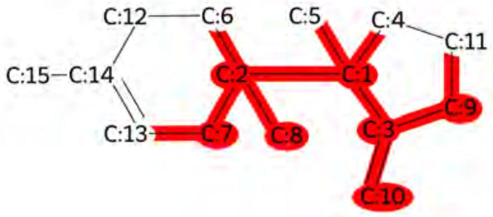


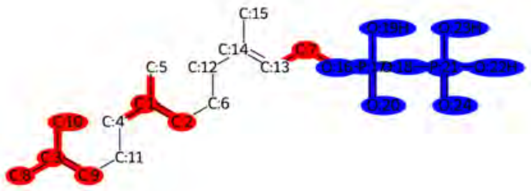


#### E-zyme 2 Computation (may be inconsistent with KEGG dataset)

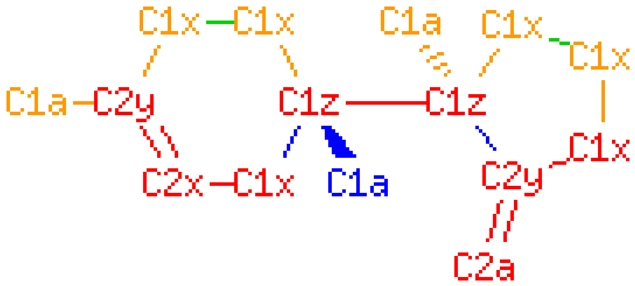


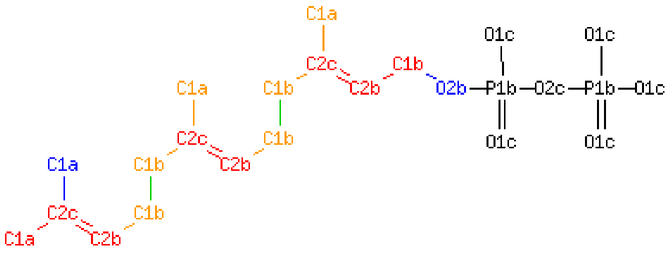

# RC00874_C01724_C01054
**CORRECT: False**
**LABEL ERROR: {('C1a', 'C1a'): {'undercount': 1}}**

Eric Su: ? presumably 1

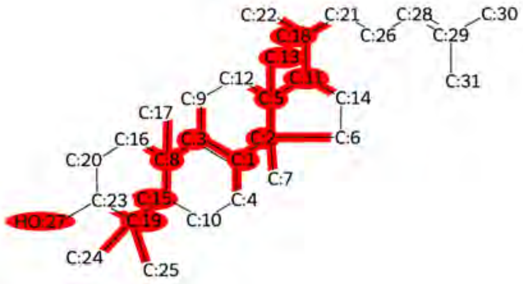


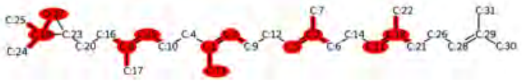


#### E-zyme 2 Computation (may be inconsistent with KEGG dataset)

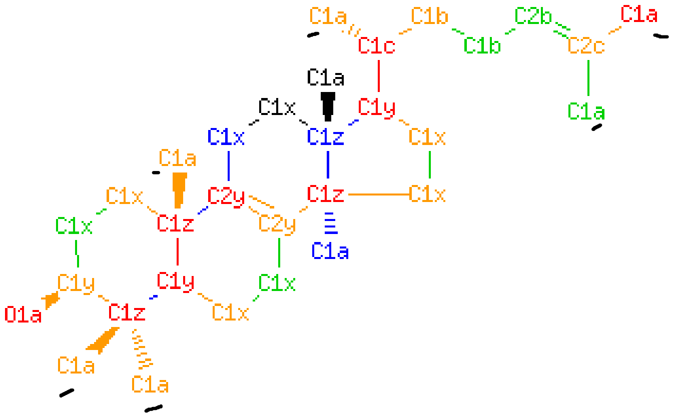


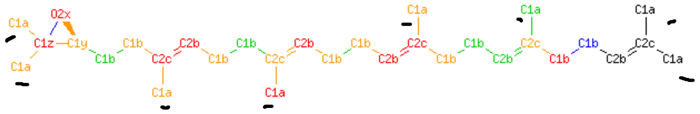

# RC00874_C08624_C01054
**CORRECT: False**
**LABEL ERROR: {('C1a', 'C1a'): {'undercount': 1}}**

Eric Su: ? presumably 1

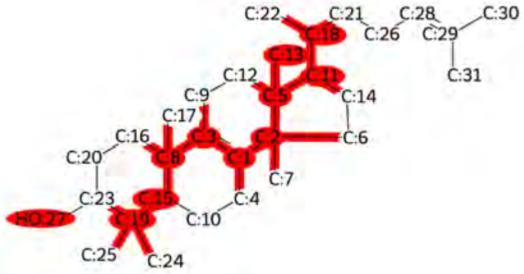


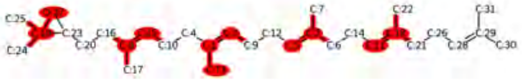


#### E-zyme 2 Computation (may be inconsistent with KEGG dataset)

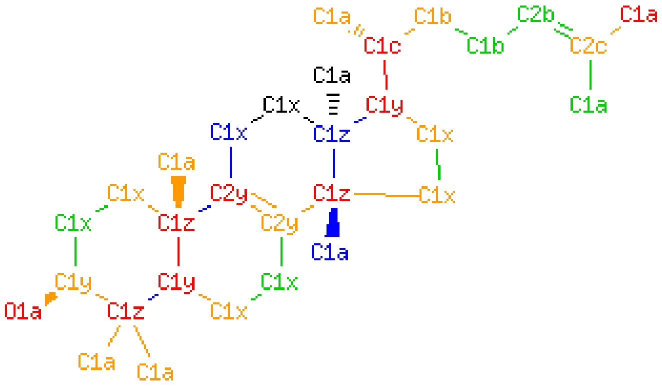


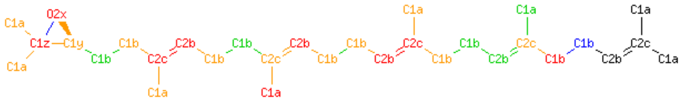

# RC02709_C19918_C01054
### CORRECT: False
### LABEL ERROR: {('C1a', 'C1a'): {'undercount': 1}}

Eric Su: ? presumably 1

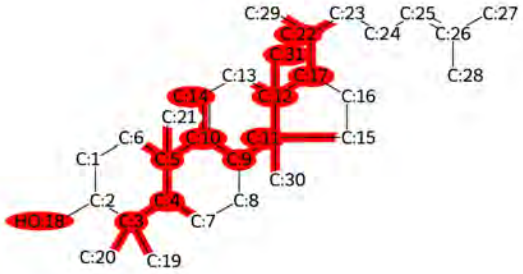


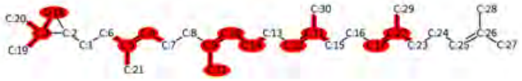


#### E-zyme 2 Computation (may be inconsistent with KEGG dataset)

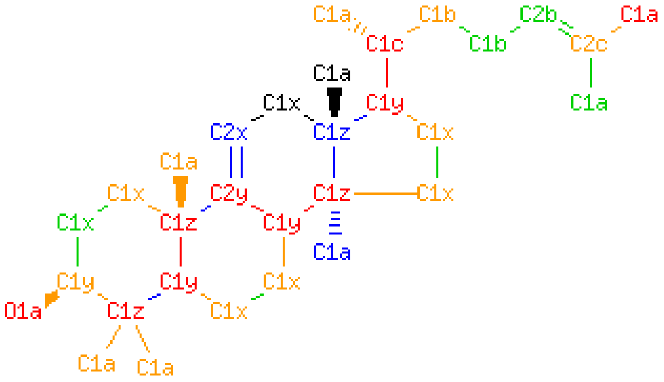


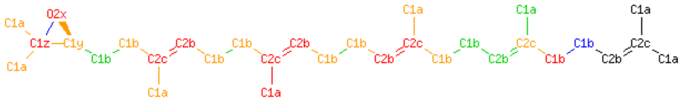

# RC02721_C20195_C01054
### CORRECT: False
### LABEL ERROR: {('C1a', 'C1a'): {'undercount': 1}}

Eric Su: ? presumably 1

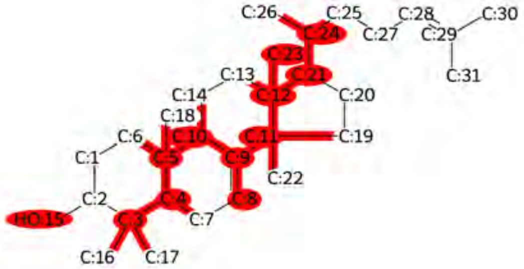


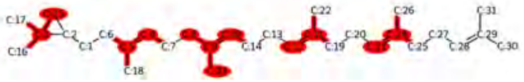


#### E-zyme 2 Computation (may be inconsistent with KEGG dataset)

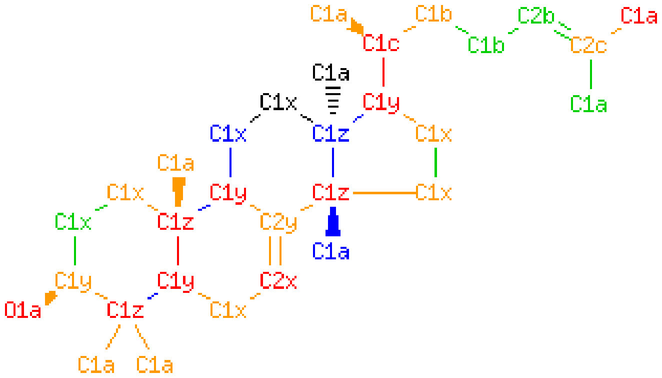


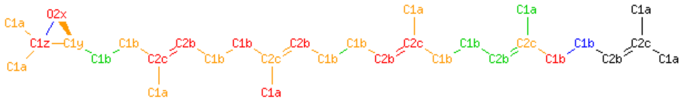

# C1c-C1c

# RC00396_C00093_C00118
**CORRECT: False**
**LABEL ERROR: {('C1c', 'C1c'): {'undercount': 1}}**

Eric Su: all are error type 13

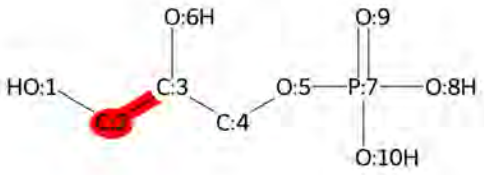


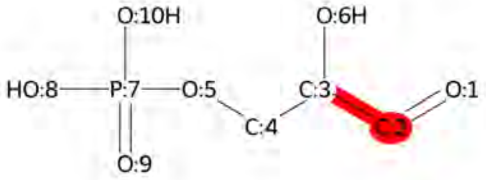


#### E-zyme 2 Computation (may be inconsistent with KEGG dataset)

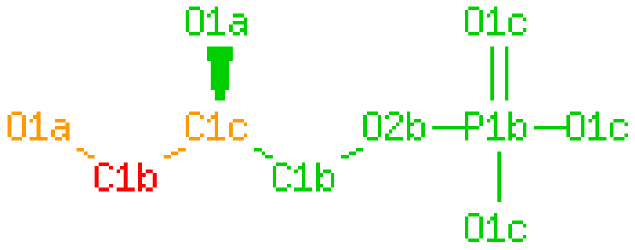


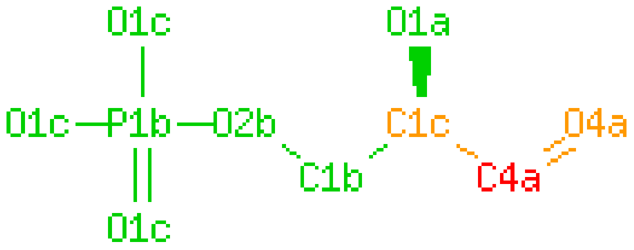

# RC01228_C00183_C05556
**CORRECT: False**
**LABEL ERROR: {('C1c', 'C1c'): {'undercount': 1}}**

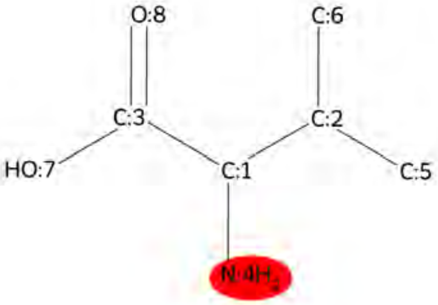


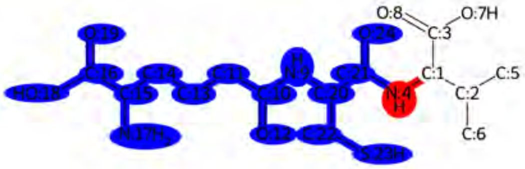


#### E-zyme 2 Computation (may be inconsistent with KEGG dataset)

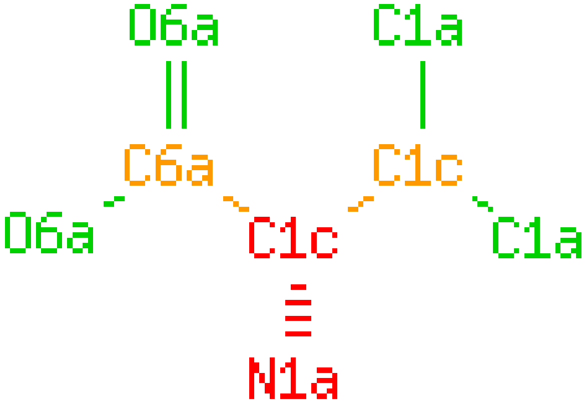


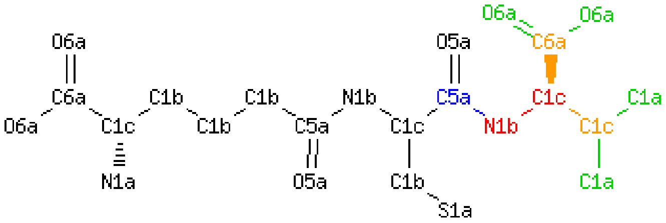

# RC03297_C12323_C17355
### CORRECT: False
### LABEL ERROR: {('C1c', 'C1c'): {'undercount': 1}}

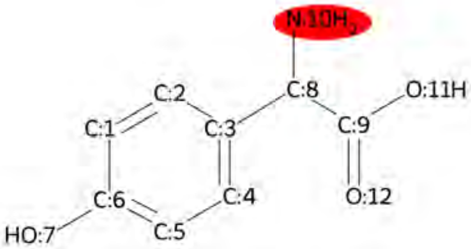


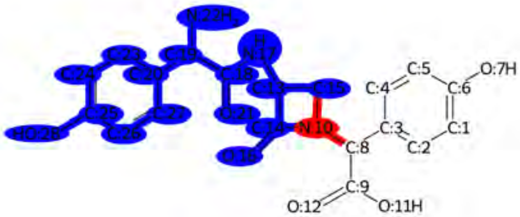


#### E-zyme 2 Computation (may be inconsistent with KEGG dataset)

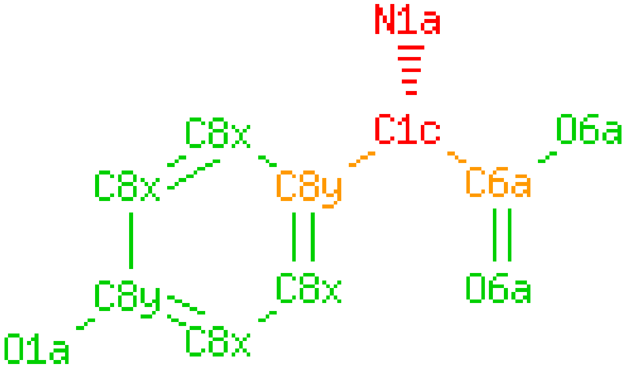


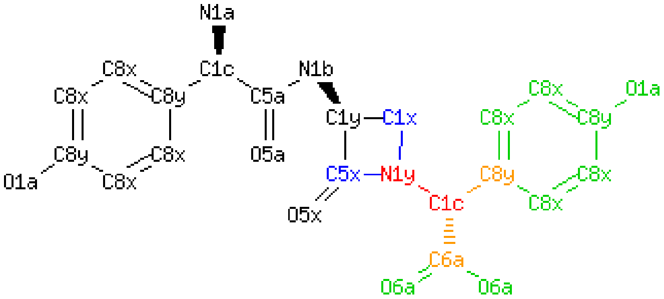

# RC03296_C17355_C12323
### CORRECT: False
### LABEL ERROR: {('C1c', 'C1c'): {'undercount': 1}}

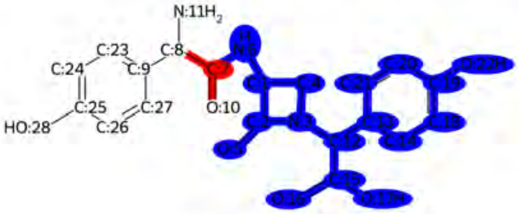


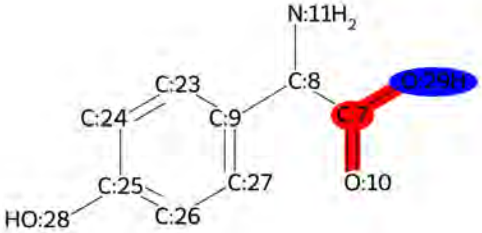


#### E-zyme 2 Computation (may be inconsistent with KEGG dataset)

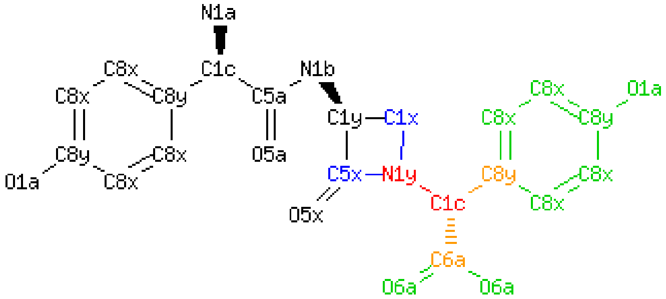


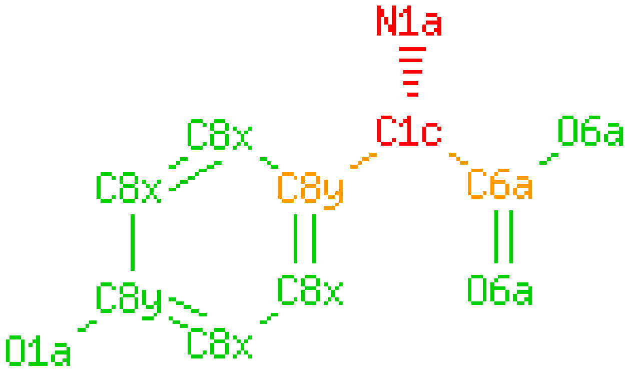

# C1y-C1y

# RC00563_C00124_C00984
### CORRECT: False
### LABEL ERROR: {('C1y', 'C1y'): {'undercount': 1}}

Eric Su: 1

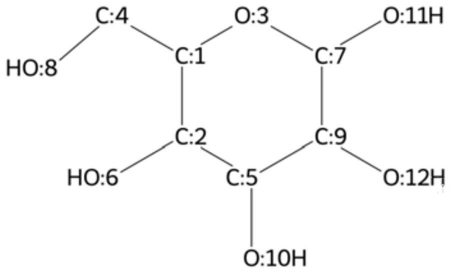


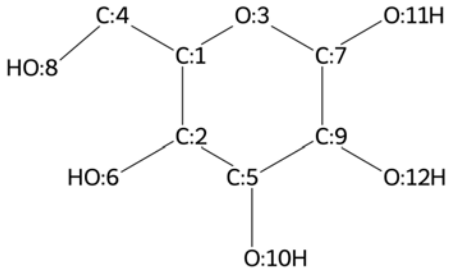


### E-zyme 2 Computation (may be inconsistent with KEGG dataset)

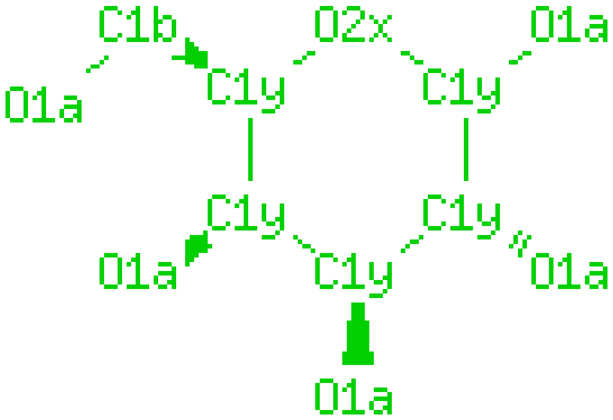


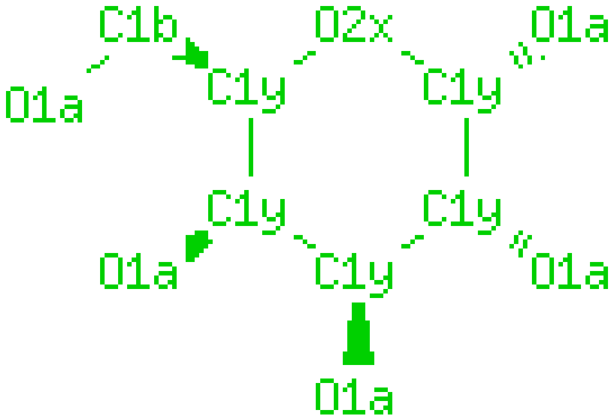

# RC00288_C00645_C00043
**CORRECT: False**
**LABEL ERROR: {('C1y', 'C1y'): {'undercount': 1}}**

Eric Su: 2

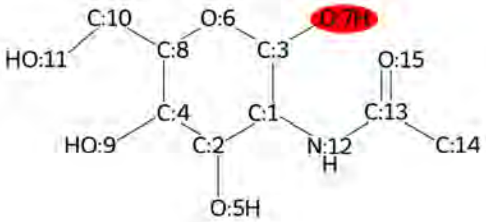


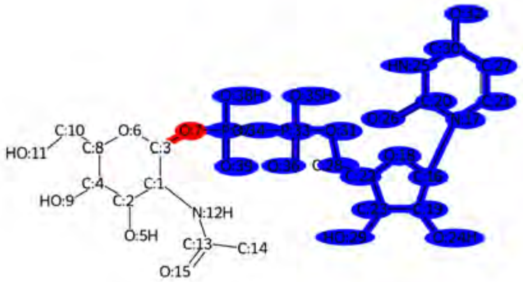


#### E-zyme 2 Computation (may be inconsistent with KEGG dataset)

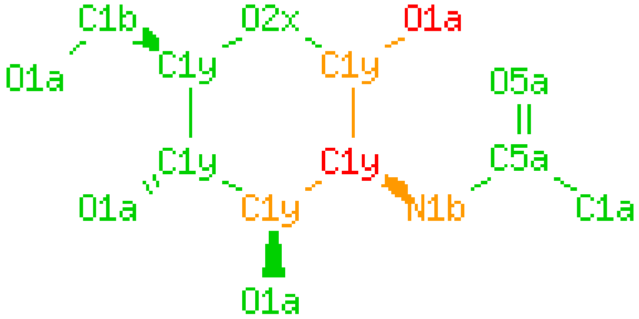


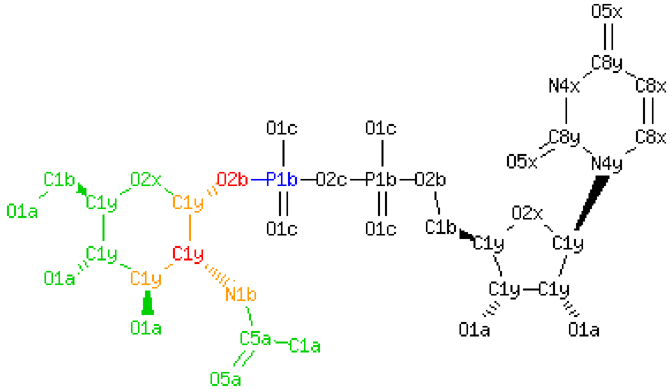

# RC00288_C20424_C20357
**CORRECT: False**
**LABEL ERROR: {('C1y', 'C1y'): {'undercount': 1}}**

Eric Su: 2

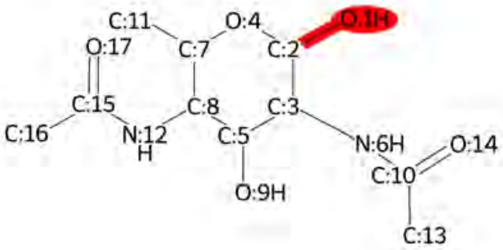


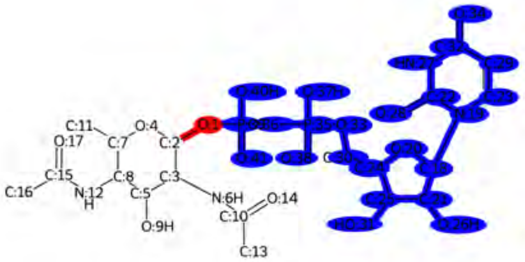


#### E-zyme 2 Computation (may be inconsistent with KEGG dataset)

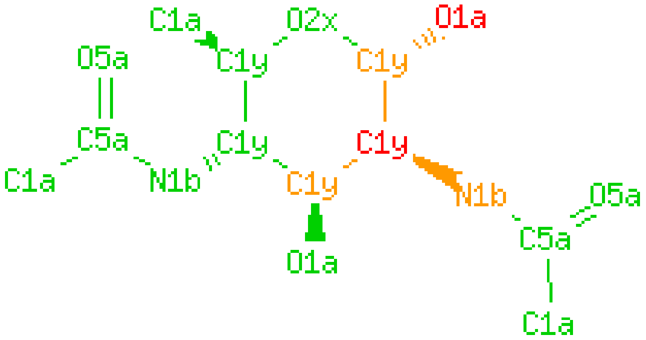


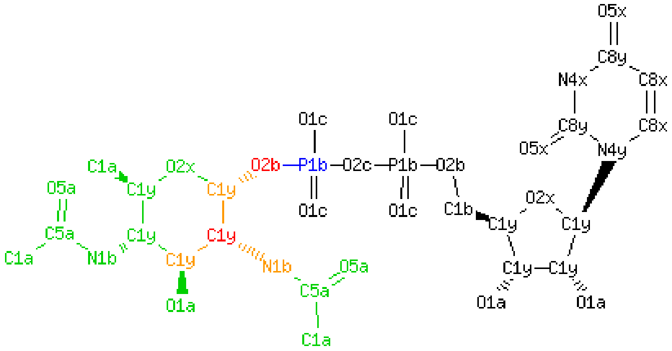

# RC01513_C00691_C20251
**CORRECT: False**
**LABEL ERROR: {('C1y', 'C1y'): {'overcount': 4}, ('C1y', 'C5x'): {'undercount': 2}}**

Eric Su: 3

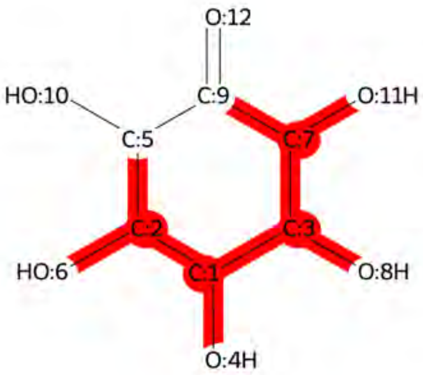


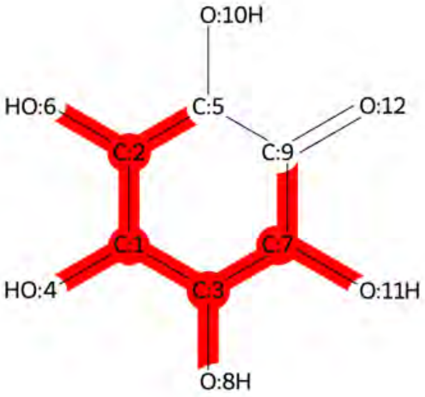


#### E-zyme 2 Computation (may be inconsistent with KEGG dataset)

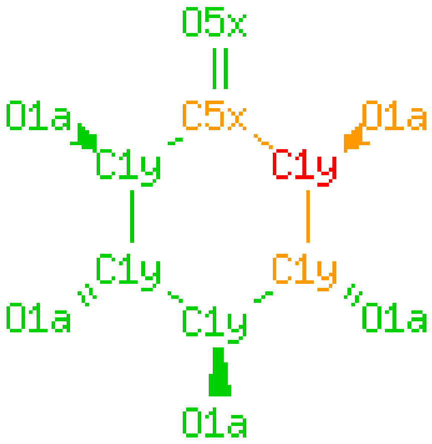


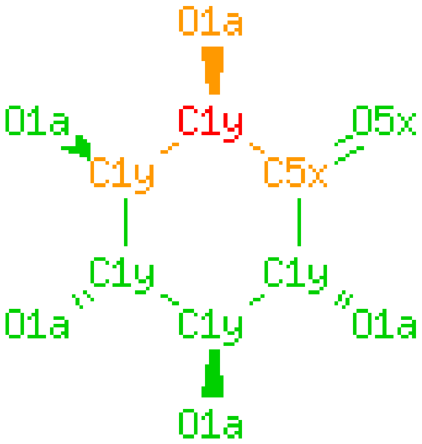

# RC01014_C00325_C01222
**CORRECT: False**
**LABEL ERROR: {('C1y', 'C1y'): {'undercount': 2}}**

Eric Su: 2

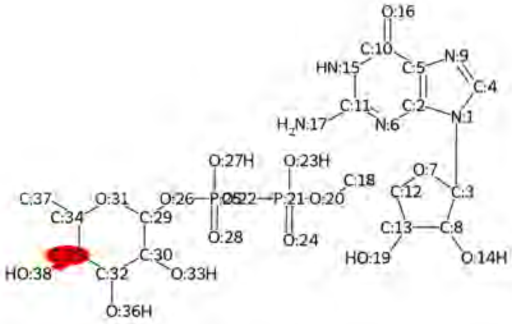


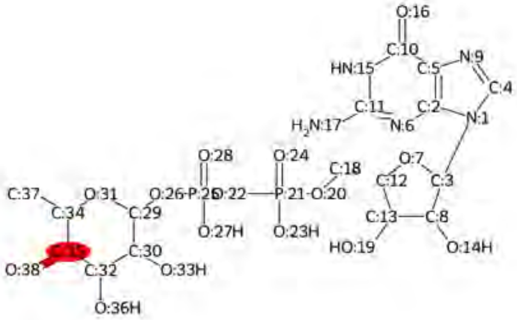


#### E-zyme 2 Computation (may be inconsistent with KEGG dataset)

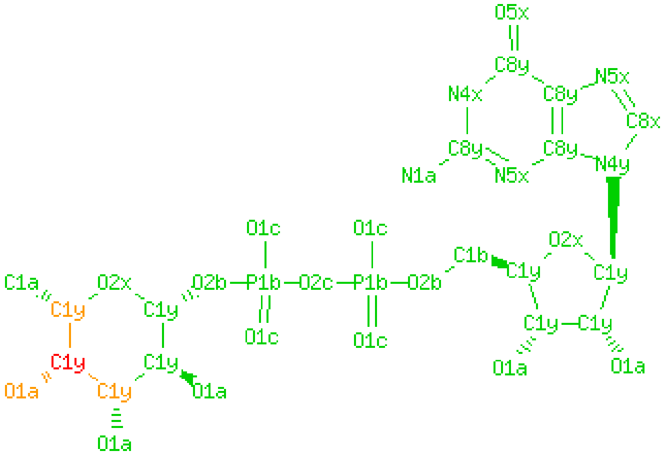


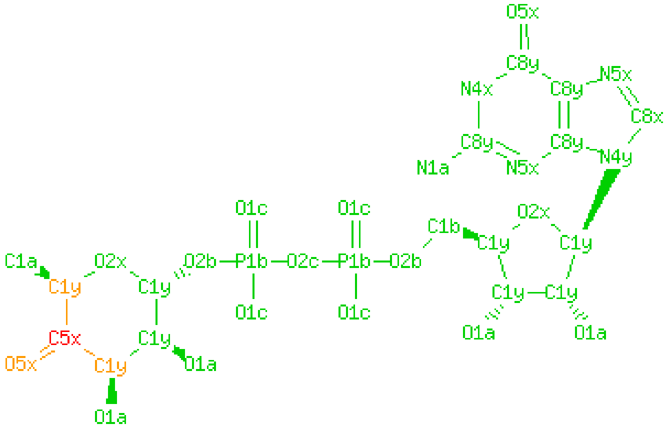

# RC01014_C02199_C04089
**CORRECT: False**
**LABEL ERROR: {('C1y', 'C1y'): {'undercount': 2}}**

Eric Su: 2

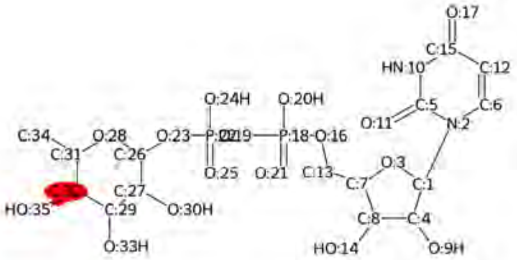


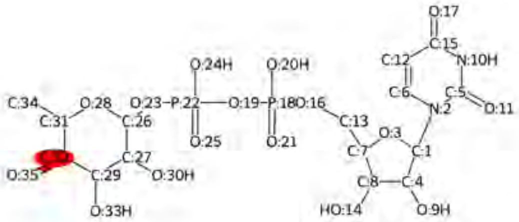


#### E-zyme 2 Computation (may be inconsistent with KEGG dataset)

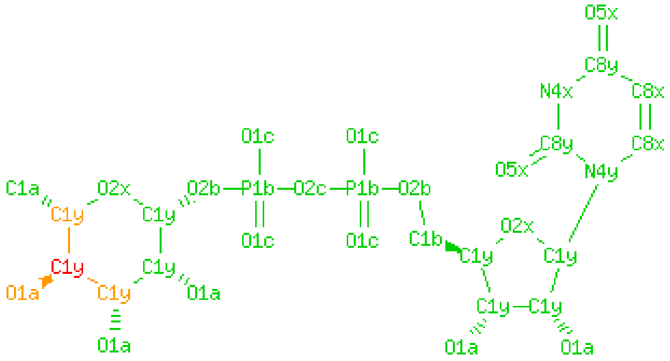


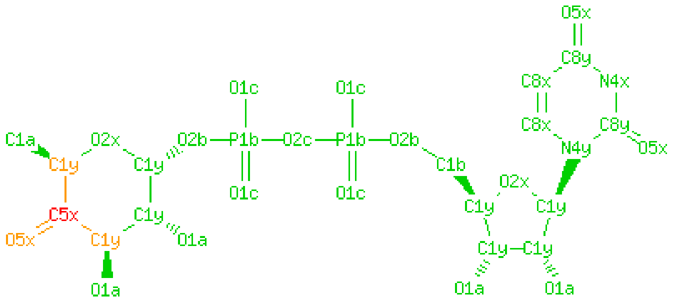

# RC01014_C03319_C11907
CORRECT: False
LABEL ERROR: {('C1y', 'C1y'): {'undercount': 2}}

Eric Su: 2

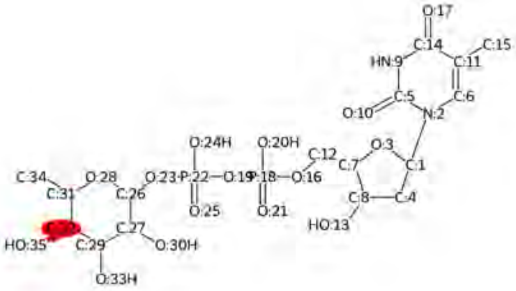


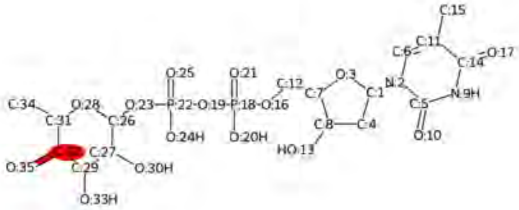


#### E-zyme 2 Computation (may be inconsistent with KEGG dataset)

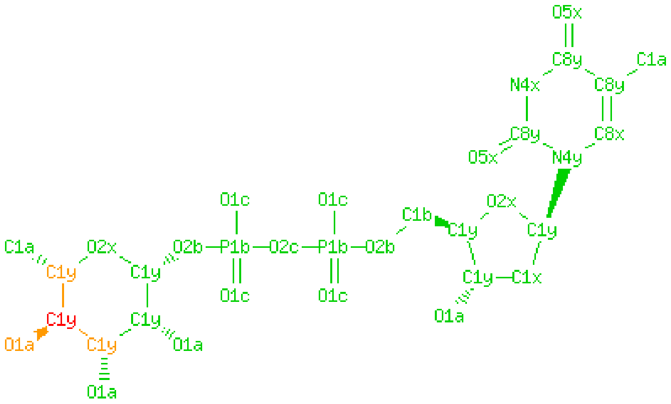


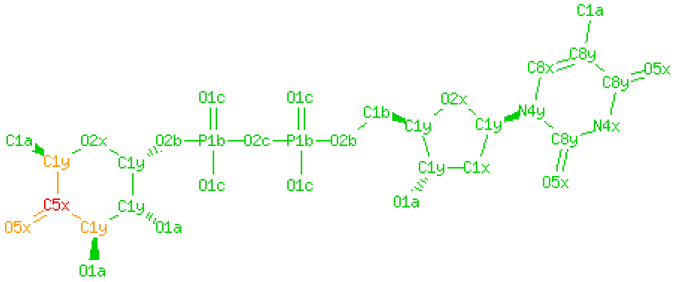

# RC02293_C16728_C16735
**CORRECT: False**
**LABEL ERROR: {('C1y', 'C1y'): {'undercount': 1}}**

Eric Su: 2

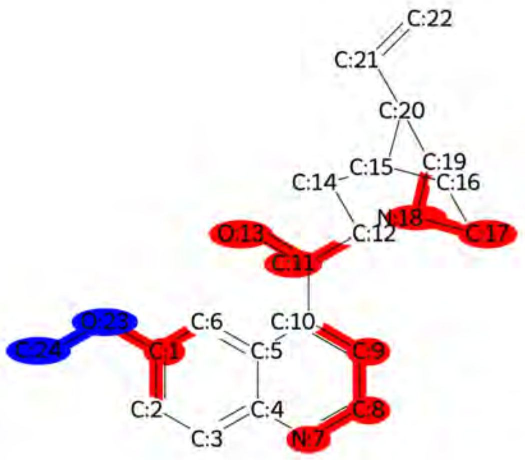


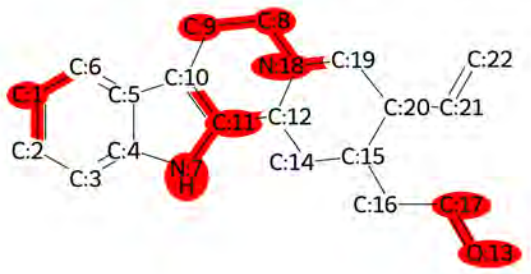


#### E-zyme 2 Computation (may be inconsistent with KEGG dataset)

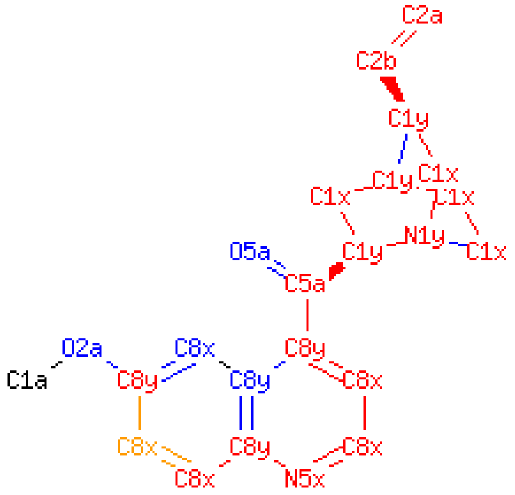


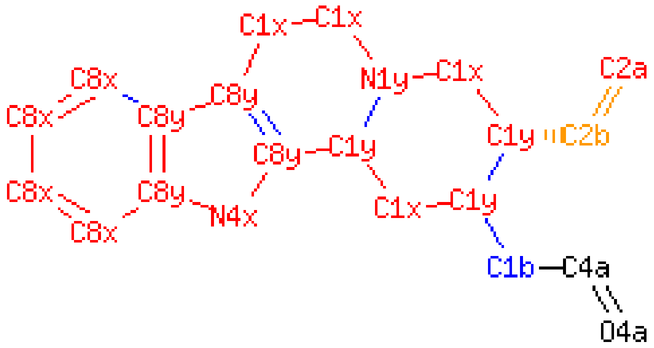

# RC02291_C16726_C16735
**CORRECT: False**
**LABEL ERROR: {('C1y', 'C1y'): {'undercount': 1}}**

Eric Su: 2, possible incorrect mappings

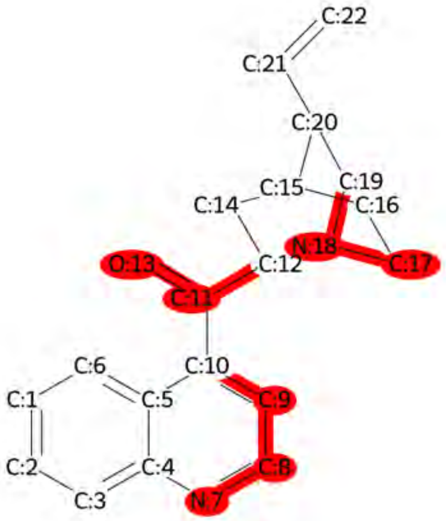



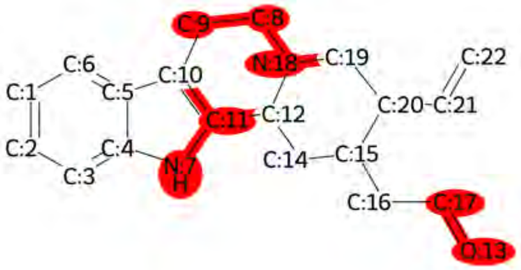



#### E-zyme 2 Computation (may be inconsistent with KEGG dataset)

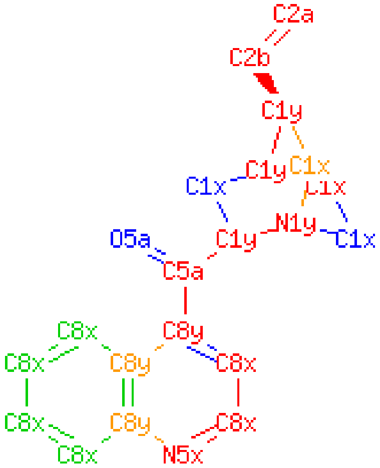



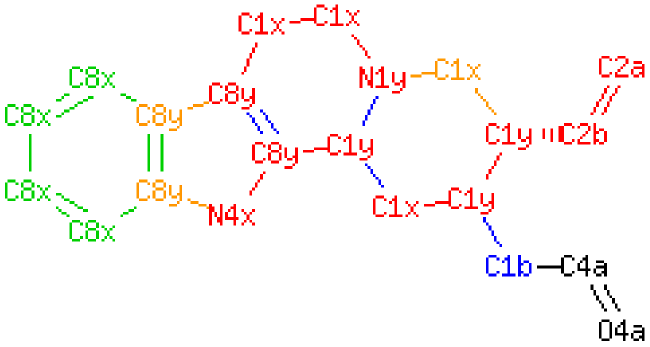

# RC02221_C11379_C16726
**CORRECT: False**
**LABEL ERROR: {('C1y', 'C1y'): {'undercount': 1}}**

Eric Su: 2

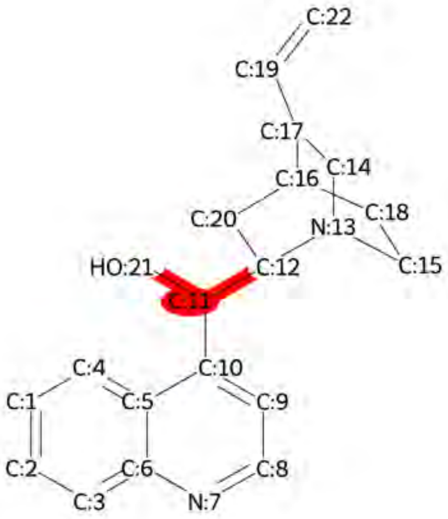


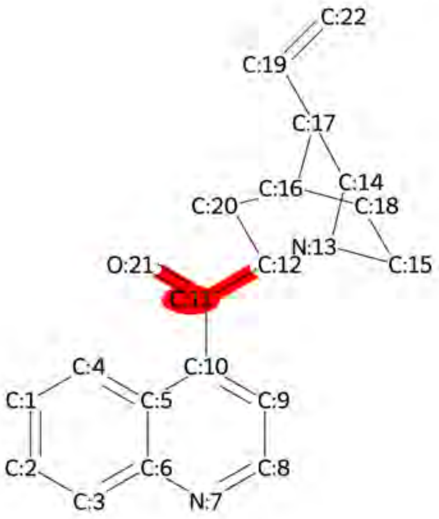


#### E-zyme 2 Computation (may be inconsistent with KEGG dataset)

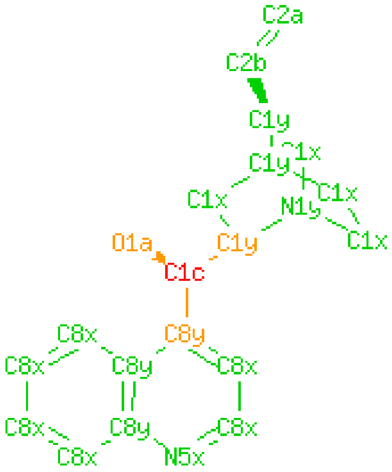


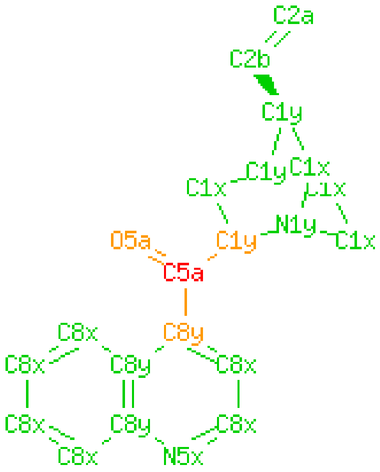

# RC02221_C06526_C16728
**CORRECT: False**
**LABEL ERROR: {('C1y', 'C1y'): {'undercount': 1}}**

Eric Su: 2

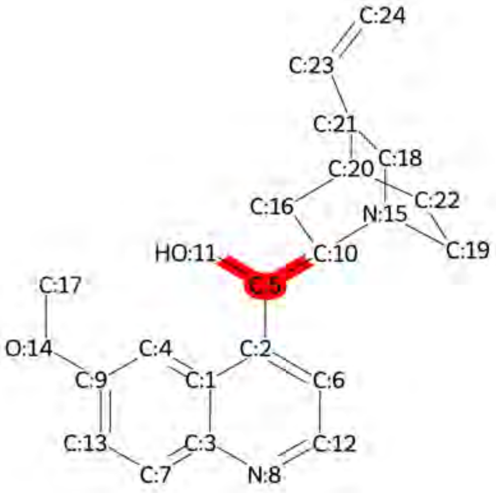


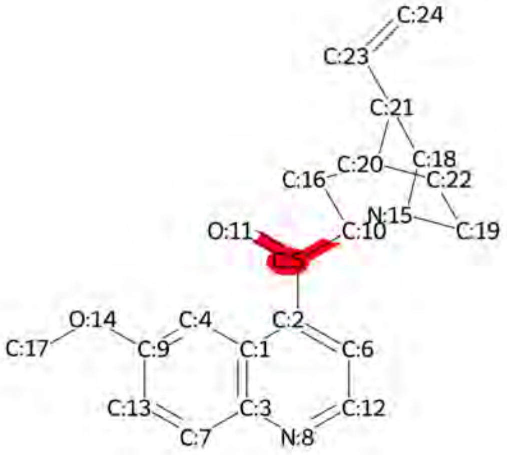


#### E-zyme 2 Computation (may be inconsistent with KEGG dataset)

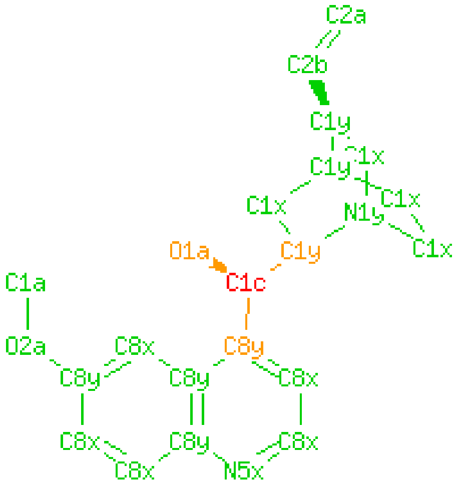


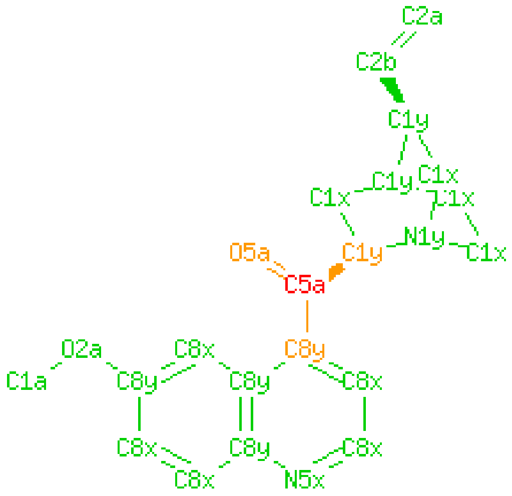

# RC02897_C06592_C00103
### CORRECT: False
### LABEL ERROR: {('C1y', 'C1y'): {'undercount': 3}}

Eric Su: 2

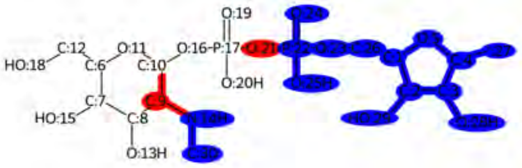


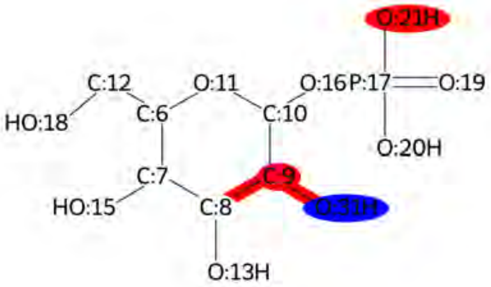


#### E-zyme 2 Computation (may be inconsistent with KEGG dataset)

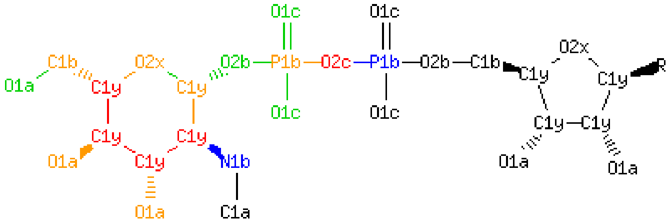


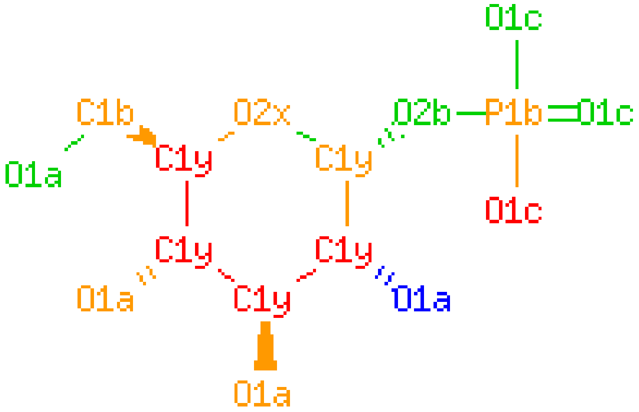

# RC01392_C06660_C06661
**CORRECT: False**
**LABEL ERROR: {('C1y', 'C1y'): {'undercount': 2}}**

Eric Su: 2

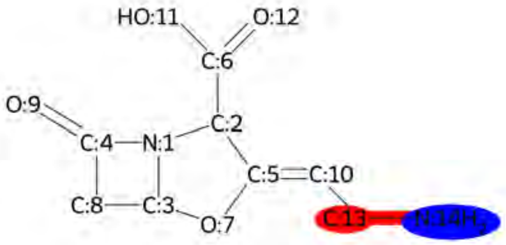


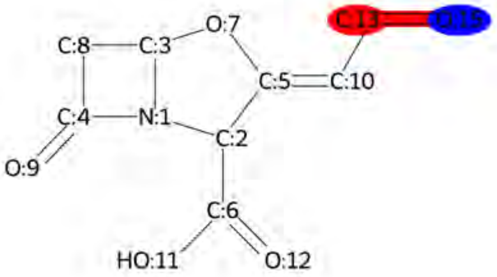


#### E-zyme 2 Computation (may be inconsistent with KEGG dataset)

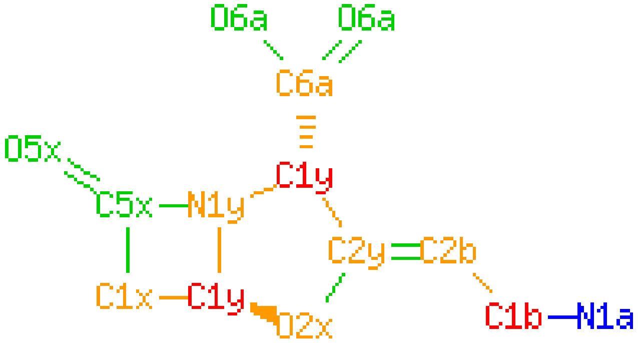


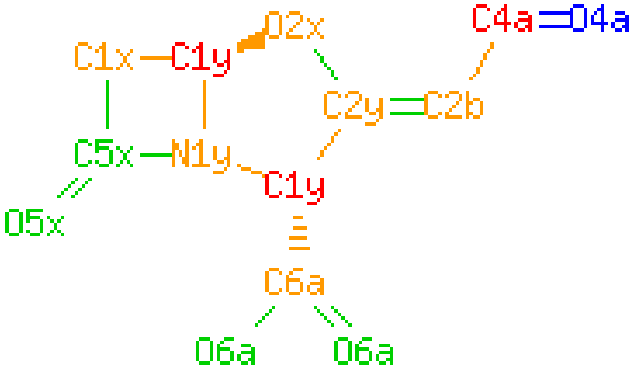

# RC02251_C16697_C10173
**CORRECT: False**
**LABEL ERROR: {('C1y', 'C1y'): {'undercount': 1}}**

Eric Su: 2

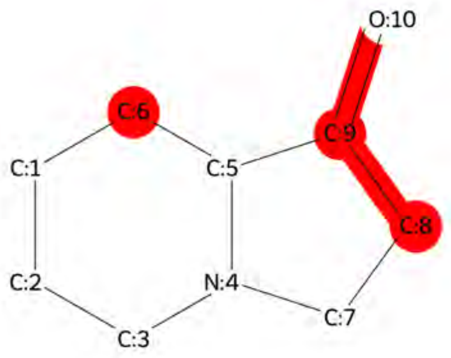


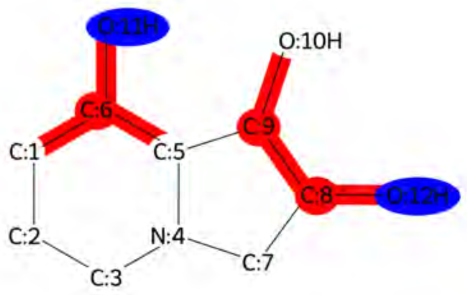


#### E-zyme 2 Computation (may be inconsistent with KEGG dataset)

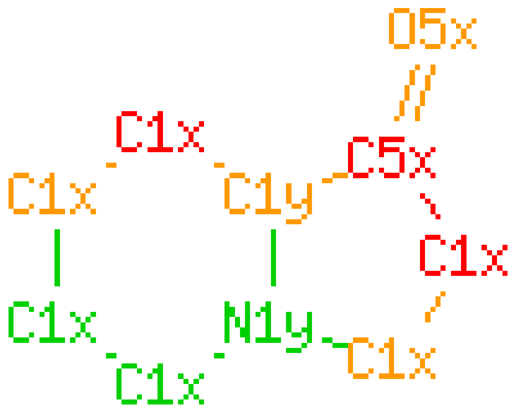


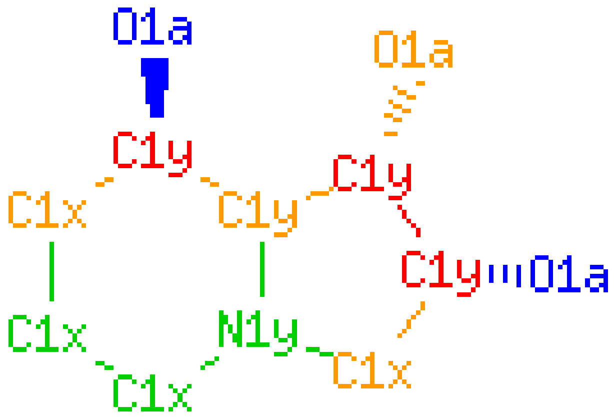

# RC02257_C10763_C10783
**CORRECT: False**
**LABEL ERROR: {('C1y', 'C1y'): {'undercount': 2}, ('N1y', 'N4y'): {'undercount': 1}}**

Eric Su: 1, ~~inconsistent mappings probably~~

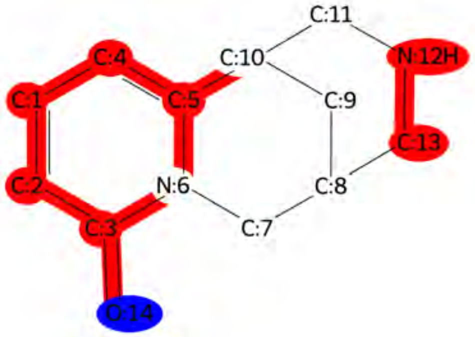


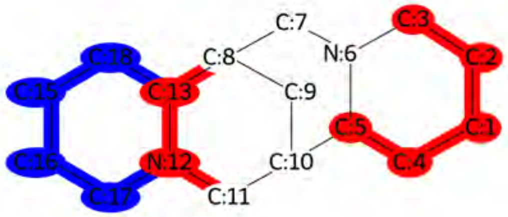


#### E-zyme 2 Computation (may be inconsistent with KEGG dataset)

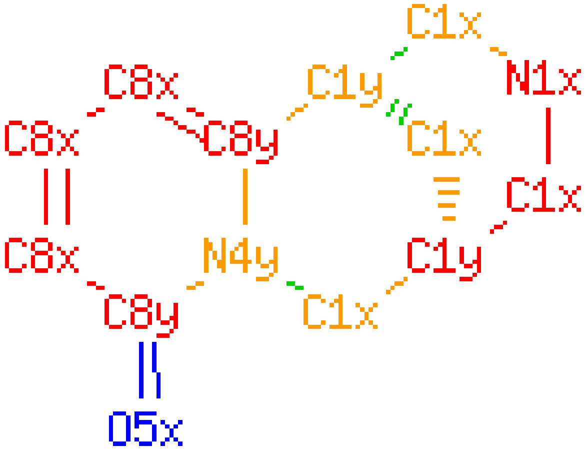


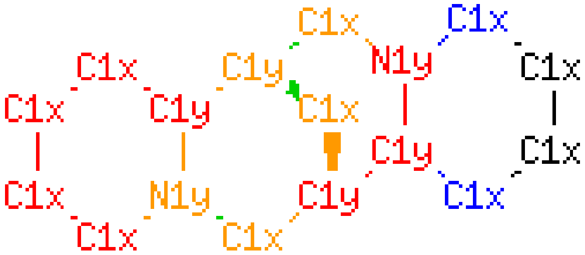

# RC03214_C20744_C00003
### CORRECT: False
### LABEL ERROR: {('C1y', 'C1y'): {'undercount': 1}}

Eric Su: 2

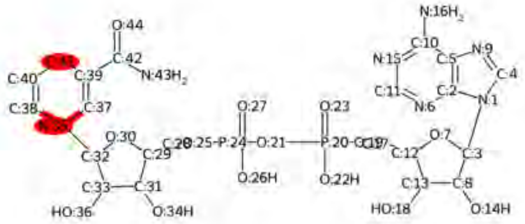


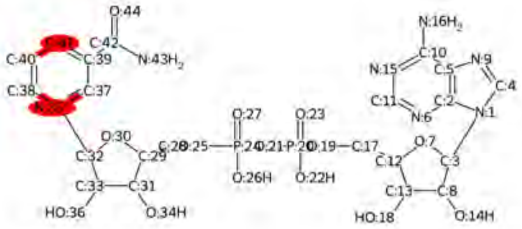


#### E-zyme 2 Computation (may be inconsistent with KEGG dataset)

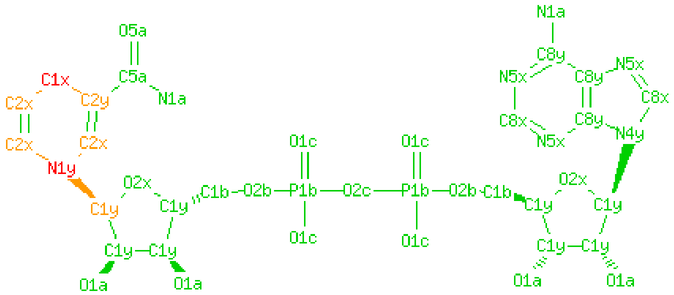


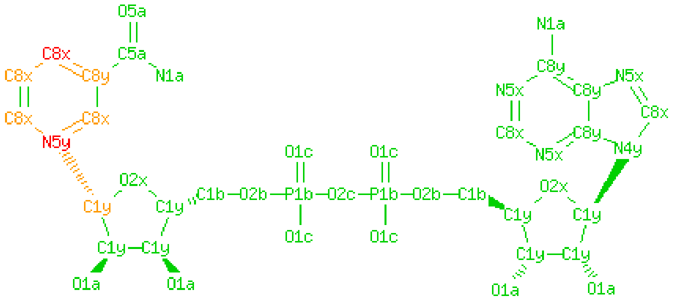

# RC03214_C20745_C00006
### CORRECT: False
### LABEL ERROR: {('C1y', 'C1y'): {'undercount': 1}}

Eric Su: 2

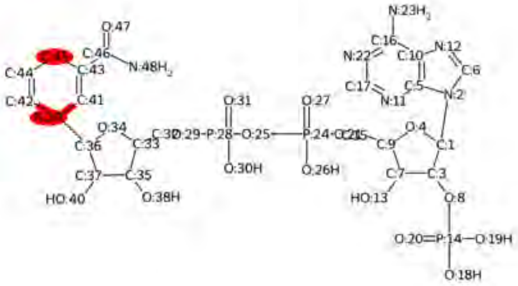


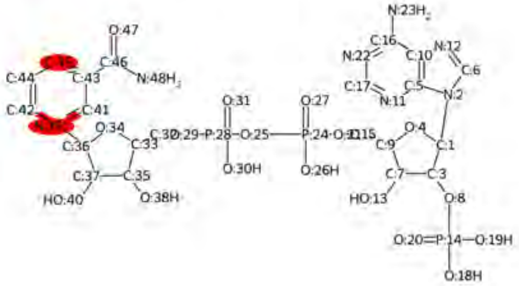


### E-zyme 2 Computation (may be inconsistent with KEGG dataset)

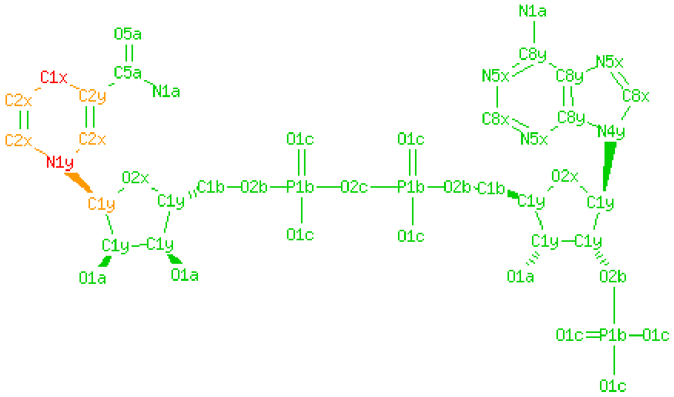


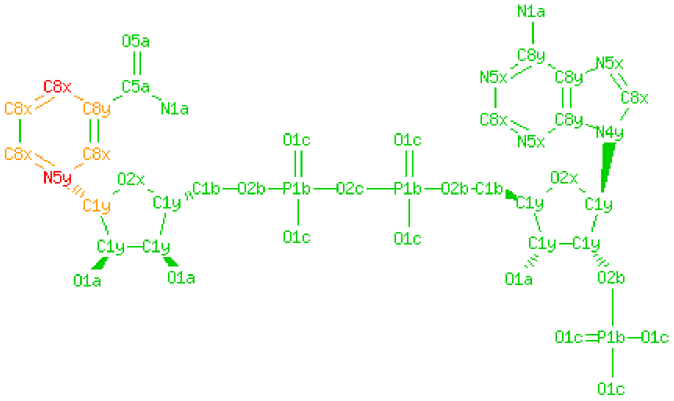

# RC03283_C00095_C06468
### CORRECT: False
### LABEL ERROR: {('C1y', 'C1y'): {'undercount': 1}}

Eric Su: 2

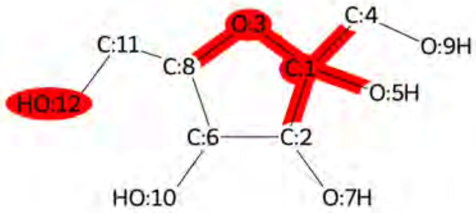


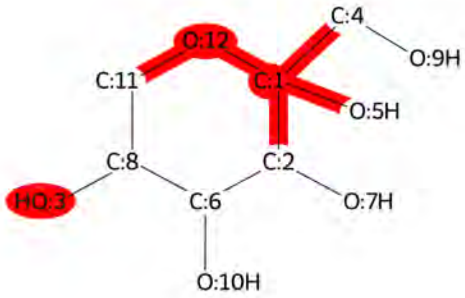


#### E-zyme 2 Computation (may be inconsistent with KEGG dataset)

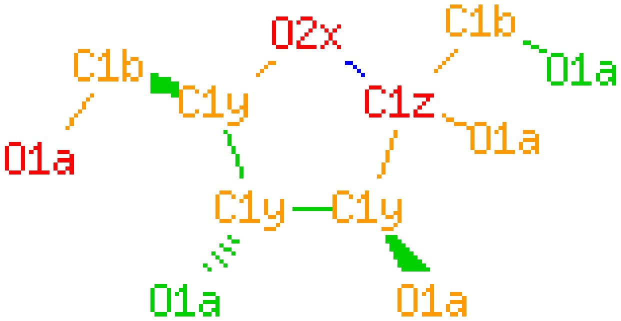


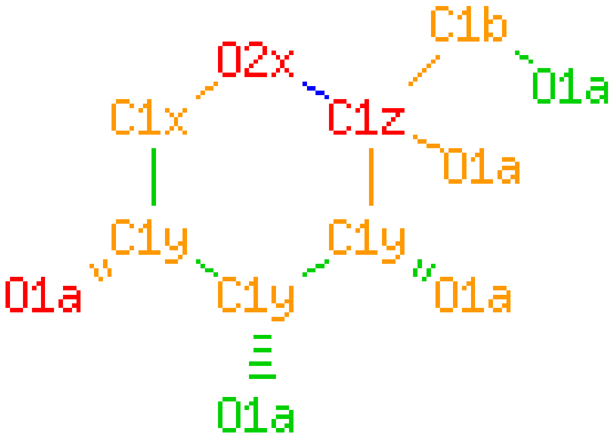

# RC03174_C17367_C06669
**CORRECT: False**
**LABEL ERROR: {('C1y', 'C1y'): {'undercount': 1}}**

Eric Su: 2

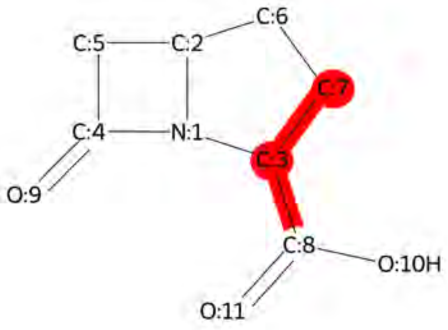


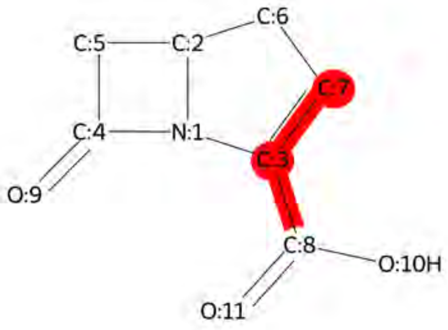


#### E-zyme 2 Computation (may be inconsistent with KEGG dataset)

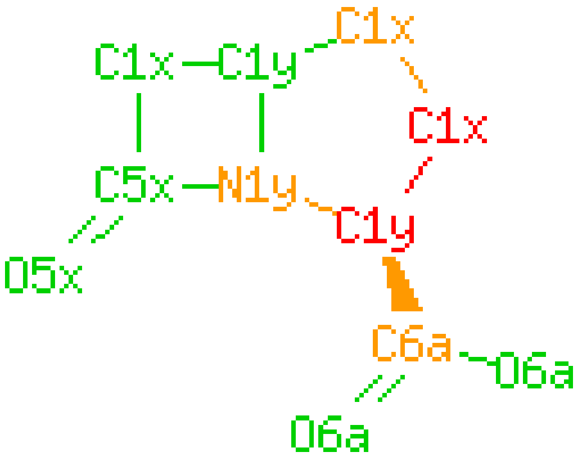


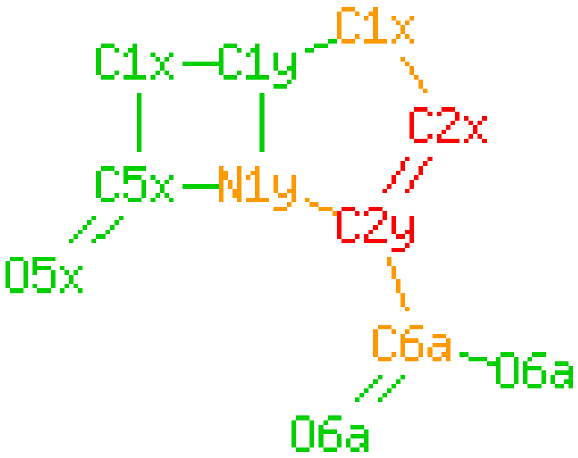

# RC02609_C19823_C00043
**CORRECT: False**
**LABEL ERROR: {('C1y', 'C1y'): {'undercount': 1}}**

Eric Su: 2

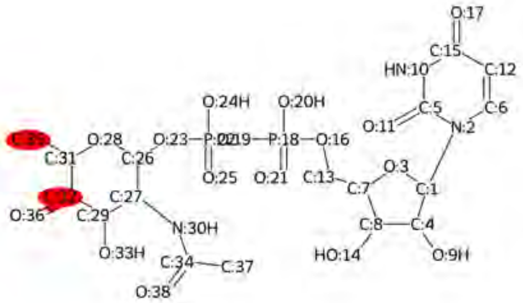


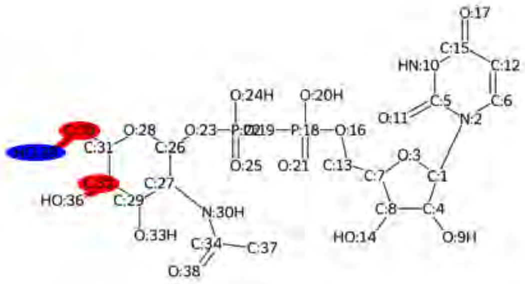


#### E-zyme 2 Computation (may be inconsistent with KEGG dataset)

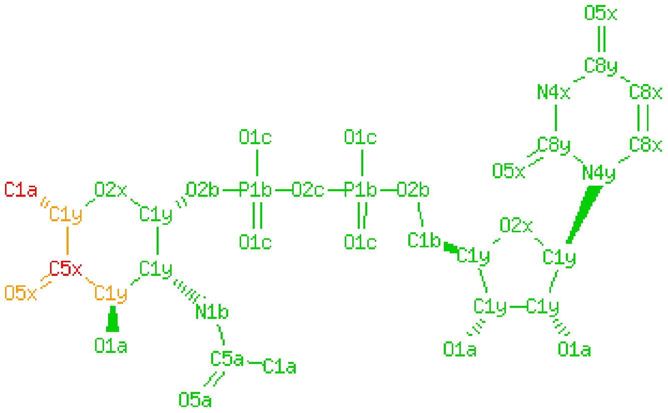


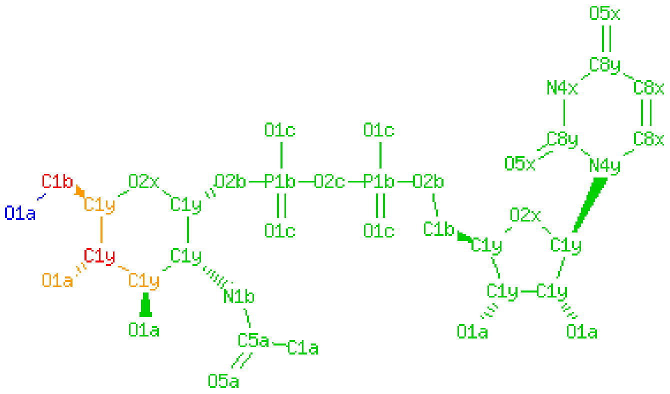

# C2b-C2b

# RC00668_C00417_C02341
**CORRECT: False**
**LABEL ERROR: {('C2c', 'C2c'): {'overcount': 1}, ('C2b', 'C2b'): {'overcount': 1}, ('C1b', 'C2b'): {'undercount': 2}}**

Eric Su: ?

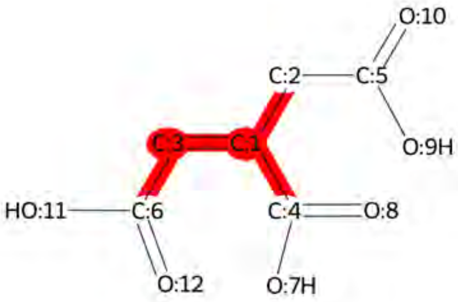


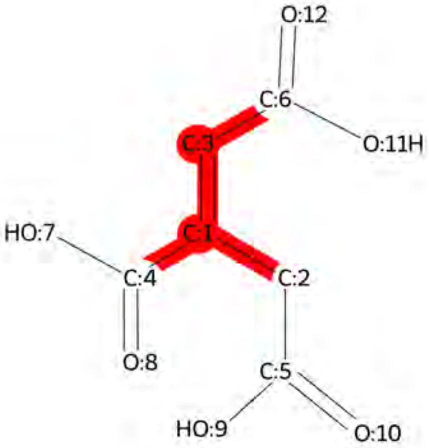


#### E-zyme 2 Computation (may be inconsistent with KEGG dataset)

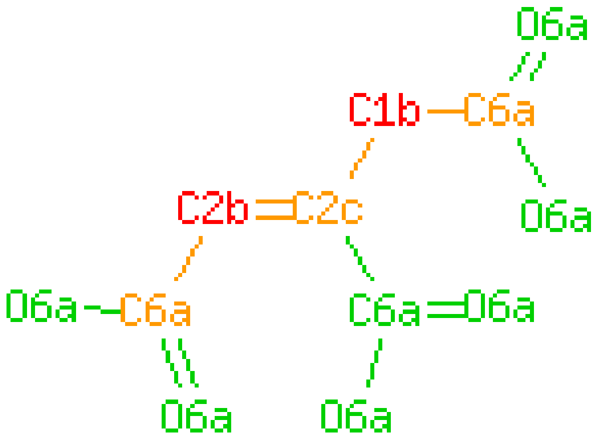


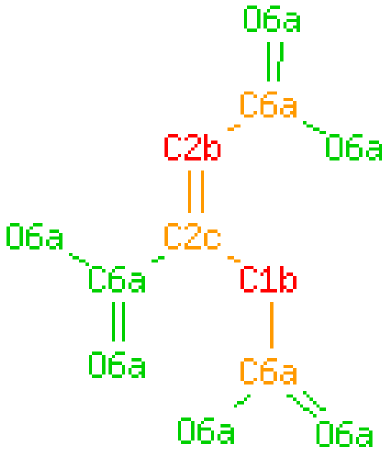

# RC00673_C00427_C01312
### CORRECT: False
### LABEL ERROR: {('C2b', 'C2b'): {'overcount': 1}}

Eric Su: ?

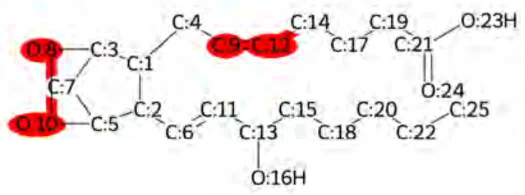


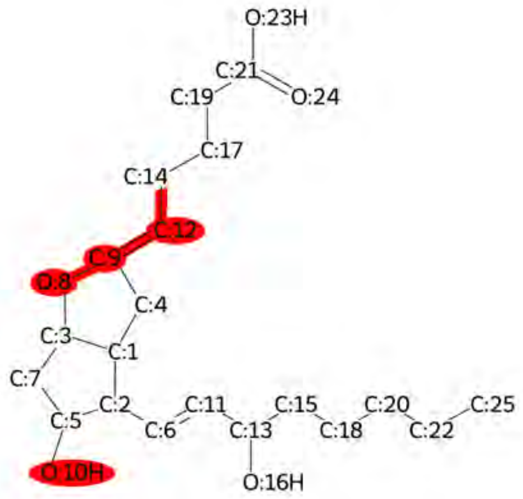


### E-zyme 2 Computation (may be inconsistent with KEGG dataset)

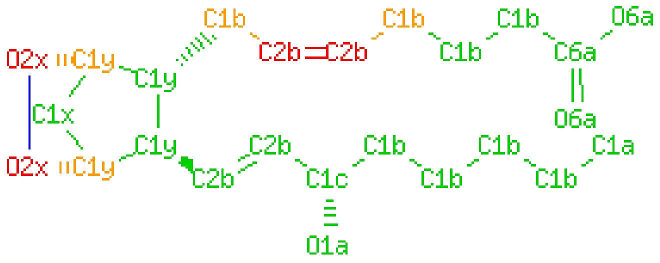


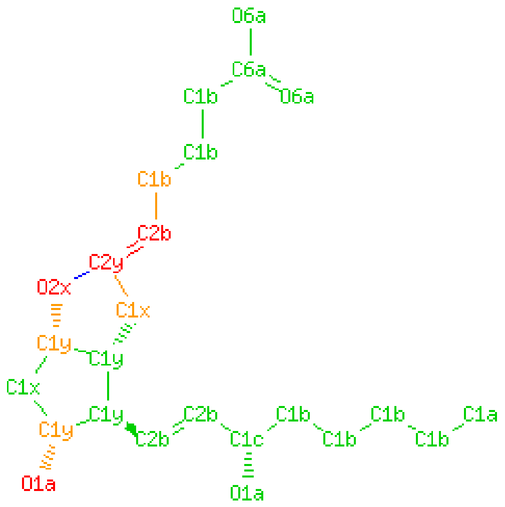

# RC00753_C00596_C06587

**CORRECT: False**

**LABEL ERROR: {('C2c', 'C2c'): {'overcount': 1}, ('C2b', 'C2b'): {'overcount': 1}}**

Eric Su: 5

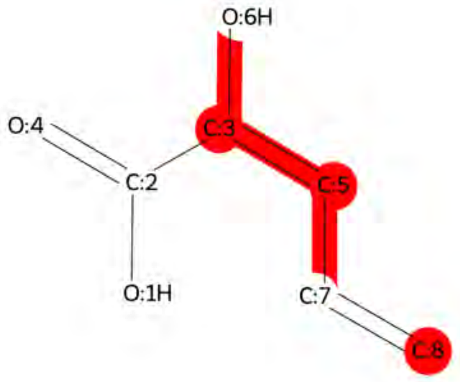


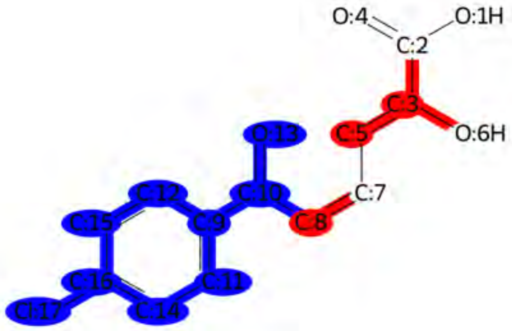


#### E-zyme 2 Computation (may be inconsistent with KEGG dataset)

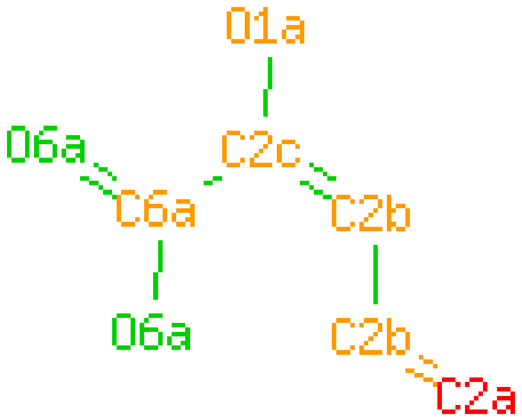


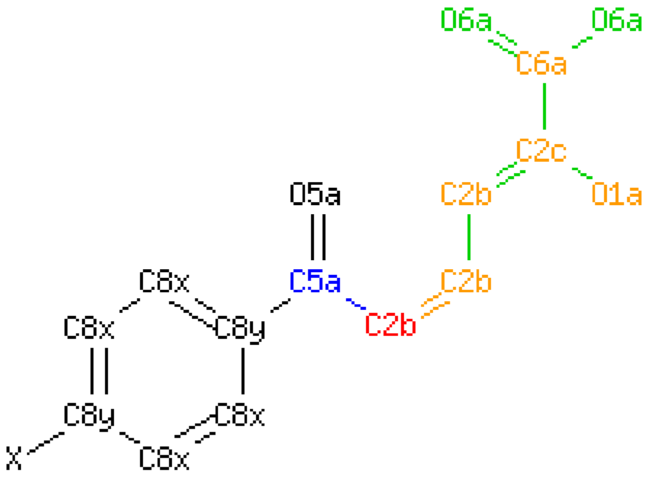

# RC00753_C00596_C07087
**CORRECT: False**
**LABEL ERROR: {('C2c', 'C2c'): {'overcount': 1}, ('C2b', 'C2b'): {'overcount': 1}}**

Eric Su: 5

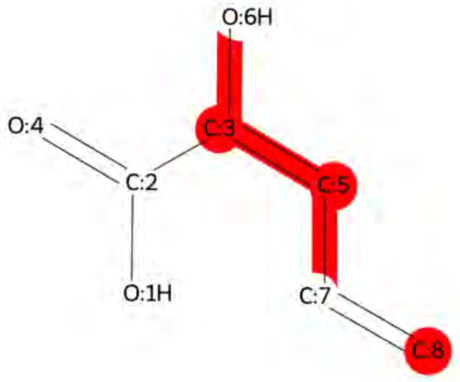


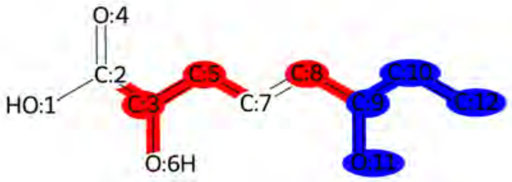


#### E-zyme 2 Computation (may be inconsistent with KEGG dataset)

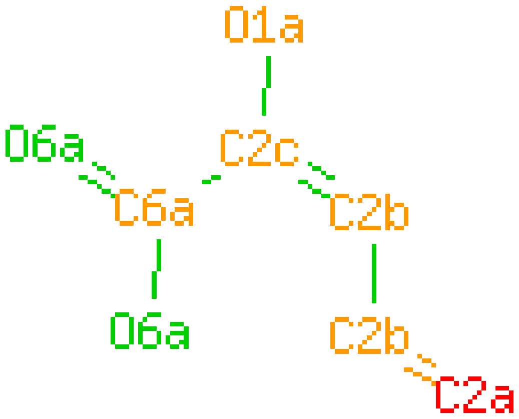


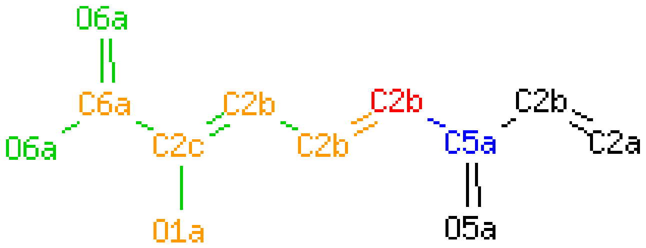

# RC01485_C11354_C06760
**CORRECT: False**
**LABEL ERROR: {('C2b', 'C2b'): {'overcount': 1}}**

Eric Su: 5

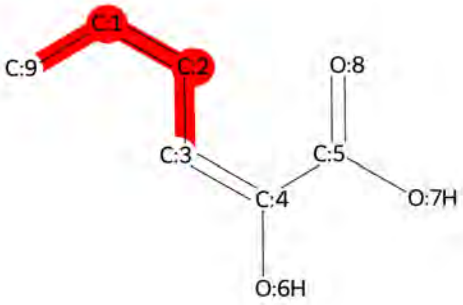


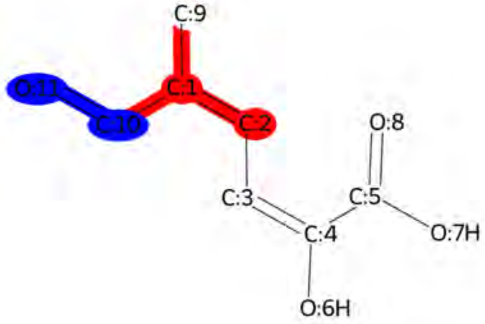


#### E-zyme 2 Computation (may be inconsistent with KEGG dataset)

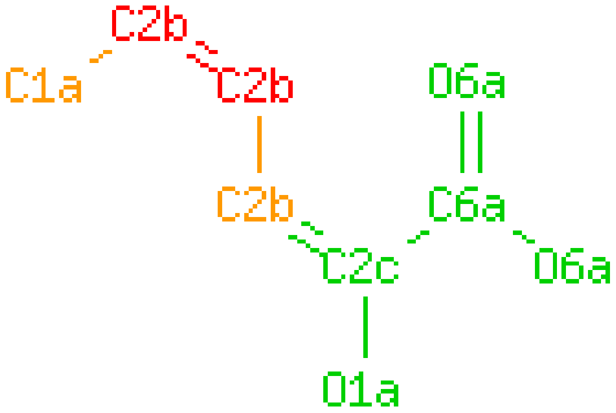


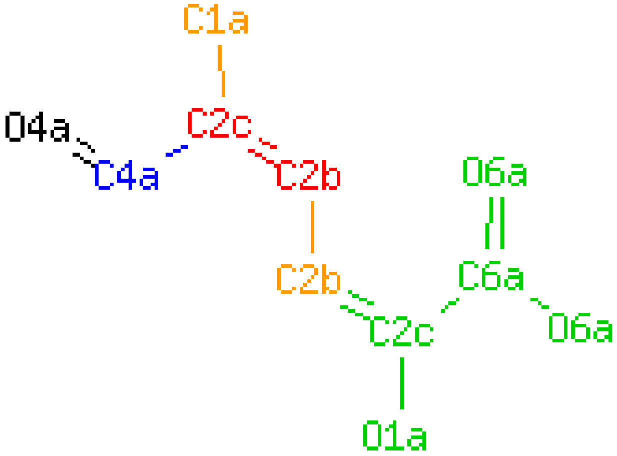

# RC01958_C05421_C15857
### CORRECT: False
### LABEL ERROR: {('C2b', 'C2b'): {'overcount': 2}}

Eric Su: 5

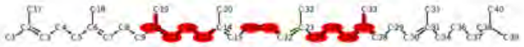


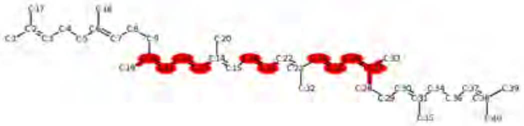


#### E-zyme 2 Computation (may be inconsistent with KEGG dataset)

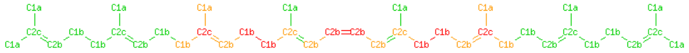


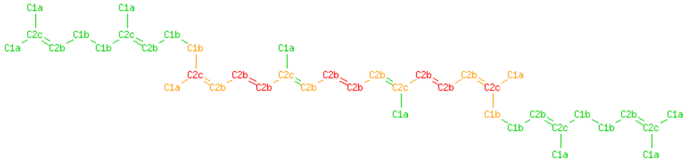

# RC01826_C05917_C00376
**CORRECT: False**
**LABEL ERROR: {('C2b', 'C2b'): {'overcount': 2}}**

Eric Su: 5

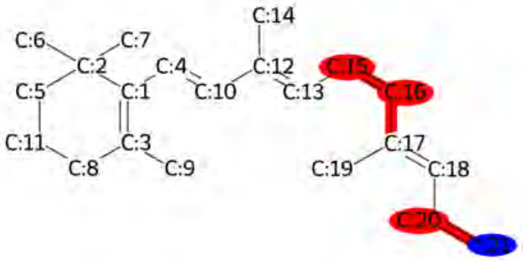


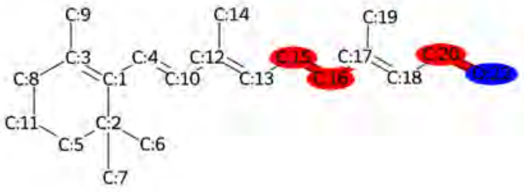


#### E-zyme 2 Computation (may be inconsistent with KEGG dataset)

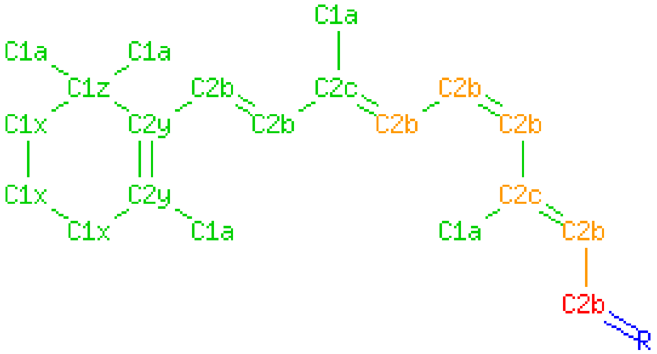


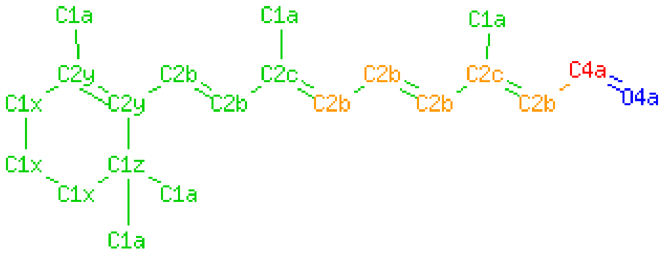

# RC01101_C03427_C05413
### CORRECT: False
### LABEL ERROR: {('C2b', 'C2b'): {'overcount': 1}, ('C2c', 'C2c'): {'overcount': 1}}

Eric Su: 5

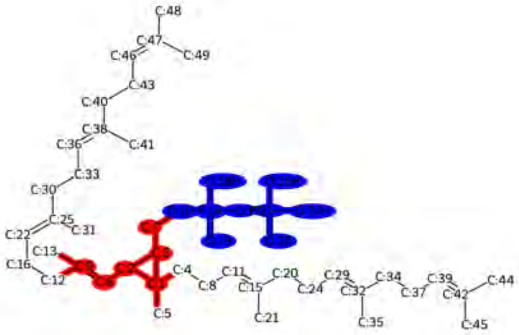


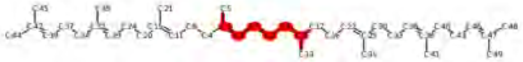


#### E-zyme 2 Computation (may be inconsistent with KEGG dataset)

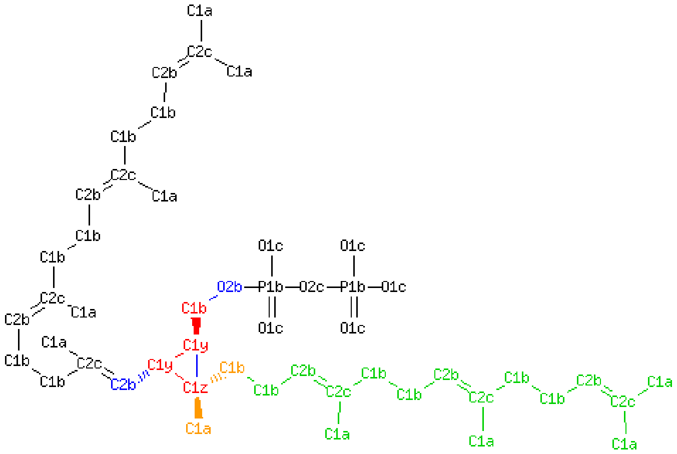


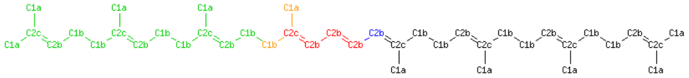

# RC01101_C03427_C05421
### CORRECT: False
### LABEL ERROR: {('C2b', 'C2b'): {'overcount': 1}, ('C2c', 'C2c'): {'overcount': 1}}

Eric Su: 5

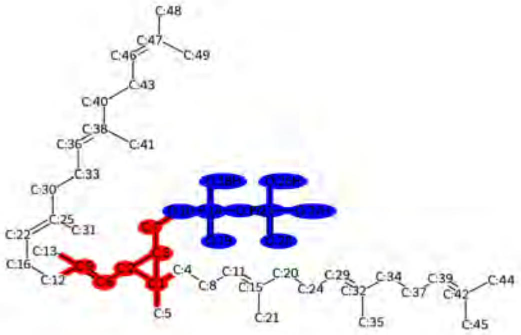


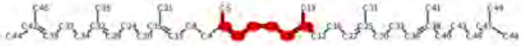


#### E-zyme 2 Computation (may be inconsistent with KEGG dataset)

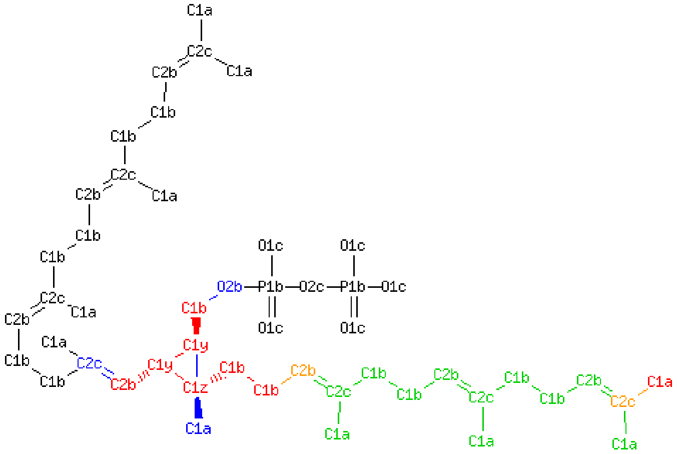


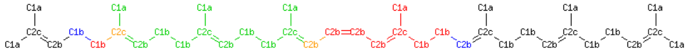

# RC02357_C17758_C08538
**CORRECT: False**
**LABEL ERROR: {('C2c', 'C2y'): {'overcount': 1}, ('C2b', 'C2b'): {'overcount': 1}, ('C2b', 'C2x'): {'overcount': 1}}**

Eric Su: 5 ?

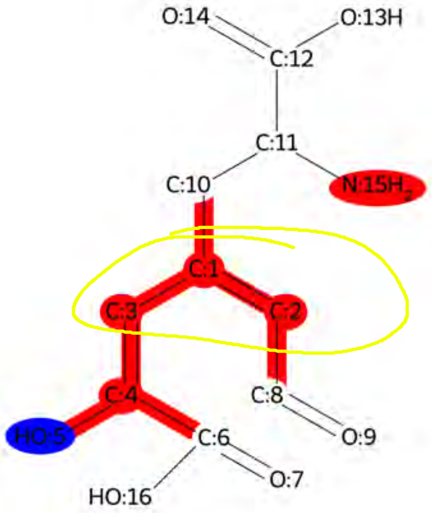


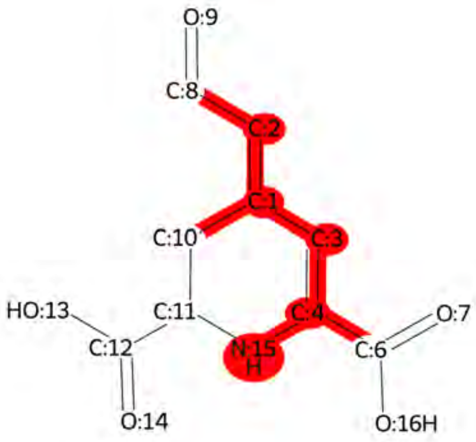


#### E-zyme 2 Computation (may be inconsistent with KEGG dataset)

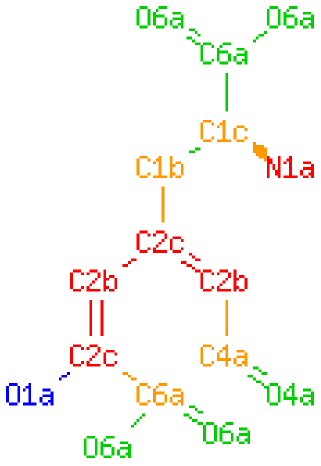


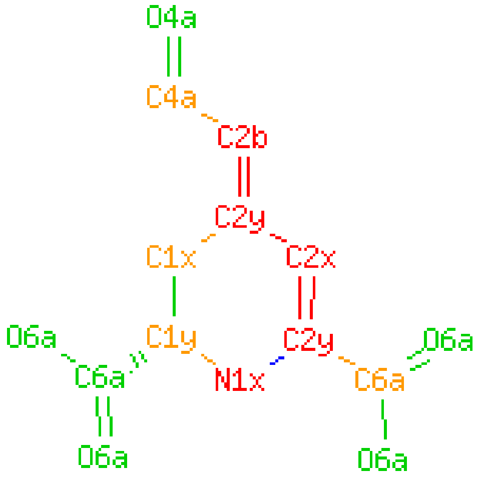

# RC01329_C20484_C20692
### CORRECT: False
### LABEL ERROR: {('C2b', 'C2b'): {'overcount': 1}, ('C2c', 'C2c'): {'overcount': 1}}

Eric Su: 5

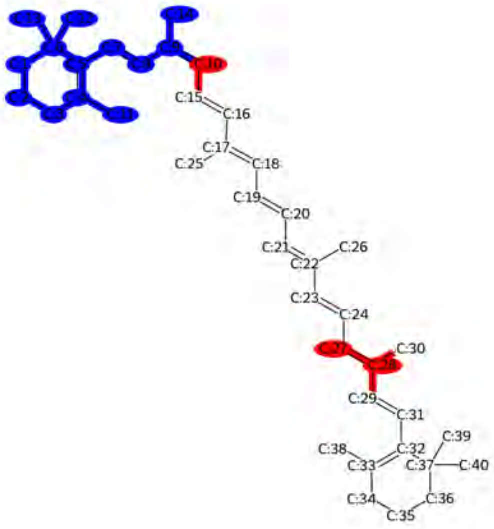


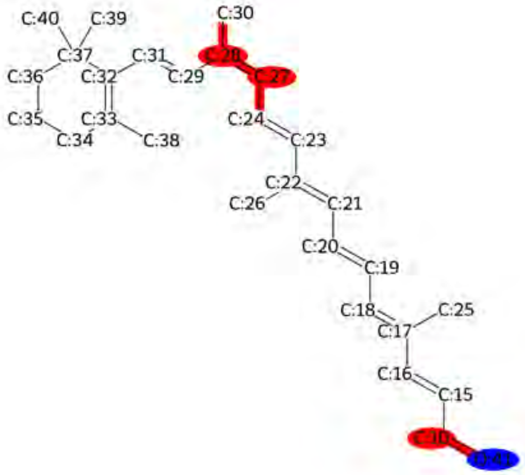


#### E-zyme 2 Computation (may be inconsistent with KEGG dataset)

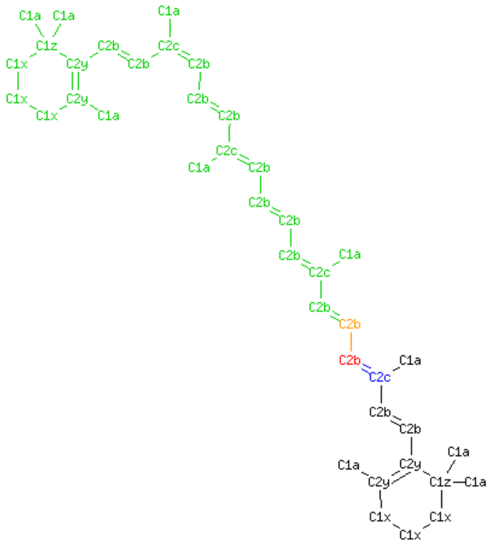


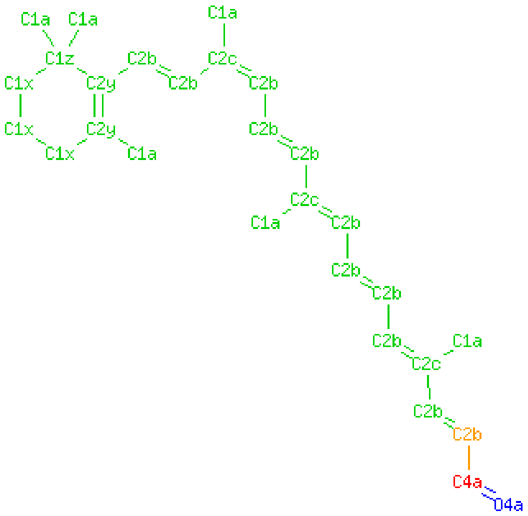

# RC02869_C00353_C03427
### CORRECT: False
### LABEL ERROR: {('C2c', 'C2c'): {'overcount': 1}, ('C2b', 'C2b'): {'overcount': 1}}

Eric Su: 5

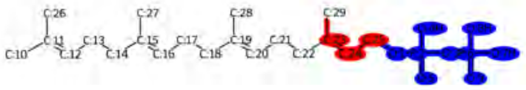


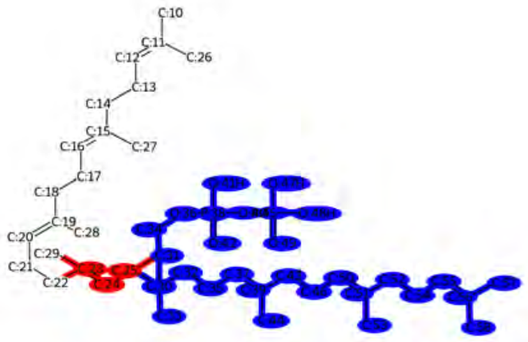


### E-zyme 2 Computation (may be inconsistent with KEGG dataset)

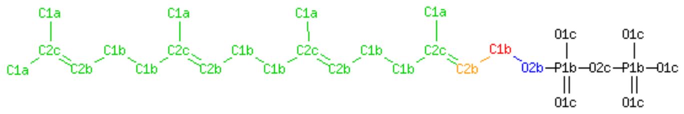


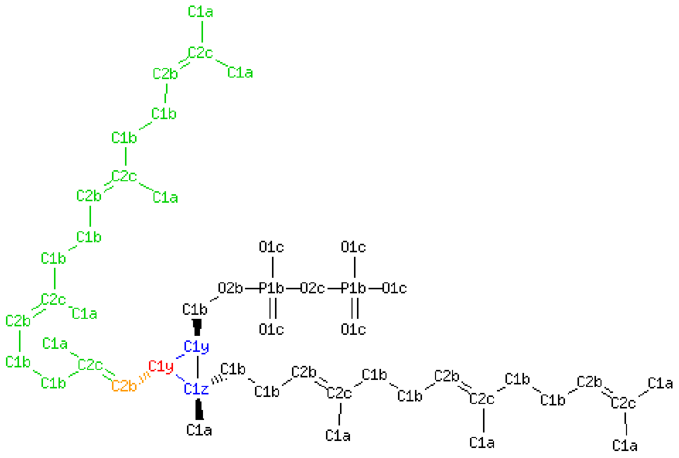

# RC01398_C06792_C06790
**CORRECT: False**
**LABEL ERROR: {('C2b', 'C2b'): {'overcount': 1}}**

Eric Su: 5?

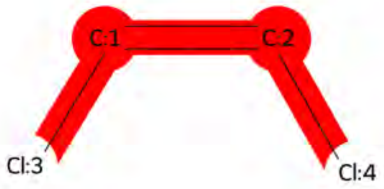


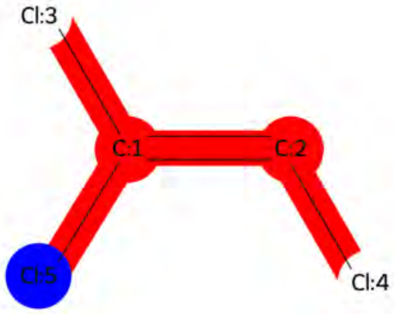


#### E-zyme 2 Computation (may be inconsistent with KEGG dataset)

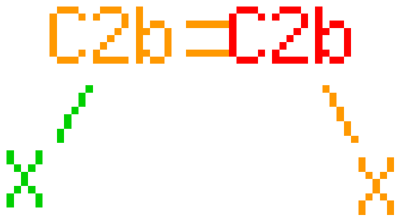


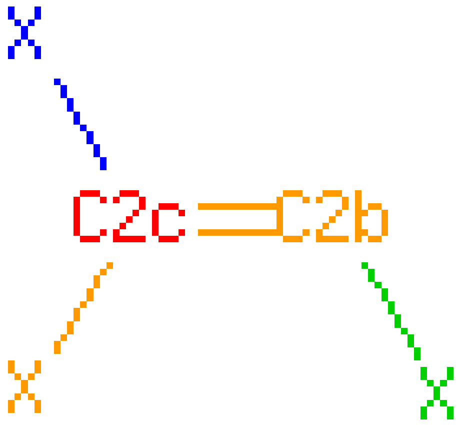

# RC01639_C13431_C13433
### CORRECT: False
### LABEL ERROR: {('C2c', 'C2c'): {'overcount': 2}, ('C2b', 'C2b'): {'overcount': 2}}

Eric Su: 5

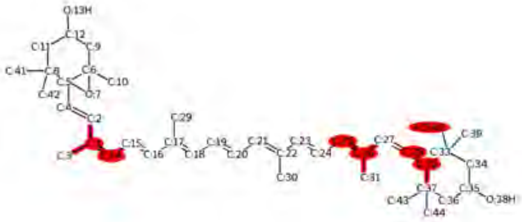


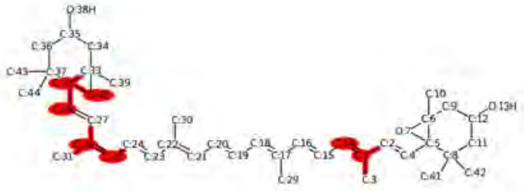


#### E-zyme 2 Computation (may be inconsistent with KEGG dataset)

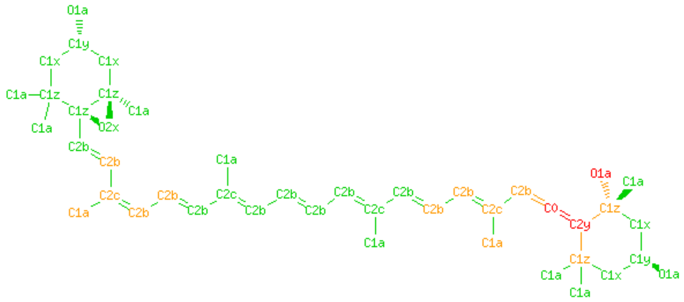


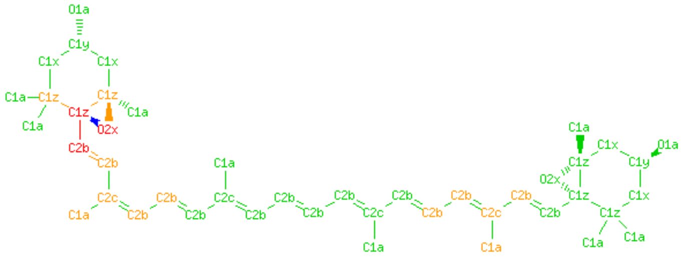

# RC03372_C21143_C06688
### CORRECT: False
### LABEL ERROR: {('C2b', 'C2b'): {'overcount': 1}}

Eric Su: 10

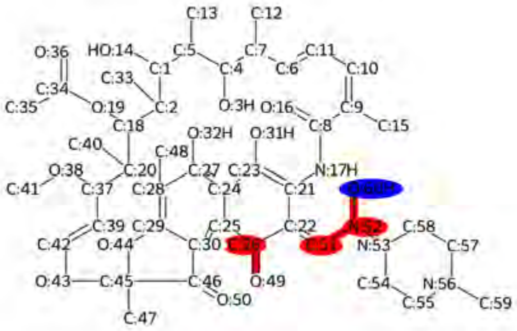


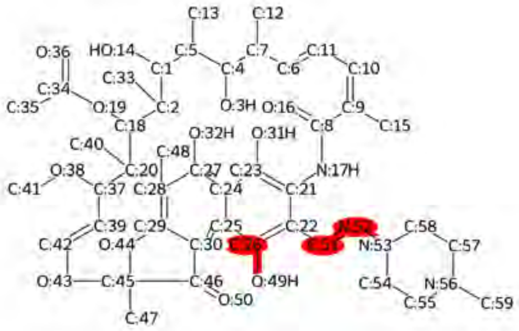


### E-zyme 2 Computation (may be inconsistent with KEGG dataset)

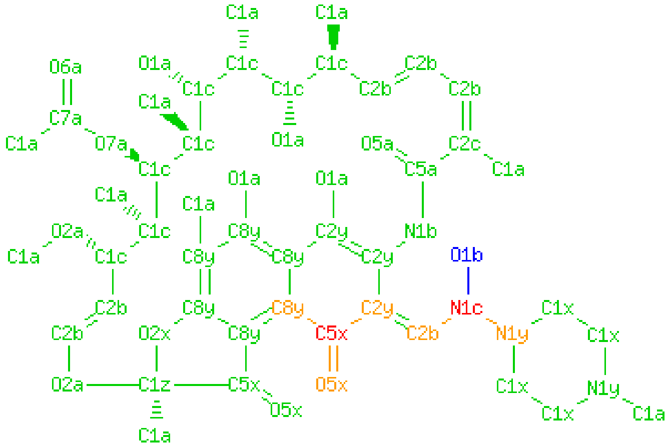


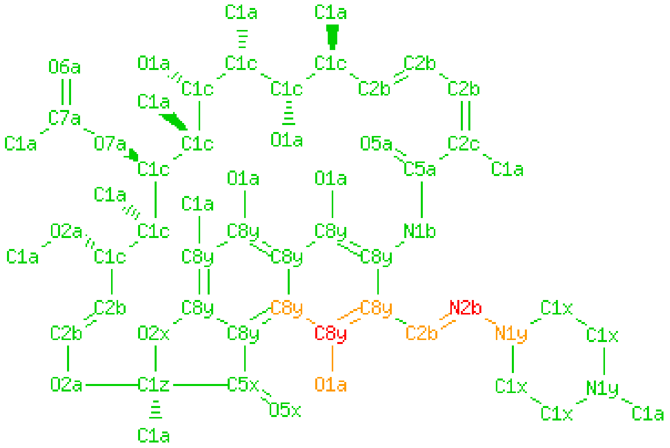

# C2b-C2x

# RC01547_C00448_C12142
**CORRECT: False**
**LABEL ERROR: {('C2b', 'C2x'): {'overcount': 1}}**

Eric Su: 3

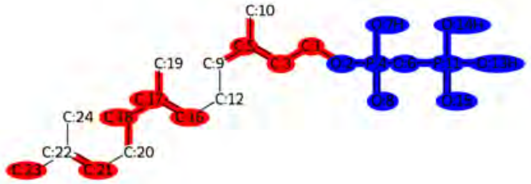


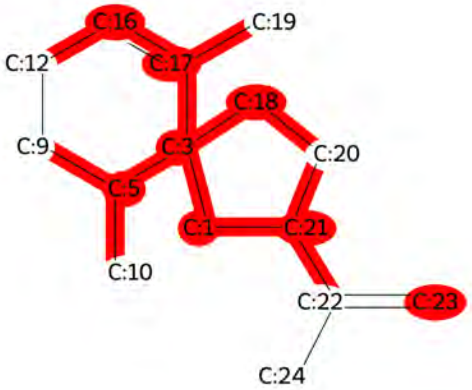


#### E-zyme 2 Computation (may be inconsistent with KEGG dataset)

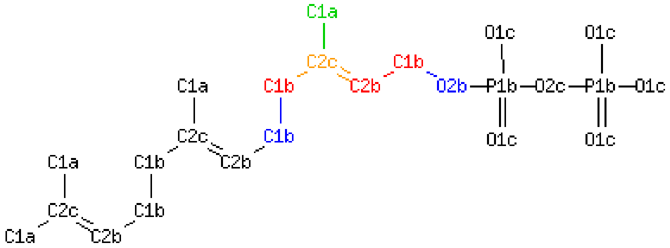


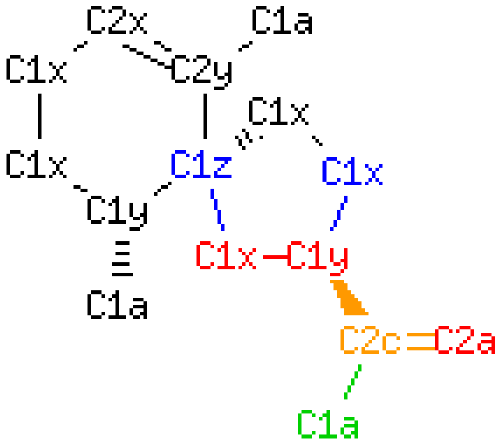

# RC01832_C00448_C16143
**CORRECT: False**
**LABEL ERROR: {('C2b', 'C2x'): {'overcount': 1}, ('C2c', 'C2y'): {'overcount': 1}}**

Eric Su: 5, possible 3

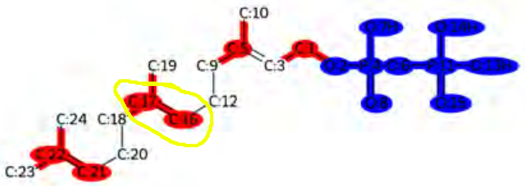


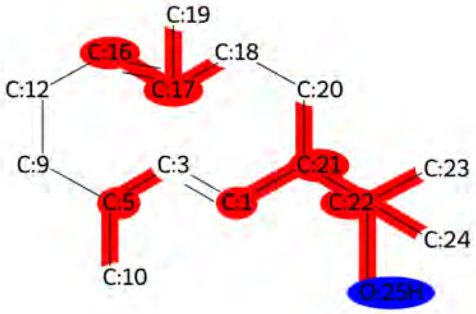


#### E-zyme 2 Computation (may be inconsistent with KEGG dataset)

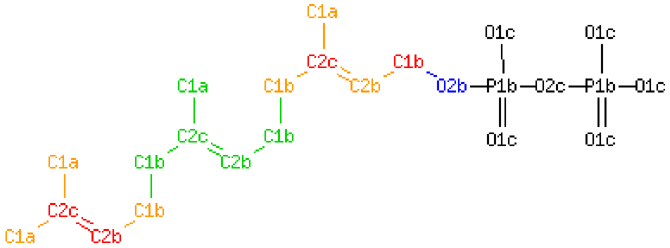


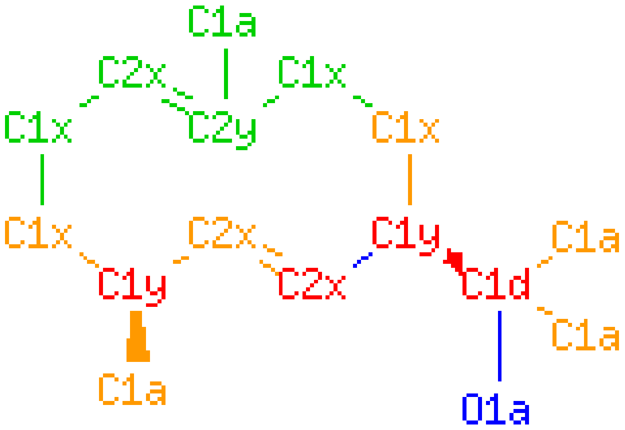

# RC02357_C17758_C08538
**CORRECT: False**
**LABEL ERROR: {('C2c', 'C2y'): {'overcount': 1}, ('C2b', 'C2b'): {'overcount': 1}, ('C2b', 'C2x'): {'overcount': 1}}**

Eric Su: 5

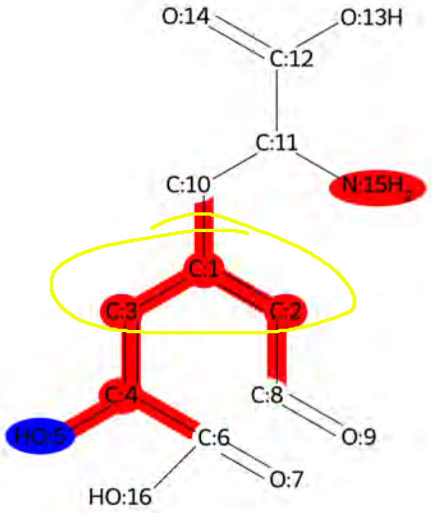


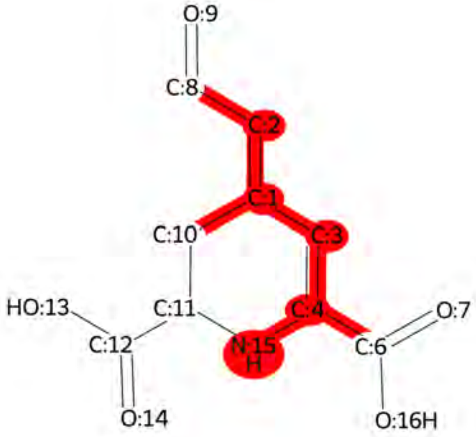


#### E-zyme 2 Computation (may be inconsistent with KEGG dataset)

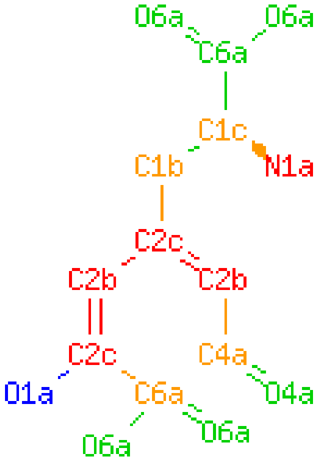


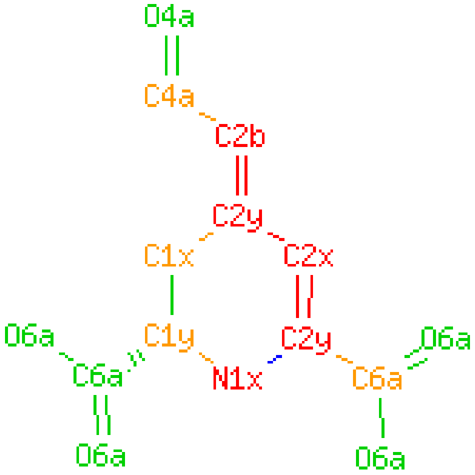

# RC02887_C05375_C04484
**CORRECT: False**
**LABEL ERROR: {('C2b', 'C2x'): {'undercount': 1}, ('C2c', 'C2y'): {'undercount': 1}}**

Eric Su: 6

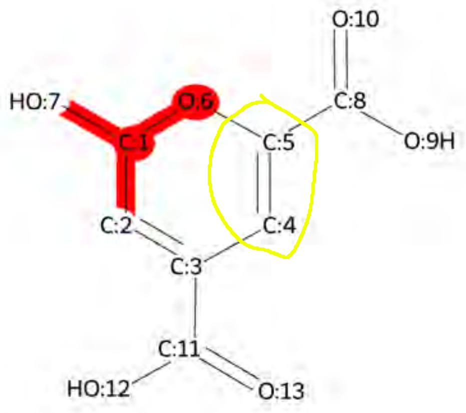


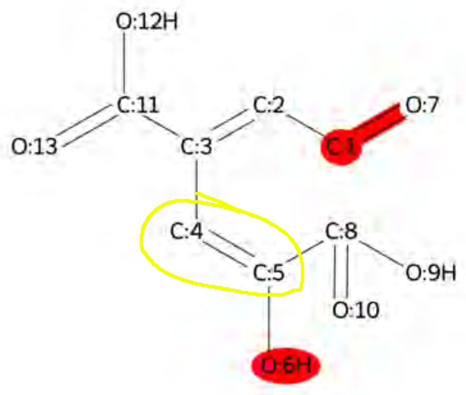


#### E-zyme 2 Computation (may be inconsistent with KEGG dataset)

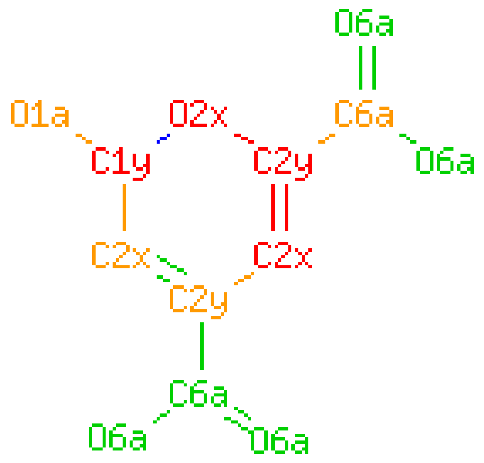


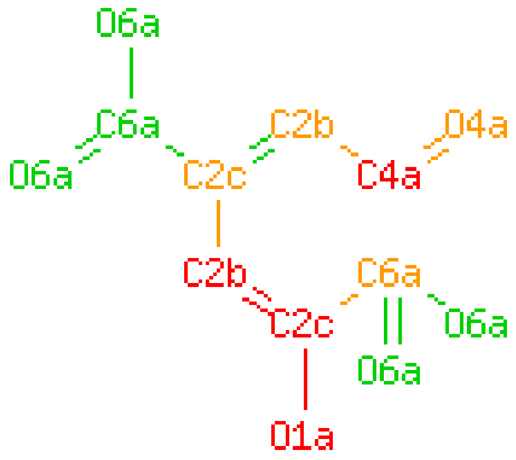

# RC03051_C20367_C20366
### CORRECT: False
### LABEL ERROR: {('C2b', 'C2x'): {'overcount': 2}}

Eric Su: 6

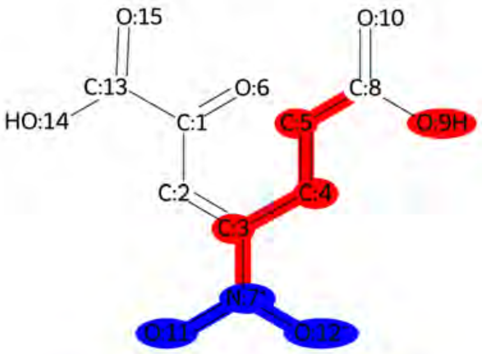


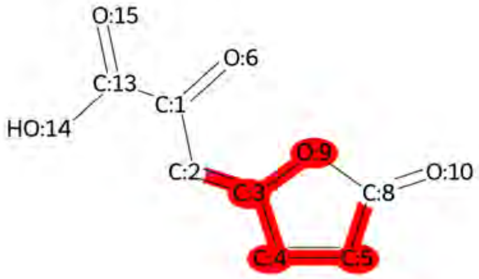


#### E-zyme 2 Computation (may be inconsistent with KEGG dataset)

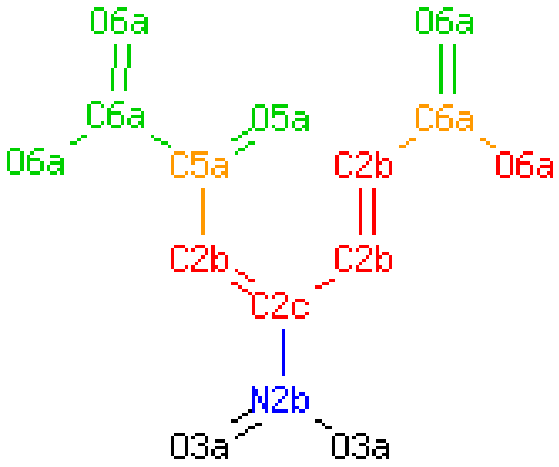


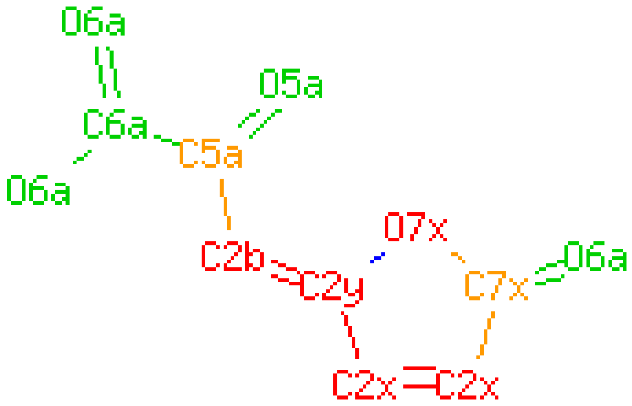

# RC03084_C14085_C14086
**CORRECT: False**
**LABEL ERROR: {('C2b', 'C2x'): {'undercount': 2}}**

Eric Su: 6 ?

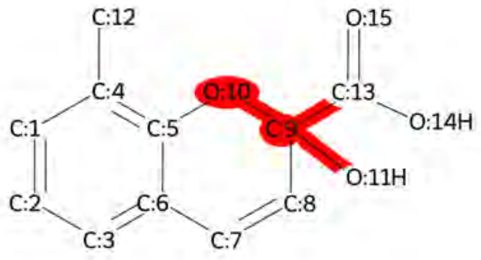


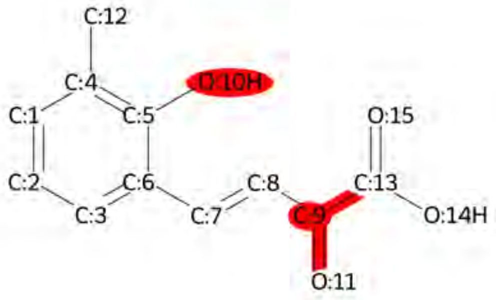


#### E-zyme 2 Computation (may be inconsistent with KEGG dataset)

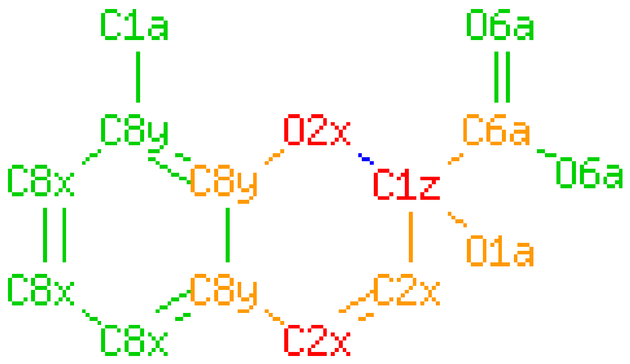


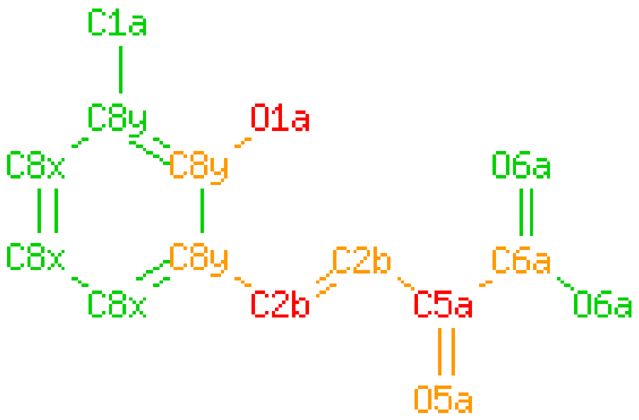

# RC03084_C06204_C06203
### CORRECT: False
### LABEL ERROR: {('C2b', 'C2x'): {'undercount': 2}}

Eric Su: 6

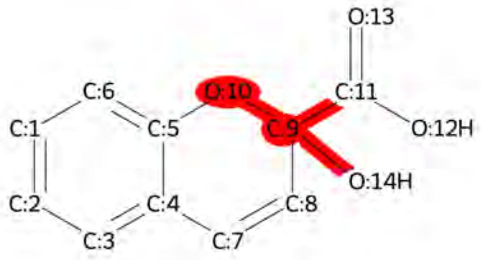


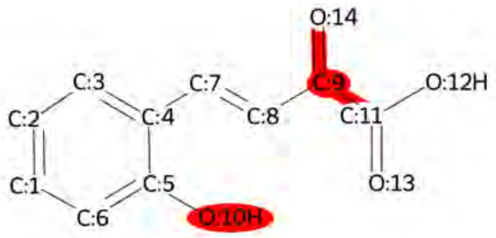


#### E-zyme 2 Computation (may be inconsistent with KEGG dataset)

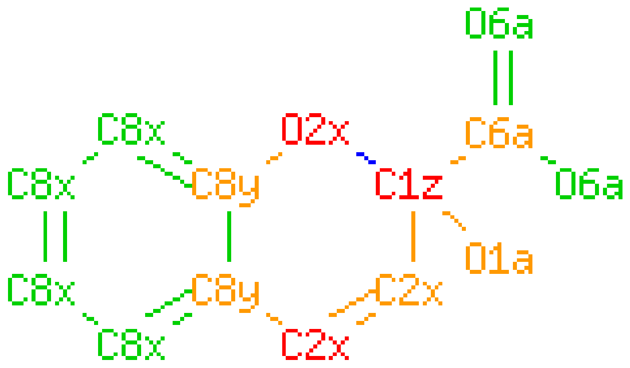


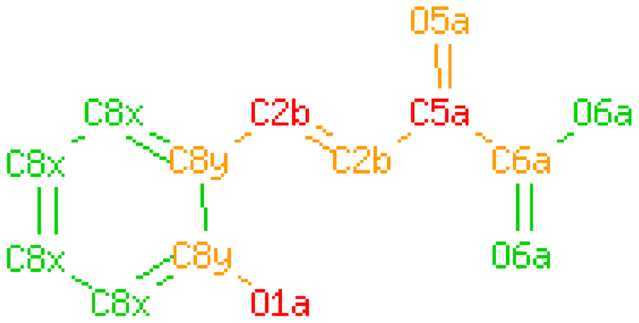

# RC03084_C14106_C14107
**CORRECT: False**
**LABEL ERROR: {('C2b', 'C2x'): {'undercount': 2}}**

Eric Su: 6

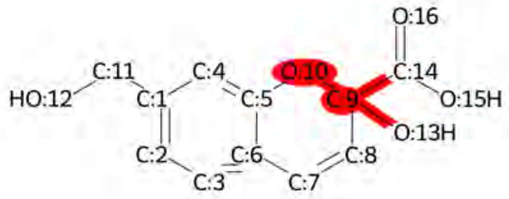


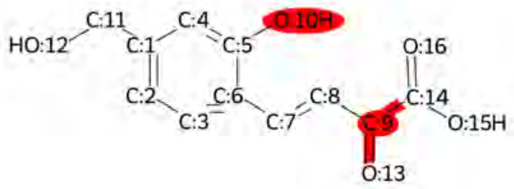


#### E-zyme 2 Computation (may be inconsistent with KEGG dataset)

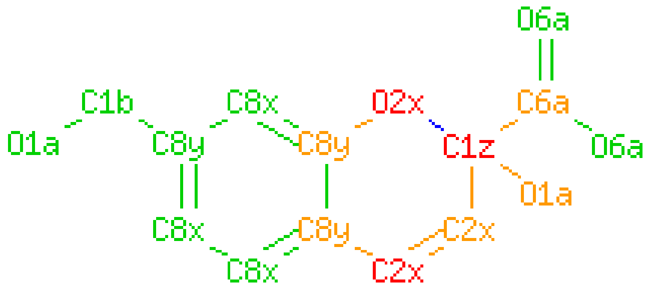


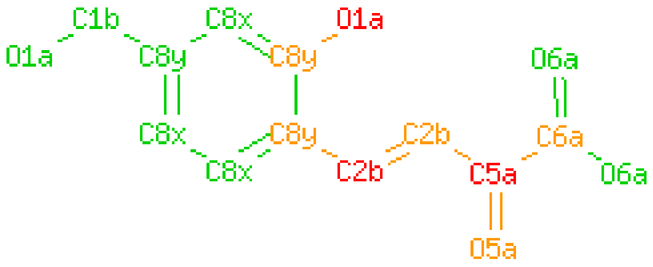

# RC03084_C11425_C11426
**CORRECT: False**
**LABEL ERROR: {('C2b', 'C2x'): {'undercount': 2}}**

Eric Su: 6

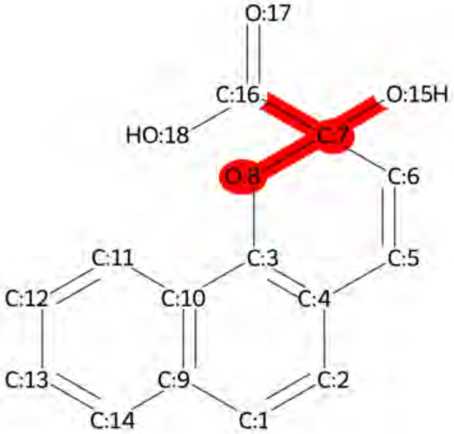


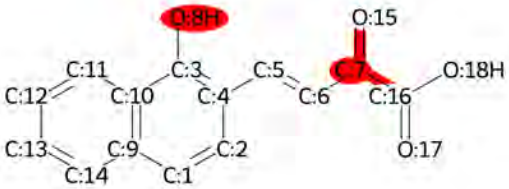


#### E-zyme 2 Computation (may be inconsistent with KEGG dataset)

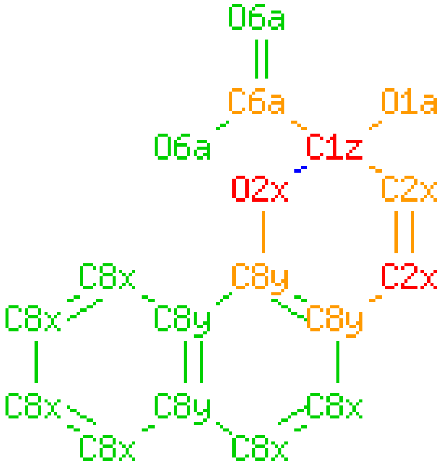


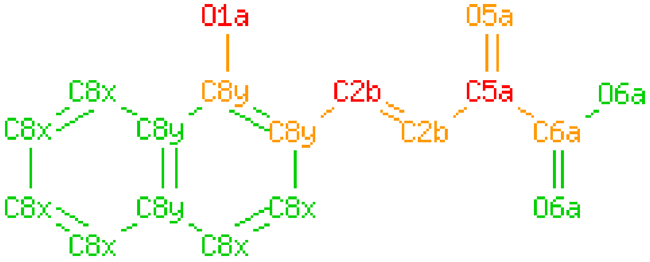

# RC03084_C14094_C14095
**CORRECT: False**
**LABEL ERROR: {('C2b', 'C2x'): {'undercount': 2}}**

Eric Su: 6

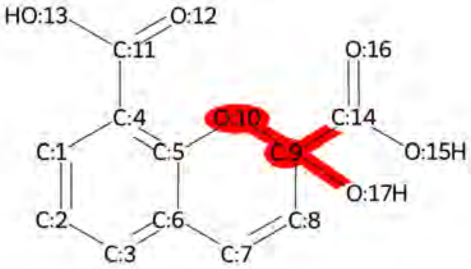


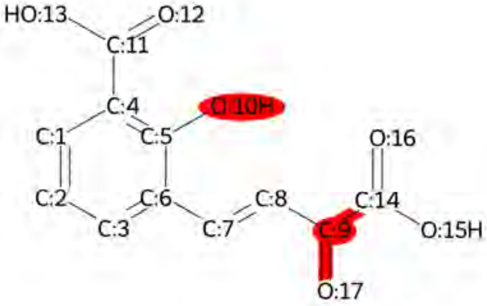


#### E-zyme 2 Computation (may be inconsistent with KEGG dataset)

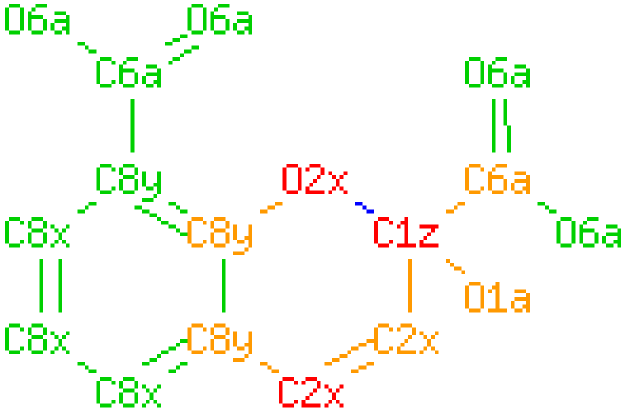


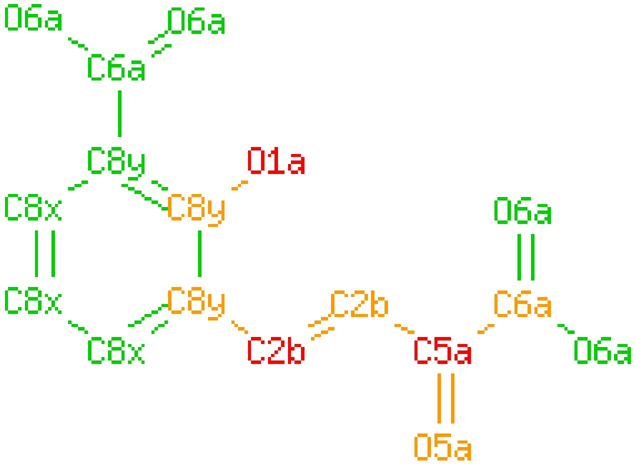

# RC02586_C00353_C09140
**CORRECT: False**
**LABEL ERROR: {('C2c', 'C2y'): {'overcount': 1}, ('C2b', 'C2x'): {'overcount': 1}}**

Eric Su: unknown error in my parity check

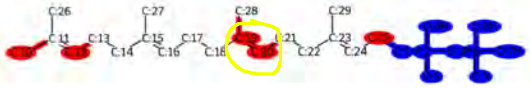


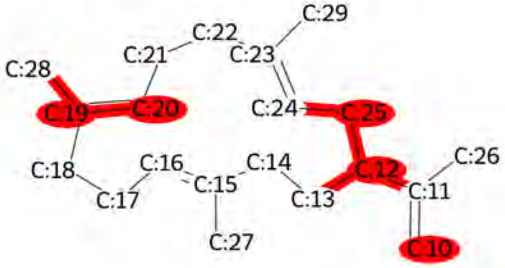


#### E-zyme 2 Computation (may be inconsistent with KEGG dataset)

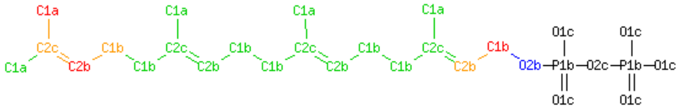


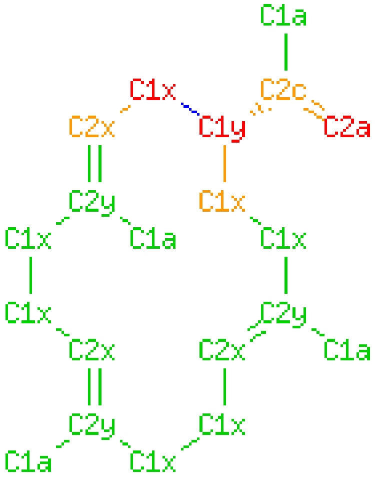

# C2c-C2c

# RC00668_C00417_C02341

**CORRECT: False**

**LABEL ERROR: {('C2c', 'C2c'): {'overcount': 1}, ('C2b', 'C2b'): {'overcount': 1}, ('C1b', 'C2b'): {'undercount': 2}}**

Eric Su: pages 1-8 show examples previously annotated in the c2b-c2b file, mostly relating to double bond stereo and some atom mapping issues.

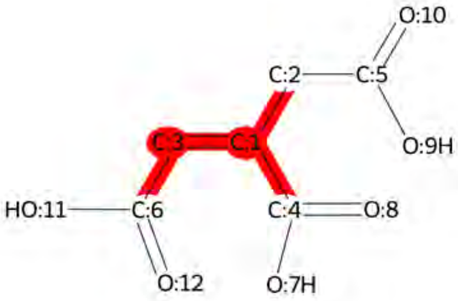


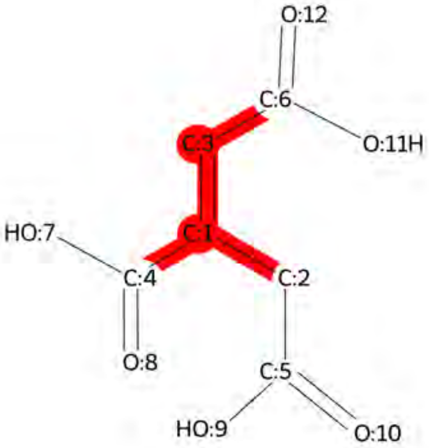


#### E-zyme 2 Computation (may be inconsistent with KEGG dataset)

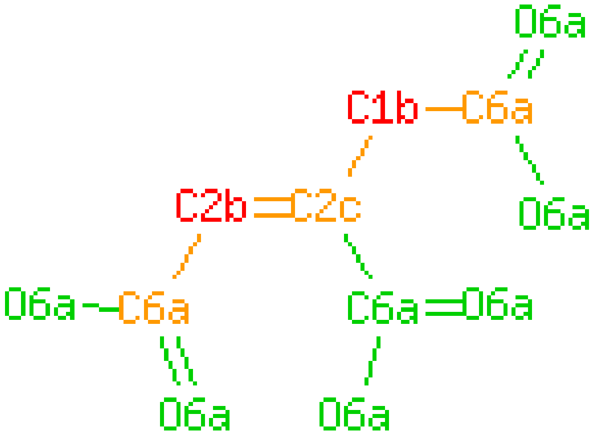


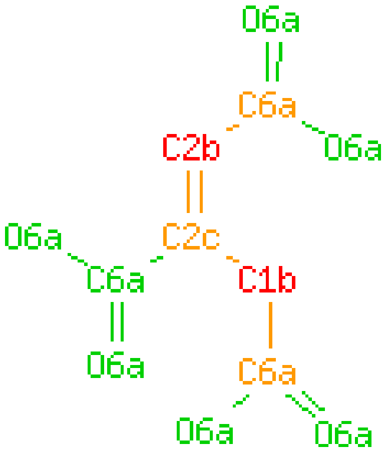

# RC00753_C00596_C06587
CORRECT: False
LABEL ERROR: {('C2c', 'C2c'): {'overcount': 1}, ('C2b', 'C2b'): {'overcount': 1}}

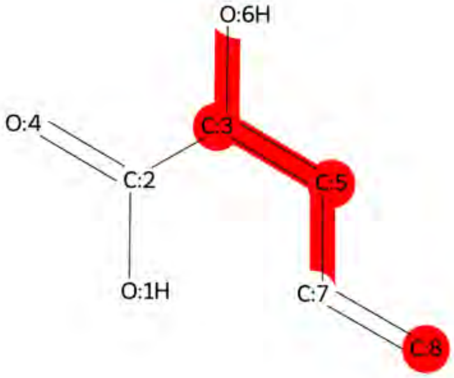


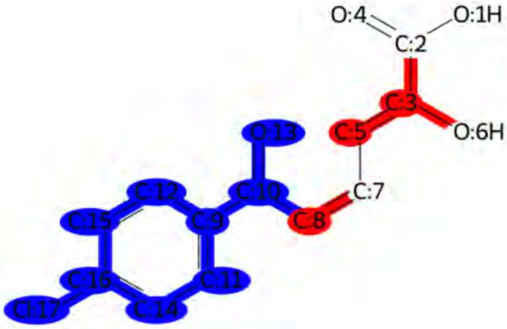


#### E-zyme 2 Computation (may be inconsistent with KEGG dataset)

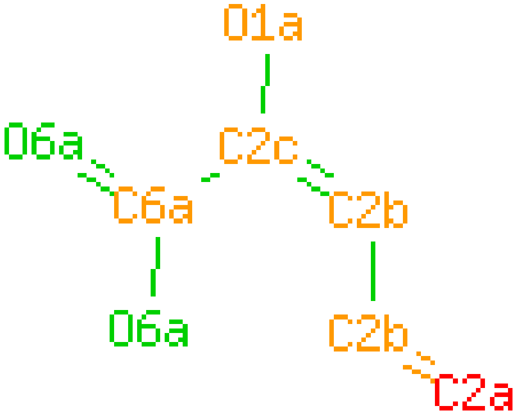


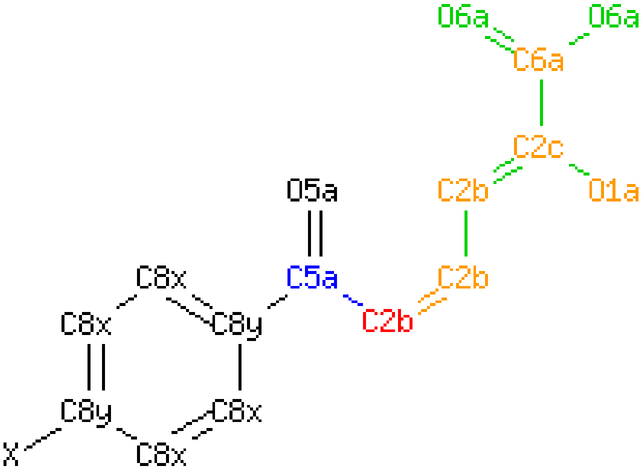

# RC00753_C00596_C07087
CORRECT: False
LABEL ERROR: {('C2c', 'C2c'): {'overcount': 1}, ('C2b', 'C2b'): {'overcount': 1}}

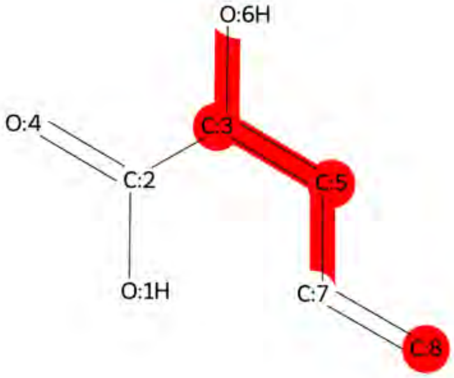


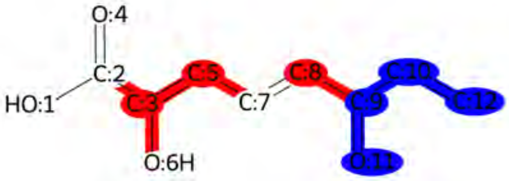


#### E-zyme 2 Computation (may be inconsistent with KEGG dataset)

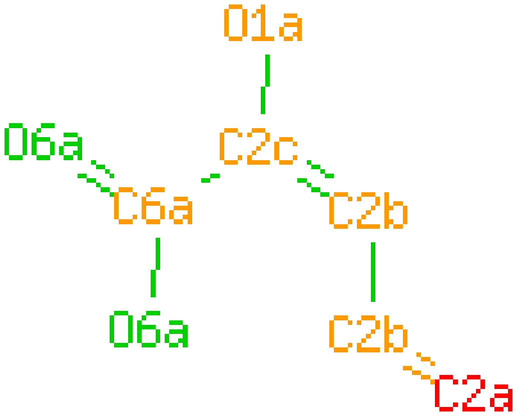


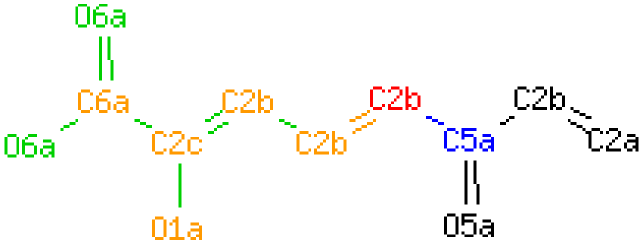

# RC01101_C03427_C05421
### CORRECT: False
### LABEL ERROR: {('C2b', 'C2b'): {'overcount': 1}, ('C2c', 'C2c'): {'overcount': 1}}

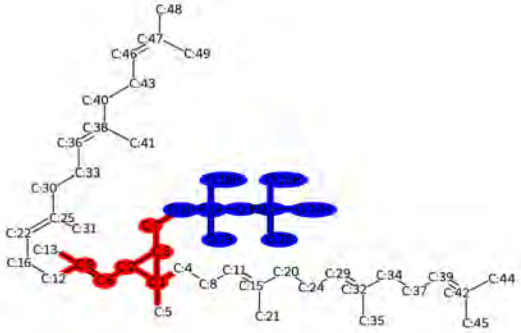


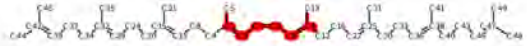


#### E-zyme 2 Computation (may be inconsistent with KEGG dataset)

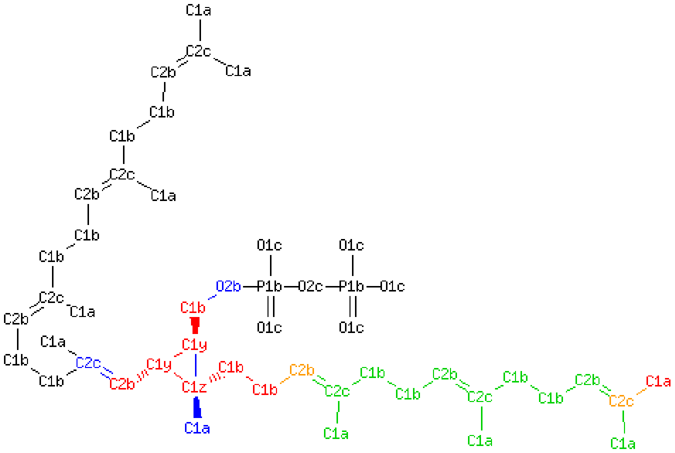


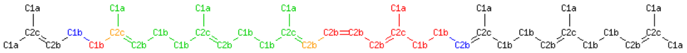

# RC01101_C03427_C05413
### CORRECT: False
### LABEL ERROR: {('C2b', 'C2b'): {'overcount': 1}, ('C2c', 'C2c'): {'overcount': 1}}

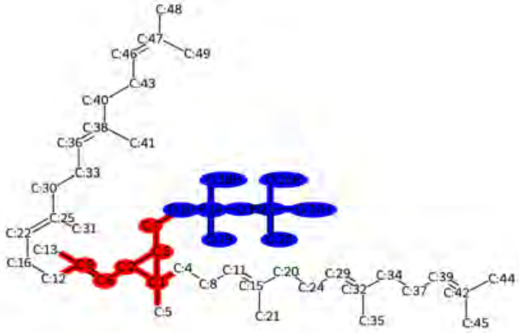


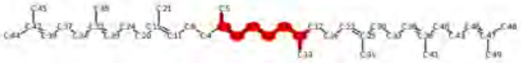


### E-zyme 2 Computation (may be inconsistent with KEGG dataset)

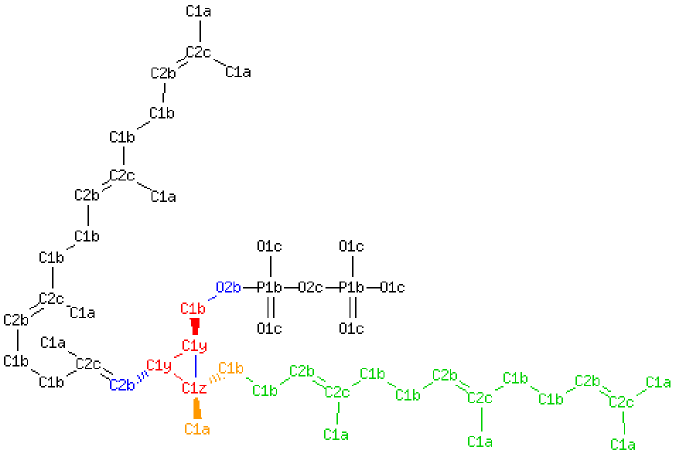


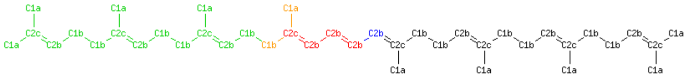

# RC01329_C20484_C20692
### CORRECT: False
### LABEL ERROR: {('C2b', 'C2b'): {'overcount': 1}, ('C2c', 'C2c'): {'overcount': 1}}

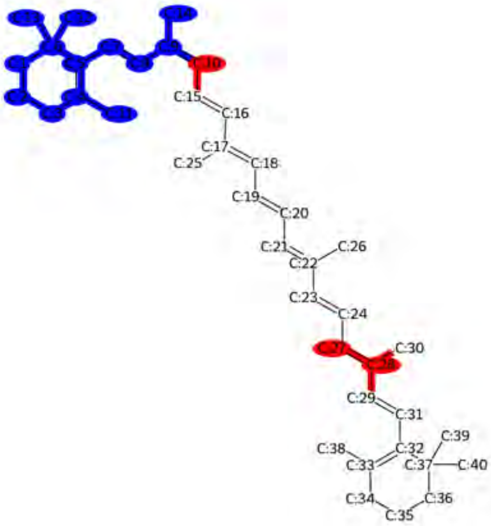


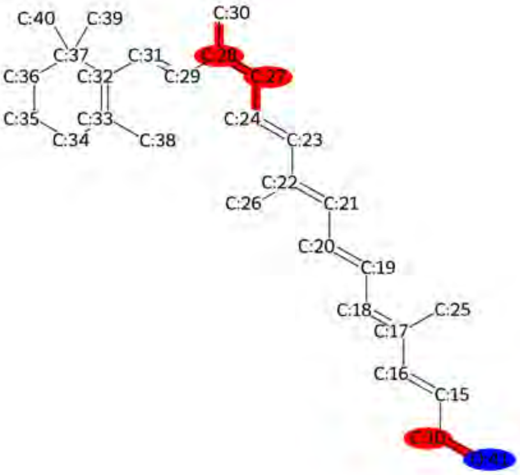


### E-zyme 2 Computation (may be inconsistent with KEGG dataset)

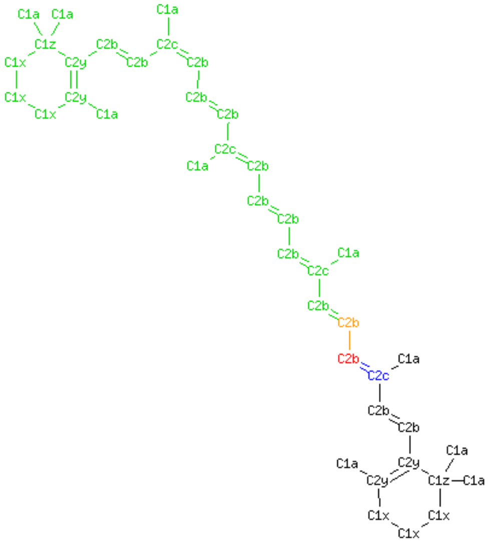


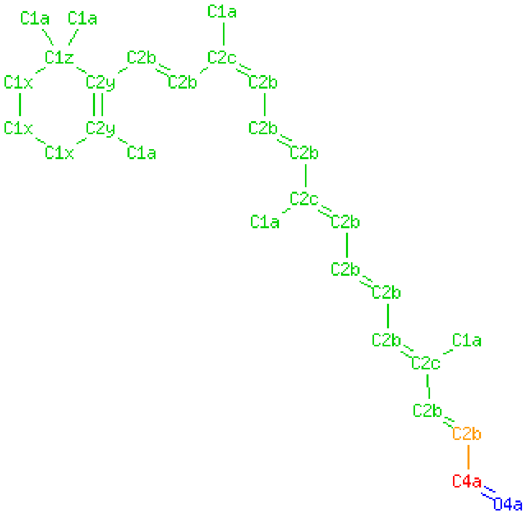

# RC02869_C00353_C03427
### CORRECT: False
### LABEL ERROR: {('C2c', 'C2c'): {'overcount': 1}, ('C2b', 'C2b'): {'overcount': 1}}

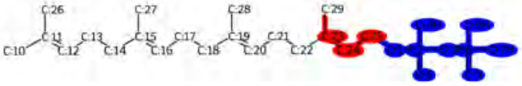


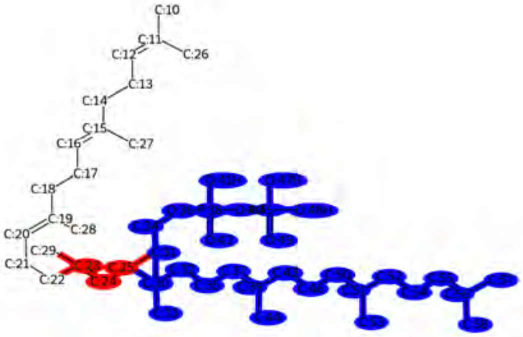


#### E-zyme 2 Computation (may be inconsistent with KEGG dataset)

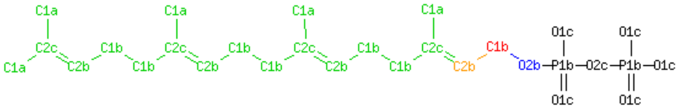


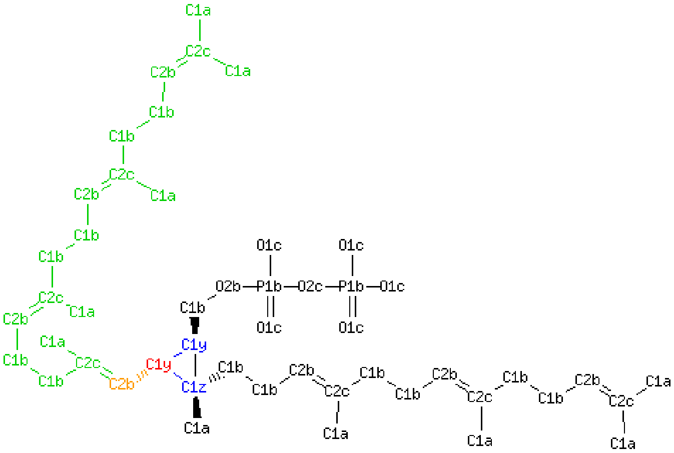

# RC01639_C13431_C13433
### CORRECT: False
### LABEL ERROR: {('C2c', 'C2c'): {'overcount': 2}, ('C2b', 'C2b'): {'overcount': 2}}

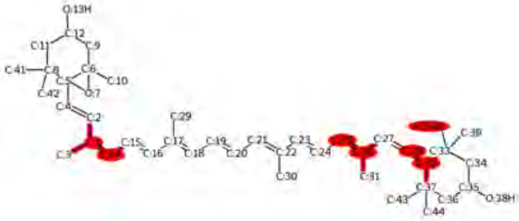


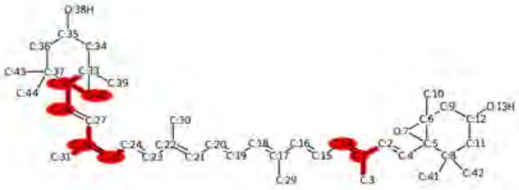


### E-zyme 2 Computation (may be inconsistent with KEGG dataset)

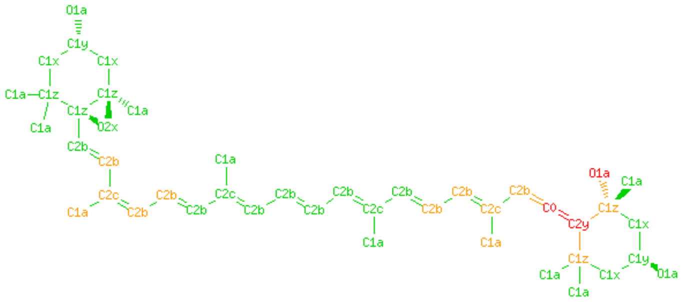


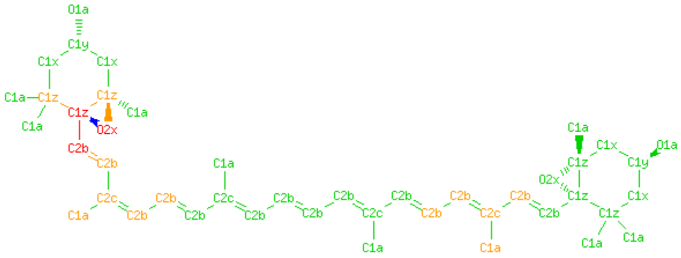

# RC03121_C16283_C16285
**CORRECT: False**
**LABEL ERROR: {('C2c', 'C2c'): {'overcount': 1}}**

Eric Su: 8

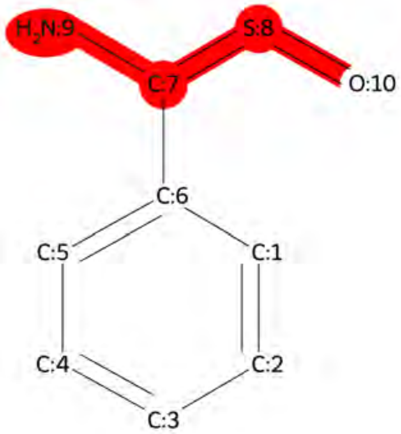


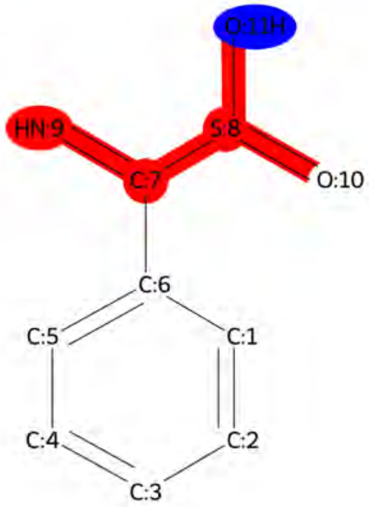


#### E-zyme 2 Computation (may be inconsistent with KEGG dataset)

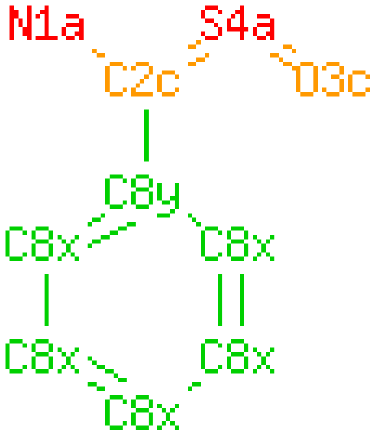


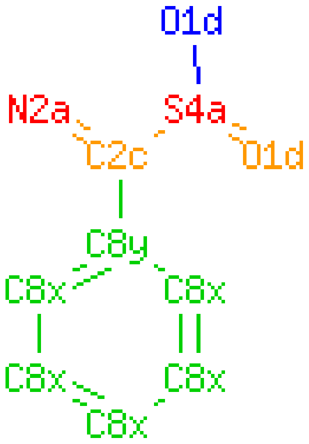

# RC03274_C20845_C20844
**CORRECT: False**
**LABEL ERROR: {('C2c', 'C2c'): {'overcount': 1}}**

Eric Su: 8

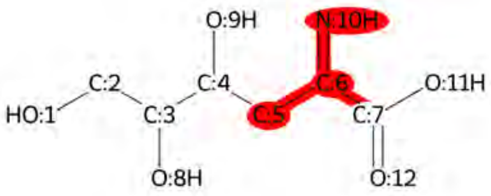


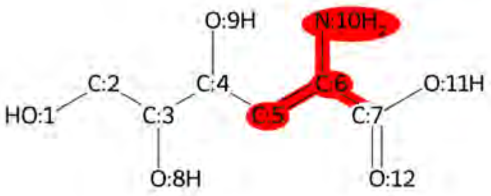


#### E-zyme 2 Computation (may be inconsistent with KEGG dataset)

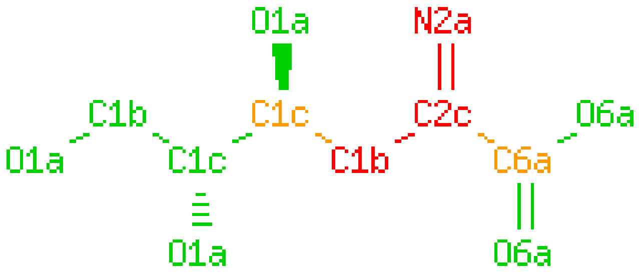


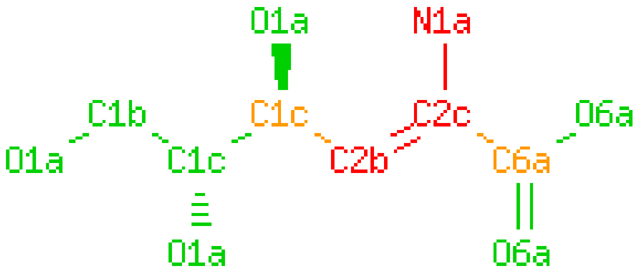

# RC03355_C20904_C02218
**CORRECT: False**
**LABEL ERROR: {('C2c', 'C2c'): {'overcount': 1}}**

Eric Su: 8

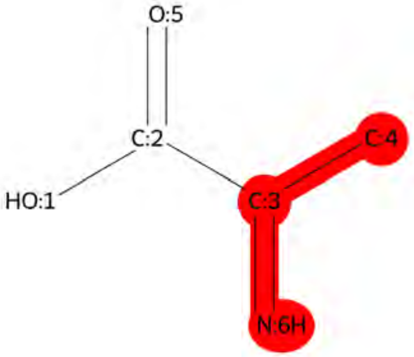


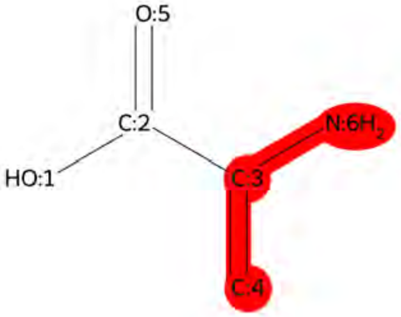


#### E-zyme 2 Computation (may be inconsistent with KEGG dataset)

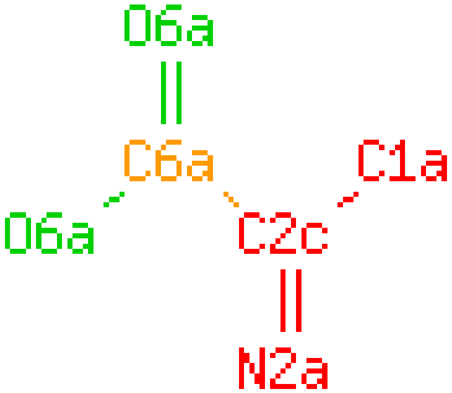


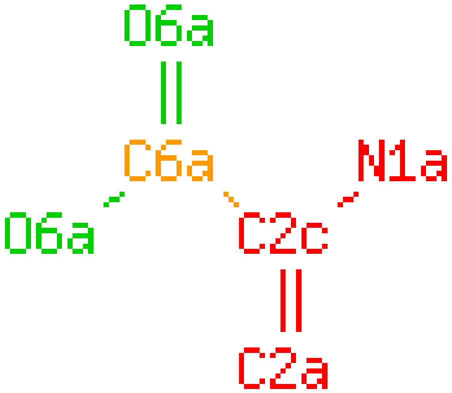

# RC03356_C20905_C17234
**CORRECT: False**
**LABEL ERROR: {('C2c', 'C2c'): {'overcount': 1}}**

Eric Su: 8

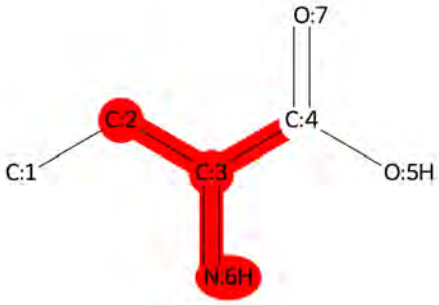


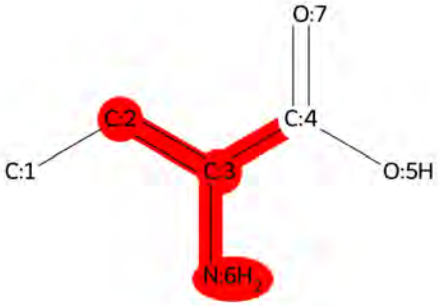


#### E-zyme 2 Computation (may be inconsistent with KEGG dataset)

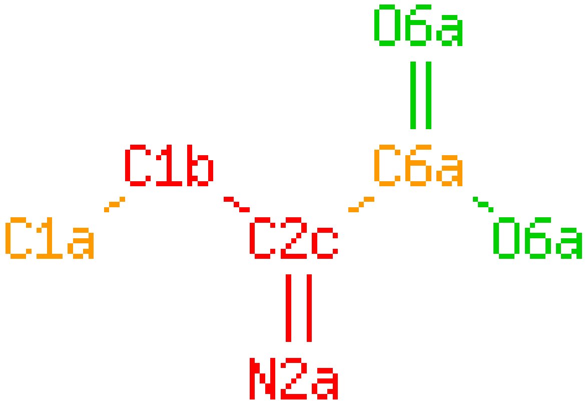


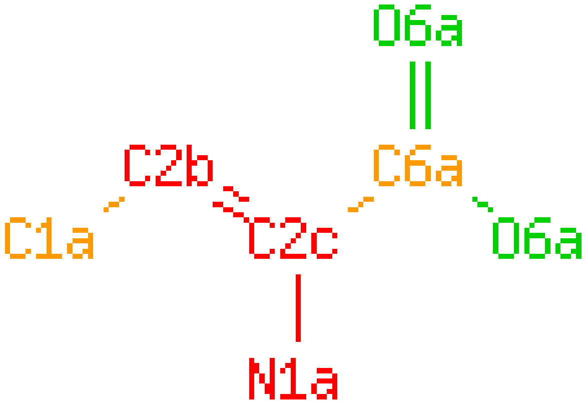

# C2c-C2y

# RC01832_C00448_C16143
**CORRECT: False**
**LABEL ERROR: {('C2b', 'C2x'): {'overcount': 1}, ('C2c', 'C2y'): {'overcount': 1}}**

Eric Su: 5

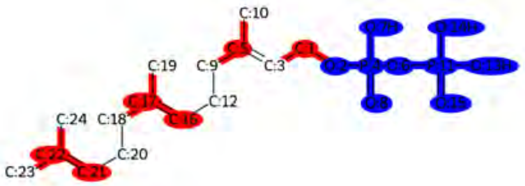


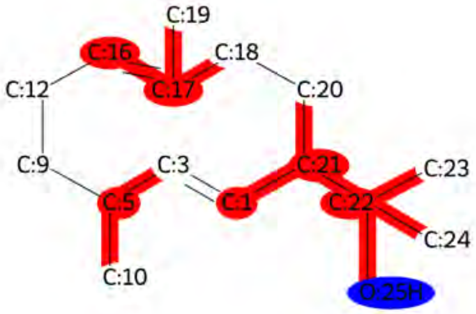


#### E-zyme 2 Computation (may be inconsistent with KEGG dataset)

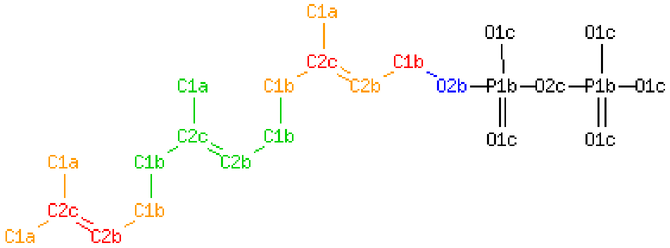


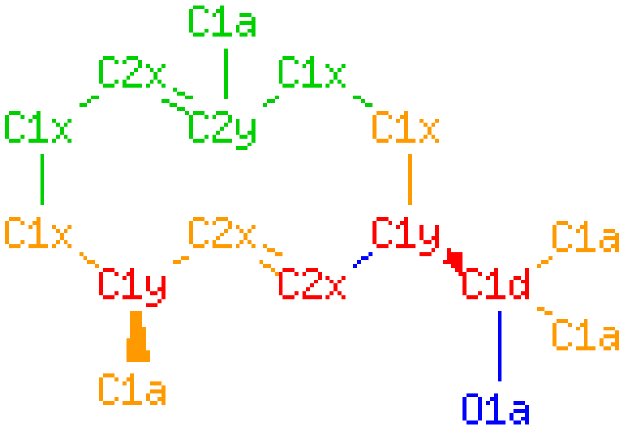

# RC02357_C17758_C08538

**CORRECT: False**

**LABEL ERROR: {('C2c', 'C2y'): {'overcount': 1}, ('C2b', 'C2b'): {'overcount': 1}, ('C2b', 'C2x'): {'overcount': 1}}**

Eric Su: 5

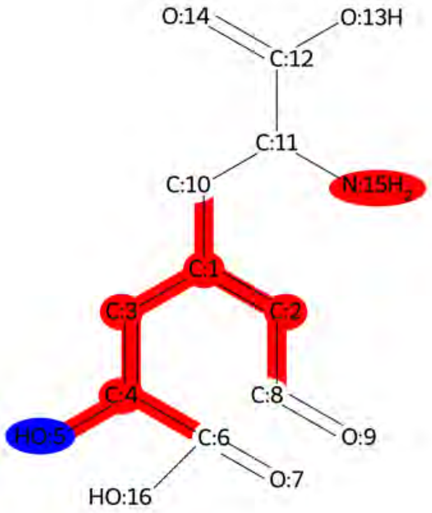


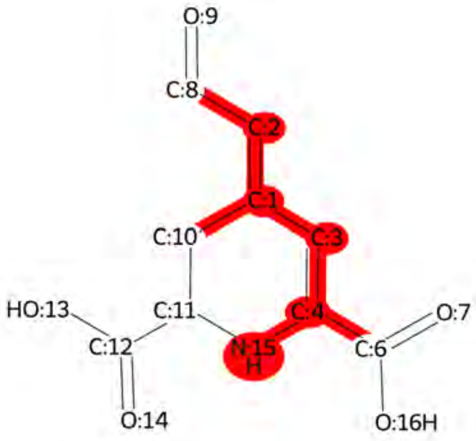


#### E-zyme 2 Computation (may be inconsistent with KEGG dataset)

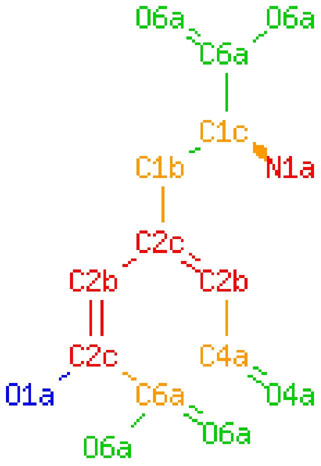


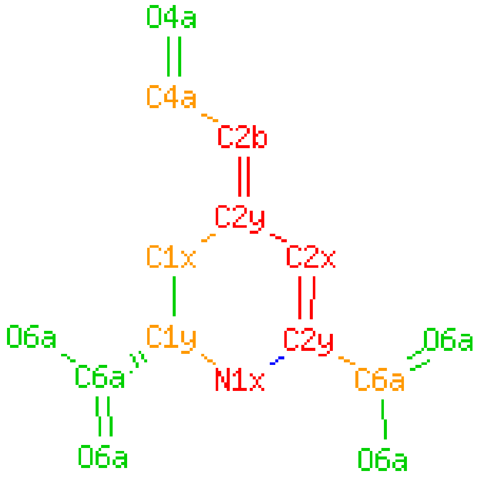

# RC02887_C05375_C04484
CORRECT: False
LABEL ERROR: {('C2b', 'C2x'): {'undercount': 1}, ('C2c', 'C2y'): {'undercount': 1}}

Eric Su: 6

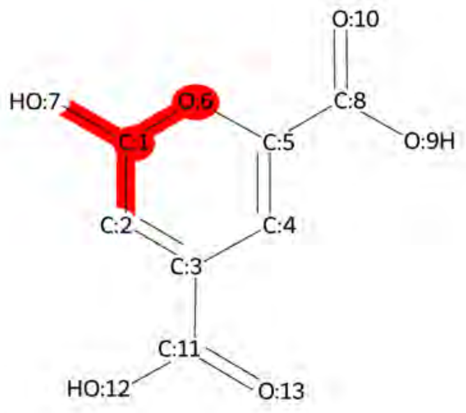


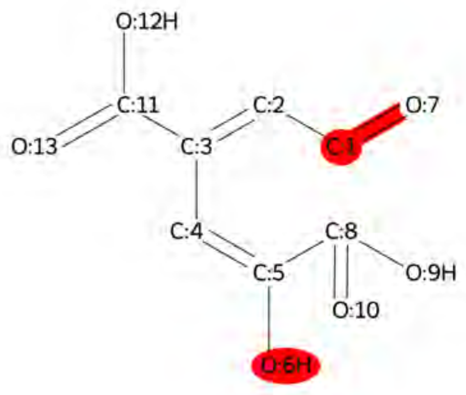


#### E-zyme 2 Computation (may be inconsistent with KEGG dataset)

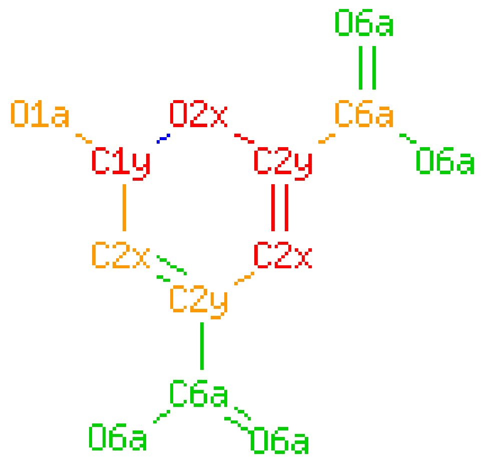


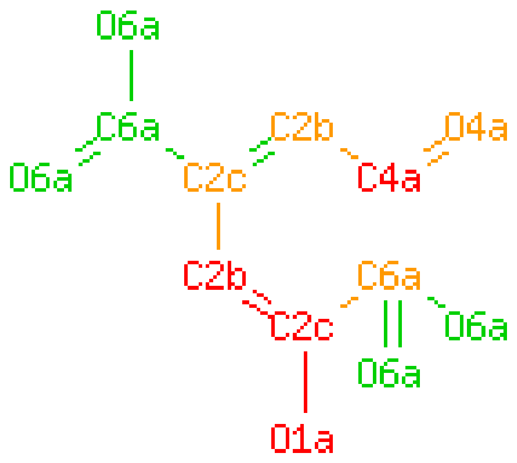

# RC02586_C00353_C09140
**CORRECT: False**
**LABEL ERROR: {('C2c', 'C2y'): {'overcount': 1}, ('C2b', 'C2x'): {'overcount': 1}}**

Eric Su: ? unknown

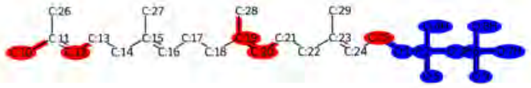


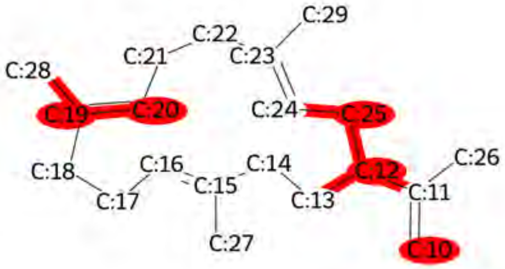


#### E-zyme 2 Computation (may be inconsistent with KEGG dataset)

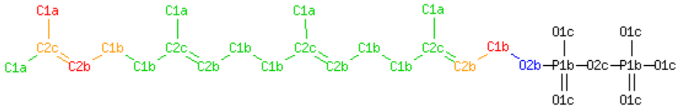


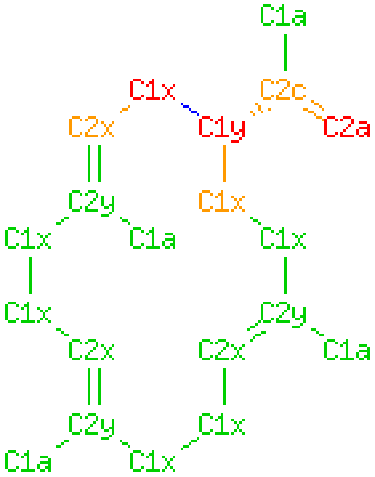

# C2c-C5a

# RC01164_C06035_C04484
**CORRECT: False**
**LABEL ERROR: {('C2c', 'C5a'): {'overcount': 1}}**

Eric Su: 10

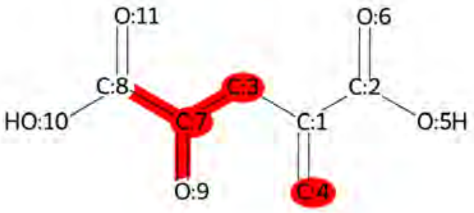


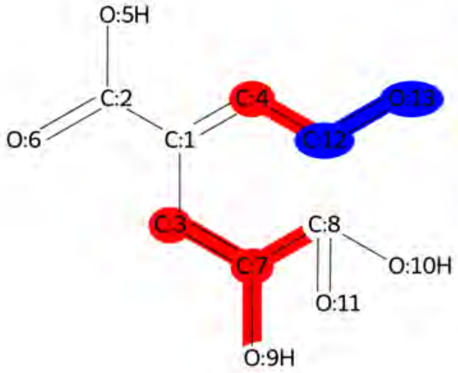


#### E-zyme 2 Computation (may be inconsistent with KEGG dataset)

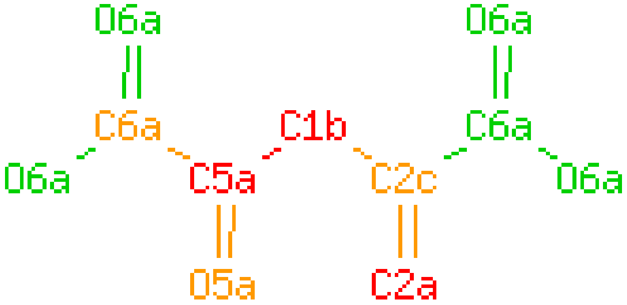


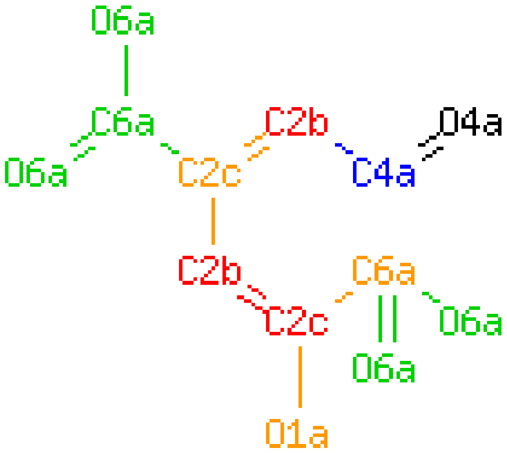

# RC01319_C06761_C06760
**CORRECT: False**
**LABEL ERROR: {('C2c', 'C5a'): {'overcount': 1}}**

Eric Su: 10

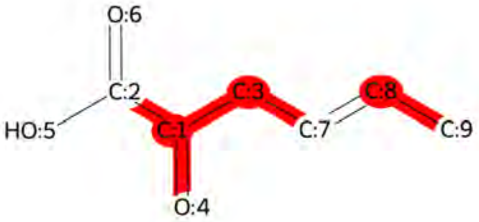


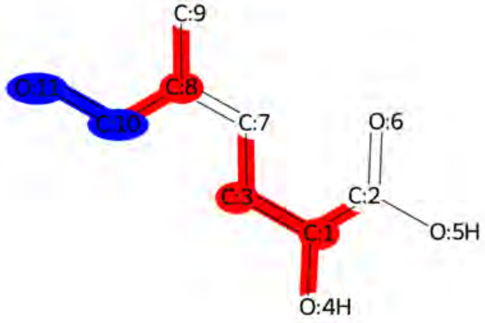


#### E-zyme 2 Computation (may be inconsistent with KEGG dataset)

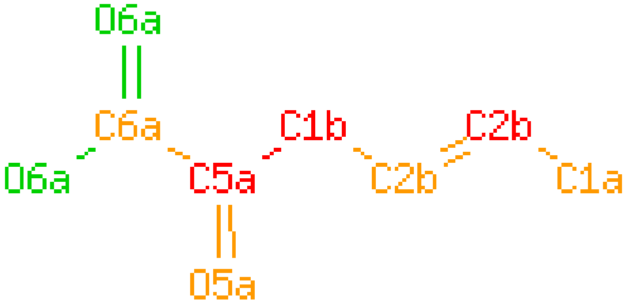


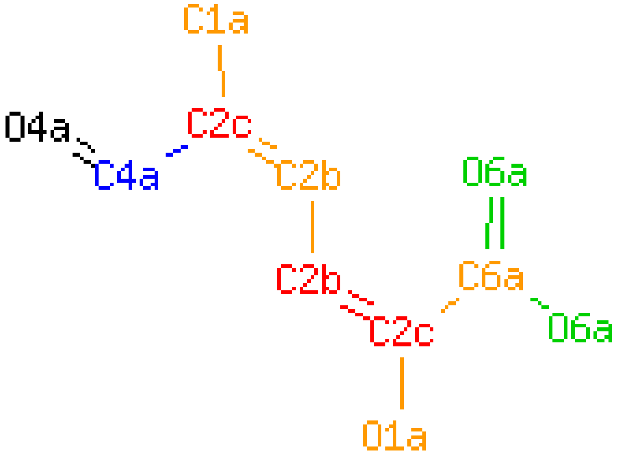

# RC01411_C00022_C07718
**CORRECT: False**
**LABEL ERROR: {('C2c', 'C5a'): {'overcount': 1}}**

Eric Su: 10

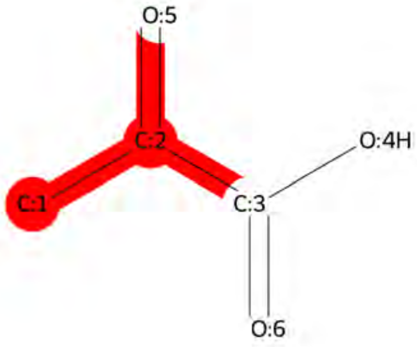


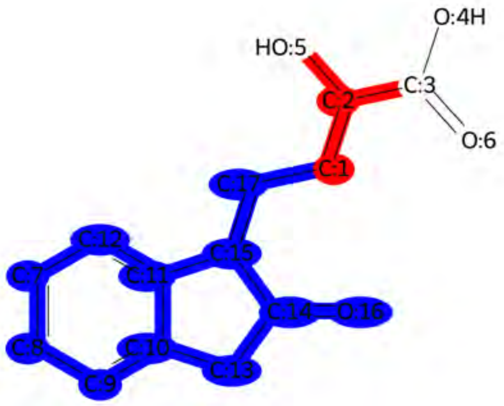


#### E-zyme 2 Computation (may be inconsistent with KEGG dataset)

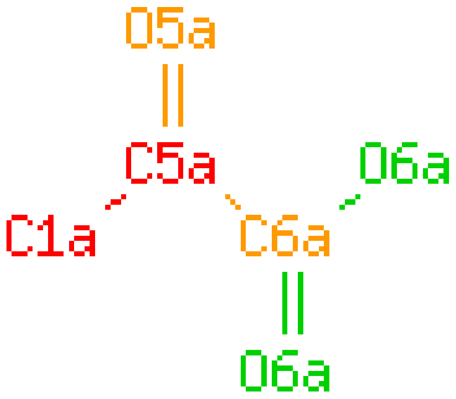


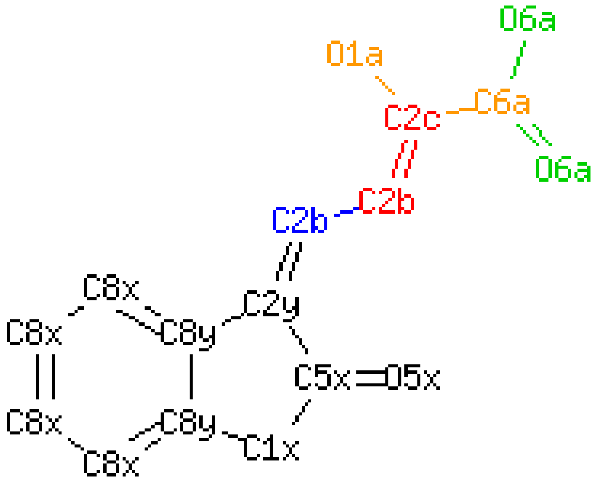

# RC01411_C00022_C07725
**CORRECT: False**
**LABEL ERROR: {('C2c', 'C5a'): {'overcount': 1}}**

Eric Su: 10

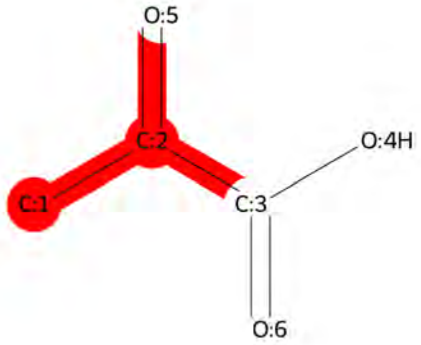


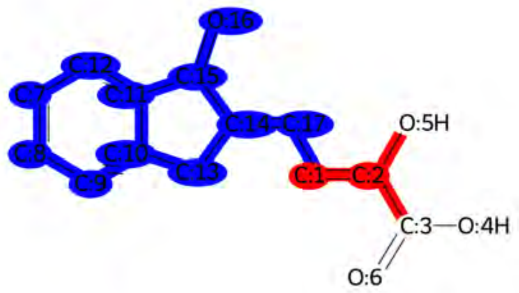


#### E-zyme 2 Computation (may be inconsistent with KEGG dataset)

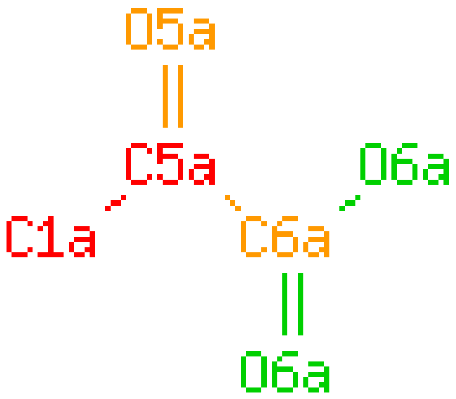


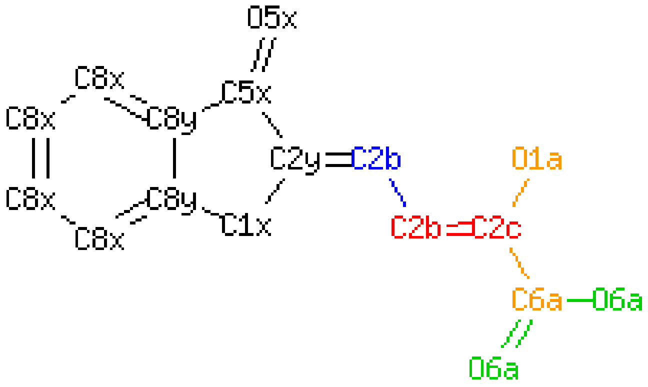

# C2c-C8y

# RC01100_C04640_C03373
**CORRECT: False**
**LABEL ERROR: {('C2c', 'C8y'): {'overcount': 1}}**

Eric Su: algorithm condition 2.2.2 not met

more specifically, the carbon atom is in a ring in at least one of the molecules (reactant or product). however, all of its neighbors are not carbons, and its atom type changes, and not all of its neighbors are not in a cyclic configuration. because of this, the looser bonding set change standard (4.3) is not applied. instead, the stricter bonding environment change standard (4.4) is applied, and due to the single/double flips, the atom is identified as a reaction center.

was not able to find a better alternative (i.e., accuracy drops for all alternatives i tried).

this is true for all examples on this document.

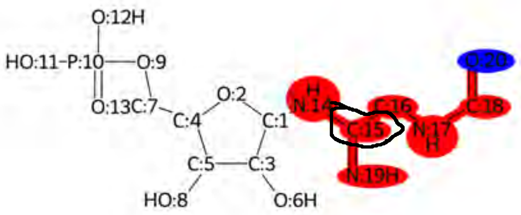


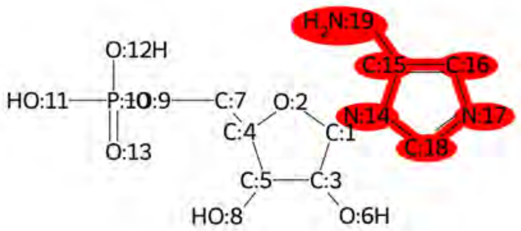


#### E-zyme 2 Computation (may be inconsistent with KEGG dataset)

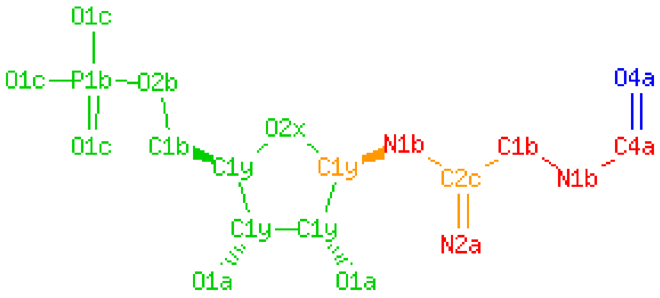


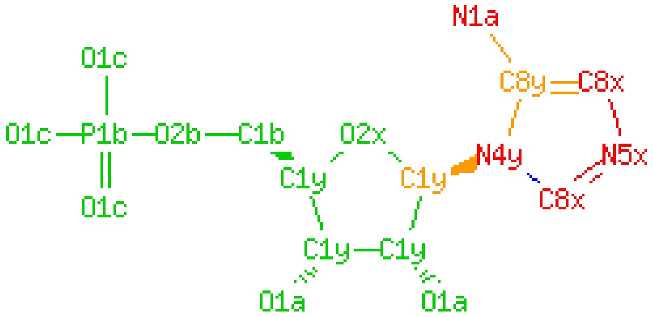

# RC01120_C04409_C03722
### CORRECT: False
### LABEL ERROR: {('C2c', 'C8y'): {'overcount': 1}}

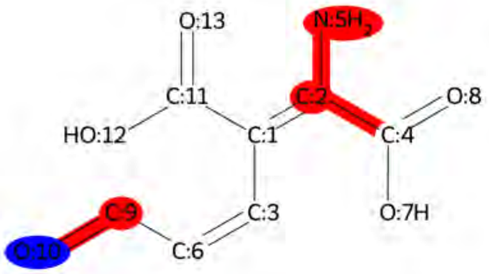



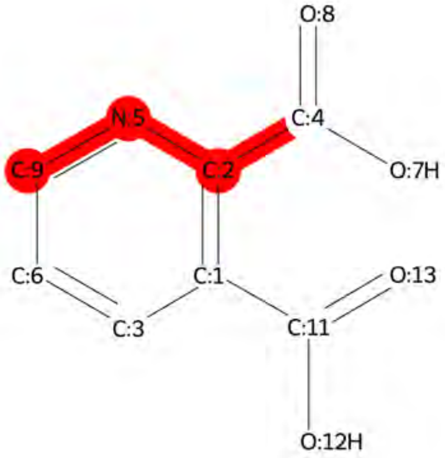



### E-zyme 2 Computation (may be inconsistent with KEGG dataset)

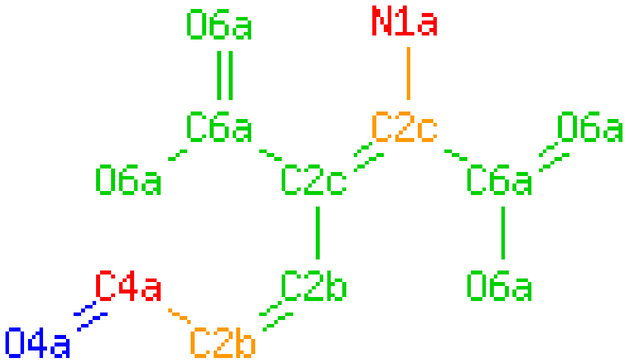



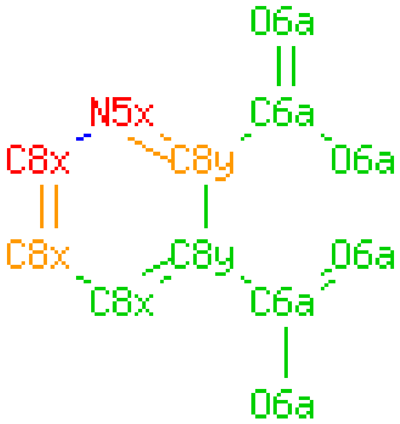

# RC01120_C03824_C10164
### CORRECT: False
### LABEL ERROR: {('C2c', 'C8y'): {'overcount': 1}}

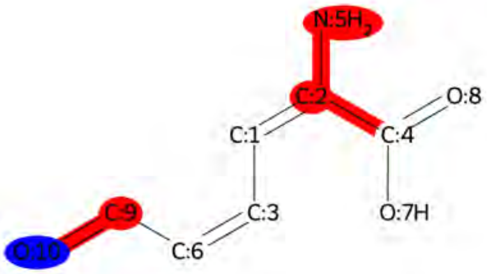


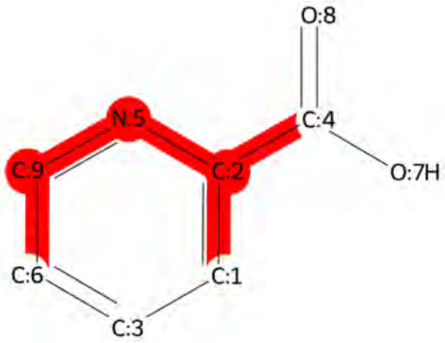


#### E-zyme 2 Computation (may be inconsistent with KEGG dataset)

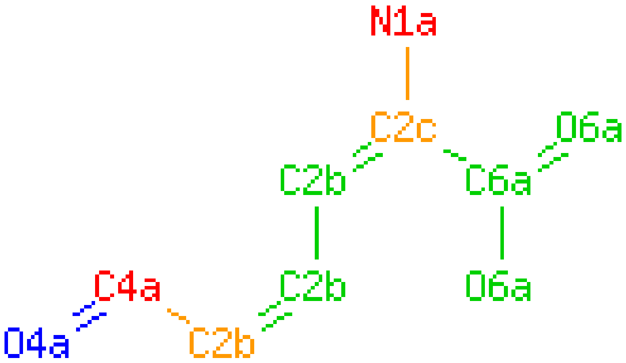


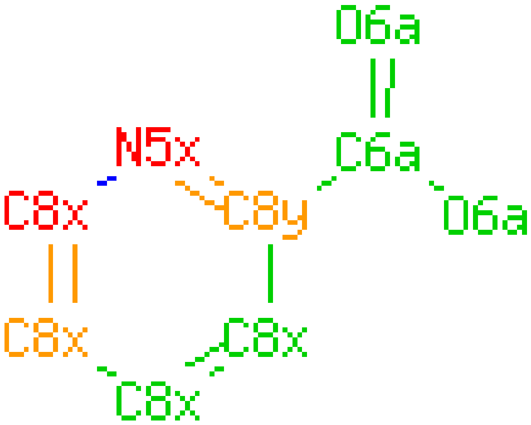

# RC03364_C21124_C21131
CORRECT: False
LABEL ERROR: {('C2c', 'C8y'): {'overcount': 1}}

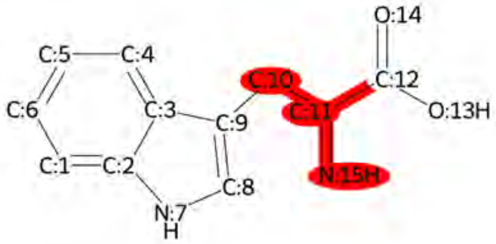


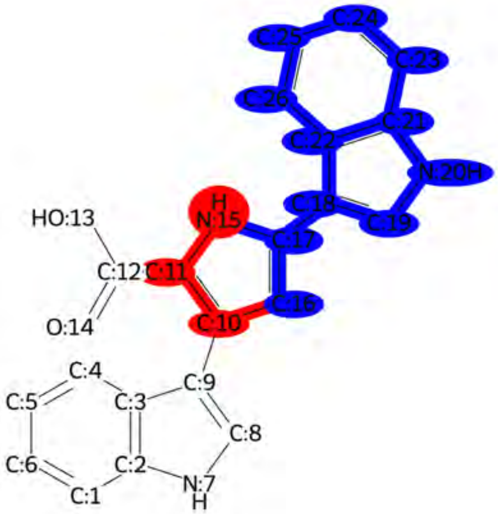


### E-zyme 2 Computation (may be inconsistent with KEGG dataset)

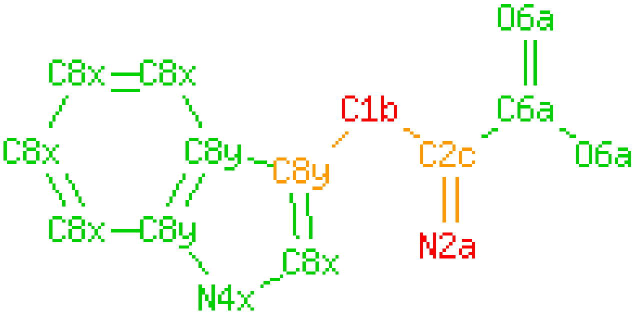


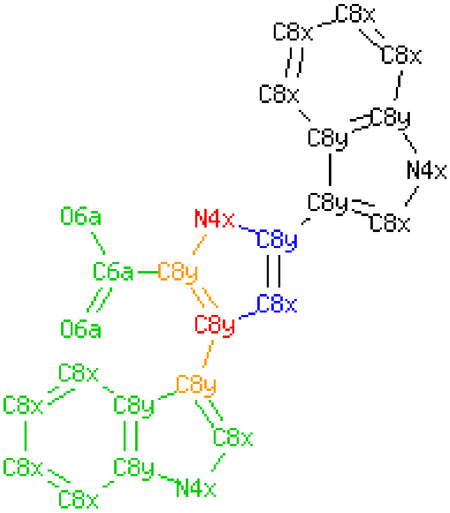

# RC02568_C21124_C21125
### CORRECT: False
### LABEL ERROR: {('C2c', 'C8y'): {'overcount': 1}}

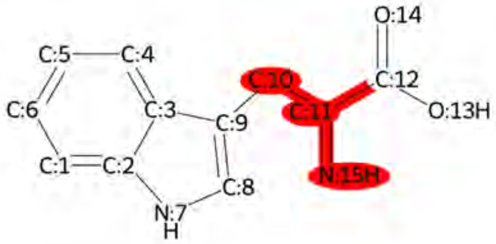


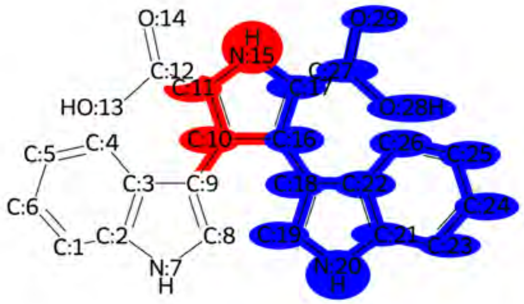


### E-zyme 2 Computation (may be inconsistent with KEGG dataset)

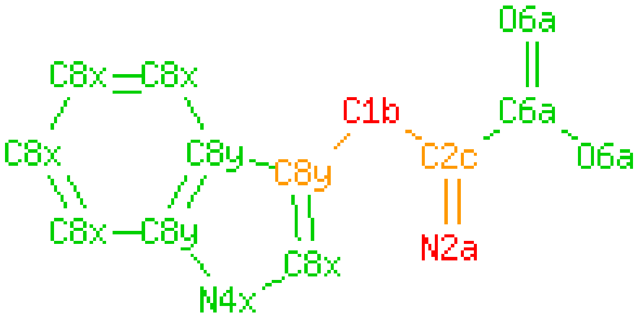


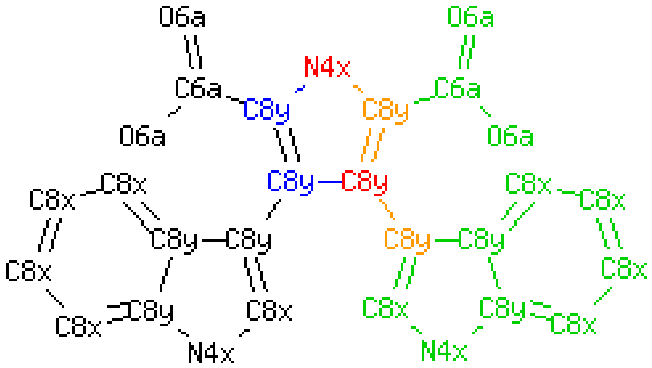

# RC02568_C19688_C19698
### CORRECT: False
### LABEL ERROR: {('C2c', 'C8y'): {'overcount': 1}}

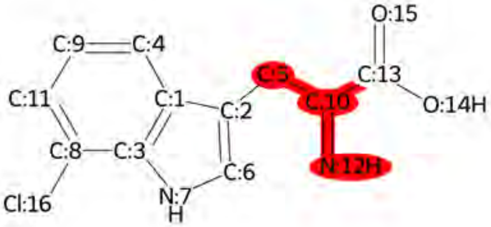


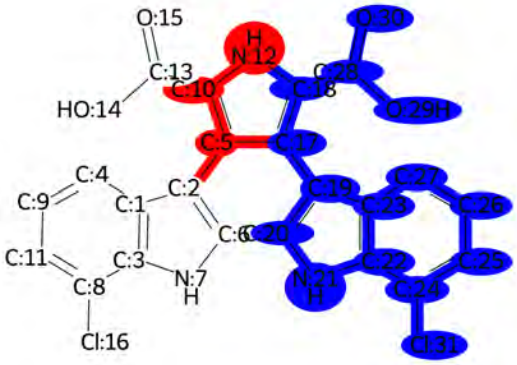


### E-zyme 2 Computation (may be inconsistent with KEGG dataset)

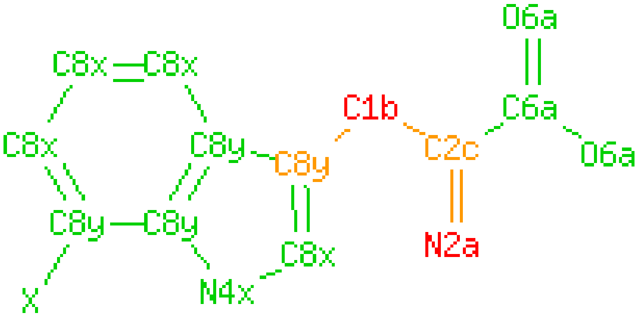


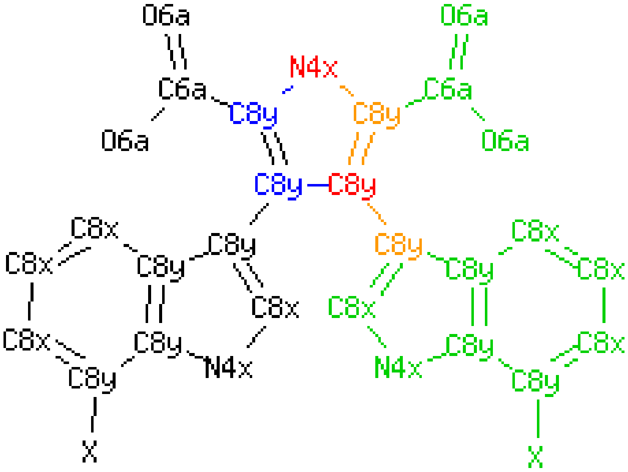

# C2y-C8y

# RC02320_C17500_C01987
**CORRECT: False**
**LABEL ERROR: {('C2y', 'C8y'): {'overcount': 1}}**

Eric Su: all are error type 10

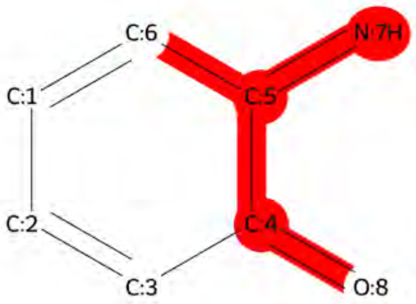


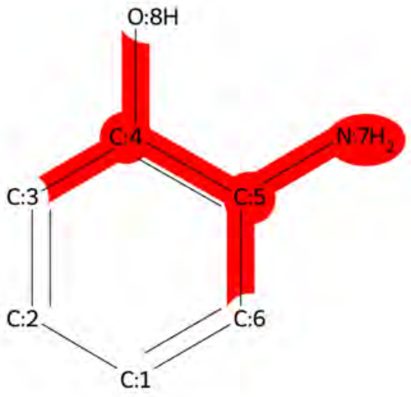


#### E-zyme 2 Computation (may be inconsistent with KEGG dataset)

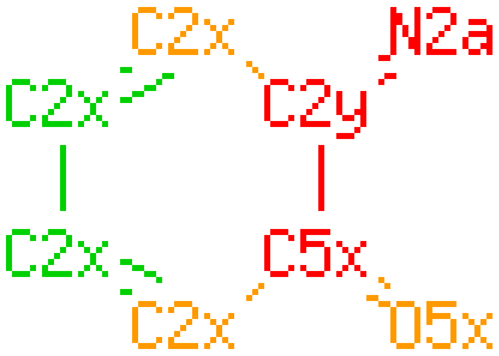


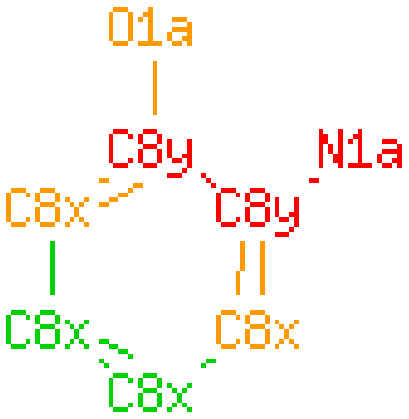

# RC02321_C17500_C02161
CORRECT: False
LABEL ERROR: {('C2y', 'C8y'): {'overcount': 1}}

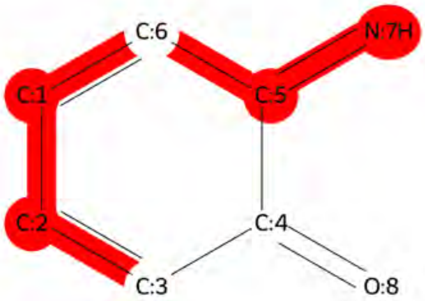


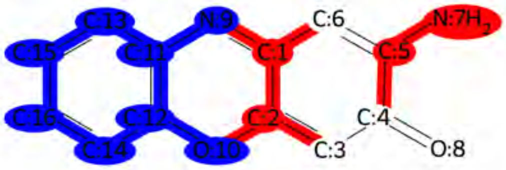


#### E-zyme 2 Computation (may be inconsistent with KEGG dataset)

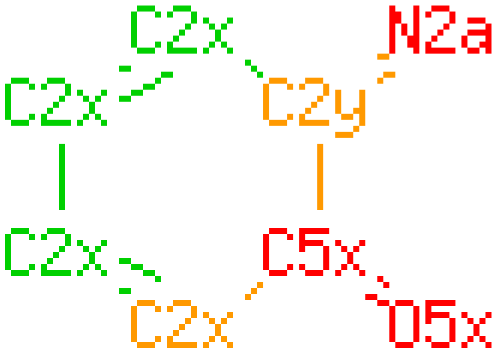


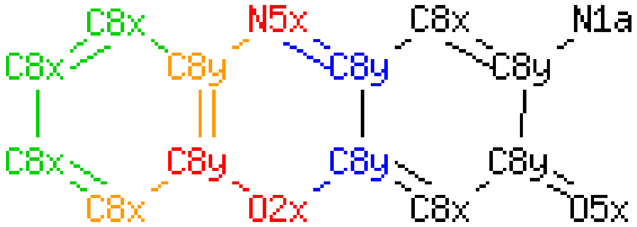

# RC02320_C04584_C00632
CORRECT: False
LABEL ERROR: {('C2y', 'C8y'): {'overcount': 1}}

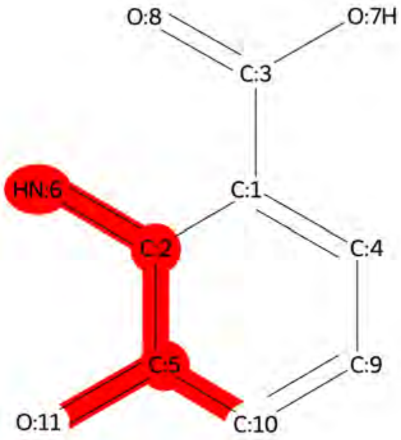


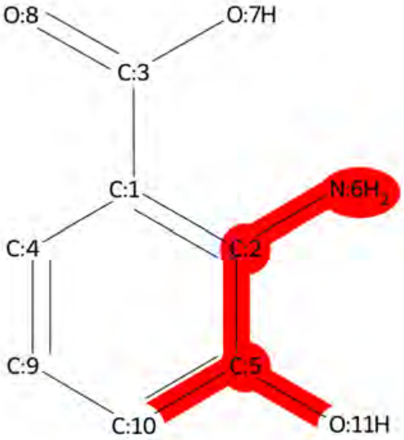


#### E-zyme 2 Computation (may be inconsistent with KEGG dataset)

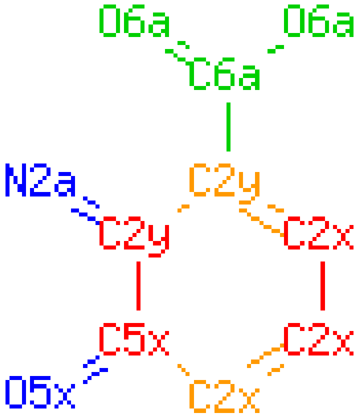


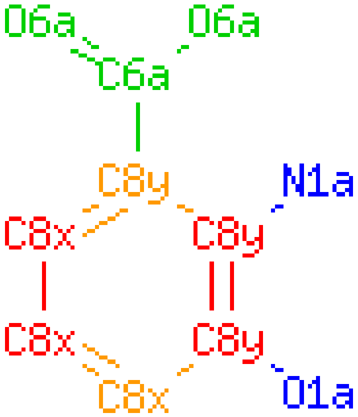

# RC02275_C16605_C16604
### CORRECT: False
### LABEL ERROR: {('C2y', 'C8y'): {'undercount': 1}}

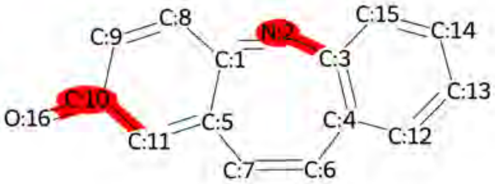


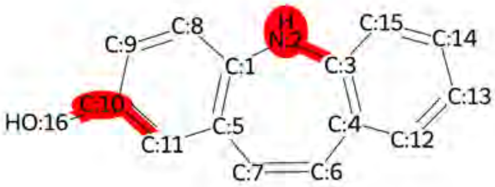


### E-zyme 2 Computation (may be inconsistent with KEGG dataset)

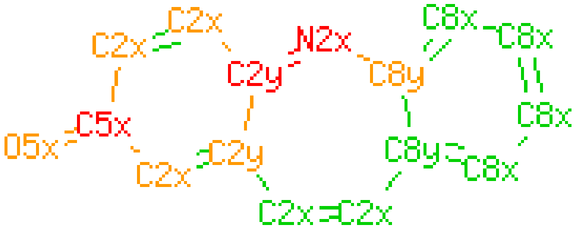


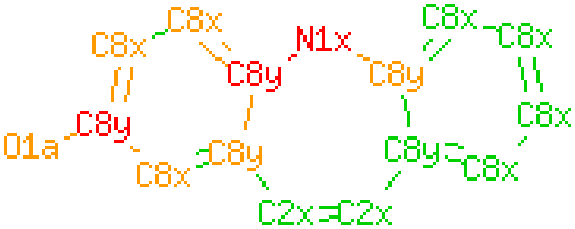

# RC03123_C17500_C02161
### CORRECT: False
### LABEL ERROR: {('C2y', 'C8y'): {'overcount': 1}}

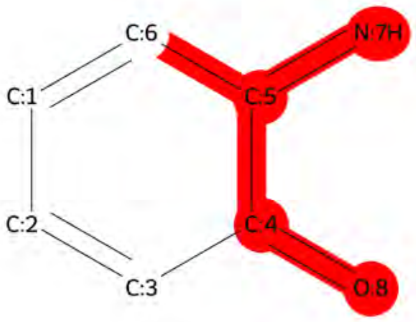


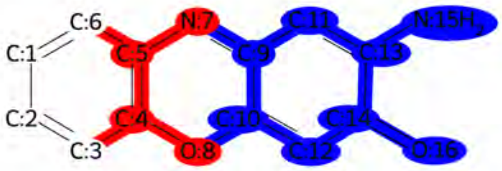


### E-zyme 2 Computation (may be inconsistent with KEGG dataset)

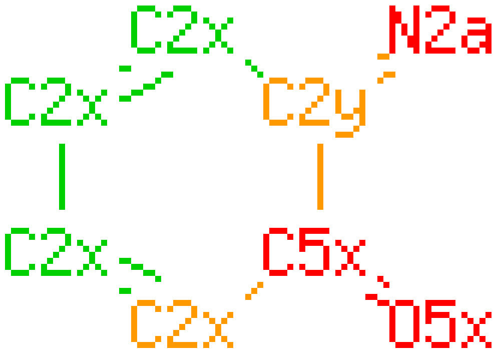


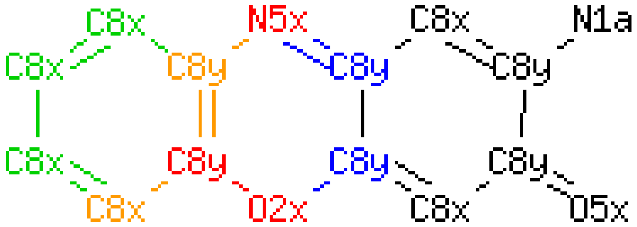

# RC03532_C21971_C04732
### CORRECT: False
### LABEL ERROR: {('C2y', 'C8y'): {'overcount': 1}}

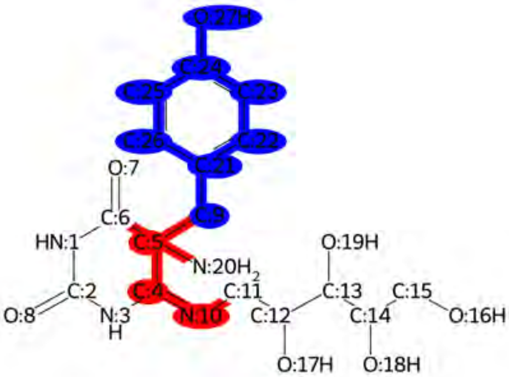



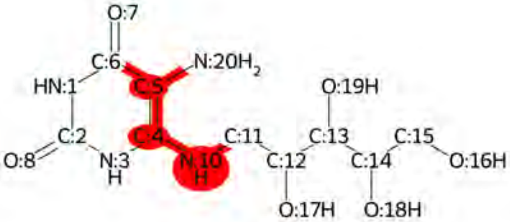



### E-zyme 2 Computation (may be inconsistent with KEGG dataset)

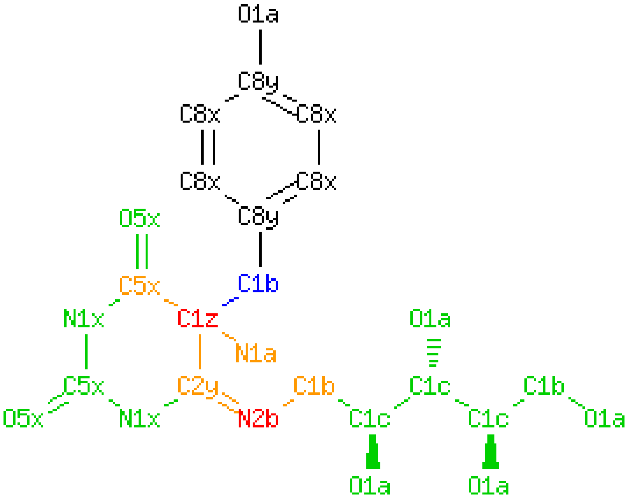



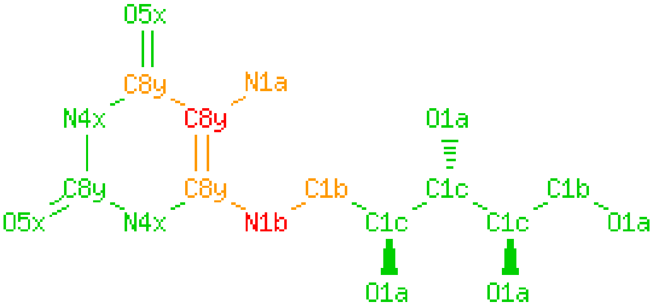

# RC03533_C21971_C19154
### CORRECT: False
### LABEL ERROR: {('C2y', 'C8y'): {'overcount': 1}}

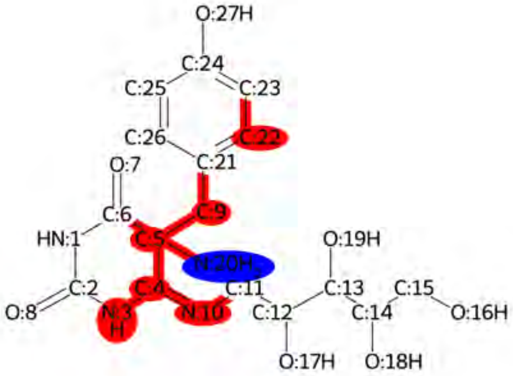


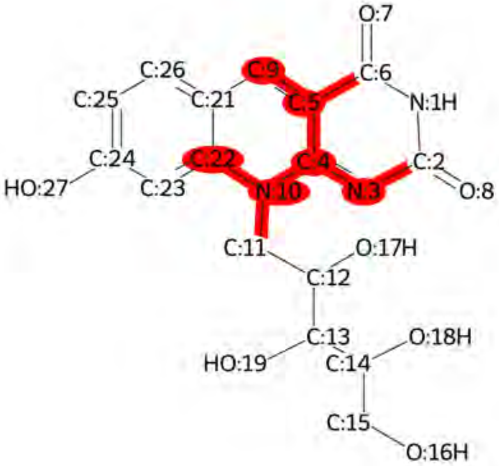


### E-zyme 2 Computation (may be inconsistent with KEGG dataset)

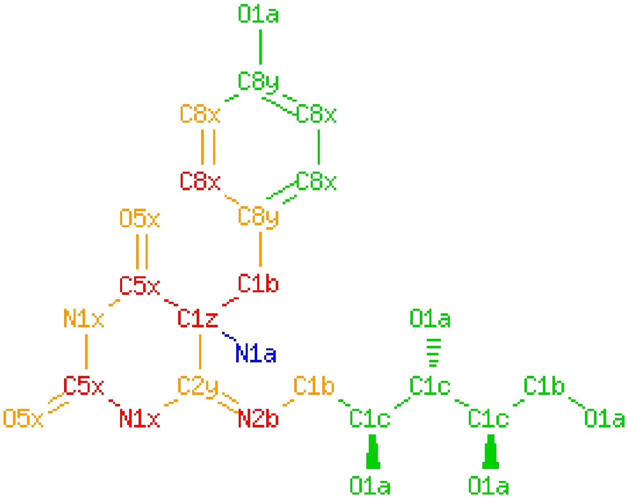


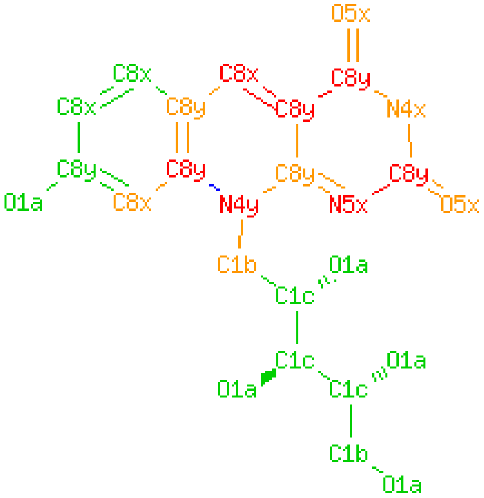

# RC02551_C11821_C00366
**CORRECT: False**
**LABEL ERROR: {('N2x', 'N4x'): {'overcount': 1}, ('C2y', 'C8y'): {'overcount': 1}}**

Eric Su: C8 - 10
N7 - 11

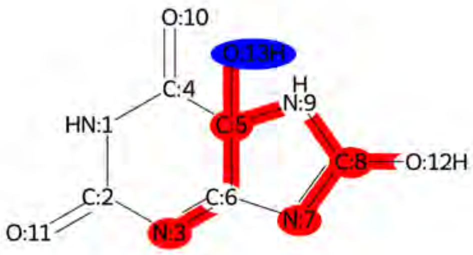


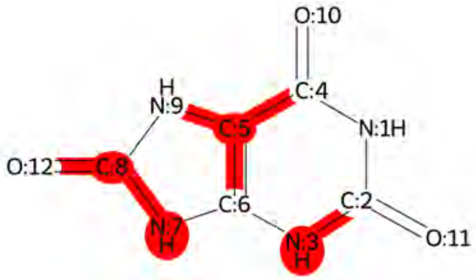


#### E-zyme 2 Computation (may be inconsistent with KEGG dataset)

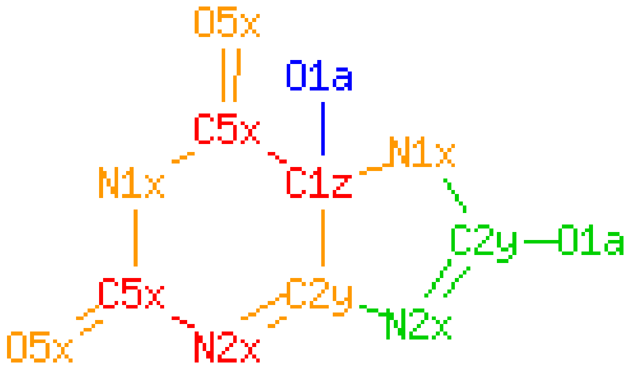


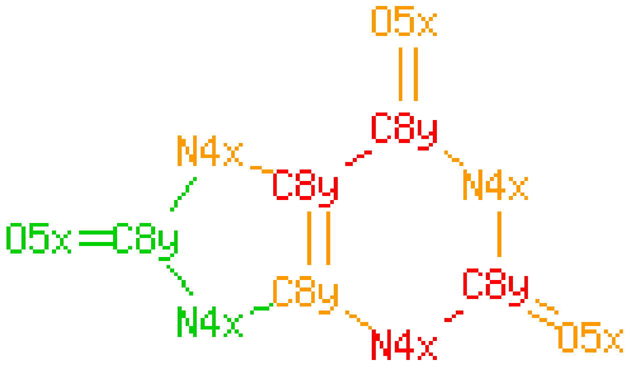

# C8y-C8y

# RC02288_C16716_C16721
**CORRECT: False**
**LABEL ERROR: {('C8y', 'C8y'): {'undercount': 1}, ('N4x', 'N5x'): {'undercount': 1}}**

Eric Su: 9

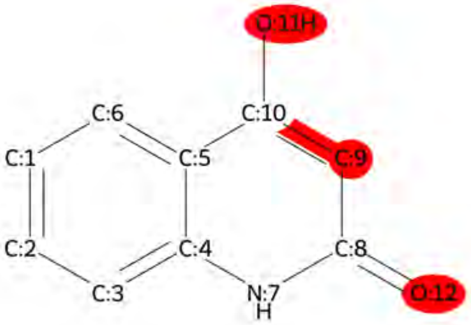


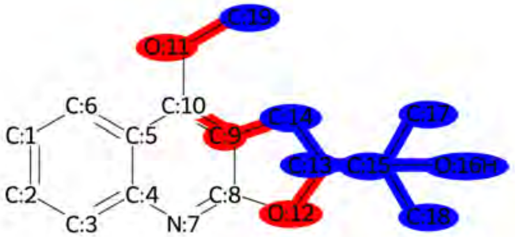


#### E-zyme 2 Computation (may be inconsistent with KEGG dataset)

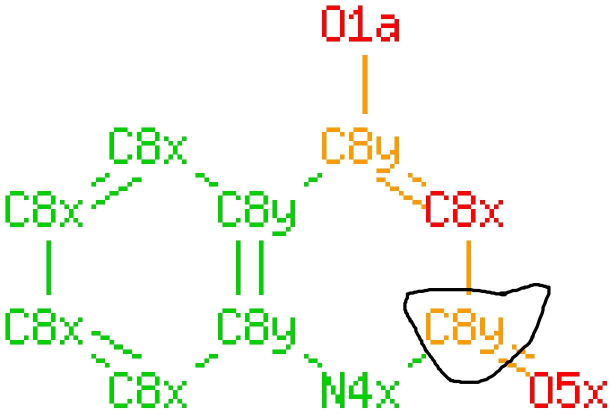


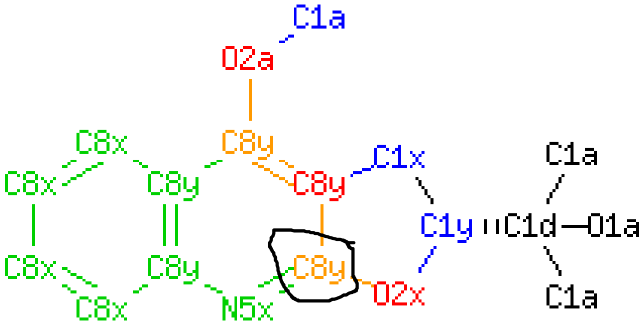

# RC02318_C00090_C03861
**CORRECT: False**
**LABEL ERROR: {('C8y', 'C8y'): {'undercount': 2}}**

Eric Su: 9, possible 3

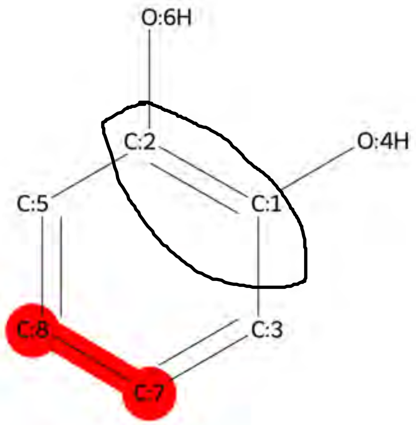


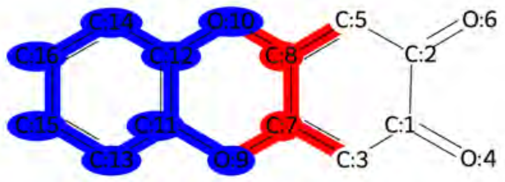


#### E-zyme 2 Computation (may be inconsistent with KEGG dataset)

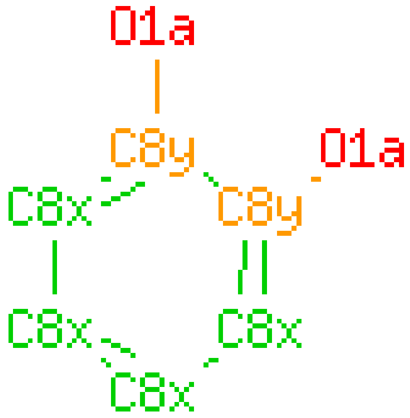


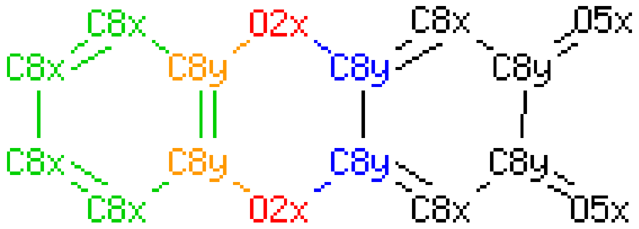

# RC02319_C01987_C02161
**CORRECT: False**
**LABEL ERROR: {('C8y', 'C8y'): {'undercount': 1}}**

Eric Su: 9

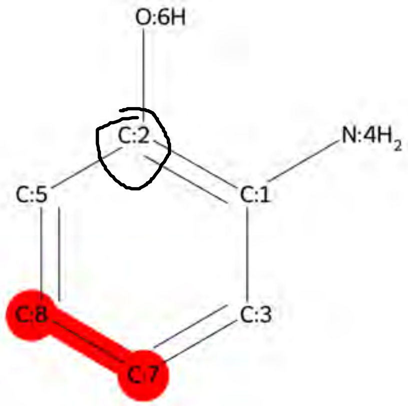


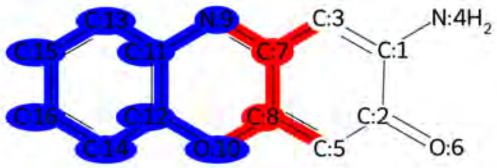


#### E-zyme 2 Computation (may be inconsistent with KEGG dataset)

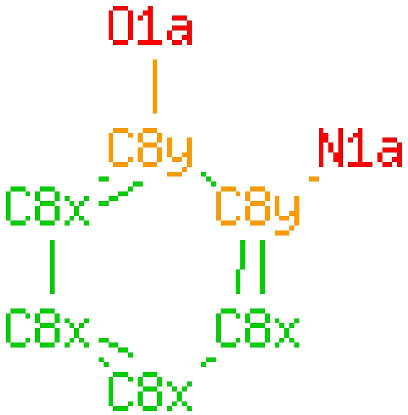


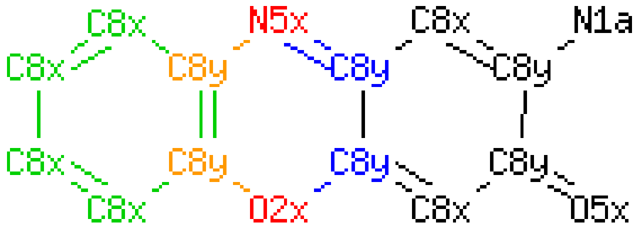

# RC02141_C00632_C05640
**CORRECT: False**
**LABEL ERROR: {('C8y', 'C8y'): {'undercount': 1}}**

Eric Su: 9

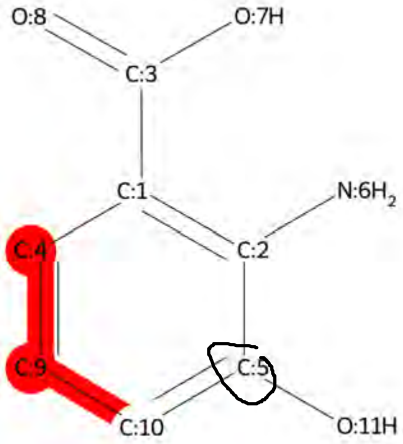


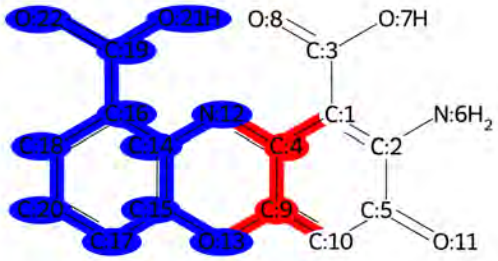


#### E-zyme 2 Computation (may be inconsistent with KEGG dataset)

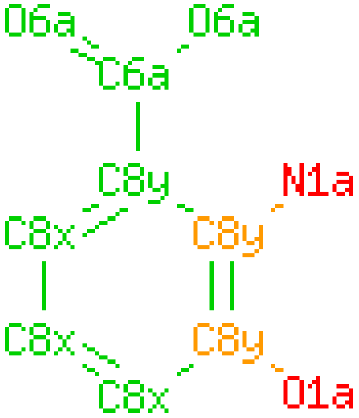


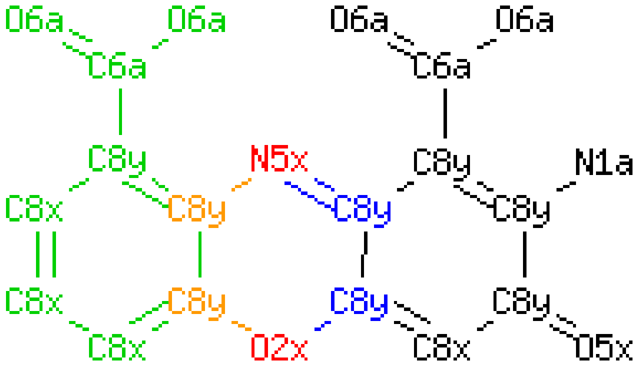

# RC02207_C04646_C16618
### CORRECT: False
### LABEL ERROR: {('C8y', 'C8y'): {'undercount': 1}}

Eric Su: 9

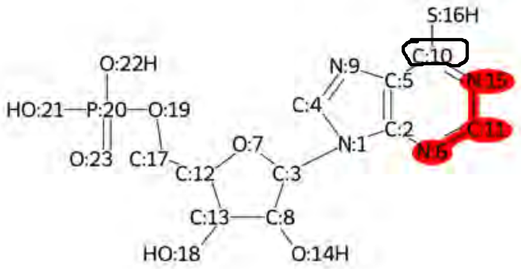


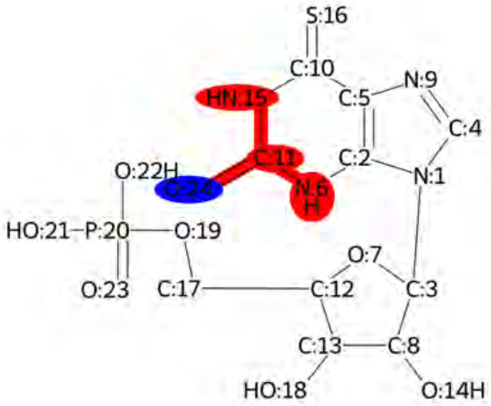


#### E-zyme 2 Computation (may be inconsistent with KEGG dataset)

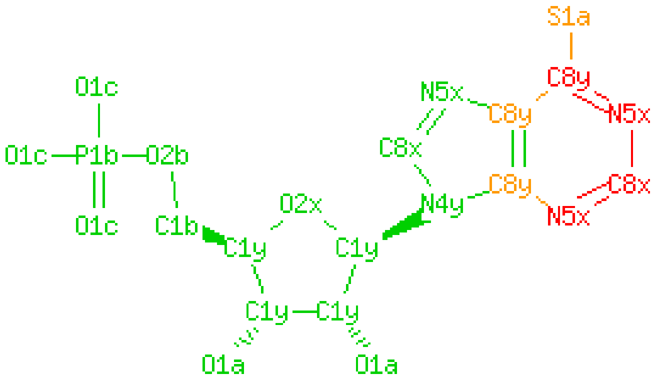


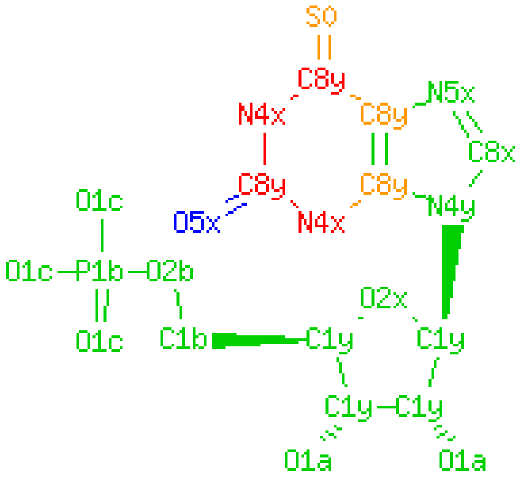

# RC03120_C10200_C10208
**CORRECT: False**
**LABEL ERROR: {('C8y', 'C8y'): {'undercount': 1}}**

Eric Su: 9

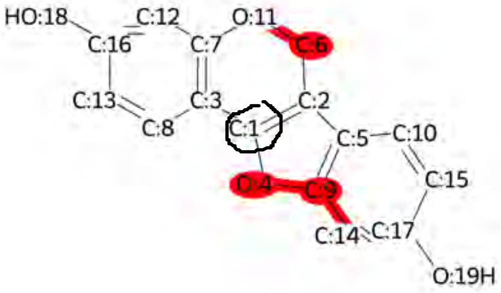


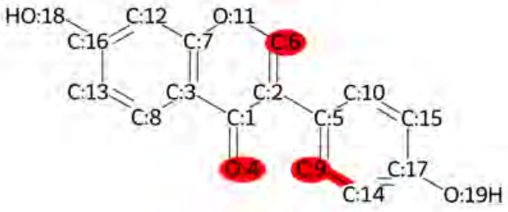


#### E-zyme 2 Computation (may be inconsistent with KEGG dataset)

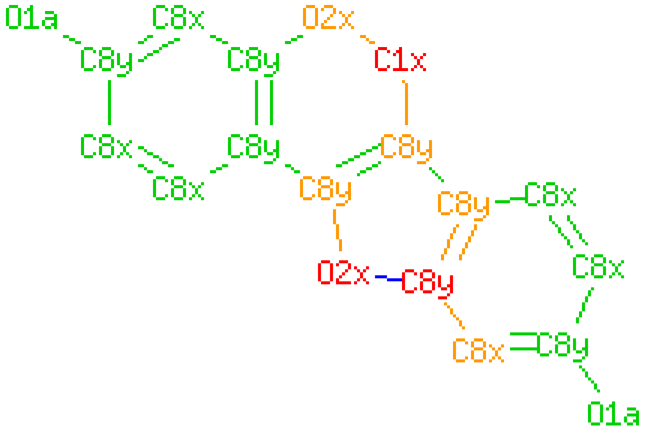


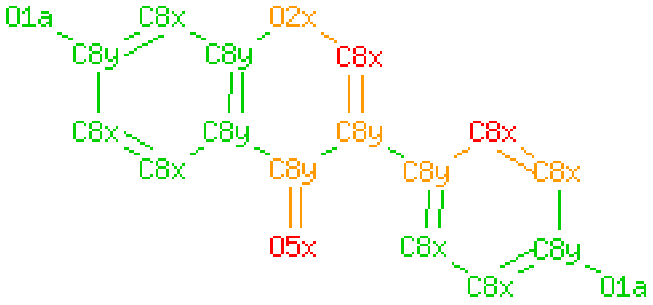

# RC03117_C02555_C00982
**CORRECT: False**
**LABEL ERROR: {('C8y', 'C8y'): {'undercount': 1}, ('N4x', 'N5x'): {'undercount': 1}}**

Eric Su: 9

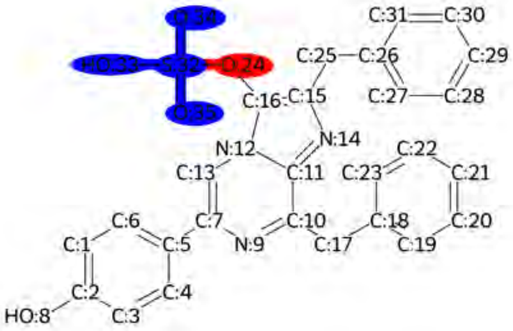


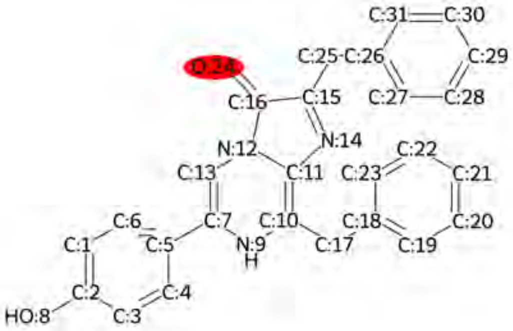


#### E-zyme 2 Computation (may be inconsistent with KEGG dataset)

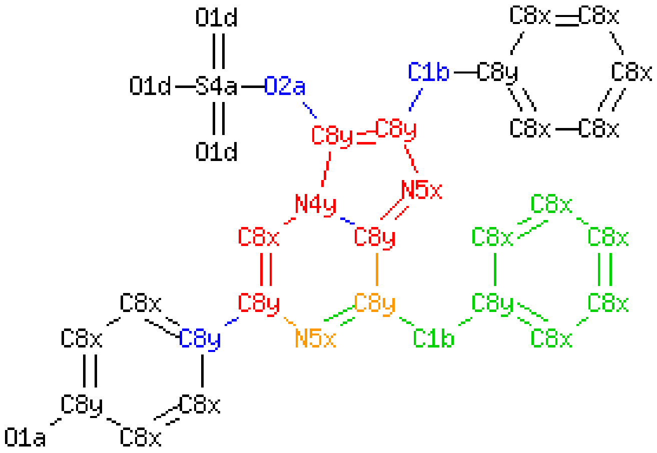


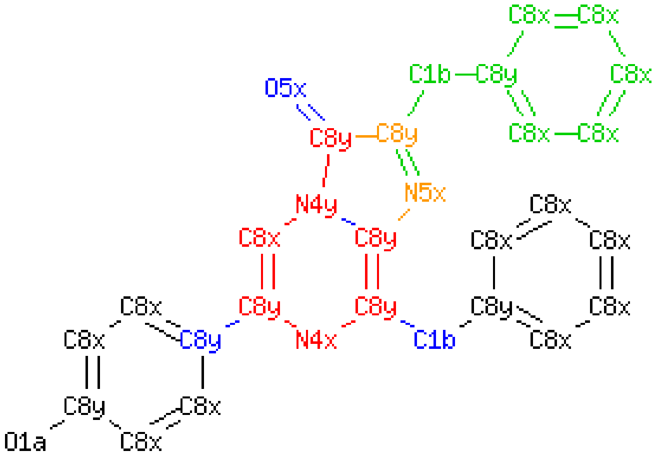

# RC03122_C11475_C04250
### CORRECT: False
### LABEL ERROR: {('C8y', 'C8y'): {'undercount': 1}, ('N4x', 'N5x'): {'undercount': 1}}

Eric Su: 9

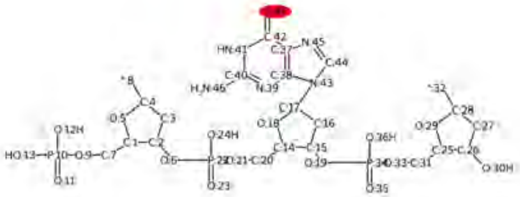


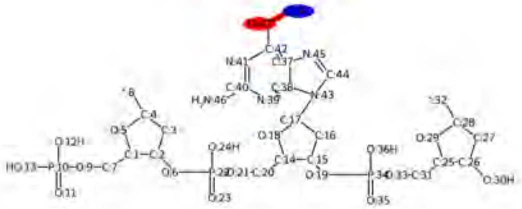


#### E-zyme 2 Computation (may be inconsistent with KEGG dataset)

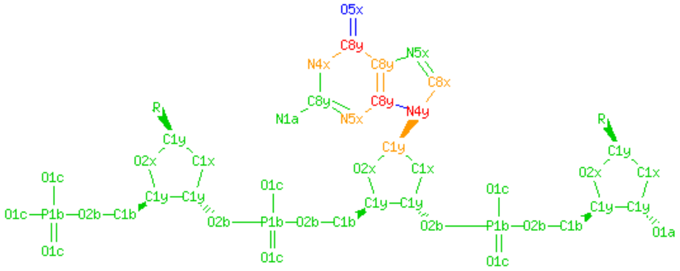


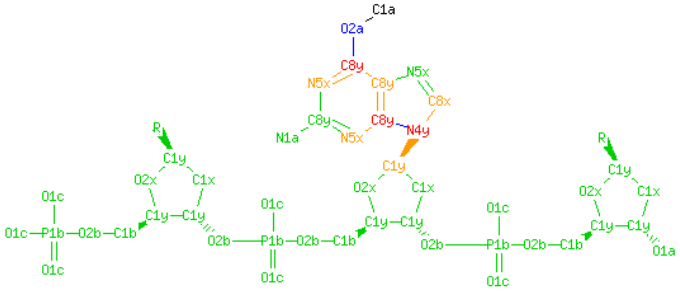

# RC02688_C03476_C01969
**CORRECT: False**
**LABEL ERROR: {('C8y', 'C8y'): {'undercount': 1}}**

Eric Su: 9

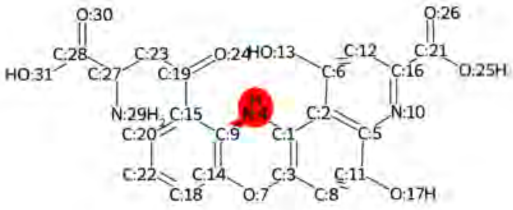


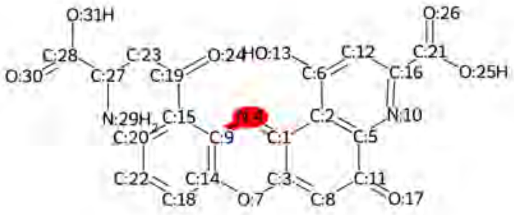


#### E-zyme 2 Computation (may be inconsistent with KEGG dataset)

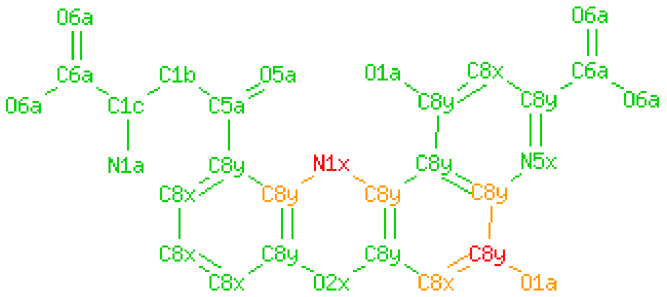


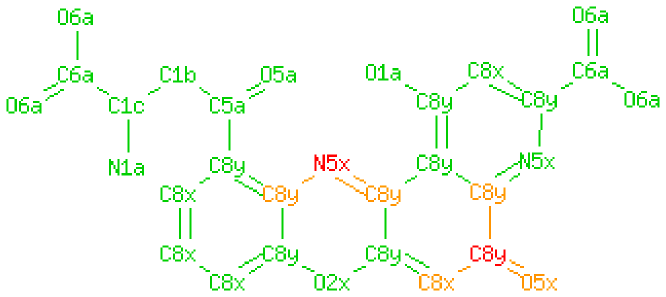

# N2b-N2b

# RC03482_C02937_C21620
### CORRECT: False
### LABEL ERROR: {('N2b', 'N2b'): {'undercount': 1}}

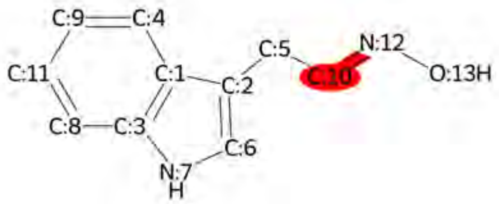


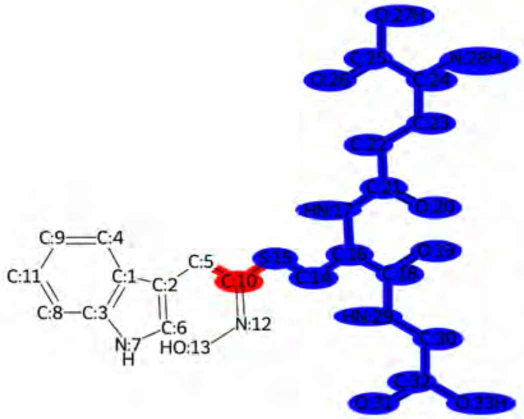


### E-zyme 2 Computation (may be inconsistent with KEGG dataset)

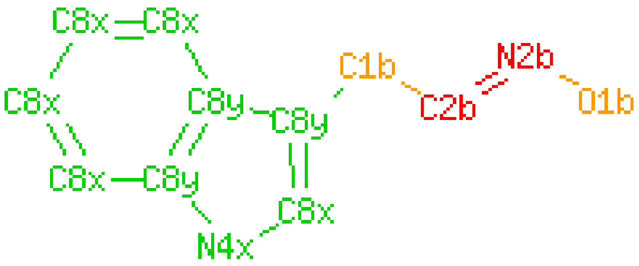


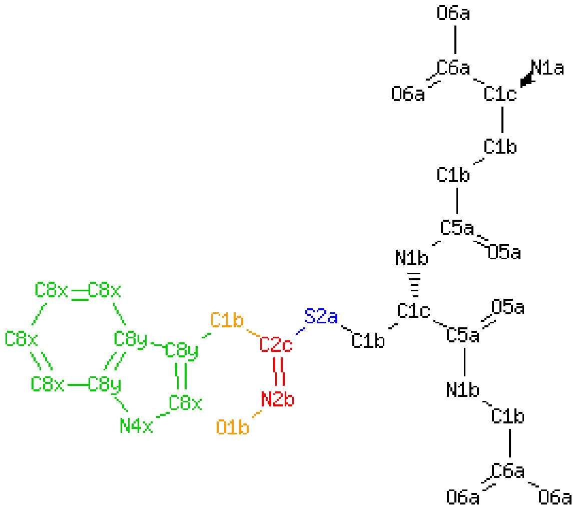

# RC03482_C21535_C21539
**CORRECT: False**
**LABEL ERROR: {('N2b', 'N2b'): {'undercount': 1}}**

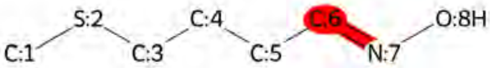


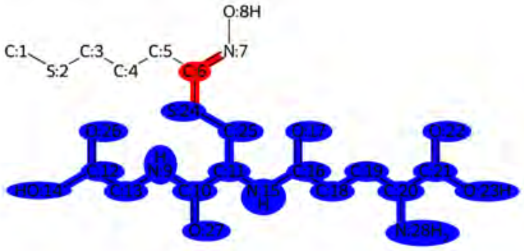


#### E-zyme 2 Computation (may be inconsistent with KEGG dataset)

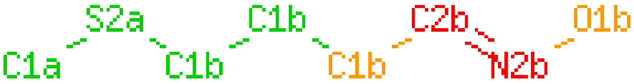


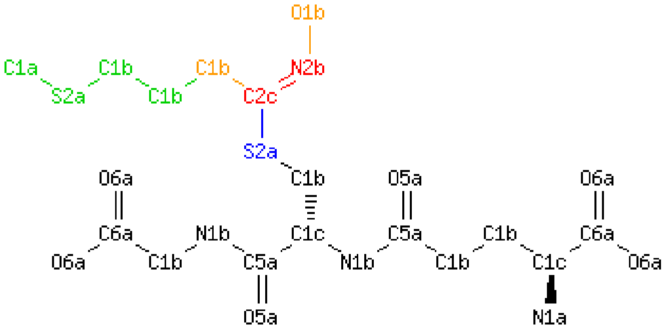

# N4x-N5x

# RC00857_C03717_C00982
**CORRECT: False**
**LABEL ERROR: {('N4x', 'N5x'): {'undercount': 1}}**

Eric Su: all errors, except the overcounts on page 7, are due to the following clause:
"Bonding changes for N4x-N5x atoms (nitrogens in rings) are ignored UNLESS it is bonded to another reaction center- this is checked after bonding changes for all other atoms are checked."
Without this clause, there are significant overcounts.

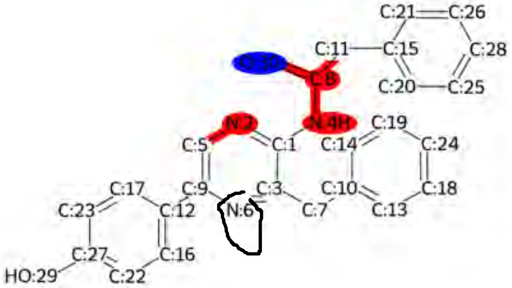


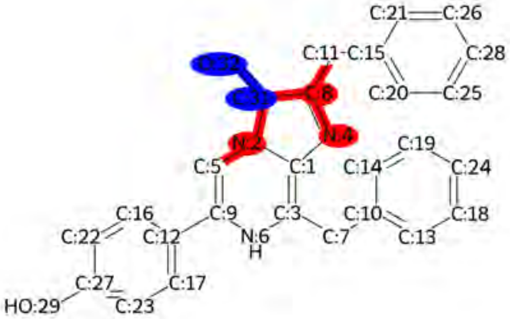


#### E-zyme 2 Computation (may be inconsistent with KEGG dataset)

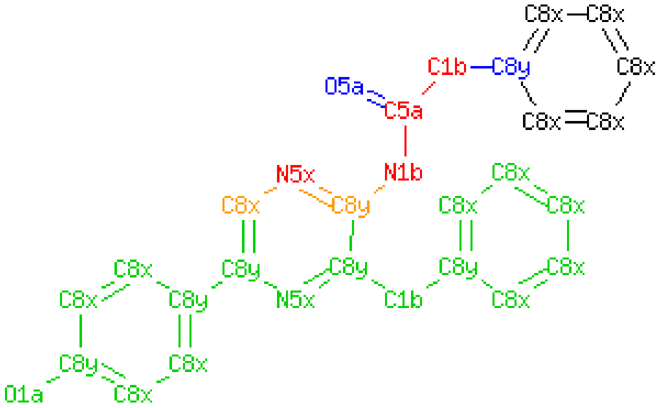


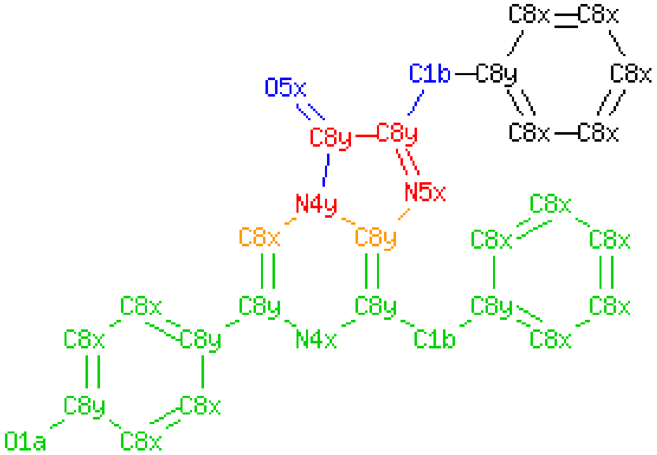

# RC00857_C03888_C02894
### CORRECT: False
### LABEL ERROR: {('N4x', 'N5x'): {'undercount': 1}}

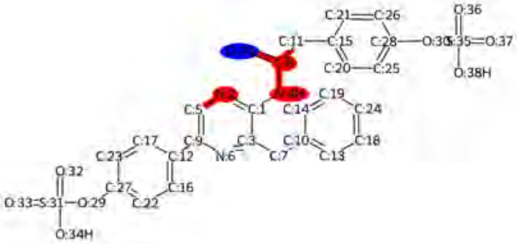


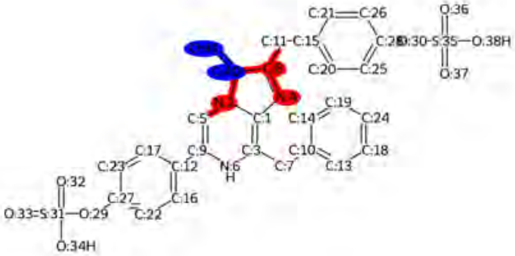


#### E-zyme 2 Computation (may be inconsistent with KEGG dataset)

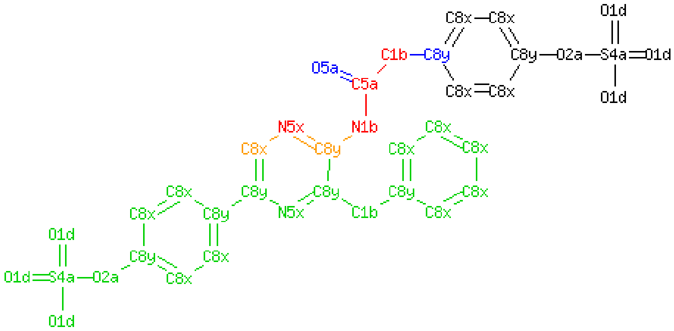


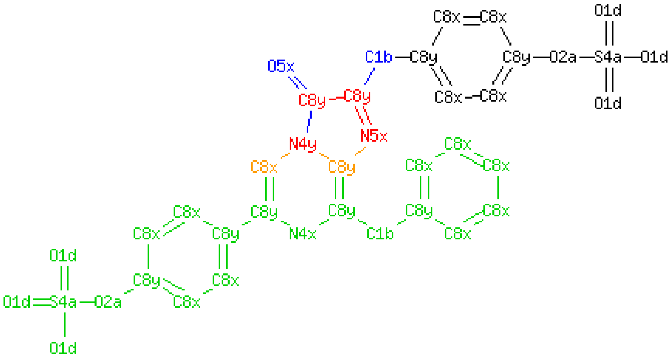

# RC00857_C15038_C15037
### CORRECT: False
### LABEL ERROR: {('N4x', 'N5x'): {'undercount': 1}}

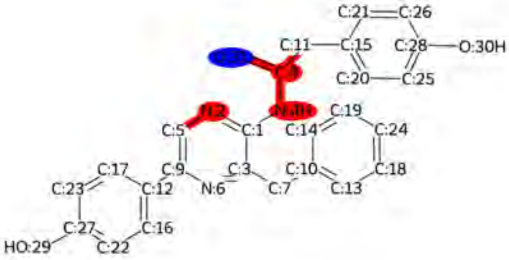


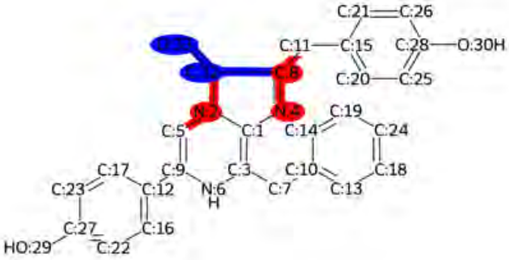


### E-zyme 2 Computation (may be inconsistent with KEGG dataset)

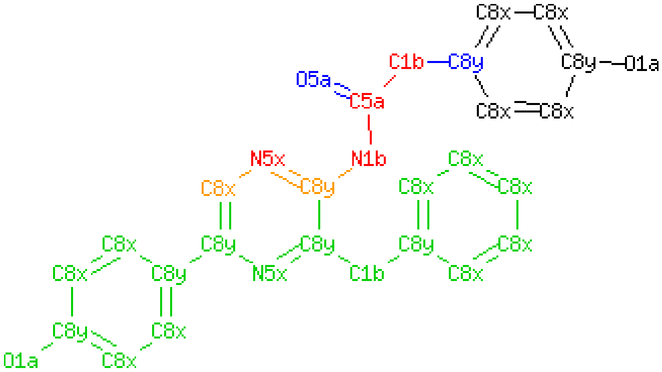


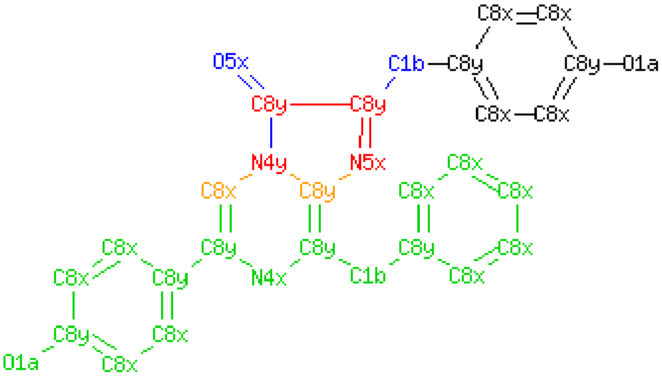

# RC01063_C03887_C02825
### CORRECT: False
### LABEL ERROR: {('N4x', 'N5x'): {'undercount': 1}}

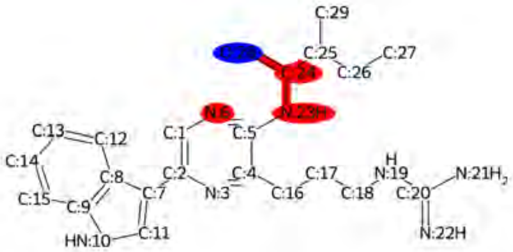


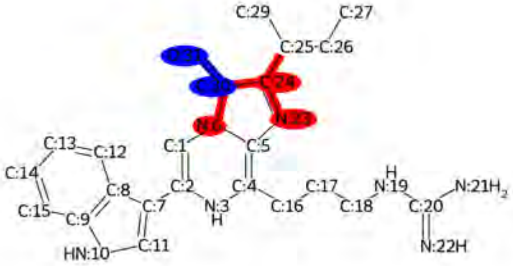


### E-zyme 2 Computation (may be inconsistent with KEGG dataset)

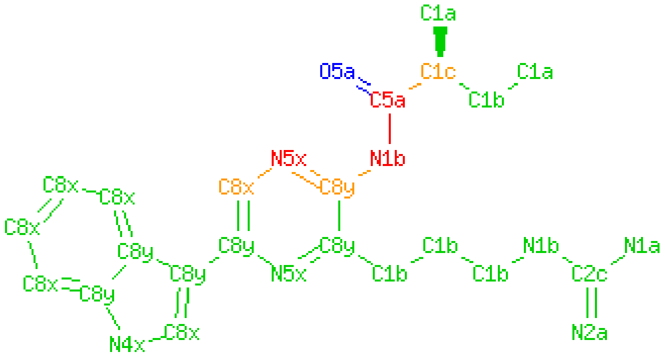


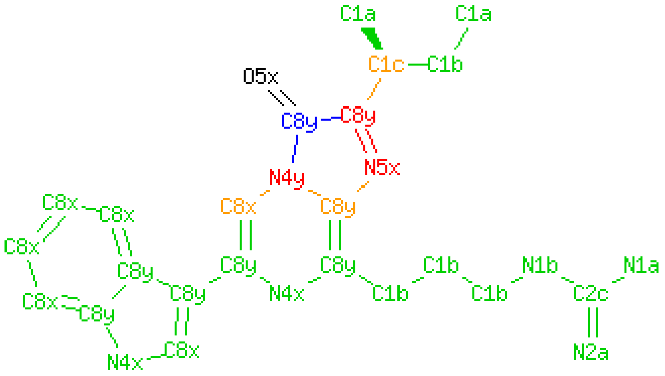

# RC00786_C00715_C03212
CORRECT: False
LABEL ERROR: {('N4x', 'N5x'): {'undercount': 1}}

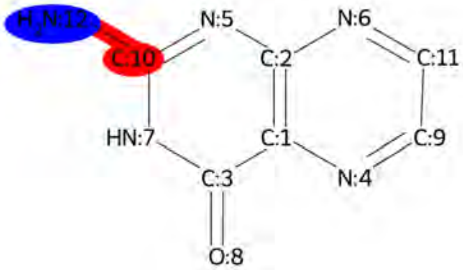


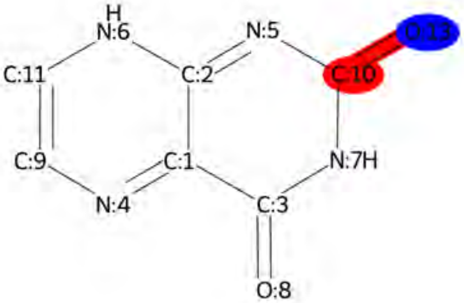


#### E-zyme 2 Computation (may be inconsistent with KEGG dataset)

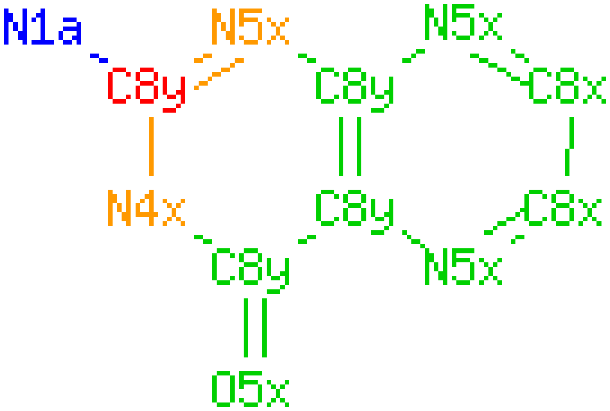


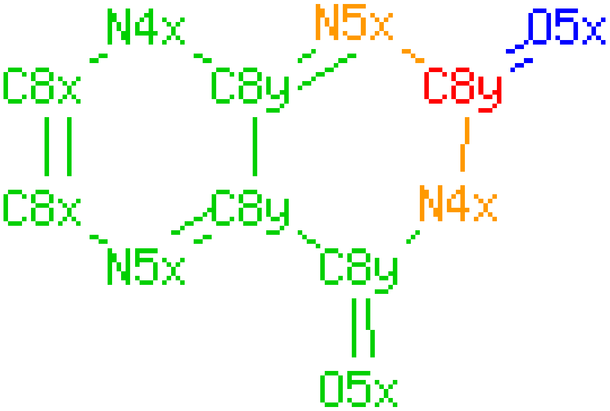

# RC00960_C04732_C04332
CORRECT: False
LABEL ERROR: {('N4x', 'N5x'): {'undercount': 1}}

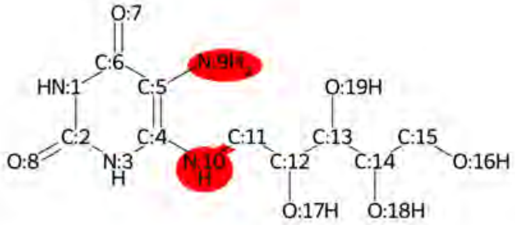


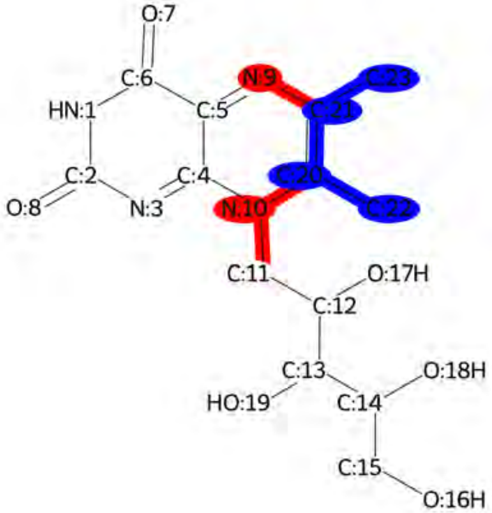


#### E-zyme 2 Computation (may be inconsistent with KEGG dataset)

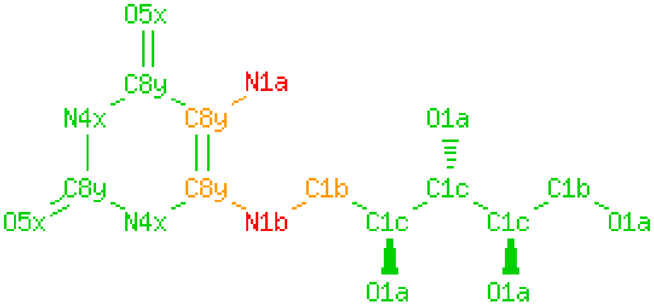


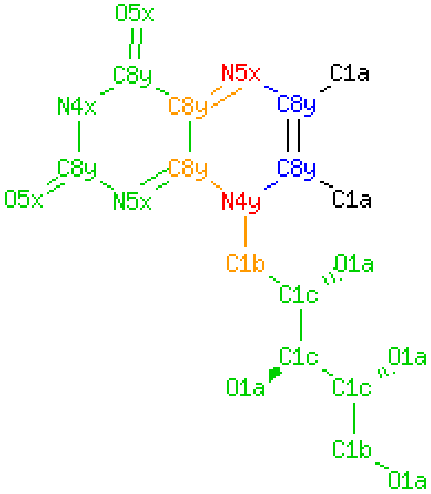

Eric Su: incorrect atom mappings

**RC01090_C03314_C03178**
**CORRECT: False**
**LABEL ERROR: {('N4x', 'N5x'): {'overcount': 2}}**

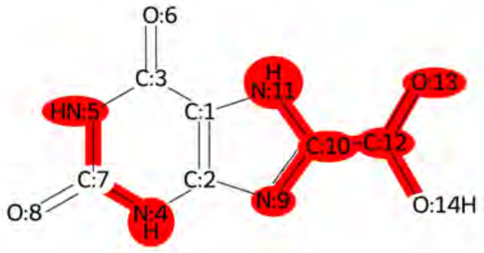


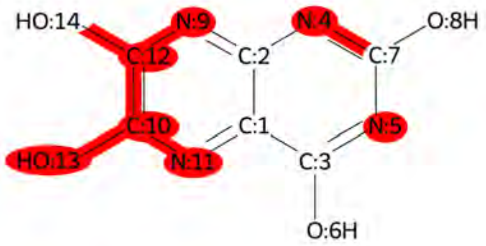


**E-zyme 2 Computation (may be inconsistent with KEGG dataset)**

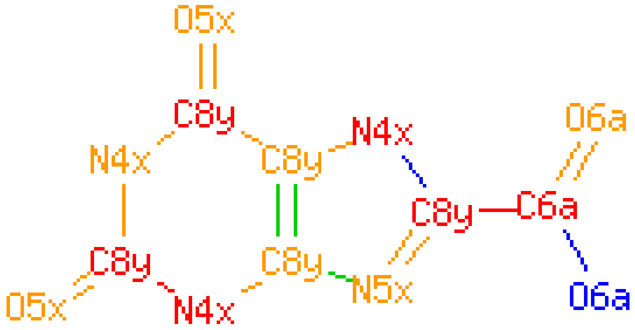


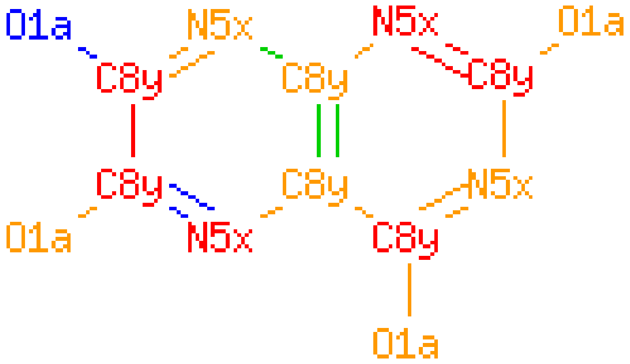

# RC02288_C16716_C16721
### CORRECT: False
### LABEL ERROR: {('C8y', 'C8y'): {'undercount': 1}, ('N4x', 'N5x'): {'undercount': 1}}

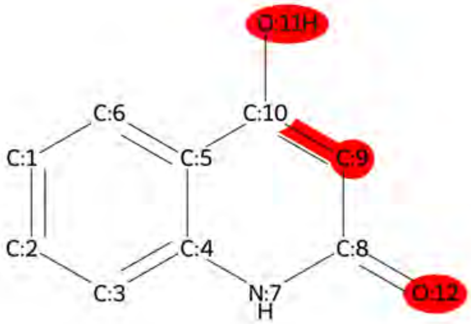


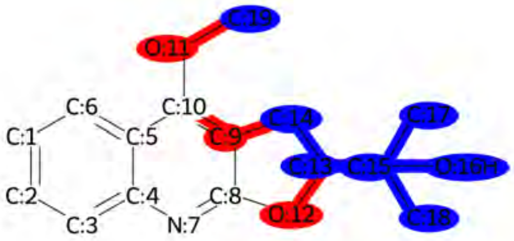


### E-zyme 2 Computation (may be inconsistent with KEGG dataset)

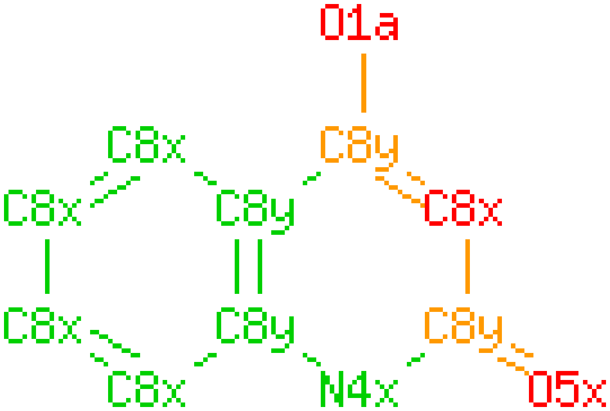


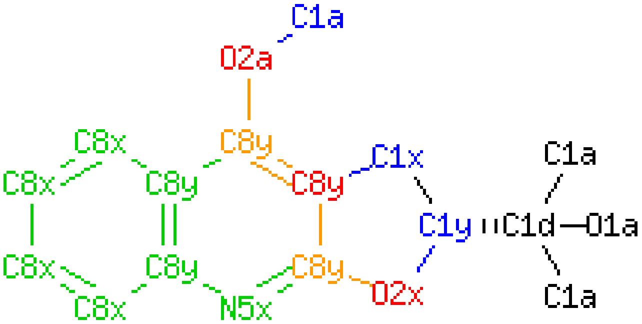

# RC02290_C16725_C16723
### CORRECT: False
### LABEL ERROR: {('N4x', 'N5x'): {'undercount': 1}}

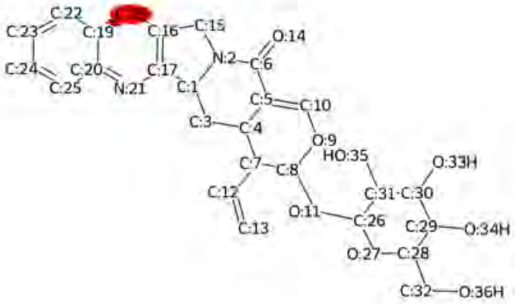


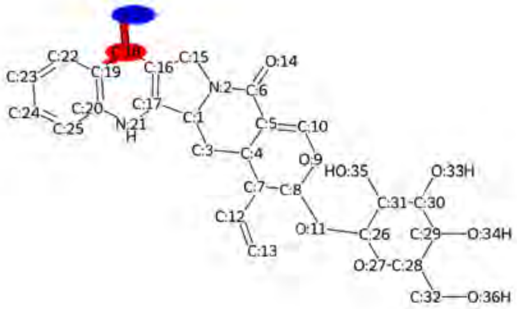


### E-zyme 2 Computation (may be inconsistent with KEGG dataset)

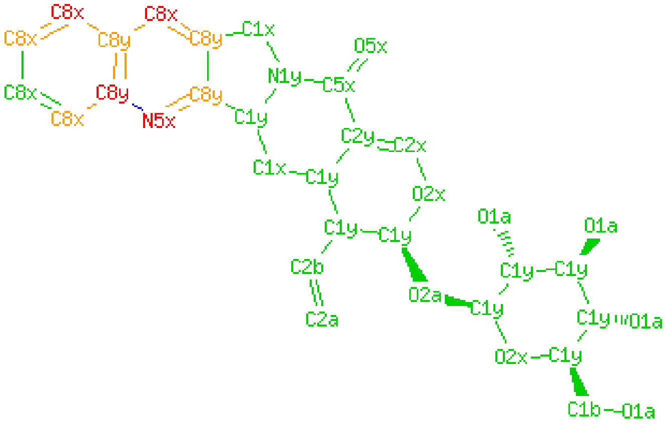


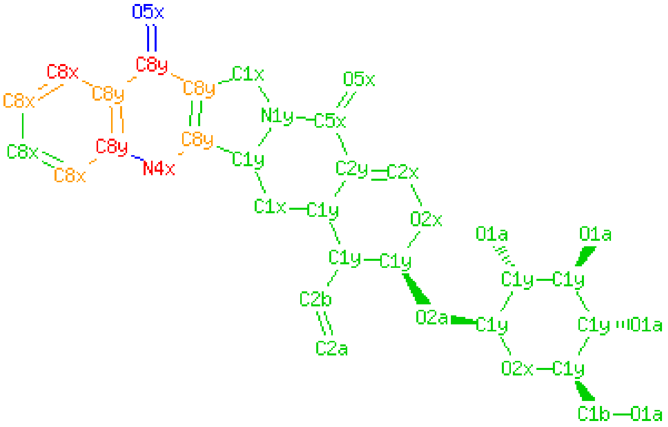

# RC03394_C18022_C18021
### CORRECT: False
### LABEL ERROR: {('N4x', 'N5x'): {'undercount': 1}}

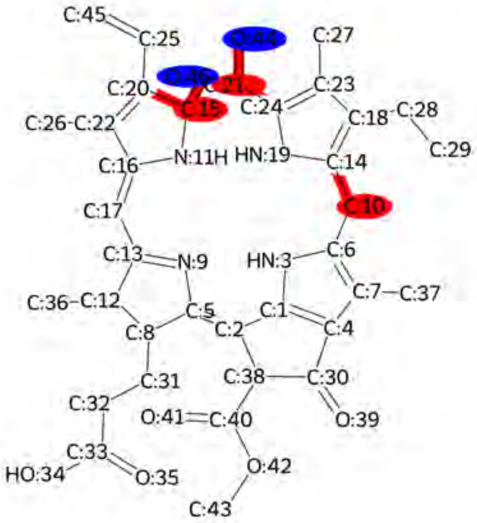


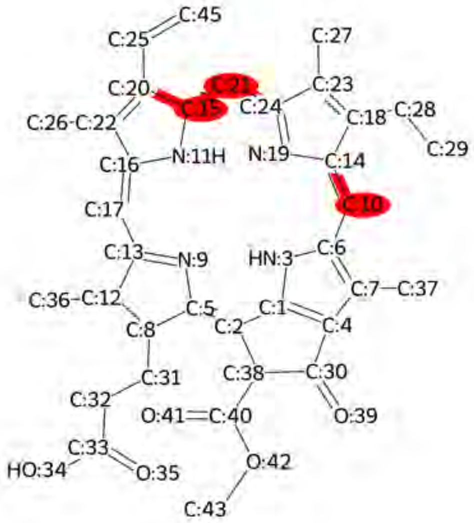


#### E-zyme 2 Computation (may be inconsistent with KEGG dataset)

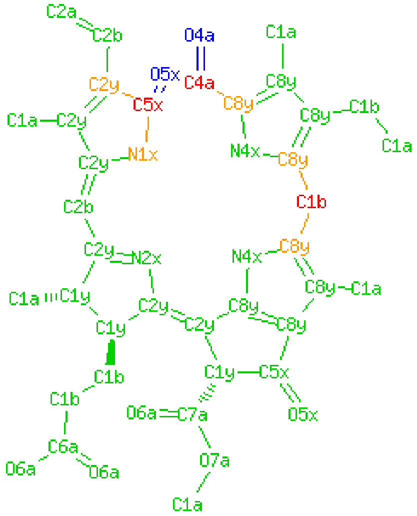


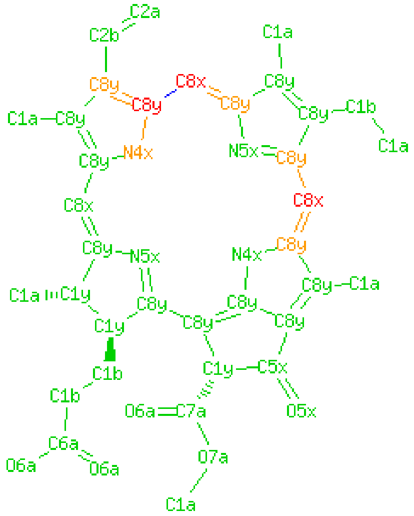

# RC03117_C02555_C00982
### CORRECT: False
### LABEL ERROR: {('C8y', 'C8y'): {'undercount': 1}, ('N4x', 'N5x'): {'undercount': 1}}

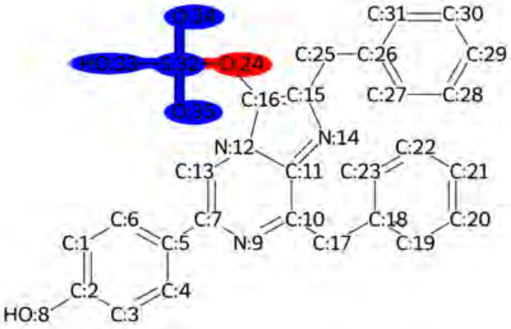


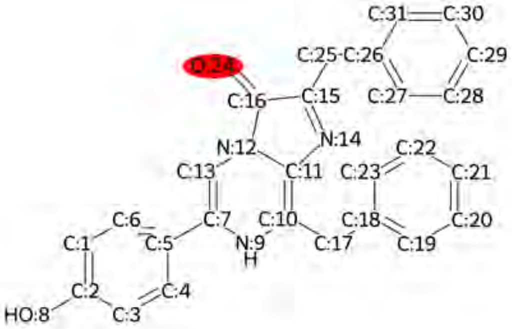


### E-zyme 2 Computation (may be inconsistent with KEGG dataset)

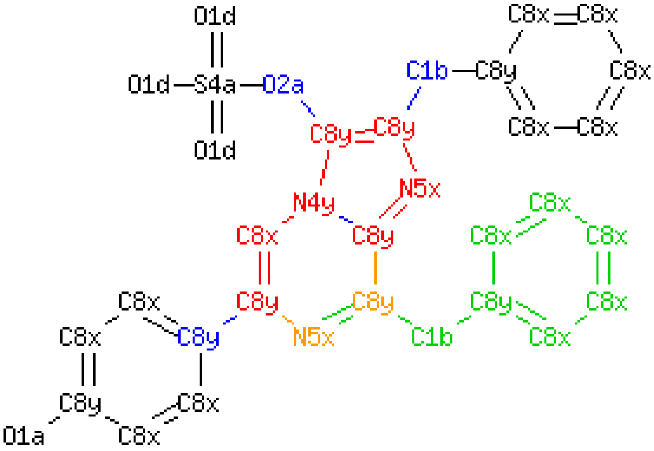


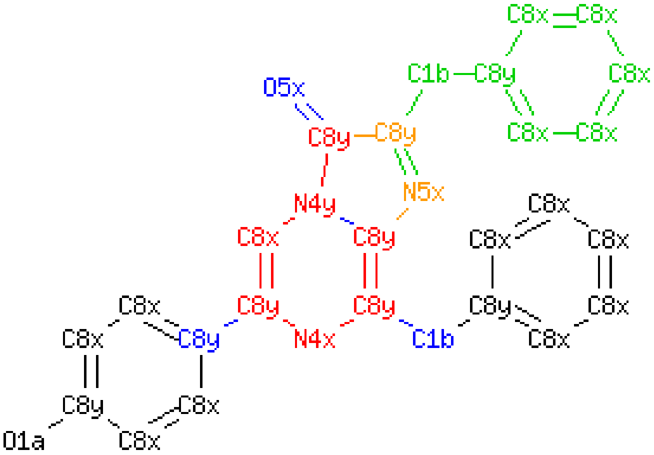

# RC03122_C11475_C04250
### CORRECT: False
### LABEL ERROR: {('C8y', 'C8y'): {'undercount': 1}, ('N4x', 'N5x'): {'undercount': 1}}

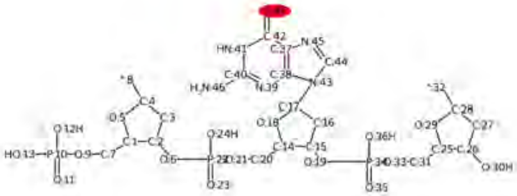


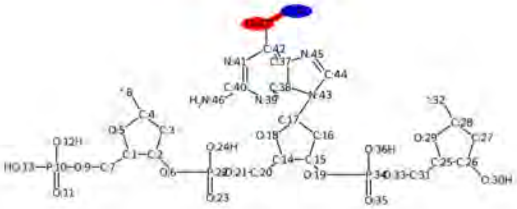


### E-zyme 2 Computation (may be inconsistent with KEGG dataset)

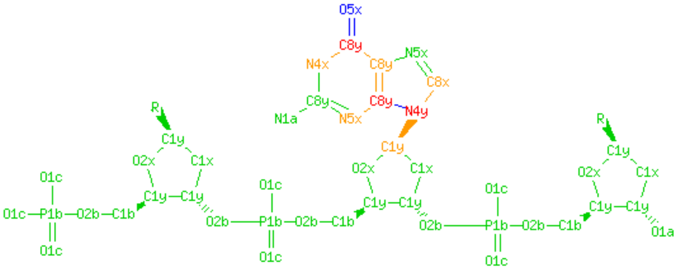


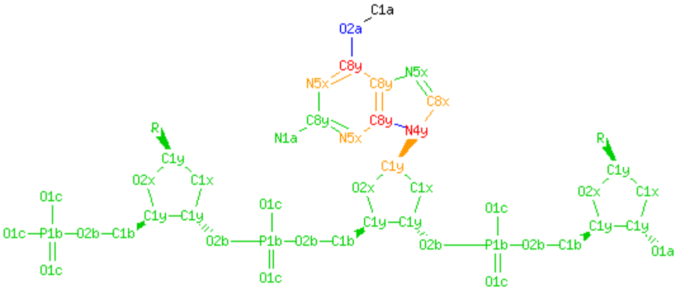

# RC03185_C20666_C00032
### CORRECT: False
### LABEL ERROR: {('N4x', 'N5x'): {'undercount': 1}}

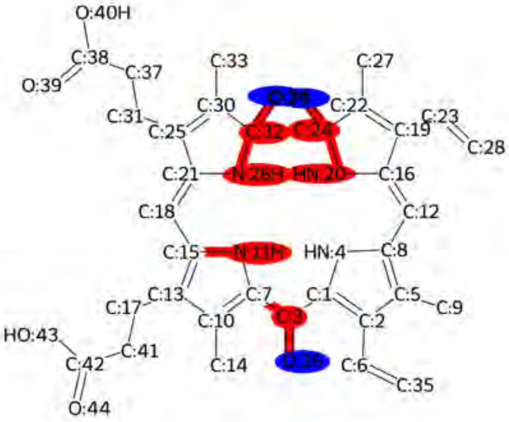


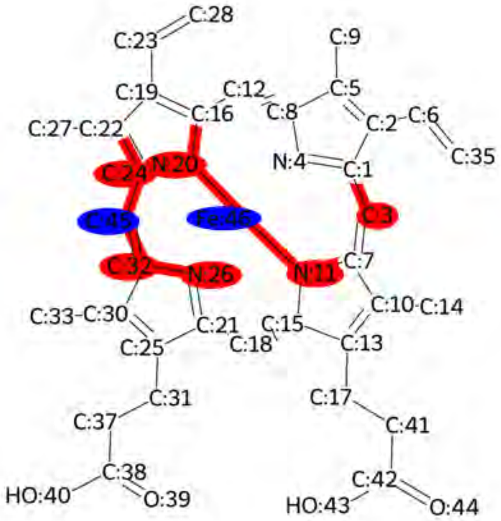


#### E-zyme 2 Computation (may be inconsistent with KEGG dataset)

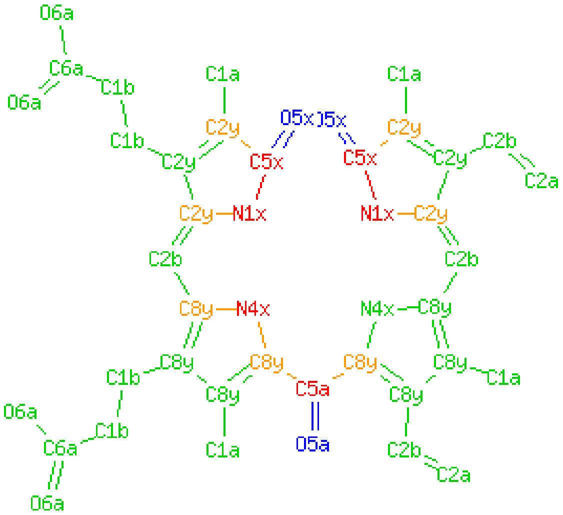


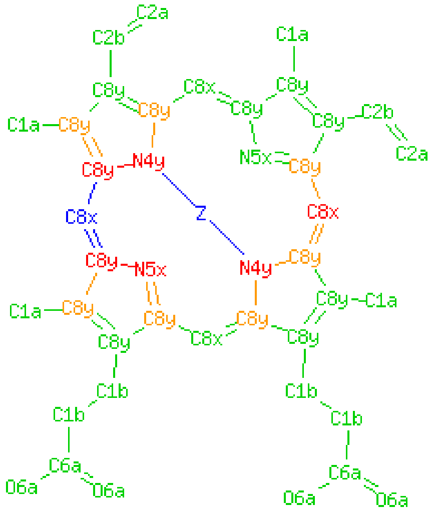

# RC03185_C20667_C00032
### CORRECT: False
### LABEL ERROR: {('N4x', 'N5x'): {'undercount': 1}}

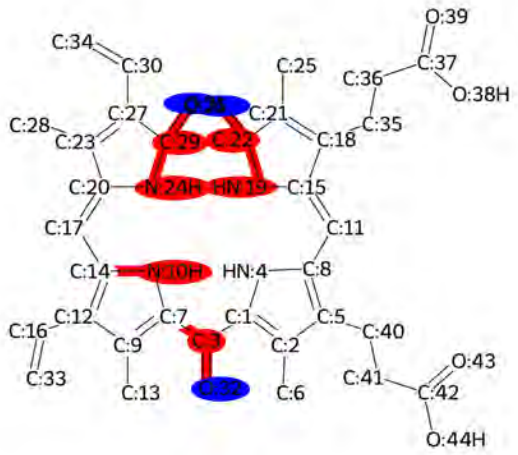


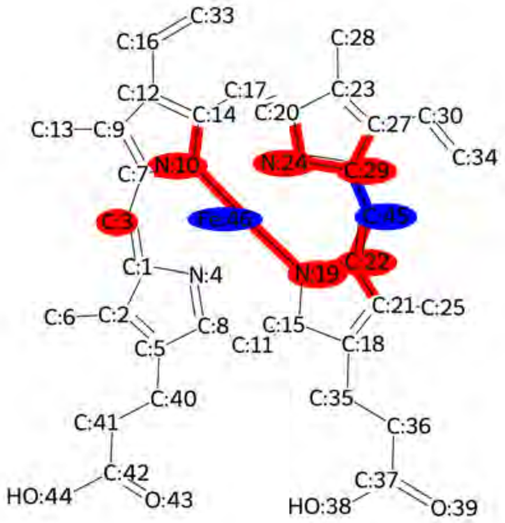


### E-zyme 2 Computation (may be inconsistent with KEGG dataset)

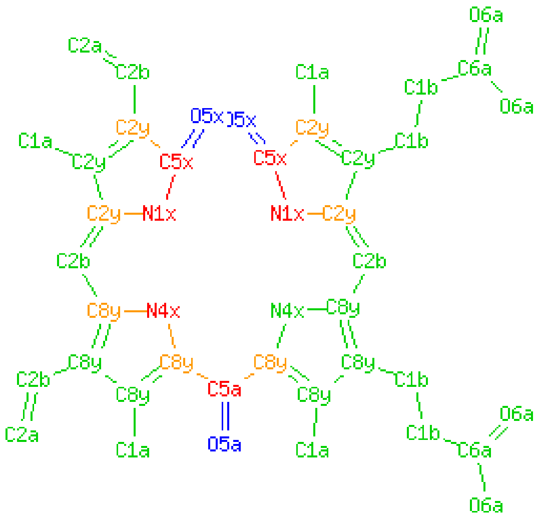


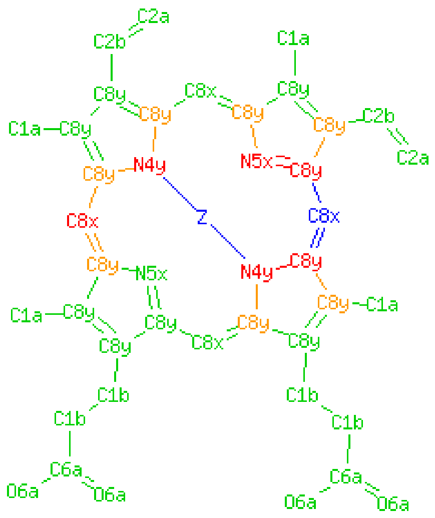

# RC03206_C00615_C04261
**CORRECT: False**
**LABEL ERROR: {('N4x', 'N5x'): {'undercount': 1}}**

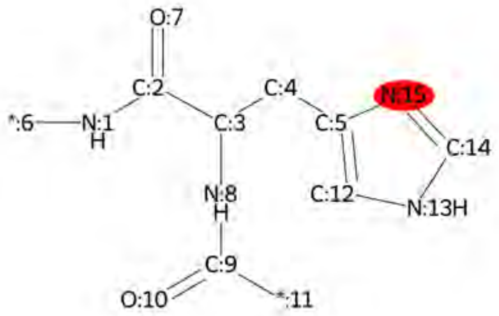


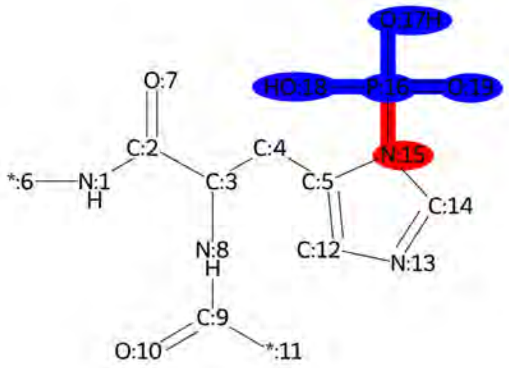


#### E-zyme 2 Computation (may be inconsistent with KEGG dataset)

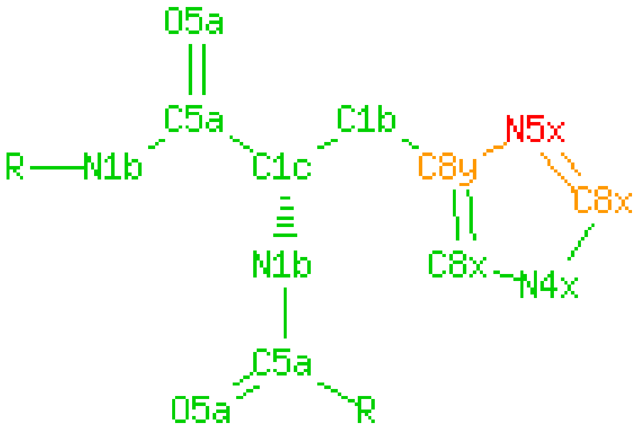


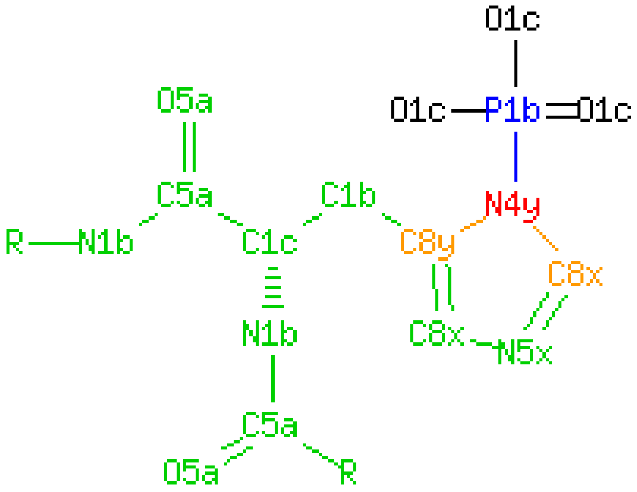

# RC03201_C01727_C00255
### CORRECT: False
### LABEL ERROR: {('N4x', 'N5x'): {'undercount': 1}}

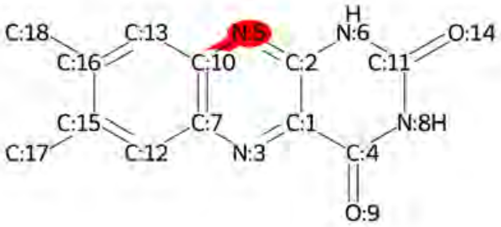


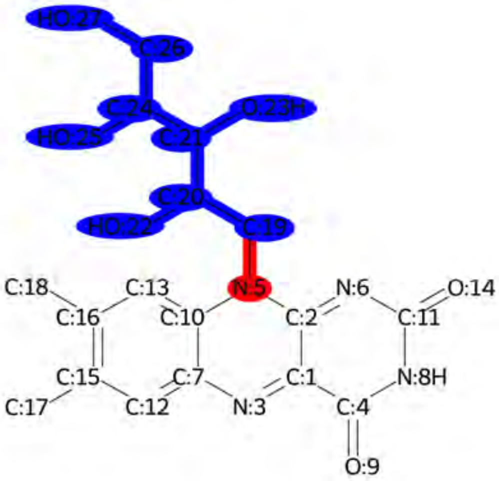


### E-zyme 2 Computation (may be inconsistent with KEGG dataset)

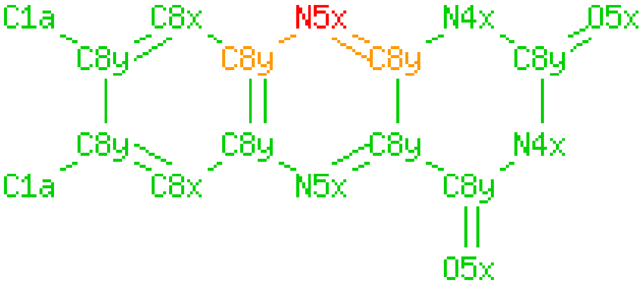


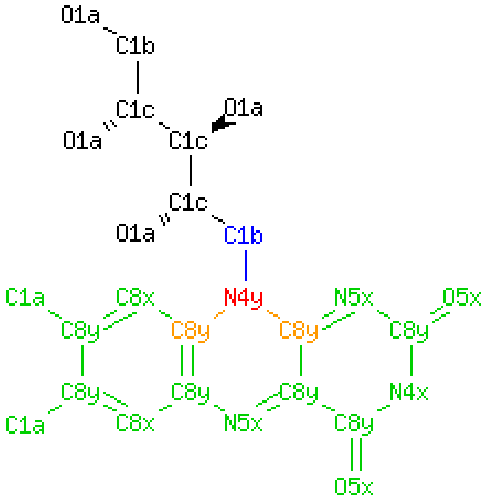

# RC03198_C20688_C20691
### CORRECT: False
### LABEL ERROR: {('N4x', 'N5x'): {'undercount': 1}}

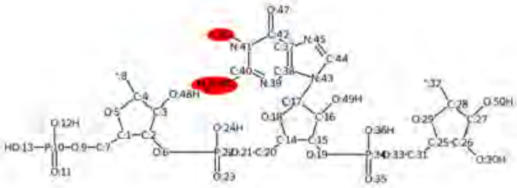


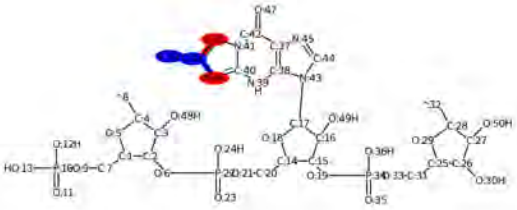


### E-zyme 2 Computation (may be inconsistent with KEGG dataset)

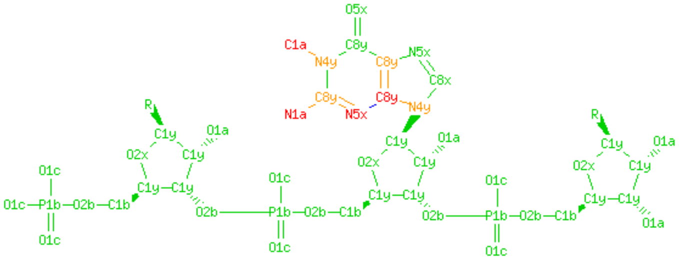


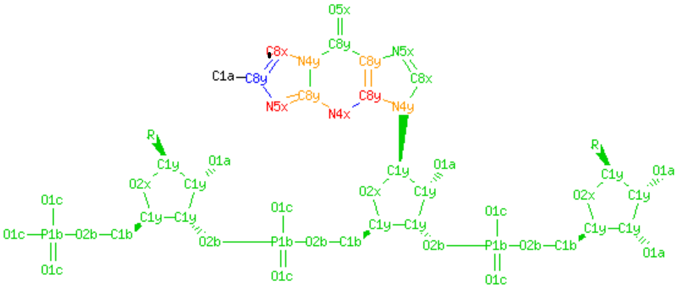

# O1a-O2x

# RC00439_C00354_C00118
CORRECT: False
LABEL ERROR: {('C1c', 'C1z'): {'overcount': 1}, ('O1a', 'O2x'): {'undercount': 1}}

Eric Su: 3

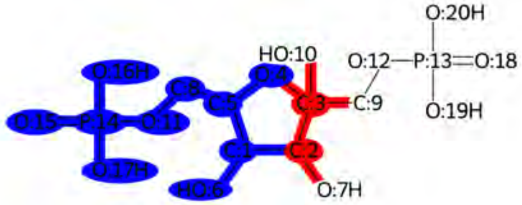


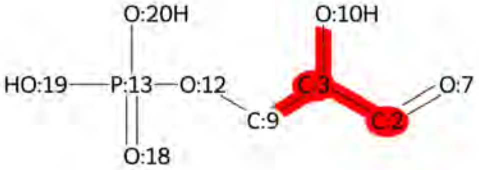


#### E-zyme 2 Computation (may be inconsistent with KEGG dataset)

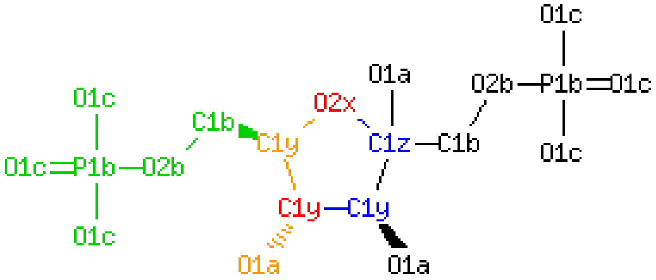


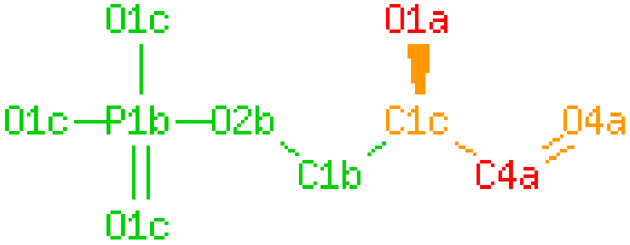

# RC00439_C05378_C00118
**CORRECT: False**
**LABEL ERROR: {('C1c', 'C1z'): {'overcount': 1}, ('O1a', 'O2x'): {'undercount': 1}}**

Eric Su: 3

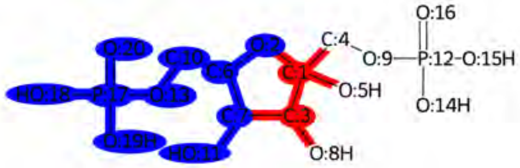


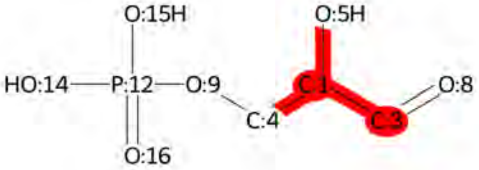


#### E-zyme 2 Computation (may be inconsistent with KEGG dataset)

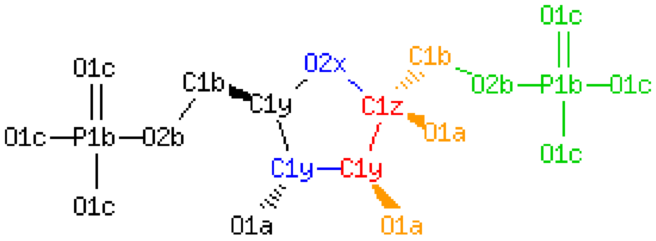


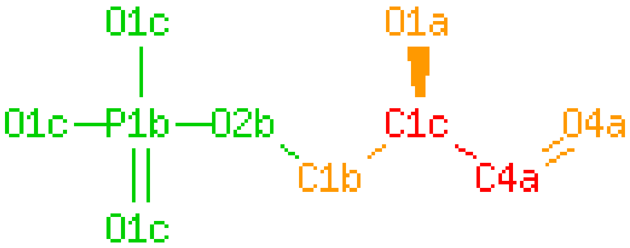

# RC00439_C03785_C00118
**CORRECT: False**
**LABEL ERROR: {('C1c', 'C1z'): {'overcount': 1}, ('O1a', 'O2x'): {'undercount': 1}}**

Eric Su: 3

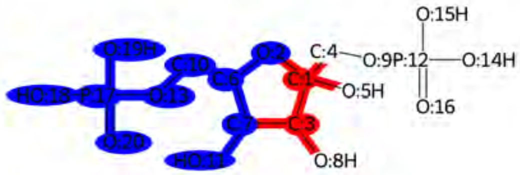


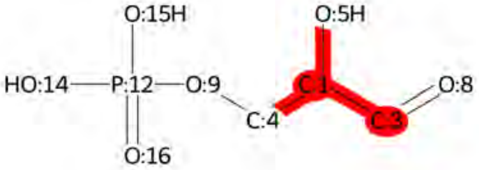


#### E-zyme 2 Computation (may be inconsistent with KEGG dataset)

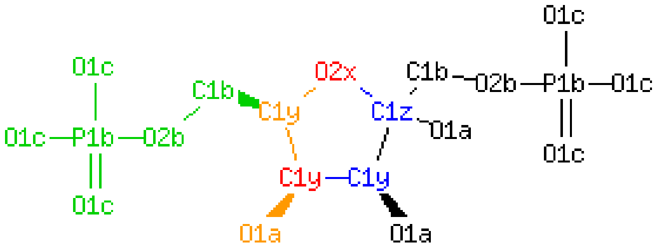


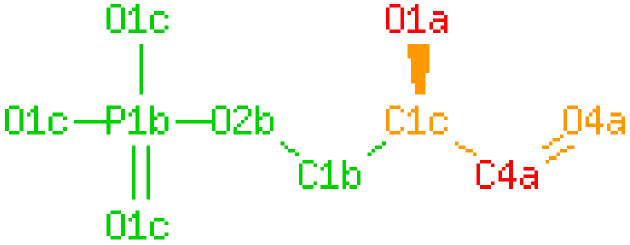

# RC02983_C00354_C00197
**CORRECT: False**
**LABEL ERROR: {('C1c', 'C1z'): {'overcount': 1}, ('O1a', 'O2x'): {'undercount': 1}}**

Eric Su: 3

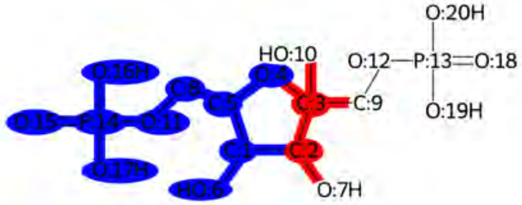


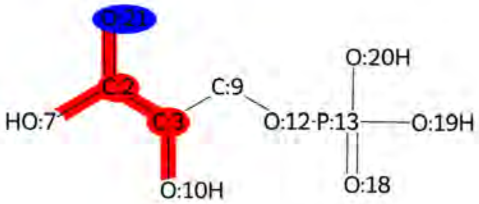


#### E-zyme 2 Computation (may be inconsistent with KEGG dataset)

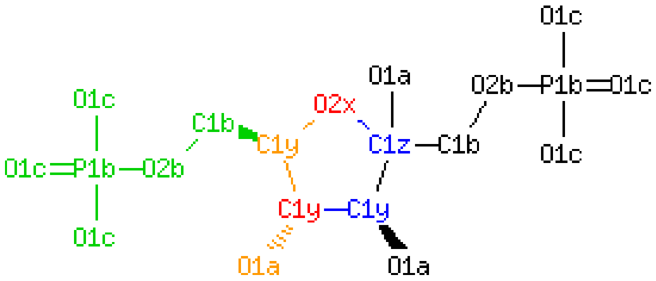


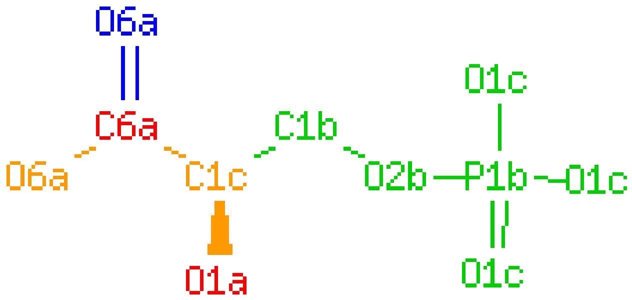

### Miscellaneous Errors

# RC01598_C02151_C03677

**CORRECT: False**

**LABEL ERROR: {('C1c', 'C2c'): {'overcount': 1}, ('C2b', 'C4a'): {'overcount': 1}}**

Eric Su: For some reason, the KCF file i have is inconsistent with KEGG's correct KCF file.

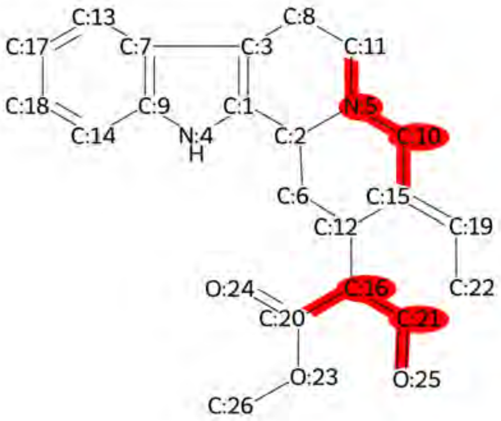


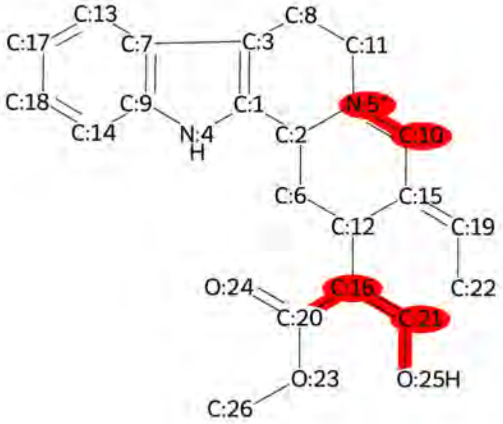


#### E-zyme 2 Computation (may be inconsistent with KEGG dataset)

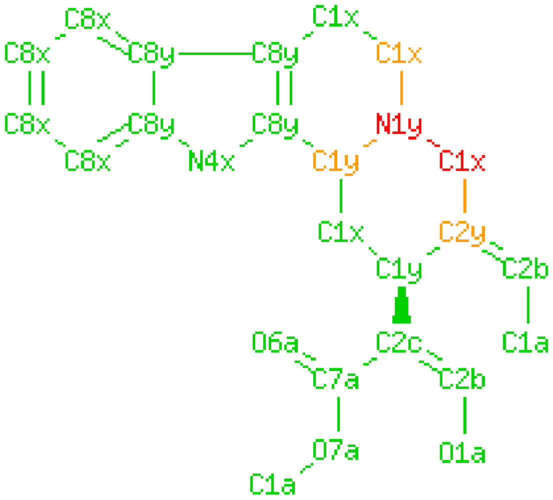


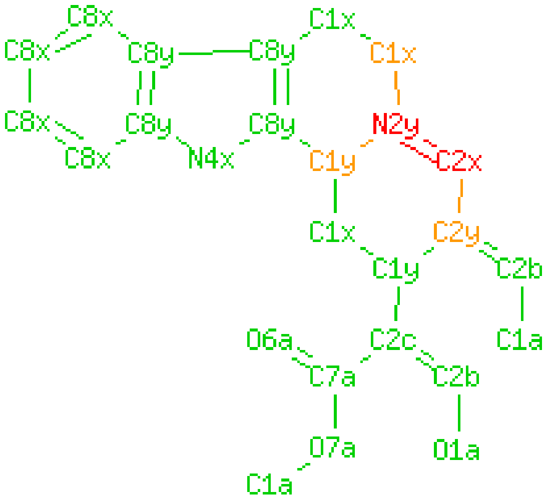

# RC02551_C11821_C00366
**CORRECT: False**
**LABEL ERROR: {('N2x', 'N4x'): {'overcount': 1}, ('C2y', 'C8y'): {'overcount': 1}}**

Eric Su: C8 - 10
N3 - 11

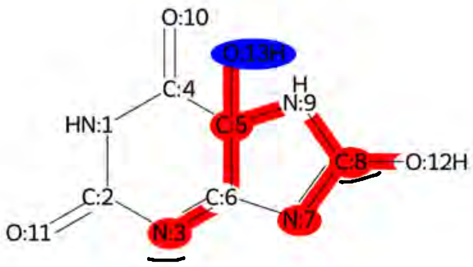


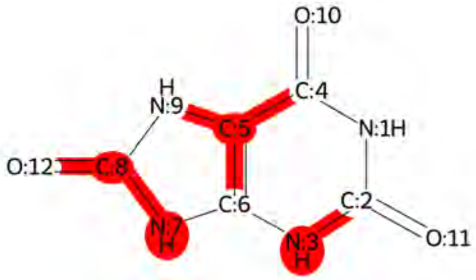


#### E-zyme 2 Computation (may be inconsistent with KEGG dataset)

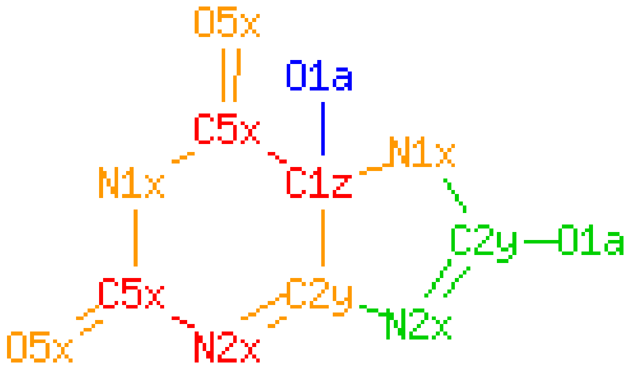


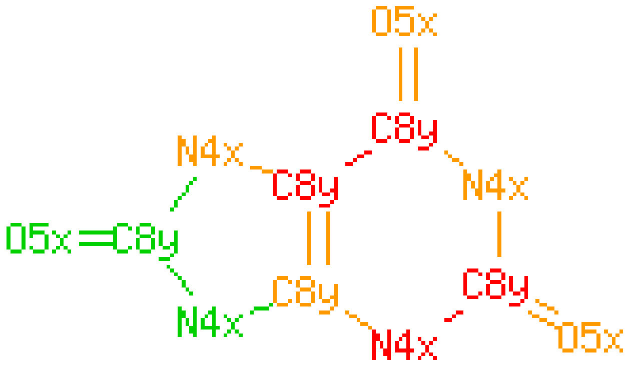

# RC01207_C06195_C05239
**CORRECT: False**
**LABEL ERROR: {('N2x', 'N4x'): {'overcount': 1}, ('N1x', 'N5x'): {'overcount': 1}}**

Eric Su: 11

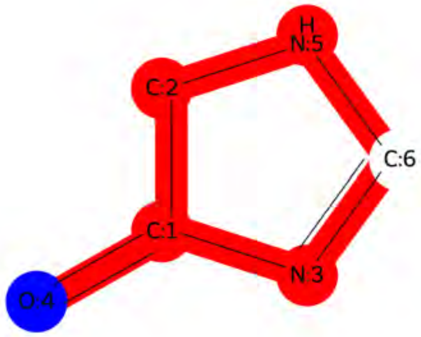


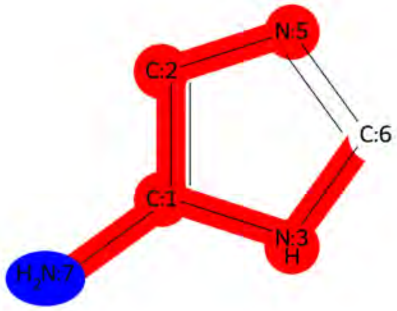


#### E-zyme 2 Computation (may be inconsistent with KEGG dataset)

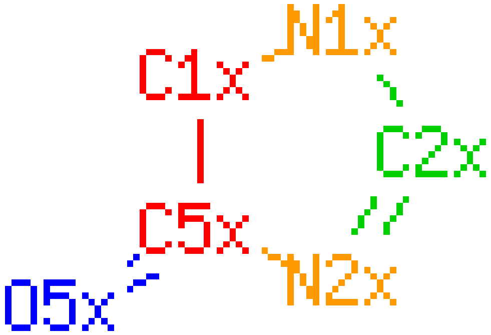


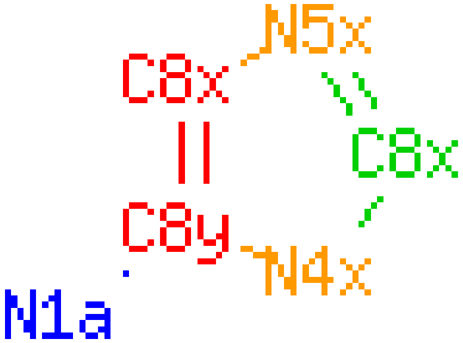

# RC01205_C06033_C00022
**CORRECT: False**
**LABEL ERROR: {('C1a', 'C1b'): {'overcount': 1}, ('C1d', 'C5a'): {'undercount': 1}}**

Eric Su: 3

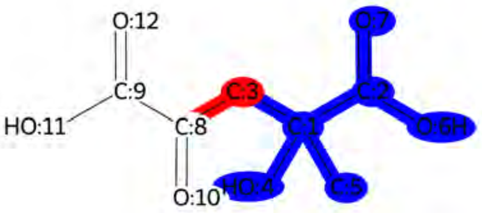


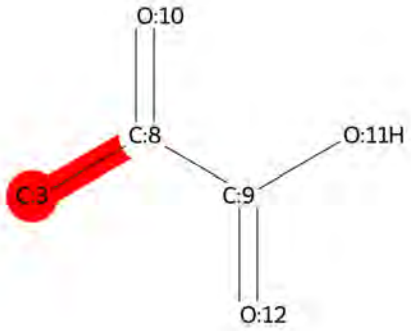


#### E-zyme 2 Computation (may be inconsistent with KEGG dataset)

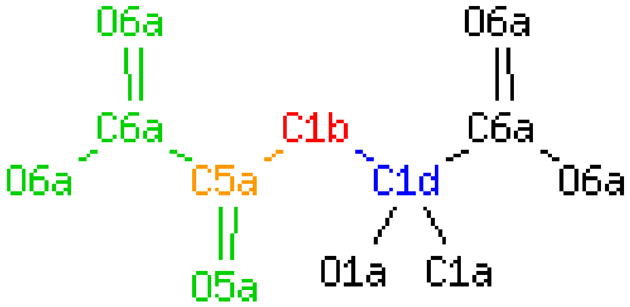


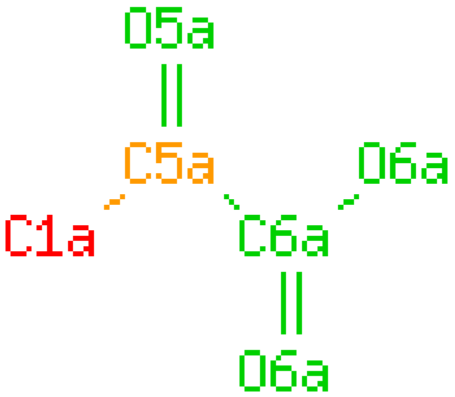

# RC03152_C00320_C00059
**CORRECT: False**
**LABEL ERROR: {('S4a', 'S4a'): {'overcount': 1}, ('S1a', 'S4a'): {'undercount': 1}}**

Eric Su: 3

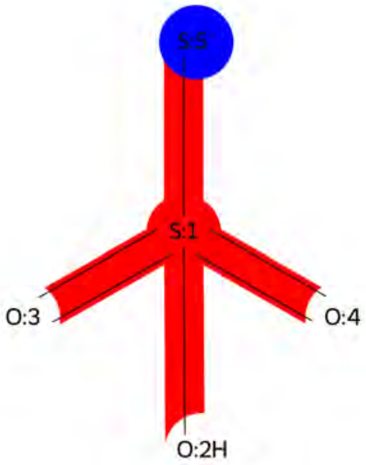


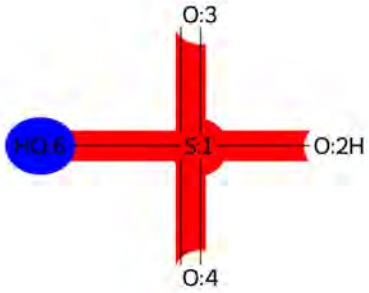


#### E-zyme 2 Computation (may be inconsistent with KEGG dataset)

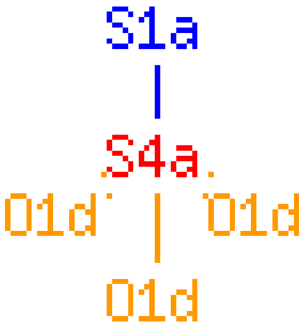


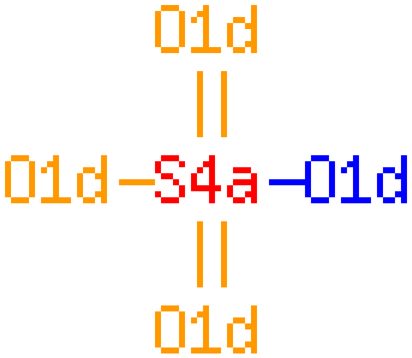

# RC02015_C11816_C07304
**CORRECT: False**
**LABEL ERROR: {('C2x', 'C4a'): {'overcount': 1}, ('C1a', 'C2a'): {'overcount': 1}}**

Eric Su: C18 - 10
C23 - 11, but does not appear cascading

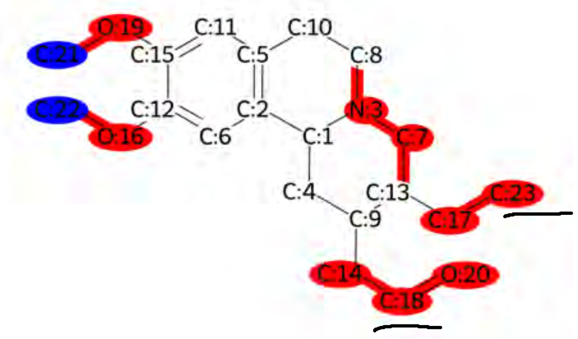


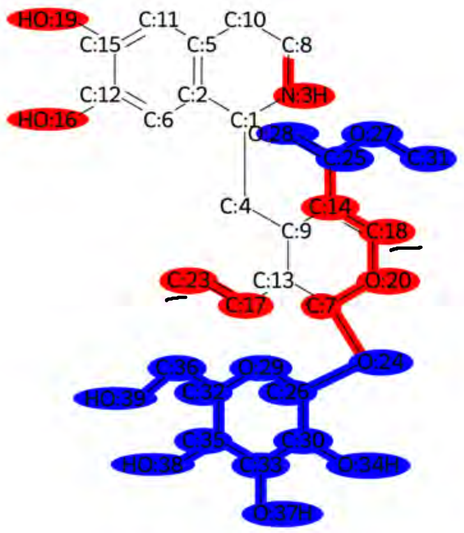


#### E-zyme 2 Computation (may be inconsistent with KEGG dataset)

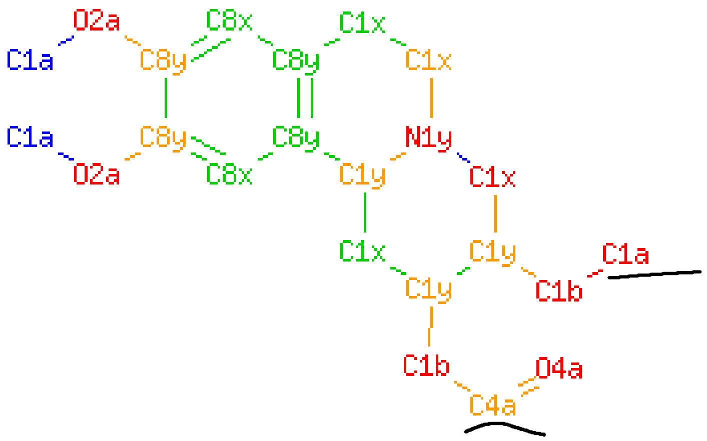


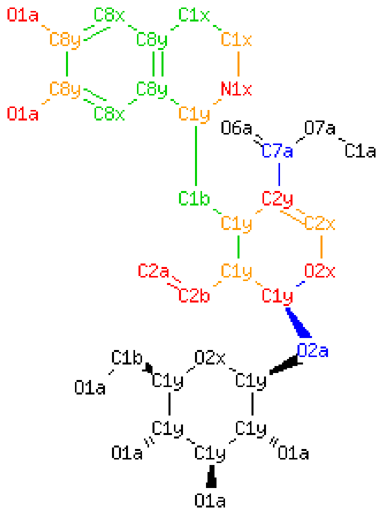

# RC02327_C01408_C00261
**CORRECT: False**
**LABEL ERROR: {('C4a', 'C5a'): {'overcount': 1}, ('C1c', 'C4a'): {'undercount': 1}}**

Eric Su: 3

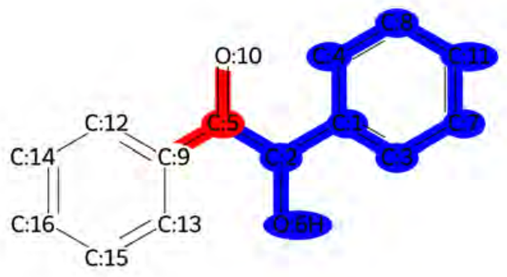


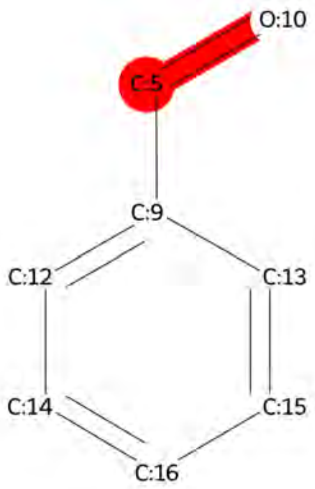


#### E-zyme 2 Computation (may be inconsistent with KEGG dataset)

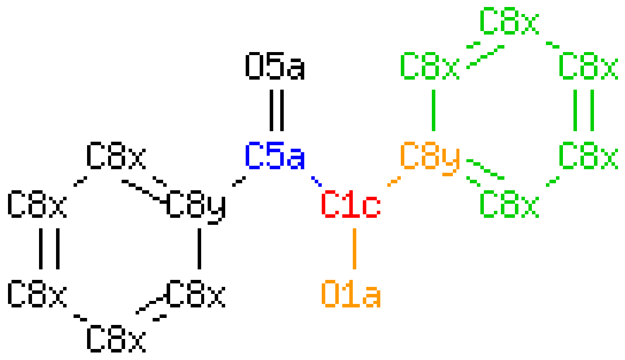


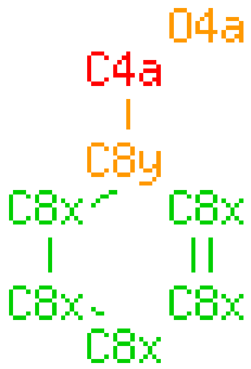

# RC01113_C03633_C03798
**CORRECT: False**
**LABEL ERROR: {('C5a', 'C5a'): {'undercount': 1}, ('N1y', 'N1y'): {'undercount': 1}}**

Eric Su: ? unknown

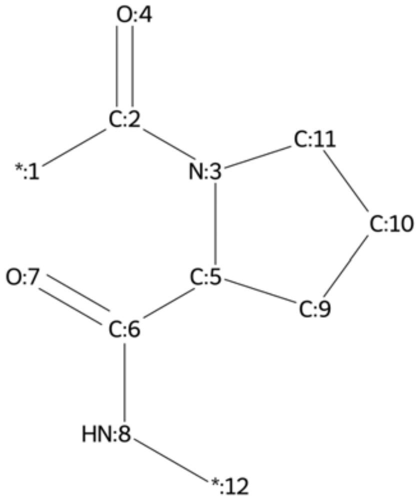


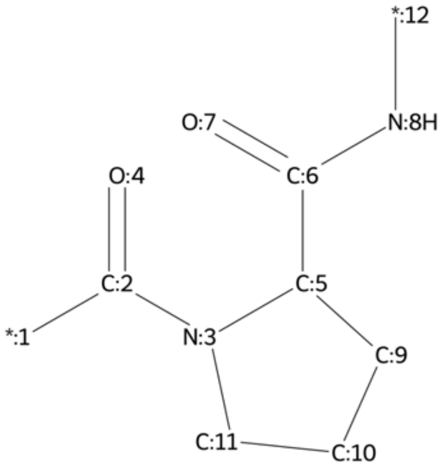


#### E-zyme 2 Computation (may be inconsistent with KEGG dataset)

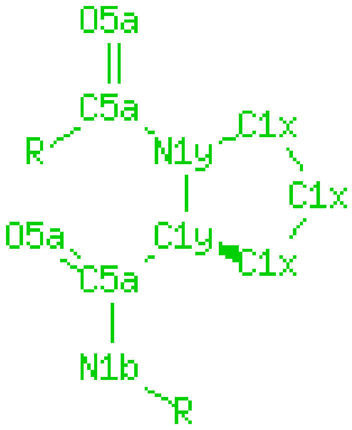


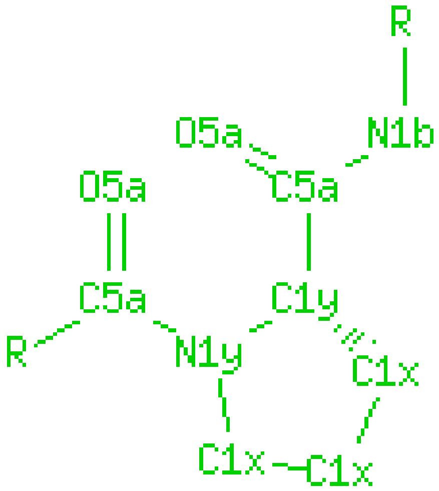

# RC00122_C16352_C16353
**CORRECT: False**
**LABEL ERROR: {('N4y', 'N5y'): {'overcount': 1}}**

Eric Su: 11

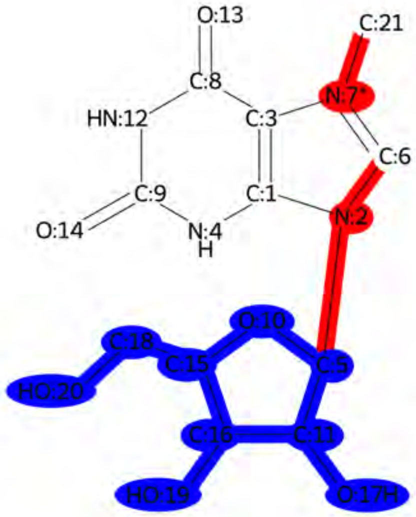


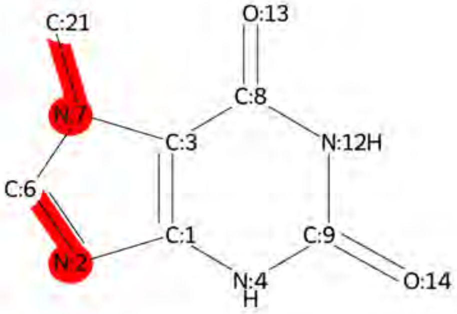


#### E-zyme 2 Computation (may be inconsistent with KEGG dataset)

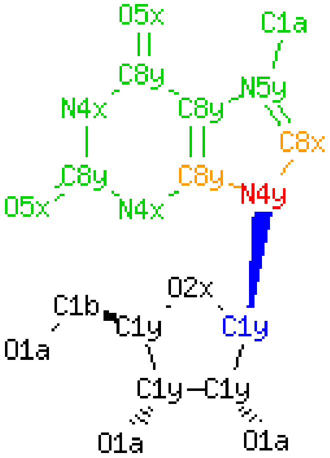


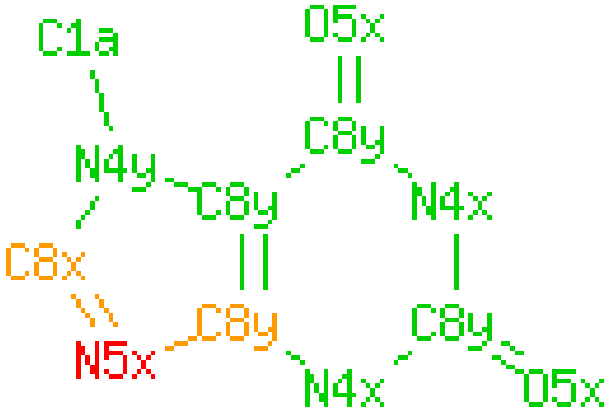

# RC01488_C02348_C11821
**CORRECT: False**
**LABEL ERROR: {('C2y', 'C5x'): {'overcount': 1}}**

Eric Su: 10

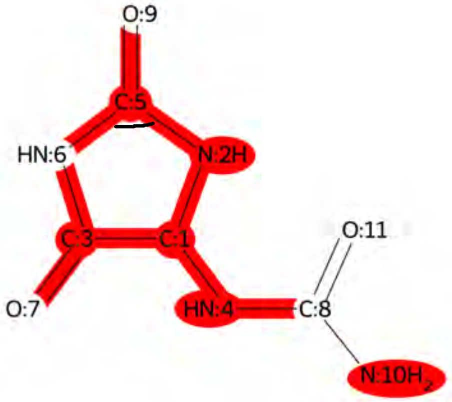


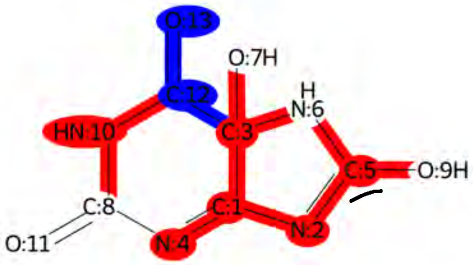


#### E-zyme 2 Computation (may be inconsistent with KEGG dataset)

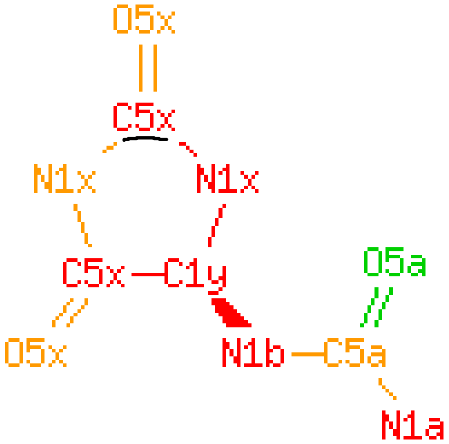


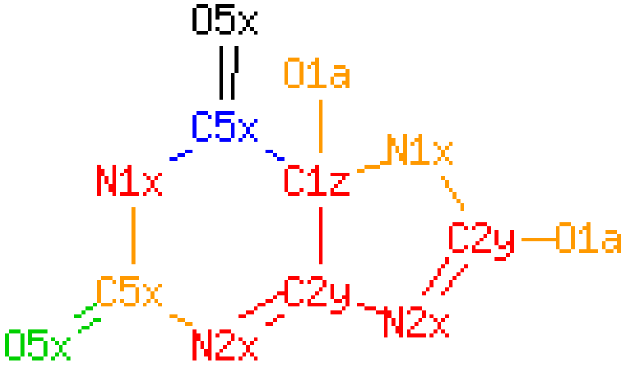

# RC02963_C00237_C00024
CORRECT: False
LABEL ERROR: {('O0', 'O5a'): {'overcount': 1}}

Eric Su: 12

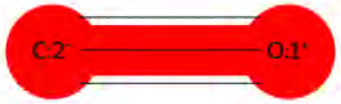


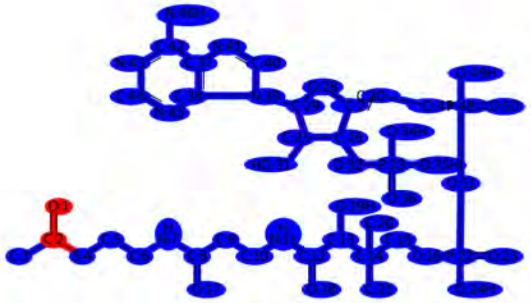


#### E-zyme 2 Computation (may be inconsistent with KEGG dataset)

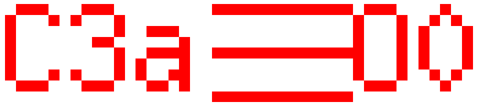


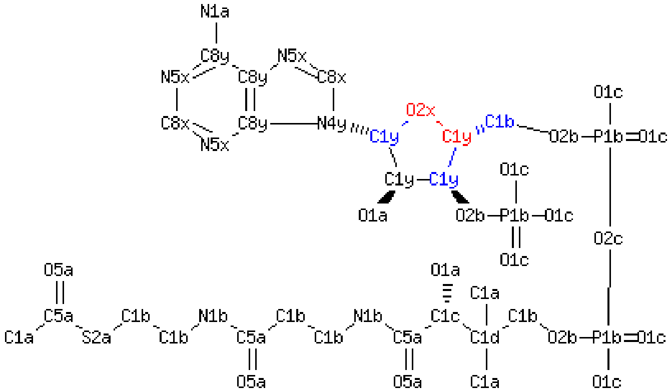

# RC02641_C00466_C00084
**CORRECT: False**
**LABEL ERROR: {('C4a', 'C5a'): {'overcount': 1}, ('C1c', 'C4a'): {'undercount': 1}}**

Eric Su: 3

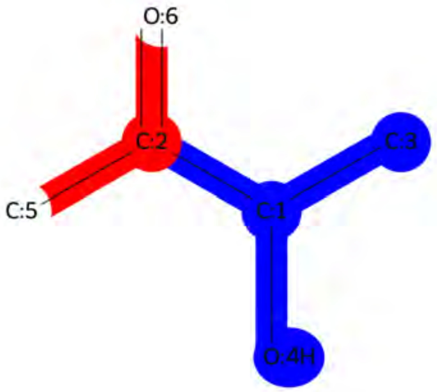


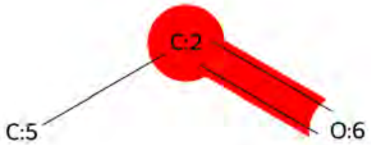


#### E-zyme 2 Computation (may be inconsistent with KEGG dataset)

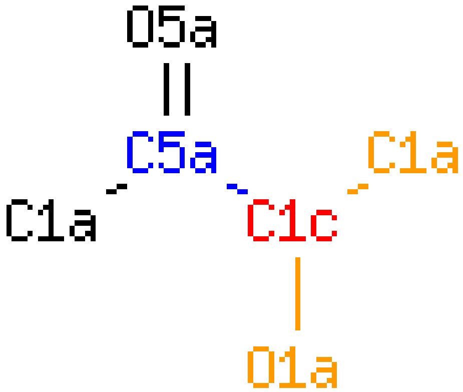


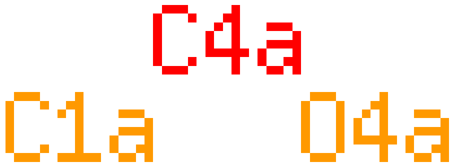

# RC00668_C00417_C02341

**CORRECT: False**

**LABEL ERROR: {('C2c', 'C2c'): {'overcount': 1}, ('C2b', 'C2b'): {'overcount': 1}, ('C1b', 'C2b'): {'undercount': 2}}**

Eric Su: ? unknown

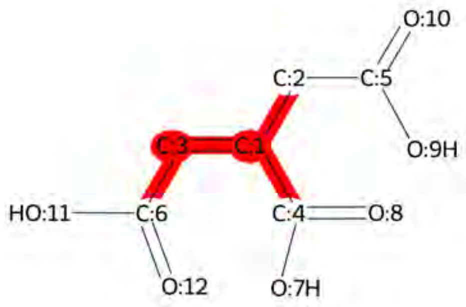


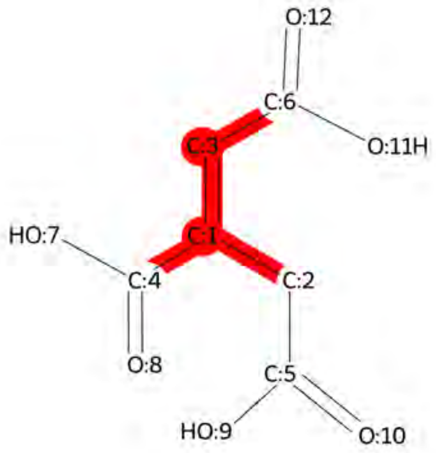


#### E-zyme 2 Computation (may be inconsistent with KEGG dataset)

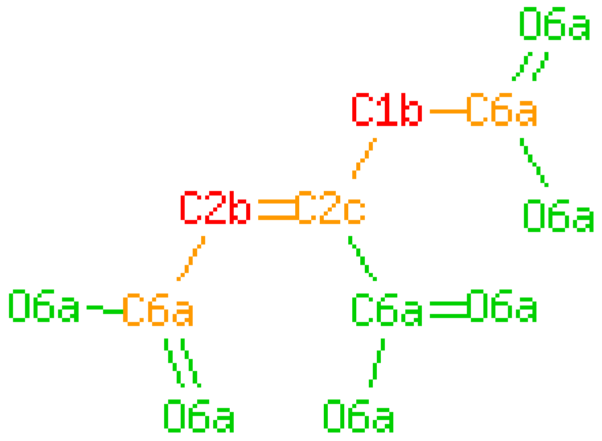


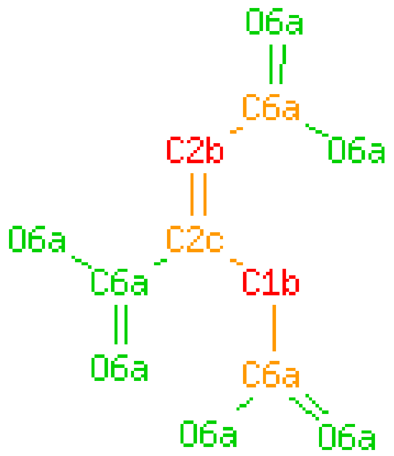

# RC02993_C00448_C20275
**CORRECT: False**
**LABEL ERROR: {('C1a', 'C2a'): {'overcount': 1}}**

Eric Su: 11

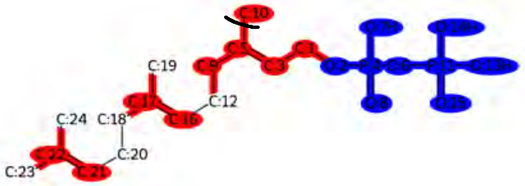


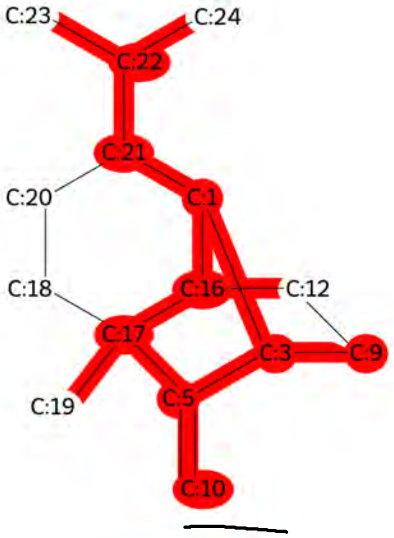


#### E-zyme 2 Computation (may be inconsistent with KEGG dataset)

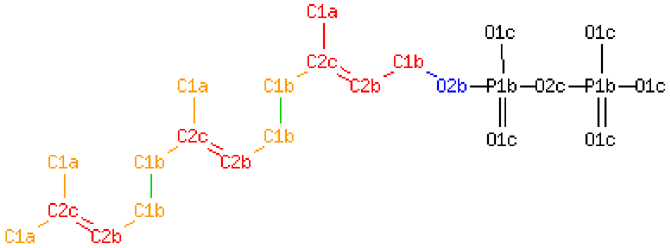


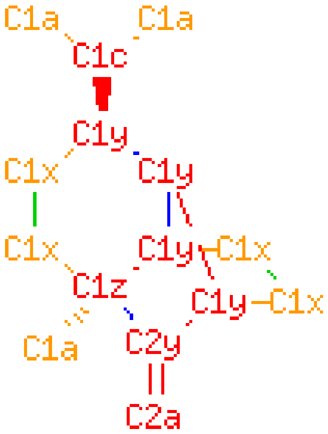

# RC00227_C00283_C00087
### CORRECT: False
### LABEL ERROR: {('S0', 'S0'): {'undercount': 1}}

Eric Su: ? unknown

$H_2S$:1

$H_2S$:1

### E-zyme 2 Computation (may be inconsistent with KEGG dataset)

# RC02134_C01863_C02879
**CORRECT: False**
**LABEL ERROR: {('C5x', 'C8y'): {'overcount': 2}, ('C1x', 'C8x'): {'overcount': 2}}**

Eric Su: C17, C23 - 11
C28, C14 - 10

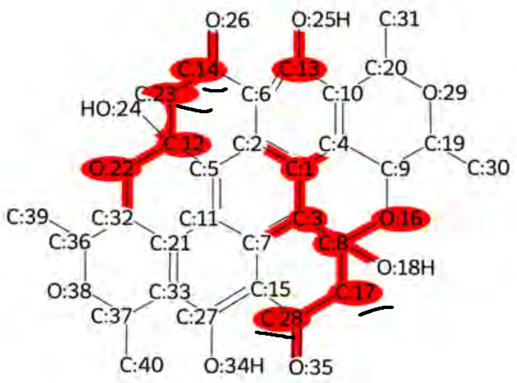


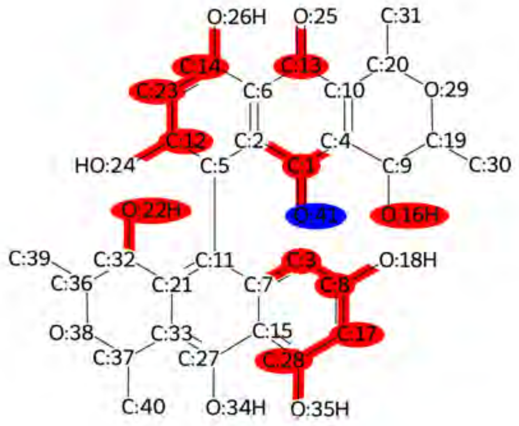


#### E-zyme 2 Computation (may be inconsistent with KEGG dataset)

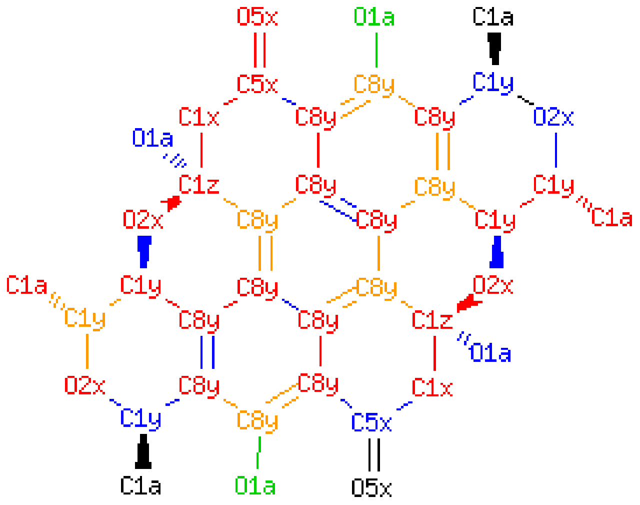


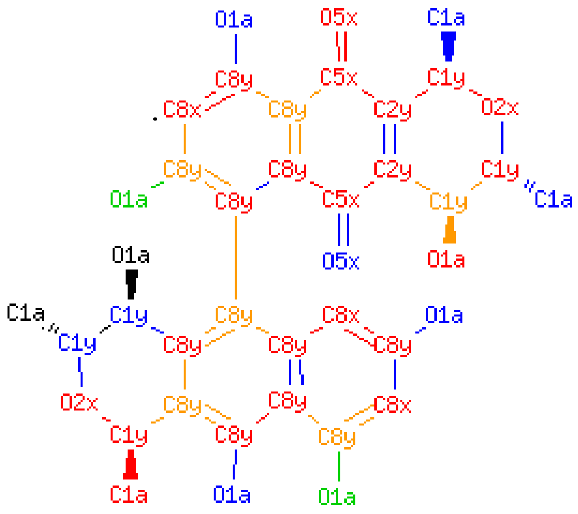

# RC02800_C00011_C00237
**CORRECT: False**
**LABEL ERROR: {('O0', 'O0'): {'overcount': 1}}**

Eric Su: 12

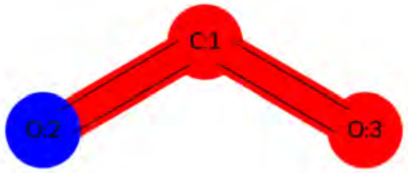


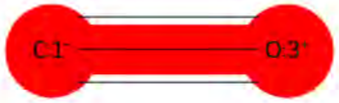


#### E-zyme 2 Computation (may be inconsistent with KEGG dataset)

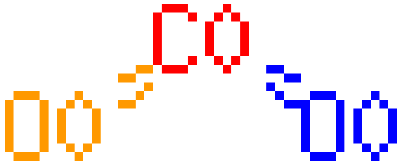


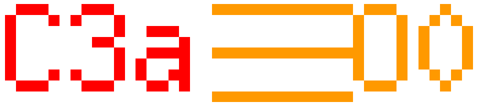

# RC00919_C02948_C00479
**CORRECT: False**
**LABEL ERROR: {('C4a', 'C5a'): {'overcount': 1}, ('C1c', 'C4a'): {'undercount': 1}}**

Eric Su: 3

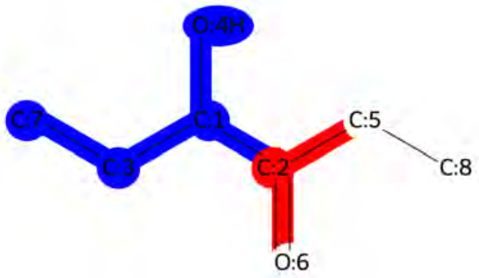


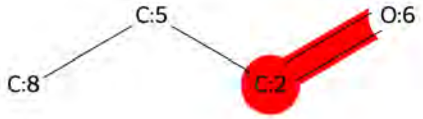


#### E-zyme 2 Computation (may be inconsistent with KEGG dataset)

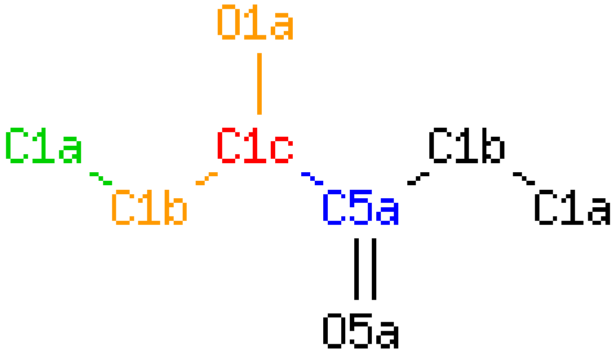


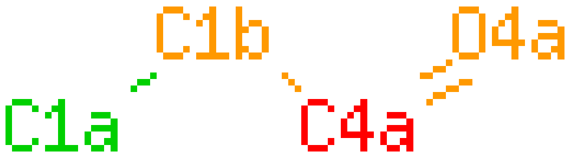

# RC02753_C04702_C04851
### CORRECT: False
### LABEL ERROR: {('O2c', 'O2c'): {'overcount': 1}, ('P1b', 'P1b'): {'undercount': 1}}

Eric Su: 3?

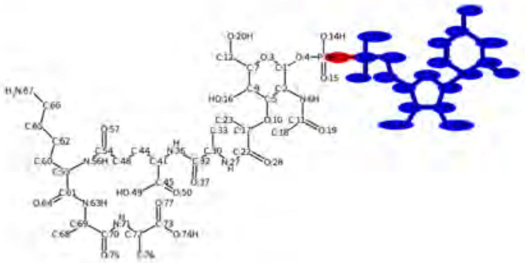


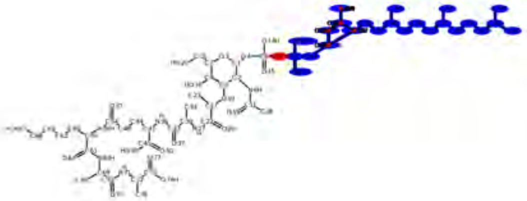

#### E-zyme 2 Computation (may be inconsistent with KEGG dataset)

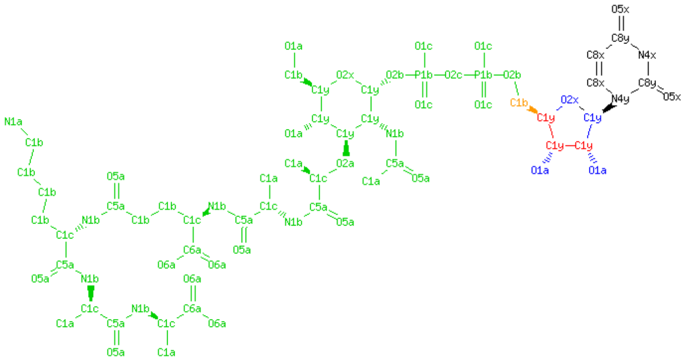


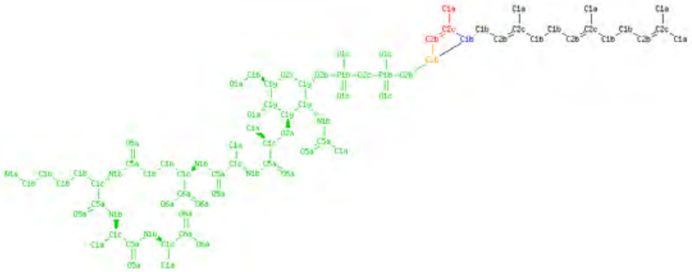

# RC03090_C16210_C16204
CORRECT: False
LABEL ERROR: {('C2b', 'C8x'): {'undercount': 2}}

Eric Su: 6

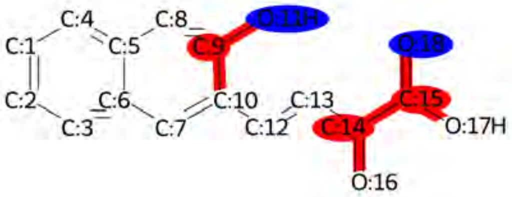


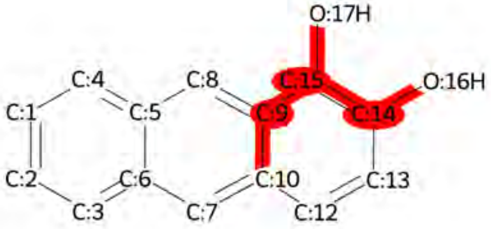


#### E-zyme 2 Computation (may be inconsistent with KEGG dataset)

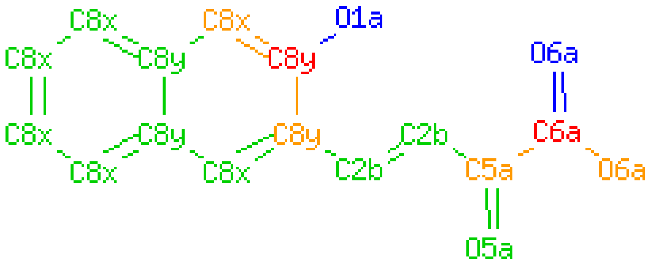


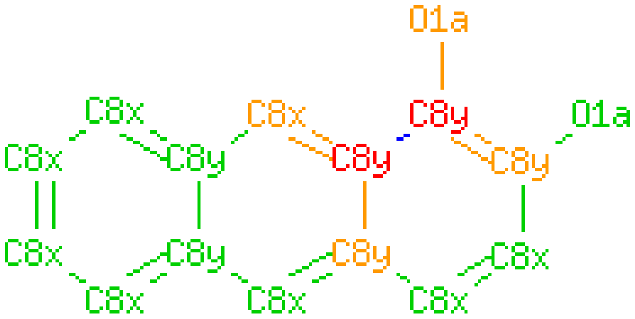

# RC00825_C00846_C03586
**CORRECT: False**
**LABEL ERROR: {('C2y', 'C5a'): {'overcount': 1}}**

Eric Su: 10

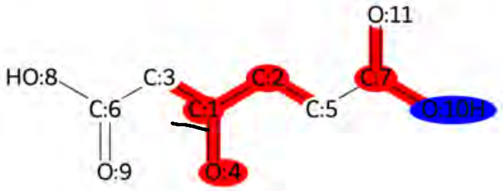


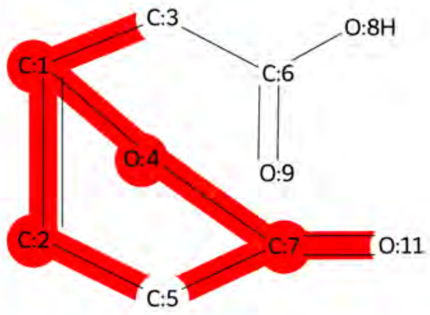


#### E-zyme 2 Computation (may be inconsistent with KEGG dataset)

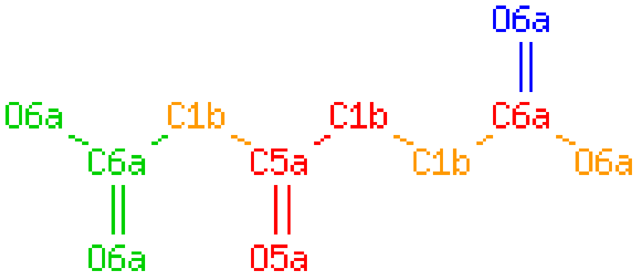


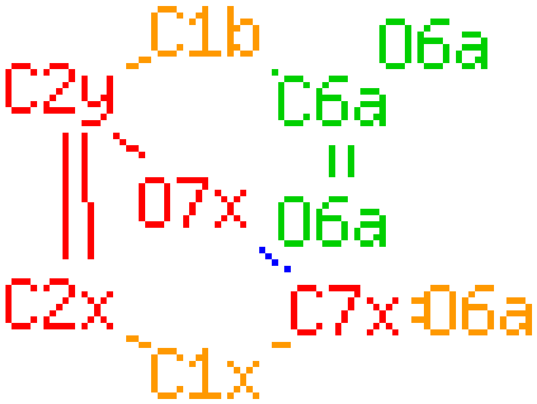

# RC02257_C10763_C10783
**CORRECT: False**
**LABEL ERROR: {('C1y', 'C1y'): {'undercount': 2}, ('N1y', 'N4y'): {'undercount': 1}}**

Eric Su: 13

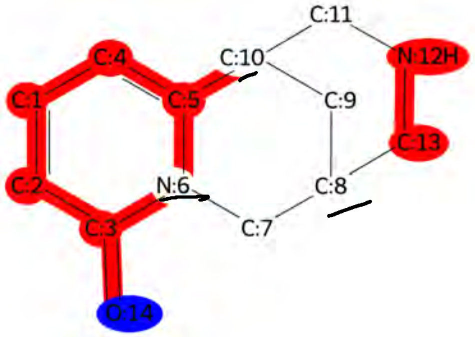


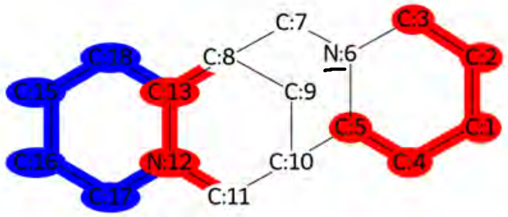


#### E-zyme 2 Computation (may be inconsistent with KEGG dataset)

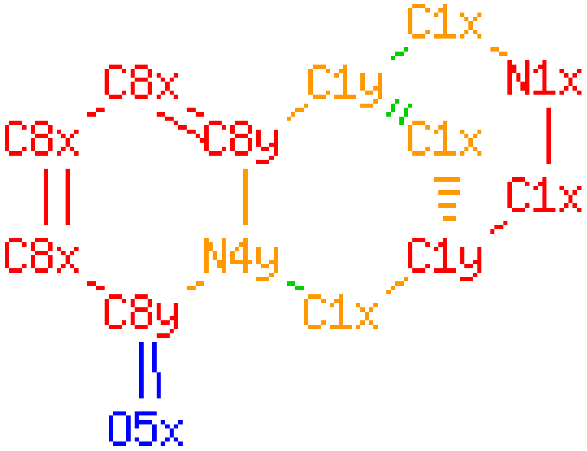


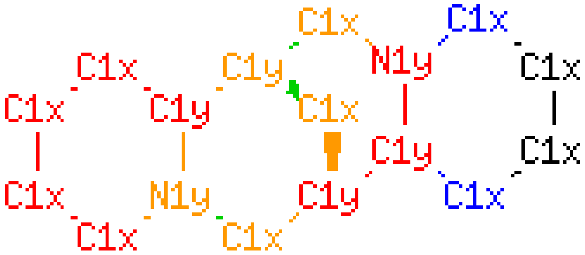

# RC00690_C01860_C00448
**CORRECT: False**
**LABEL ERROR: {('C1a', 'C1a'): {'undercount': 1}, ('C1x', 'C2b'): {'overcount': 1}}**

Eric Su: C5 - 1
C9 - 11?

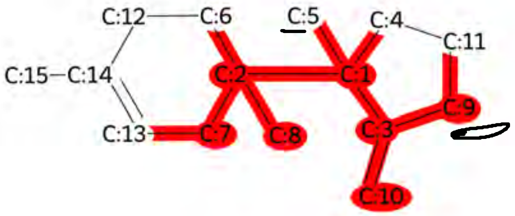


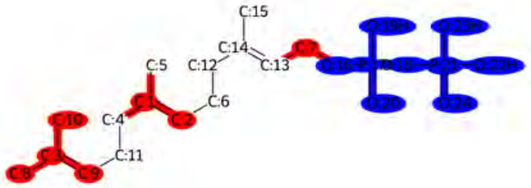


#### E-zyme 2 Computation (may be inconsistent with KEGG dataset)

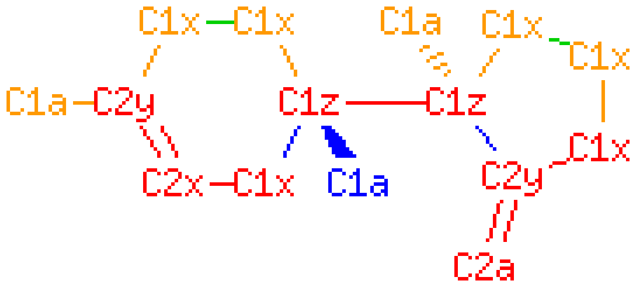


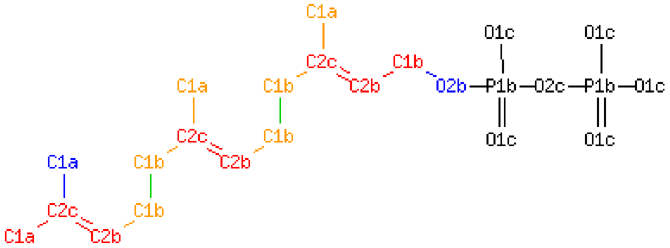

# RC03393_C11821_C12248
**CORRECT: False**
**LABEL ERROR: {('N1b', 'N2x'): {'overcount': 1}, ('C2y', 'C5x'): {'overcount': 1}}**

Eric Su: C8 - 11
N3 - 10

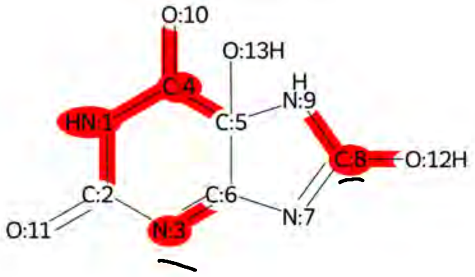


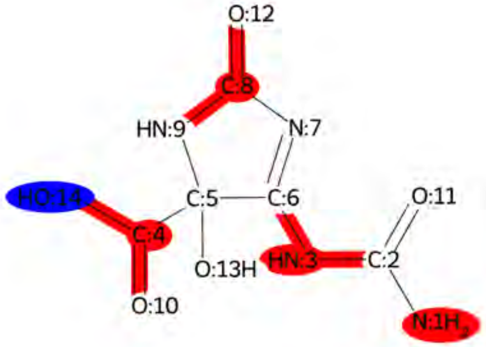


#### E-zyme 2 Computation (may be inconsistent with KEGG dataset)

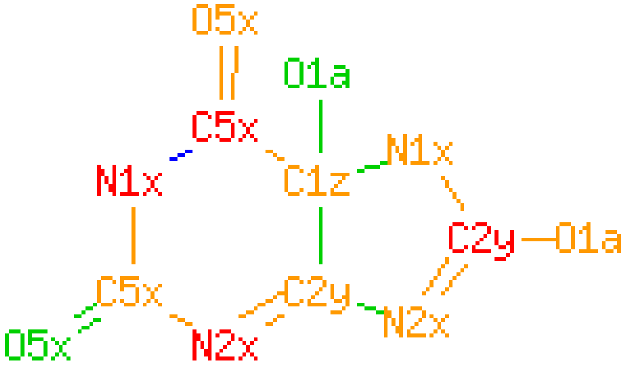


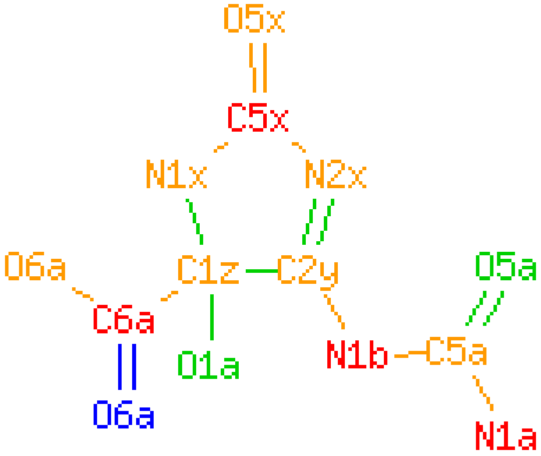

# RC03468_C21459_C01752
**CORRECT: False**
**LABEL ERROR: {('C2b', 'C8x'): {'undercount': 2}}**

Eric Su: 6

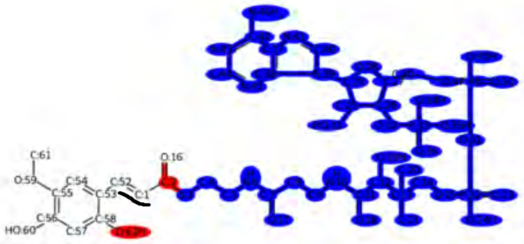


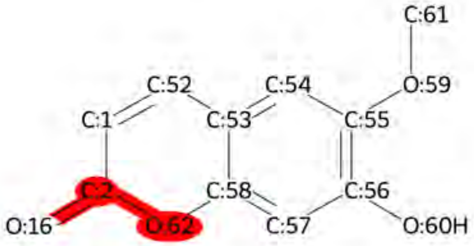


#### E-zyme 2 Computation (may be inconsistent with KEGG dataset)

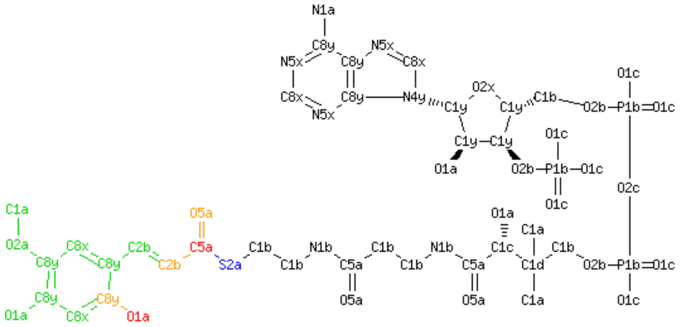


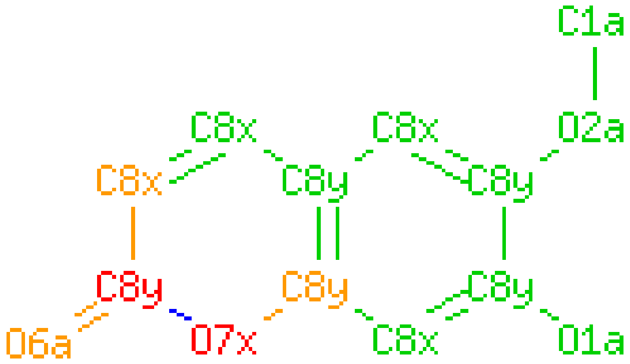

# RC00333_C04156_C17324
### CORRECT: False
### LABEL ERROR: {('N1a', 'N2a'): {'overcount': 1}}

Eric Su: 11, also differing KCF files?

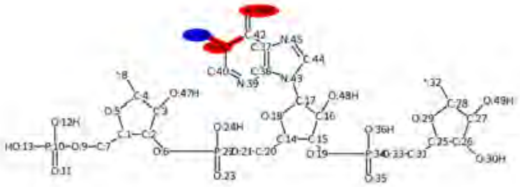


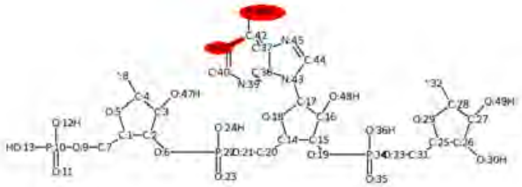


#### E-zyme 2 Computation (may be inconsistent with KEGG dataset)

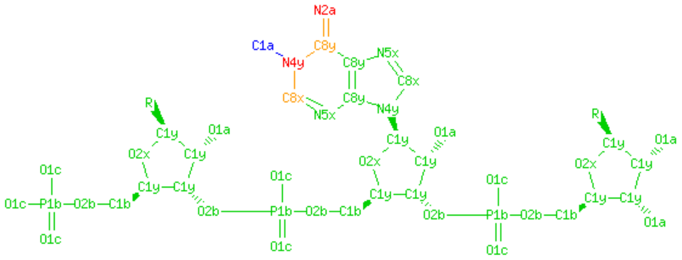


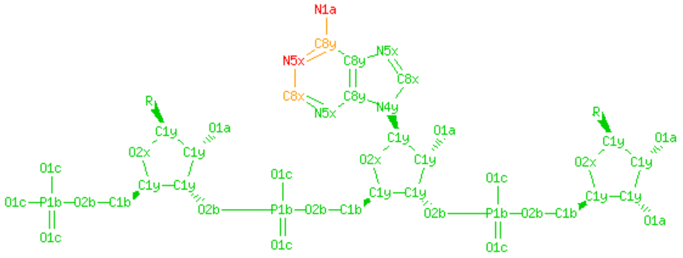

# RC01488_C02350_C11821
**CORRECT: False**
**LABEL ERROR: {('C2y', 'C5x'): {'overcount': 1}}**

Eric Su: 10

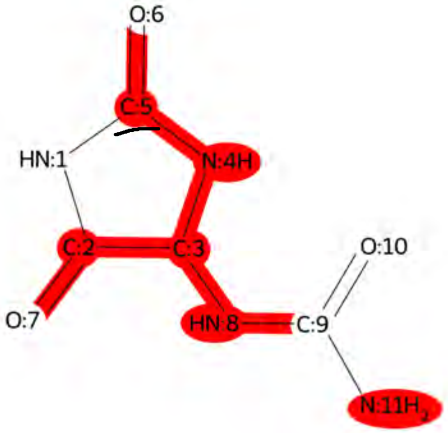


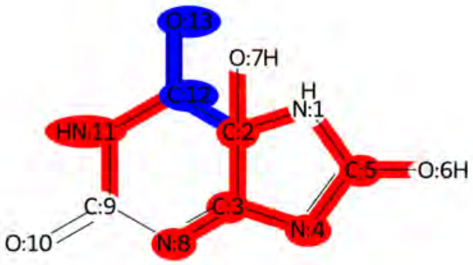


#### E-zyme 2 Computation (may be inconsistent with KEGG dataset)

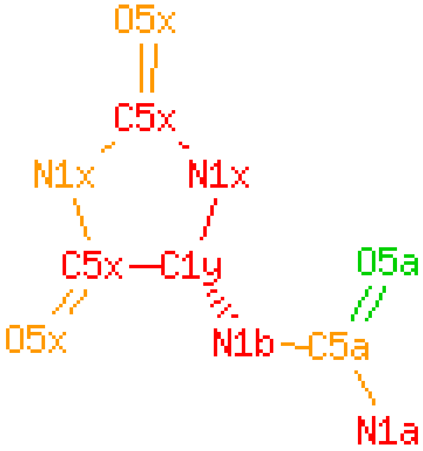


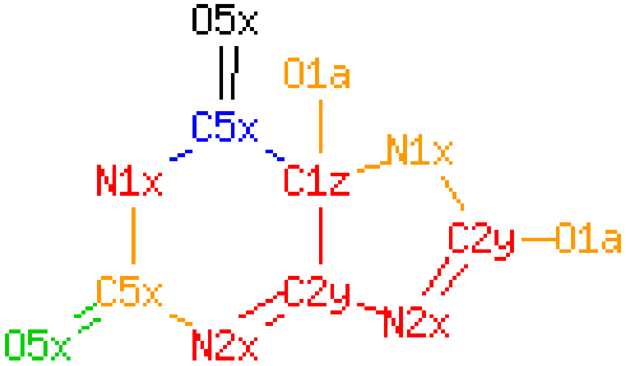

# RC00804_C03680_C00785
**CORRECT: False**
**LABEL ERROR: {('N1x', 'N5x'): {'overcount': 1}, ('N2x', 'N4x'): {'overcount': 1}}**

Eric Su: 11

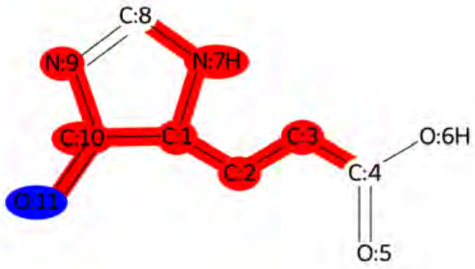


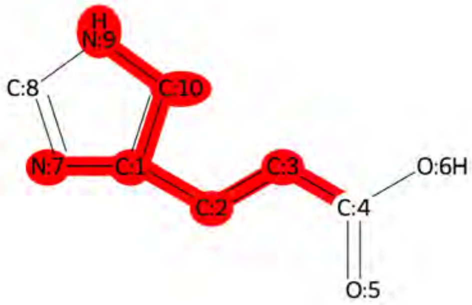


#### E-zyme 2 Computation (may be inconsistent with KEGG dataset)

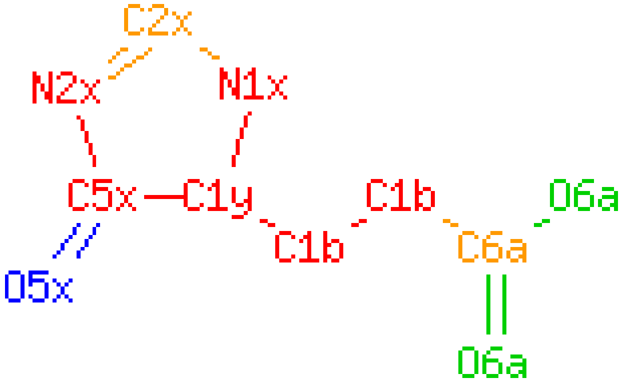


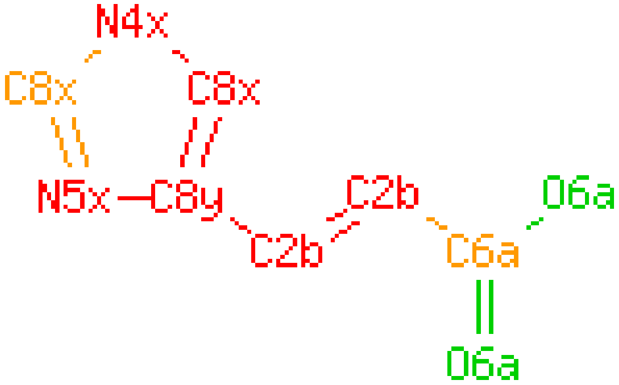

# RC01656_C12366_C12367
**CORRECT: False**
**LABEL ERROR: {('C5x', 'C8y'): {'overcount': 1}, ('C1x', 'C8x'): {'overcount': 1}}**

Eric Su: C10 - 11
C7 - 10

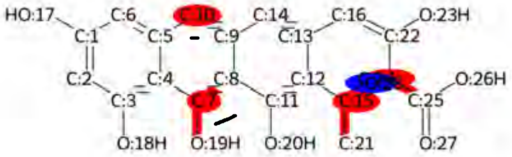


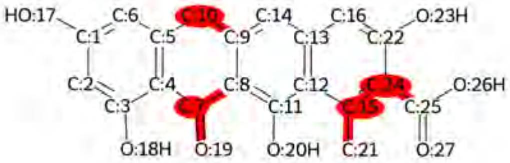


#### E-zyme 2 Computation (may be inconsistent with KEGG dataset)

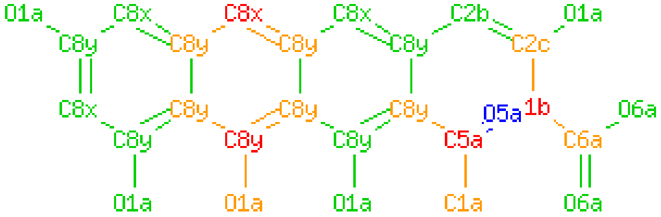


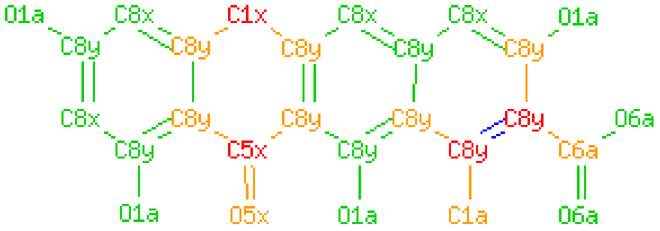

# RC01513_C00691_C20251
### CORRECT: False
### LABEL ERROR: {('C1y', 'C1y'): {'overcount': 4}, ('C1y', 'C5x'): {'undercount': 2}}

Eric Su: 3

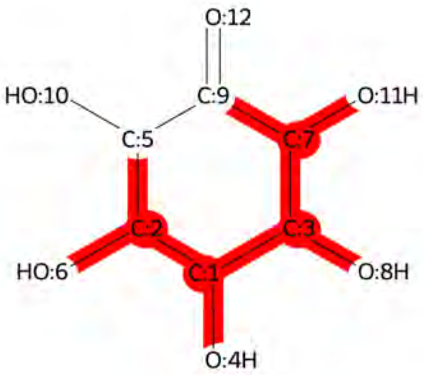


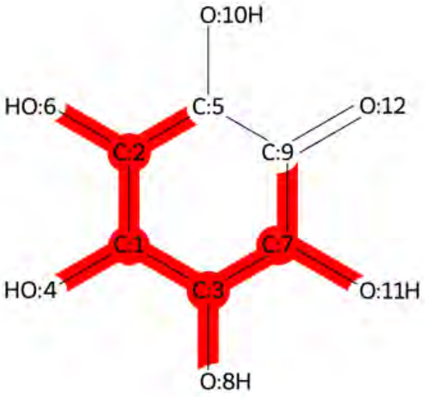


### E-zyme 2 Computation (may be inconsistent with KEGG dataset)

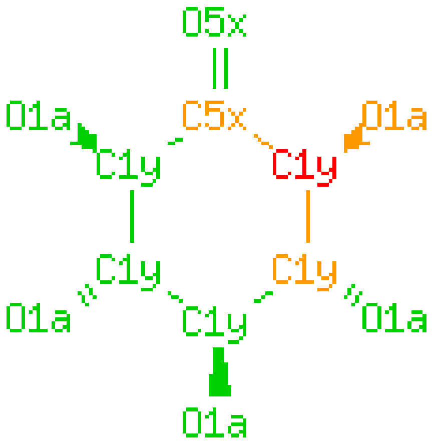


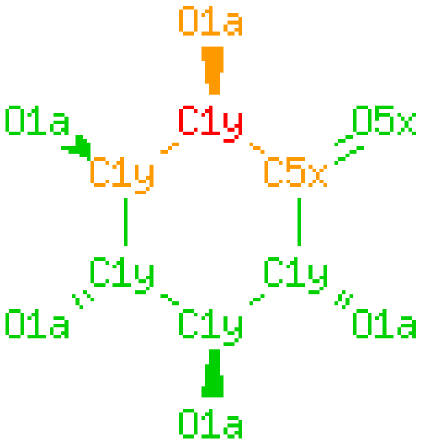

**RC02755_C00007_C00027**
**CORRECT: False**
**LABEL ERROR: {('O0', 'O1a'): {'undercount': 2}}**

Eric Su: labile change?

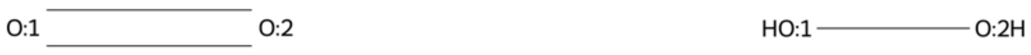


**E-zyme 2 Computation (may be inconsistent with KEGG dataset)**

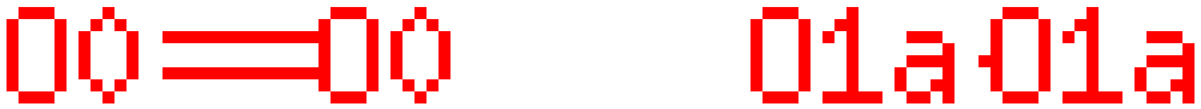
